# From corals to humans: the ancient origins of mucus?

**DOI:** 10.64898/2026.12.02.770928

**Authors:** Josephine M. Oakley, John C. Bythell, J Grant Burgess

## Abstract

Although gel-forming mucins arose early in animal evolution, their classification into distinct phylogenetic families has previously been confined to vertebrates. Here, we extend this classification beyond Bilateria through comparative analyses of 42 candidate cnidarian gel-forming mucins and propose a nomenclature for three distinct patterns of domain organisation, designated iMucA, iMucAB and iMucB. Five coral proteins consistently grouped together as iMucA, whereas the iMucAB pattern appeared on several related branches. Within iMucB, 11 anthozoan proteins formed a stable core. Of the 16 iMucB candidates, 14 resembled human MUC2 and MUC6 in the first two assembly regions, where von Willebrand factor type D (VWD), eight-cysteine (C8) and trypsin inhibitor-like (TIL) domains occurred in the same order. In the reef coral *Galaxea fascicularis*, a cysteine aligned with the residue that links two molecules of the human airway mucin MUC5AC. In the freshwater polyp *Hydra vulgaris*, cysteines in two distinct proteins aligned with a site where molecules of the intestinal mucin MUC2 join. These similarities suggest that the molecular basis of mucin assembly may predate the divergence of cnidarians and bilaterians more than half a billion years ago. Their common ancestor may already have possessed several distinct gel-forming mucins, although independent diversification in the two lineages remains possible.

**Significance Statement:** We present the first classification of a diversified family of gel-forming mucins across cnidarian species. This discovery demonstrates that the molecular sophistication of mucus extends far beyond vertebrates and suggests that mucin diversification may have begun more than half a billion years ago.

## 1 Introduction

In the human airways, the gel-forming mucins MUC5AC and MUC5B help protect the respiratory epithelium. In the intestine, MUC2 fulfils a similar role (Carpenter et al. 2021; Gallego et al. 2023). The structures of MUC5AC and MUC2 reveal how individual molecules join to build these protective gels, down to the pairs of cysteines that form disulfide bonds between them (Javitt et al. 2020; Trillo-Muyo et al. 2025). Can we recognise these same sites in a coral?

More than half a billion years separate corals and humans from their last common ancestor (Peterson et al. 2004). Yet proteins with the hallmarks of gel-forming mucins occur in sea anemones and other invertebrates (Lang et al. 2007, 2016). Although Lang et al. (2016) distinguished several vertebrate mucin families, the affinities of the invertebrate proteins remained unclear. Haridi (2022) subsequently documented a diverse repertoire in a single sea anemone species, *Actinia tenebrosa*, including predicted membrane-associated mucins. A recent review of Anthozoa, Hydrozoa and Scyphozoa brought together evidence for mucin-like proteins and specialised gland cells expressing putative mucin genes (Oakley et al. 2026). Whether the secreted gel-forming mucins fall into recognisable types across cnidarian species remains an open question.

One way to distinguish mucins is by the order and spacing of their constituent domains. In vertebrates, MUC2, MUC5AC, MUC5B, MUC6 and MUC19 typically share three N-terminal von Willebrand factor type D (VWD) assemblies, a region rich in proline, threonine and serine (PTS), and a C-terminal cystine knot (CTCK) (Figure 1) (Lang et al. 2016). Within each assembly, a VWD domain associates with smaller modules, including eight-cysteine (C8) and trypsin inhibitor-like (TIL) domains. Although grouped under the label TIL/E in Figure 1 for clarity, TIL and E are structurally distinct (Javitt et al. 2020).

**Fig. 1.**
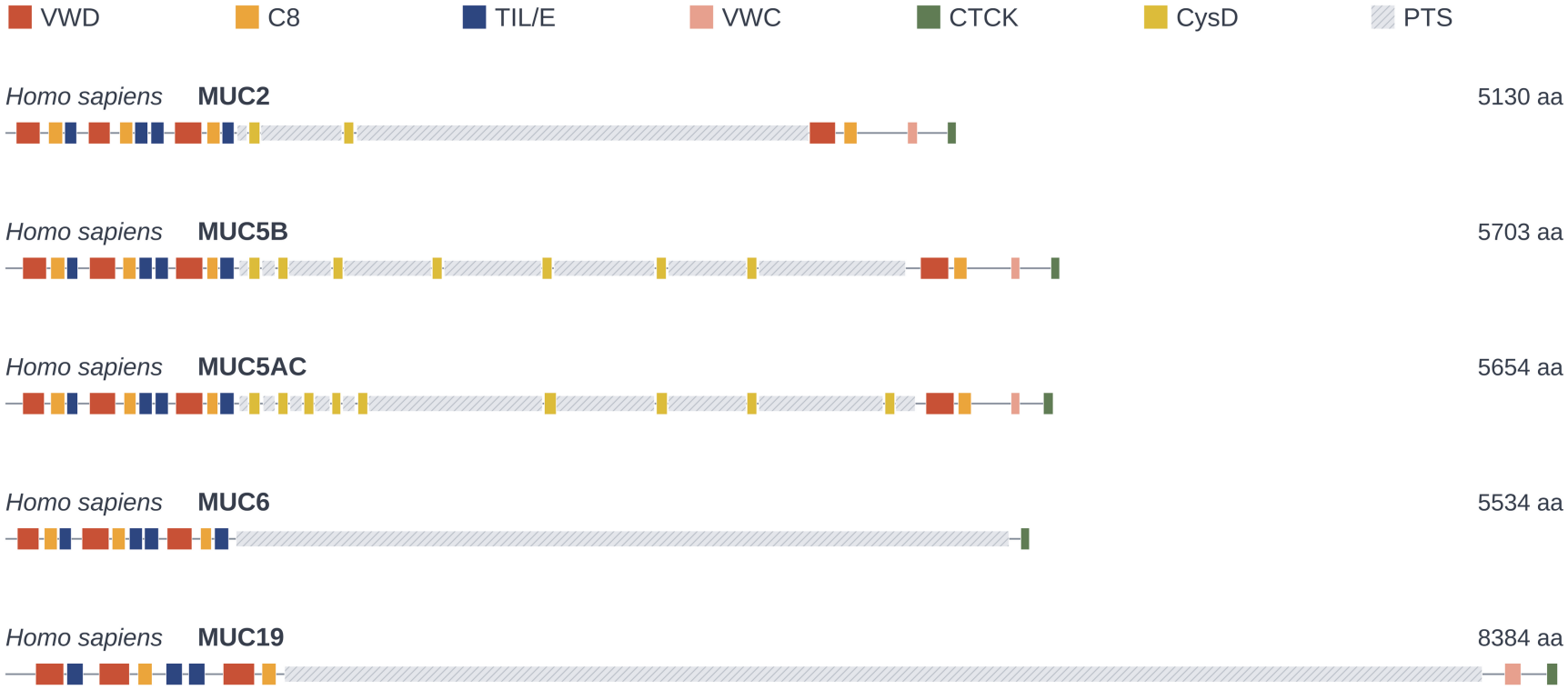
Domain organisation of the human gel-forming mucins MUC2, MUC5B, MUC5AC, MUC6 and MUC19. The IBS 2.0 diagrams use the same colours for each domain throughout the manuscript. Grey hatching marks proline-, threonine-and serine-rich (PTS-rich) regions and green marks the C-terminal cystine knot (CTCK). VWD and VWC denote von Willebrand factor type D and type C domains, respectively. TIL/E groups TIL-associated regions for display, although TIL and E are structurally distinct (Javitt et al. 2020). Domain order and lengths follow the source schematics, which differ in scale. The MUC2 diagram shows 5130 residues. Residue numbers in Section 2.5, including MUC2 C5229 and C5231, follow UniProt Q02817 (sequence version 3) as specified in Section 4.12. ChatGPT (OpenAI, GPT-6) assisted with diagram code and layout. **Alt text:** Five horizontal maps show MUC2, MUC5B, MUC5AC, MUC6 and MUC19. Three clusters of N-terminal modules precede PTS-rich regions of different lengths. Each map ends in a green cystine knot.

The evolutionary history of a mucin can vary from one region to the next. Unrelated proteins can independently acquire PTS-rich repeats and take on mucin functions (Pajic et al. 2022). Conversely, human MUC2 and von Willebrand factor share related assembly regions despite their distinct extracellular roles (Javitt and Fass 2022). The conserved N-terminal regions therefore offer a way to test whether mucins with similar domain arrangements also group together by sequence.

The N-terminus also helps explain how individual molecules assemble. In human MUC5AC, cysteines in the third VWD assembly link two subunits to form a dimer. Interactions involving the TIL domain then help organise dimers into larger structures (Carpenter et al. 2021; Trillo-Muyo et al. 2025). The structures of human mucins thus identify both the domains and the individual residues to examine in cnidarians.

To investigate the origins of mucin diversity, we compared 42 cnidarian proteins and distinguished three recurring patterns of domain organisation, which we designate iMucA, iMucAB and iMucB. Two phylogenies based on N-terminal sequences allowed us to ask whether each pattern characterised a distinct group and whether domains outside the aligned regions supported the same groupings (Figures 2-6). Further analyses tested the sensitivity of these relationships to the choice of sequences, alignment and evolutionary model. Where the sequence evidence for a TIL domain was weak, structural predictions offered a second way to assess the match. Finally, we compared the order of assembly domains in iMucB and human mucins (Figure 7) and examined candidate bonding sites in three proteins from the coral *Galaxea fascicularis* and the freshwater polyp *Hydra vulgaris*.

**Fig. 2.**
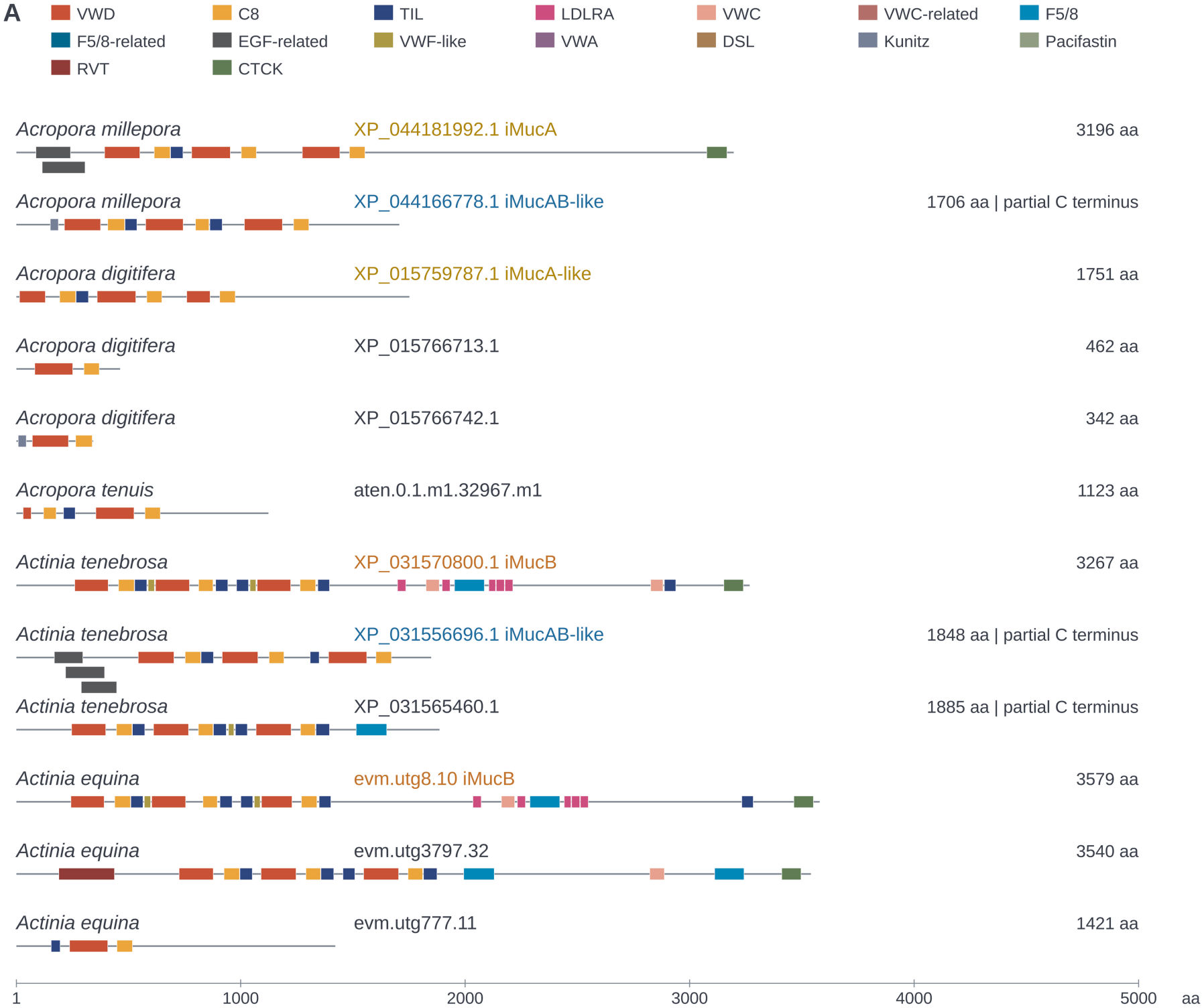
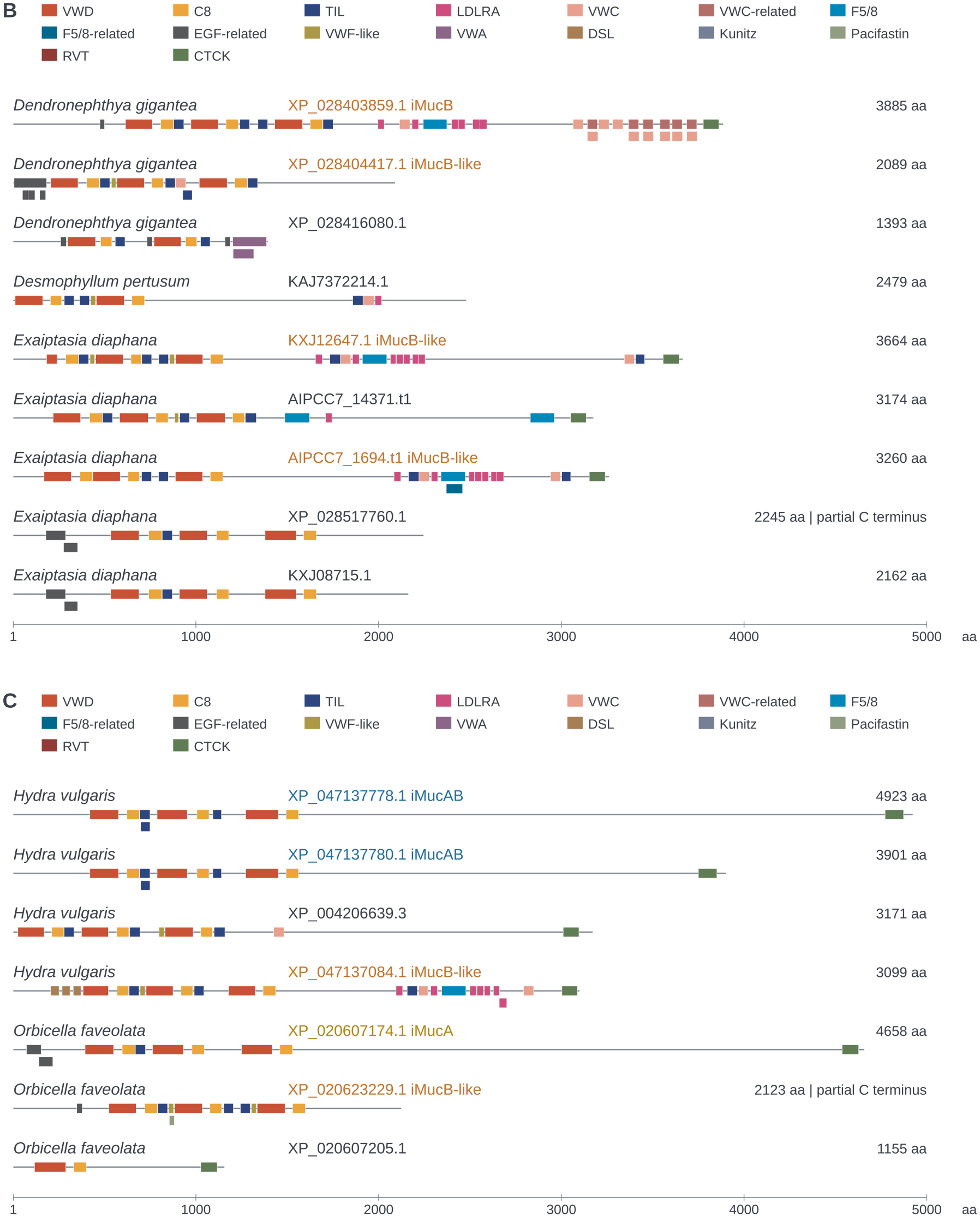
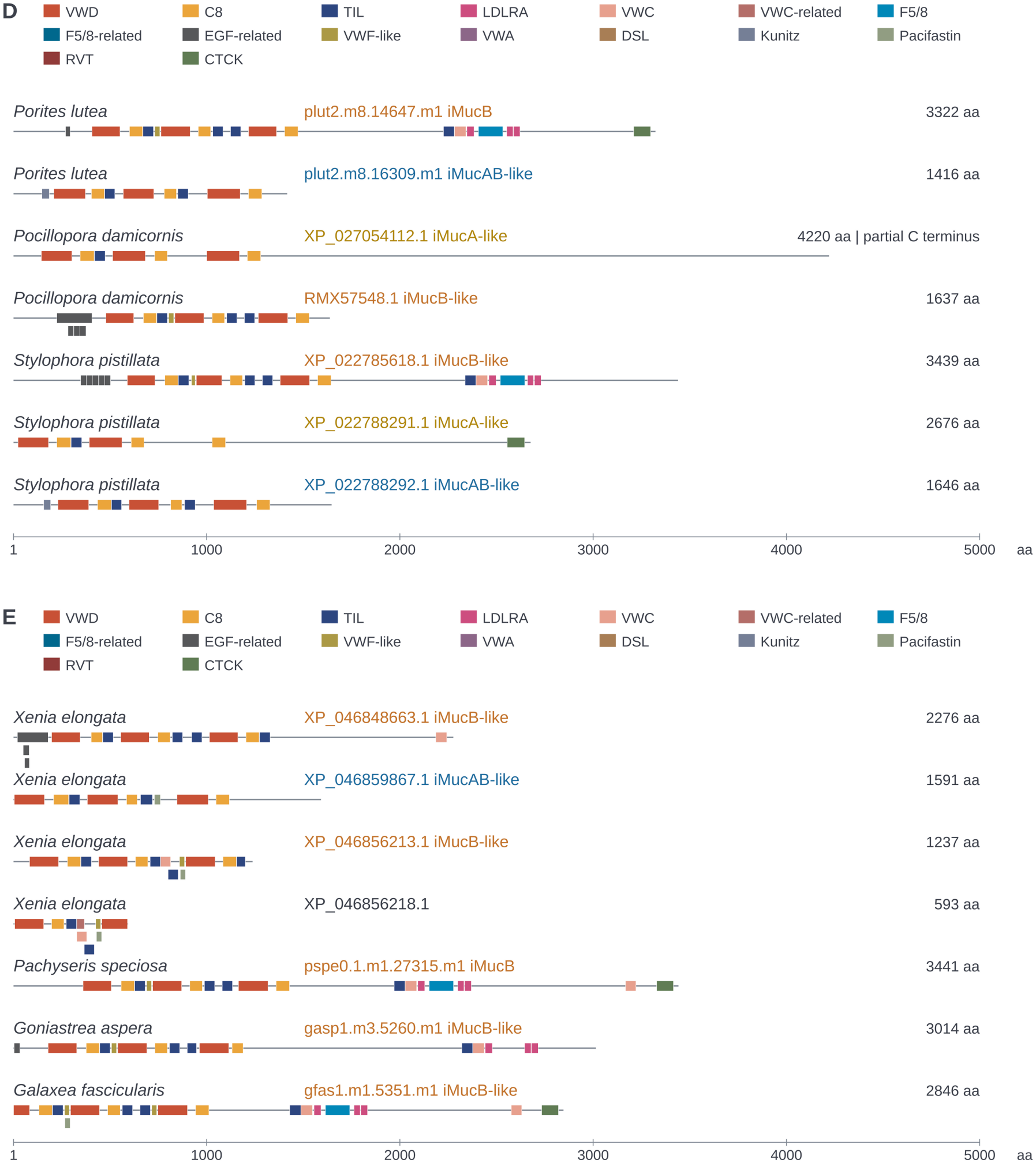
Domain profiles of all 42 cnidarian protein records. Panels a-e follow the catalogue order and share an amino acid scale. Numbers give record lengths, and labels identify explicitly partial C termini. Named candidates carry the suffixes defined in Section 4.6. Each coloured box marks a retained Pfam or standard PROSITE CTCK_2 match. Overlapping intervals appear on separate tracks and do not count as independent biological domains. Blank segments have no plotted match. Only the 18 proteins with standard PROSITE support show CTCK. The maps omit weak TIL-like regions and all PTS-rich stretches. Figures 6a and 7 show the PTS-rich stretches for three representative proteins. The colour key groups related models. TIL includes TIL_OTOGL_Mucin, EGF-related includes EGF, EGF_TEN, EGF_Teneurin, EGF_PEAR1L and EGF_DL_JAG, and VWA includes VWA_2. VWC-related denotes VWC2L_2nd and F5/8-related denotes F5_F8_type_C_2. VWF-like denotes PF23244, distinct from VWD and VWC. Other keys identify LDLRA, DSL, Kunitz, Pacifastin and RVT matches. Predictions do not establish protein completeness or activity. ChatGPT (OpenAI; GPT-6) assisted with diagram code and layout. **Alt text:** Five panels show the 42 cnidarian protein records on a shared amino acid scale. Repeated clusters of VWD, C8 and TIL matches lie near the N-terminus. Downstream repeats and near-terminal cystine knots vary among records.

## 2 Results

### 2.1 Three recurring patterns of domain organisation in cnidarian mucins

Three patterns of domain organisation recurred across the cnidarian sequences, distinguishing iMucA, iMucAB and iMucB. The 42 protein records, including short and atypical models, yielded 518 Pfam matches and 18 standard PROSITE CTCK matches (Figure 2). The cross-lineage tree included five iMucA, five iMucAB and 12 iMucB candidates (Figure 3). The expanded cnidarian tree included five iMucA, seven iMucAB and 16 iMucB candidates, along with five unassigned records (Figure 4). Counts for both trees include “-like” records. Several records may represent the same gene.

**Fig. 3.**
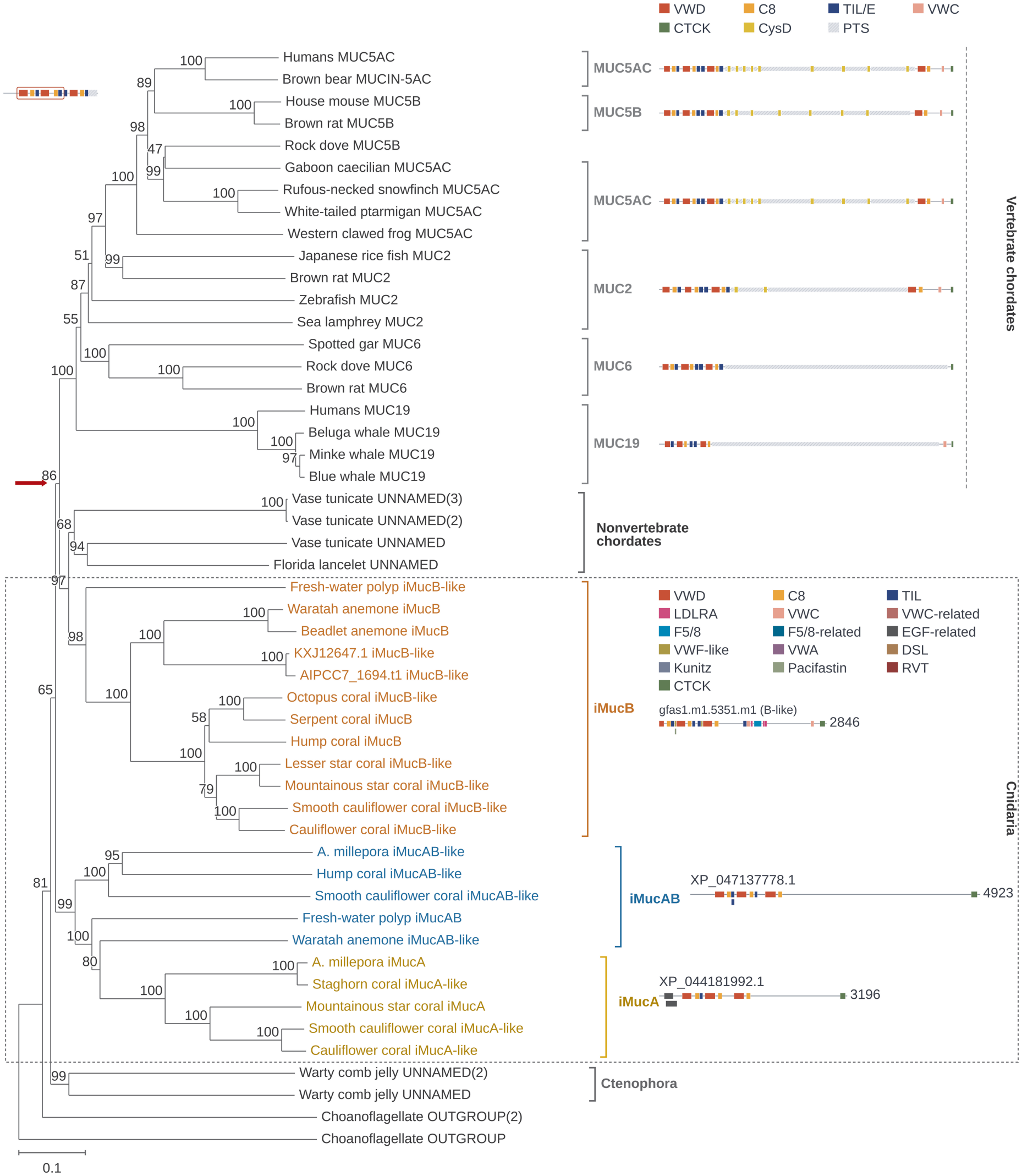
Cnidarian mucin groups in a cross-lineage neighbour-joining tree. Bootstrap support is 98% for iMucB, 99% for the combined A/AB assemblage and 100% for the five-protein A/A-like group. The red arrow marks the broader node joining iMucB and non-vertebrate chordate sequences with vertebrate mucins (86%). Grey labels beside the reference diagrams identify the vertebrate mucin groups. Yellow, blue and orange denote iMucA, iMucAB and iMucB, respectively. Brackets include the corresponding “-like” records. AB/AB-like proteins share a profile pattern and do not form an exclusive clade. Human schematics from Figure 1 illustrate vertebrate groups without specifying the architecture of each tip. The cnidarian maps show individual examples, gfas1.m1.5351.m1 (iMucB-like), XP_044181992.1 (iMucA) and XP_047137778.1 (iMucAB). They represent neither consensus nor ancestral architectures. Their common amino acid scale is independent of human diagram widths and tree branch lengths. The MEGA11 analysis used 50 sequences aligned over 1111 positions, amino acid p-distances and pairwise deletion of gaps and missing data. Branch labels give bootstrap percentages from 1000 replicates. The scale bar represents 0.1 amino acid differences per site. Domain annotations follow Figure 2. Section 4.6 defines the suffixes. Section 2.7 reports support for the maximum-likelihood trees separately. ChatGPT (OpenAI; GPT-6) assisted with diagram code and layout. **Alt text:** A neighbour-joining tree of 50 sequences places the 12 orange iMucB candidates together. The five yellow iMucA candidates form a group within the larger assemblage that includes the blue iMucAB sequences.

**Fig. 4.**
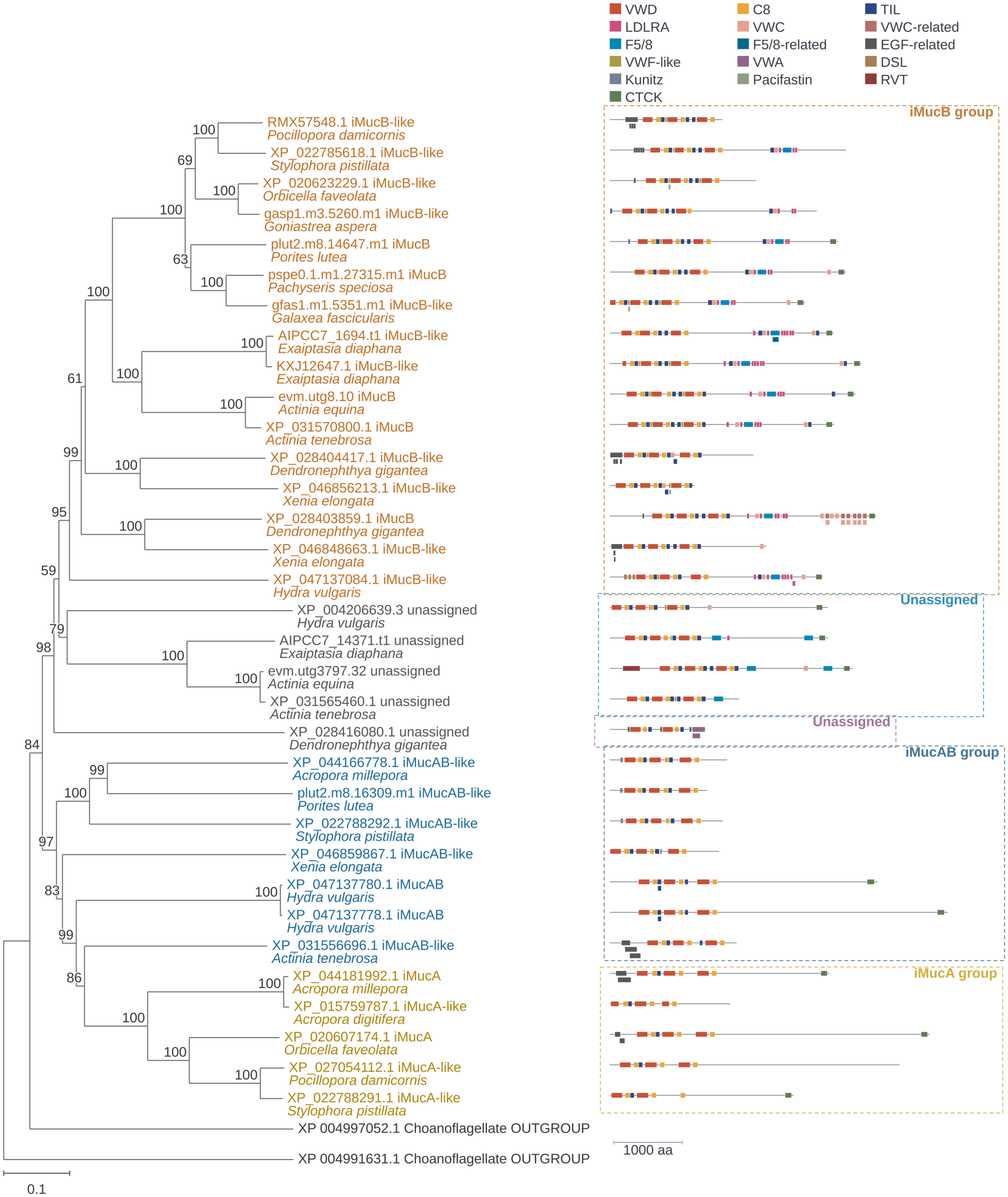
Sequence relationships and domain architectures of 33 cnidarian candidates. The neighbour-joining tree includes two choanoflagellate outgroups. Bootstrap support is 95% for the 16-protein iMucB group (dark orange) and 100% for the five-protein A/A-like group (yellow). Maximum-likelihood analyses consistently recover the anthozoan core, with variable support for the wider iMucB group (Section 2.7). The dark blue envelope groups iMucAB candidates by their accepted profile pattern. They do not form an exclusive clade. Purple marks the unassigned VWA-containing candidate and light blue the other unassigned candidates. Each protein map appears beside its tip label. All maps share an amino acid scale independent of tree branch lengths. Tip labels follow the criteria in Section 4.6. Group envelopes include both unsuffixed and “-like” records. *Hydra vulgaris* XP_047137778.1 and XP_047137780.1 are predicted iMucAB isoforms of one gene. *Xenia elongata* XP_046859867.1 is iMucAB-like. *Actinia equina* evm.utg3797.32 remains unassigned and has an unusual RVT_1 match. Domain annotations follow Figure 2. The MEGA11 analysis used 1207 aligned positions, amino acid p-distances and pairwise deletion of gaps and missing data. Branch labels give bootstrap percentages from 1000 replicates. The scale bar represents 0.1 amino acid differences per site. Support values for the maximum-likelihood trees are reported separately in Section 2.7. ChatGPT (OpenAI; GPT-6) assisted with diagram code and layout. **Alt text:** The expanded tree pairs each of 33 cnidarian tips with its domain map and includes two choanoflagellate outgroups. The 16 iMucB candidates cluster together. The iMucAB labels span several branches around iMucA.

Two iMucA, two iMucAB and five iMucB proteins met all the criteria for their type, giving nine full assignments. The corresponding sequence groups also included three A-like, five AB-like and 11 B-like records. The five that met the full iMucB criteria were *Actinia tenebrosa* XP_031570800.1, *Actinia equina* evm.utg8.10, *Dendronephthya gigantea* XP_028403859.1, *Porites lutea* plut2.m8.14647.m1 and *Pachyseris speciosa* pspe0.1.m1.27315.m1. Only two *Hydra* isoforms met all the iMucAB criteria. The characteristic AB profile also occurred in other species whose records met only some criteria.

The three proteins in Figure 7 shared a three-VWD framework but differed in the distribution of their PTS-rich stretches. In *Acropora millepora* iMucA and *Hydra vulgaris* iMucAB, a single long stretch separated the third VWD-associated region from the CTCK. It spanned residues 1570-3043 in *Acropora* (79.8% P+T+S) and 1621-4718 in *Hydra* (48.8% P+T+S). In *Actinia tenebrosa* iMucB, four PTS-rich stretches (49.6-56.0% P+T+S) alternated with downstream segments containing other domains.

Across the dataset, 36 of 42 records contained windows with >40% S+T outside accepted profile intervals. The 32 records meeting the combined PTS criterion included all five iMucA, four of seven iMucAB and 14 of 16 iMucB candidates. In four records, S/T-rich windows fell short of the proline threshold (XP_044166778.1, XP_020607205.1, XP_022788292.1 and plut2.m8.16309.m1). Six records, including iMucB candidates RMX57548.1 and XP_046856213.1, met neither criterion. The scan could miss shorter stretches, and its outcome depends on the composition thresholds and possible gaps in gene models. The absence of a qualifying 100-residue window therefore did not alter these assignments.

NCBI flagged six models as C-terminally incomplete (XP_044166778.1, XP_031556696.1, XP_031565460.1, XP_028517760.1, XP_020623229.1 and XP_027054112.1), labelled 21 as full length and left the status of the remaining 15 unspecified. These annotations describe the predicted models. The full lengths of the proteins themselves require experimental confirmation.

### 2.2 An anthozoan core and recurring downstream domains distinguish iMucB

All 12 iMucB candidates formed an exclusive cluster in the cross-lineage tree (98% bootstrap support, Figure 3). This group comprised *Hydra vulgaris* XP_047137084.1 and a core of 11 anthozoan proteins with 100% support. In the cnidarian tree, the cluster expanded to 16 proteins with 95% support (Figure 4).

The four additional proteins came from *Dendronephthya gigantea* (XP_028404417.1 and XP_028403859.1) and *Xenia elongata* (XP_046856213.1 and XP_046848663.1). Each *Dendronephthya*-*Xenia* pair received 100% support, but some internal branches were less well resolved. Support fell to 61% at the node joining XP_028404417.1/XP_046856213.1 to the original anthozoan subgroup. Section 2.7 examines these relationships under maximum-likelihood inference.

All 16 iMucB candidates shared three VWD/C8 pairs but varied in the arrangement of TIL modules and downstream LDLRA domains (Figures 4-6). Fourteen had one accepted TIL region after the first C8 and two between the second and third VWD matches. The first TIL went undetected in *Exaiptasia diaphana* AIPCC7_1694.t1, whereas *Hydra vulgaris* XP_047137084.1 had only one TIL match between the second and third VWDs. Despite its atypical N-terminal profile, AIPCC7_1694.t1 paired with KXJ12647.1 in both neighbour-joining trees (100% support). The two shared the same downstream LDLRA/F5/8 domain complement.

**Fig. 5.**
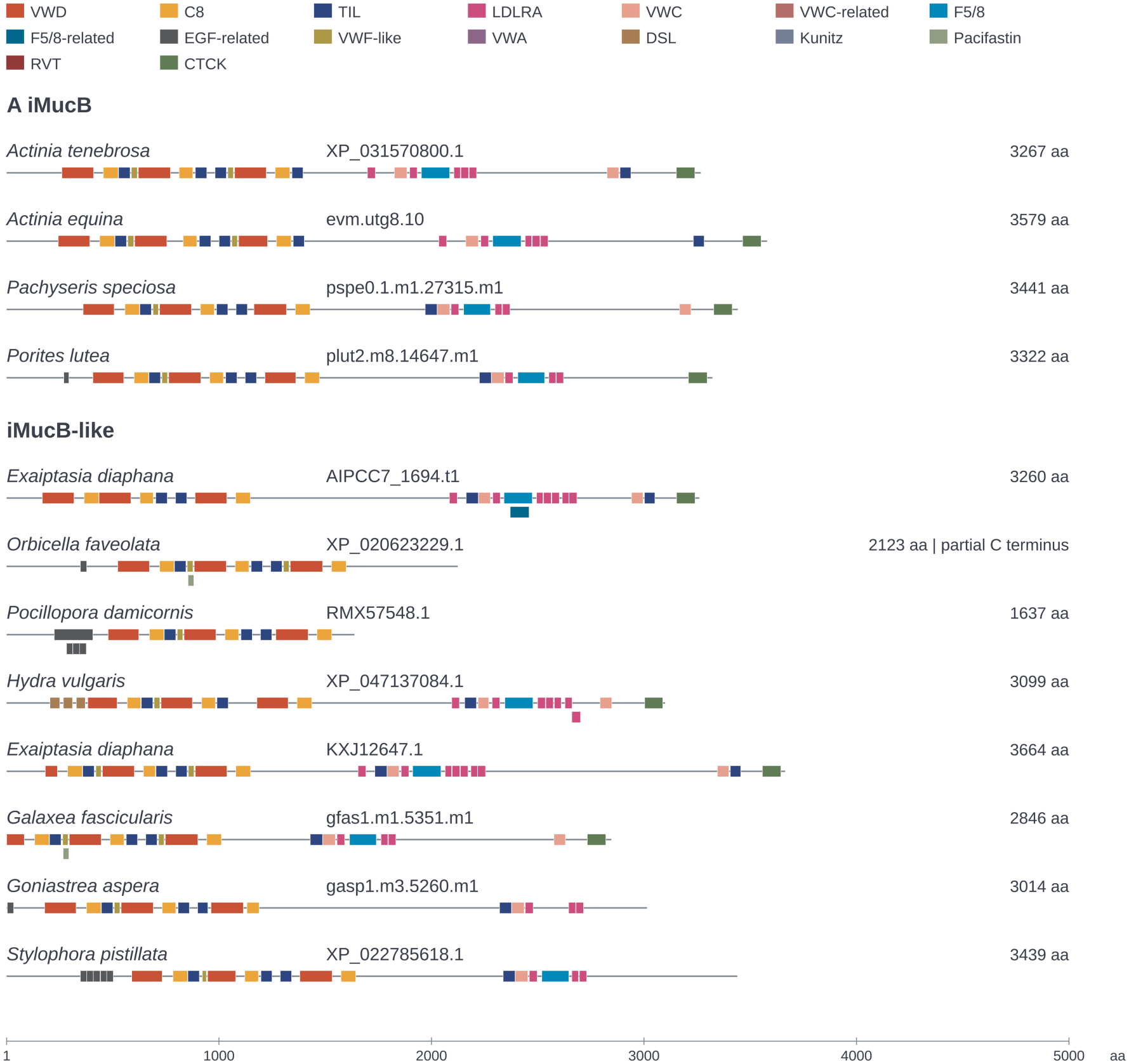
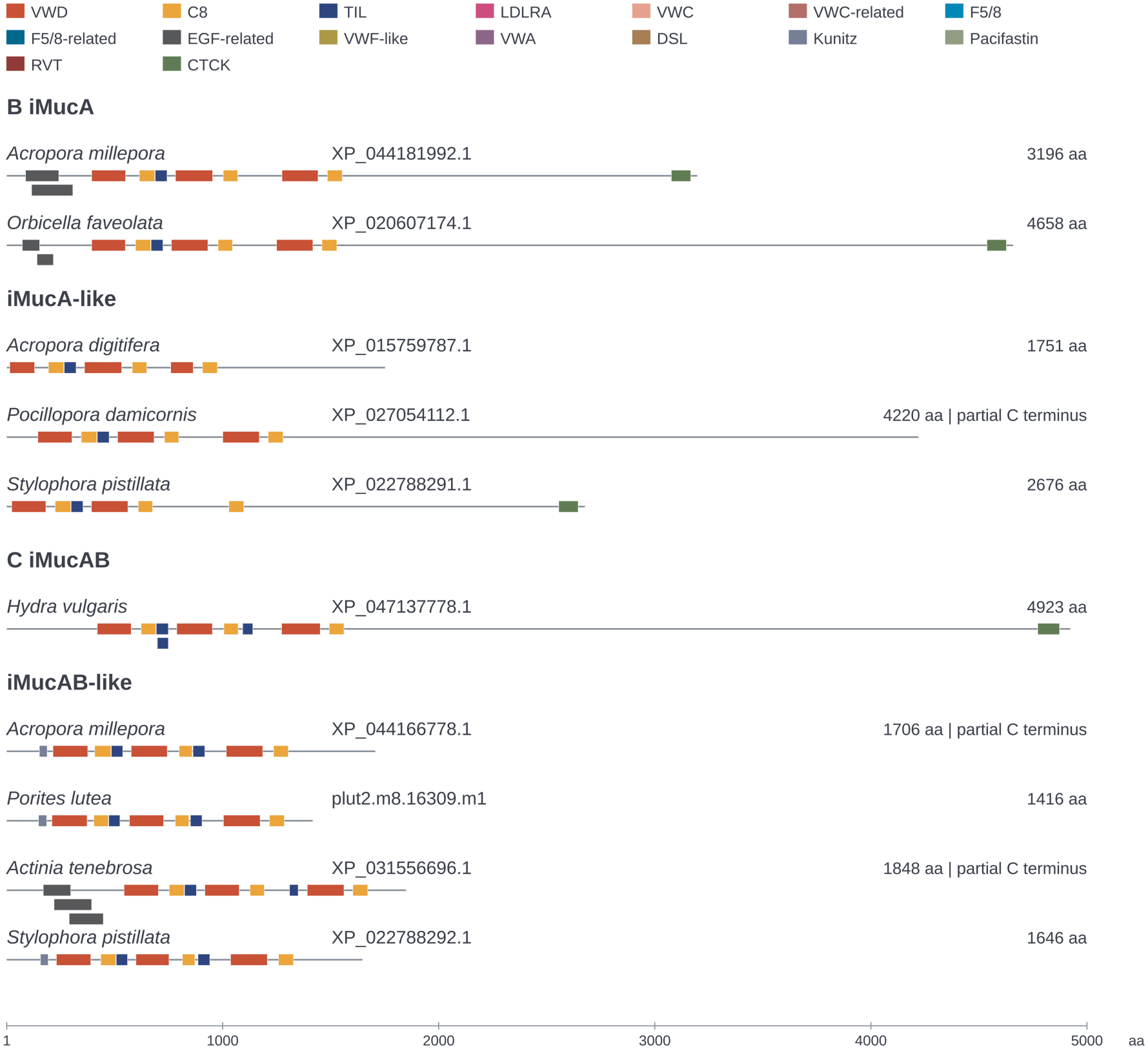
Domain architectures of the 22 cnidarian candidates in the cross-lineage tree (Figure 3). Panels show (a) iMucB, (b) iMucA and (c) iMucAB. Maps identify each species, sequence and record length in amino acids. All panels share a common scale and follow the colours and annotation criteria in Figure 2. The suffix “-like” indicates an incomplete, uncertain or atypical architecture and need not imply sequence truncation. The A and AB groups have one and two accepted N-terminal TIL regions, respectively. These counts alone cannot establish the number of folded TIL domains. Sections 4.6 and 4.10 describe the classification criteria and the structural analysis of weak matches, respectively. ChatGPT (OpenAI, GPT-6) assisted with diagram code and layout. **Alt text:** The maps group 22 records by type. The iMucB panel shows variable downstream repeats. The iMucA and iMucAB panels show one and two accepted N-terminal TIL regions, respectively.

**Fig. 6.**
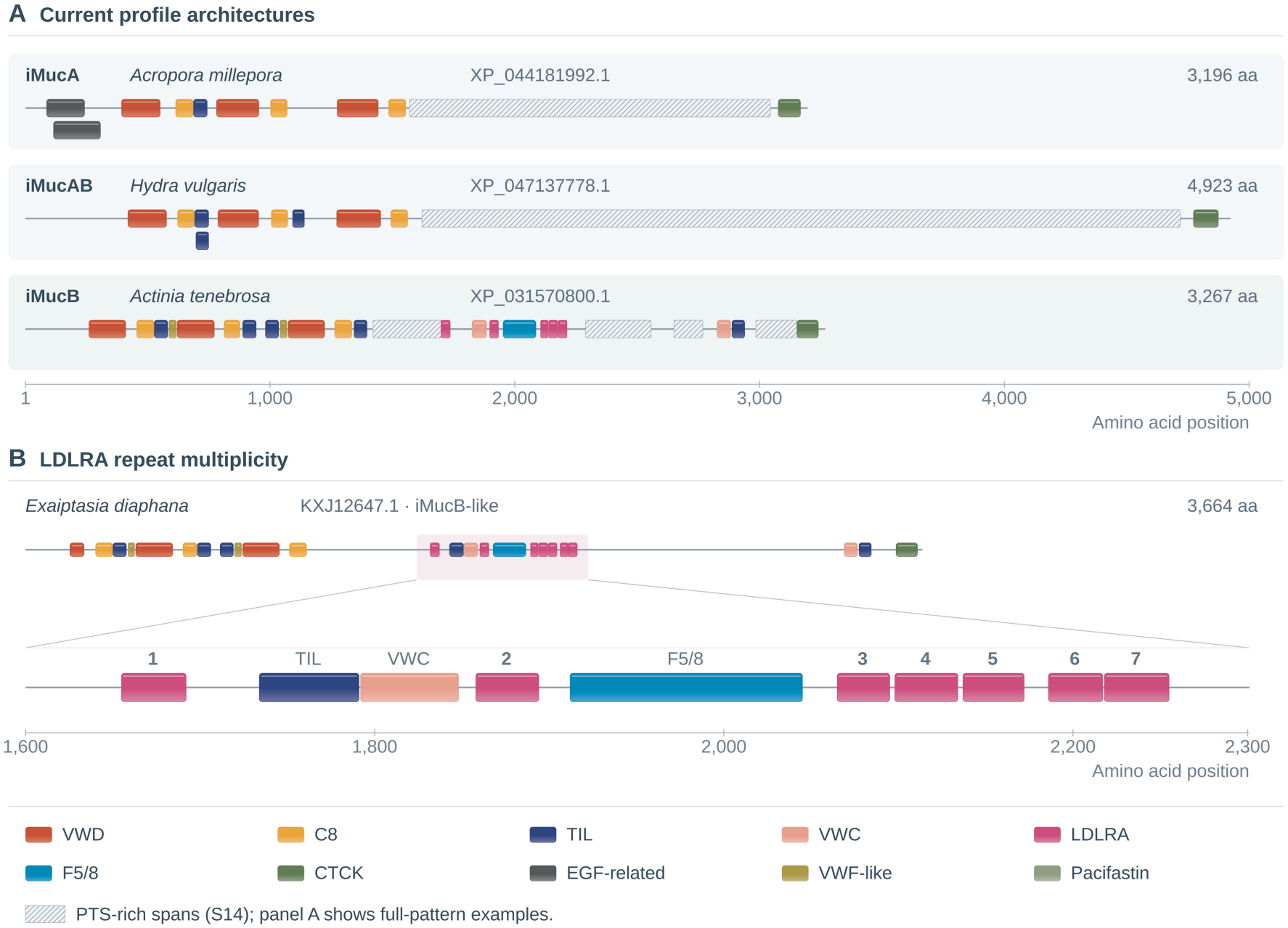
Shared core domains and variation in TIL arrangement and LDLRA repeat number. (a) *Acropora millepora* XP_044181992.1 (iMucA), *Hydra vulgaris* XP_047137778.1 (iMucAB) and *Actinia tenebrosa* XP_031570800.1 (iMucB) meet the full criteria in Section 4.6. All three proteins have three VWD/C8 pairs, PTS-rich stretches and a terminal CTCK, but differ in the arrangement of accepted TIL matches and downstream modules. Maps show individual proteins on a common amino acid scale. Hatching marks the PTS-rich stretches identified by composition (Section 4.8) and shown schematically in Figure 7. (b) An enlargement of residues 1600-2300 in *Exaiptasia diaphana* KXJ12647.1 (iMucB-like) shows seven LDLRA matches (1-7) and neighbouring TIL, VWC and F5/8 matches. The short first VWD alignment accounts for the “-like” suffix and leaves the downstream matches unaffected. The full sequence shares the scale in panel a. The enlargement has its own axis. Panel b shows only profile matches, with overlaps on separate tracks. Colours follow Figure 2. TIL includes TIL_OTOGL_Mucin. Profile matches alone cannot establish TIL copy number or confirm folding. ChatGPT (OpenAI, GPT-6) assisted with Python/SVG code and layout. Numerical profile intervals and PTS coordinates are unchanged. **Alt text:** *Acropora* and *Hydra* each have one long hatched PTS-rich span, while *Actinia* has four shorter spans. In the enlarged *Exaiptasia* map, two LDLRA matches precede the F5/8 match and five follow it.

These atypical TIL profiles explain why AIPCC7_1694.t1 and *Hydra* XP_047137084.1 were among the 11 iMucB-like records. Seven others lacked an accepted CTCK match (RMX57548.1, XP_020623229.1, XP_022785618.1, gasp1.m3.5260.m1, XP_028404417.1, XP_046856213.1 and XP_046848663.1). The remaining two, KXJ12647.1 and gfas1.m1.5351.m1, retained the CTCK, characteristic TIL order and downstream mucin-associated regions, but their first VWD alignments covered only 59 and 87 of the 156 consensus positions, respectively. The *Galaxea* match began at residue 1.

Downstream LDLRA matches occurred in 11 of the 16 iMucB records in Figure 4, ten of which also contained F5/8. Within the 11-protein anthozoan core, nine contained LDLRA and eight of these also contained F5/8. This combination recurred in sea anemones, scleractinian corals, *Dendronephthya* and *Hydra*. *Goniastrea aspera* gasp1.m3.5260.m1 had three LDLRA matches but no F5/8 match.

Among the five records without LDLRA matches, XP_020623229.1 was C-terminally incomplete and RMX57548.1 had no stated completeness status. The other three (XP_028404417.1, XP_046856213.1 and XP_046848663.1) were labelled full length. These gene models and domain annotations warrant reassessment before inferring truncation.

None of the 12 A/AB candidates had an LDLRA or F5/8 match. LDLRA did occur in two other records outside iMucB. The unassigned *Exaiptasia diaphana* AIPCC7_14371.t1 had one LDLRA and two F5/8 matches. *Desmophyllum pertusum* KAJ7372214.1, absent from both trees, also contained LDLRA.

Within iMucB, LDLRA repeat numbers varied considerably. In KXJ12647.1, seven non-overlapping LDLRA matches flanked an F5/8 match at residues 1912-2044 (Figure 6). Two preceded it (1655-1691 and 1858-1893) and five followed it (2065-2094, 2098-2133, 2137-2171, 2186-2216 and 2218-2254). Figure 7 shows how PTS-rich stretches alternate with other domains in *Actinia* iMucB.

**Fig. 7.**
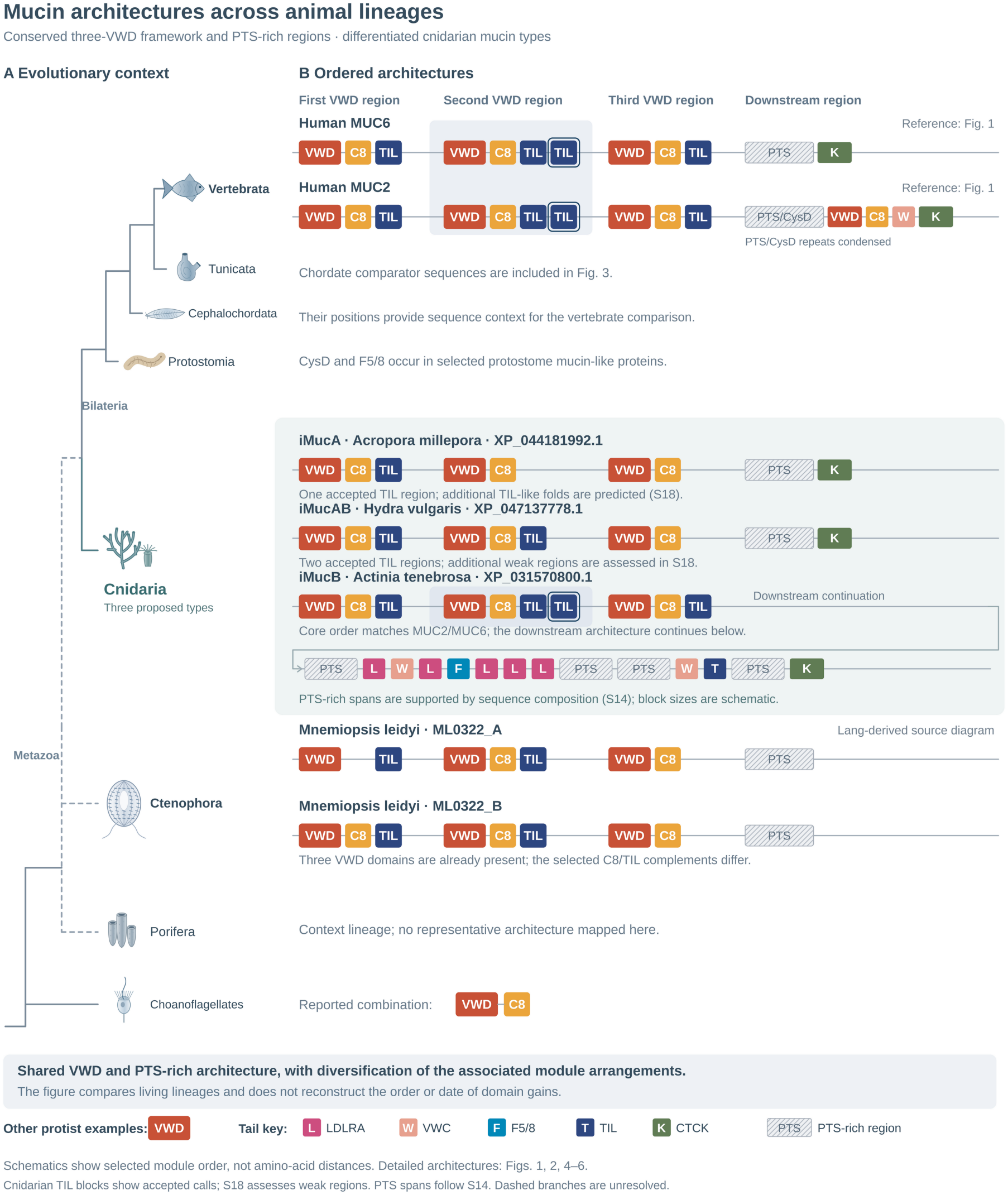
Shared order of assembly modules in cnidarian iMucB and human MUC2 and MUC6. (a) Selected animal lineages provide context for the protein comparison in panel b. This diagram is separate from the sequence trees in Figures 3 and 4. Tunicates and vertebrates are sister groups (Delsuc et al. 2006). Dashed branches leave early animal relationships unresolved (Redmond and McLysaght 2021; Schultz et al. 2023). Branch lengths and organism sizes are schematic. Porifera has no mapped architecture. Reported choanoflagellate and protist combinations provide context without reconstructing ancestral proteins. (b) The highlighted TIL pair in the second assembly region illustrates the shared order of selected VWD, C8 and TIL modules in *Actinia tenebrosa* iMucB and human MUC2 and MUC6 (Figure 1). Across the first two regions, 14 of 16 iMucB candidates share this order. Both *Actinia* records and four octocoral records also have a TIL close to the third C8. Other candidates vary in module complement and spacing. The maps show selected modules and PTS-rich stretches of individual proteins in N-to-C order. Other profile types are omitted. Module sizes and gaps are schematic. The cnidarian maps show intervals for *Acropora millepora* XP_044181992.1 (iMucA), *Hydra vulgaris* XP_047137778.1 (iMucAB) and *Actinia tenebrosa* XP_031570800.1 (iMucB). Solid TIL blocks denote accepted matches, with overlapping *Hydra* matches counted as one region. The maps omit weak matches with predicted TIL-like folds, so the A/AB rows cannot establish biological TIL copy numbers. Hatching marks cnidarian PTS spans defined by sequence composition (Section 4.8) without experimental mapping. The iMucA and iMucAB examples each have a long PTS-rich stretch before CTCK. *Actinia* iMucB has four separate downstream stretches and continues on the next row. Vertebrate and ctenophore PTS blocks follow the reference schematics. The human MUC2 map condenses PTS/CysD repeats and retains the fourth VWD. The *Mnemiopsis leidyi* ML0322_A/B diagrams reproduce published architectures via the study reference schematic (Lang et al. 2016). Both show three VWD domains and the differing C8/TIL complements reported in that source. The original annotations are unchanged. The A/B labels are unrelated to cnidarian type names. L, LDLRA; W, VWC; F, F5/8; T, TIL; K, CTCK. The comparison does not establish the direction or dates of domain gains, biochemical functions or vertebrate orthology. ChatGPT (OpenAI; GPT-6) assisted with Python/SVG artwork and layout. **Alt text:** A schematic animal tree sits beside selected protein maps. Blue boxes mark the pair of TIL matches between the second and third VWDs in *Actinia* iMucB and in human MUC2 and MUC6. The *Actinia* map continues on a second row.

### 2.3 Five coral iMucA proteins form a distinct sequence group

In both neighbour-joining trees, five coral proteins formed an exclusive iMucA/A-like cluster with 100% bootstrap support. Each had a single accepted N-terminal TIL region after the first C8. The cluster split into two subgroups, both with 100% support. *Acropora millepora* XP_044181992.1 paired with *Acropora digitifera* XP_015759787.1, while *Orbicella faveolata* XP_020607174.1 grouped with *Pocillopora damicornis* XP_027054112.1 and *Stylophora pistillata* XP_022788291.1.

*Acropora millepora* XP_044181992.1 and *Orbicella faveolata* XP_020607174.1, one from each subgroup, met all the iMucA criteria, including a CTCK and PTS-rich sequence. The remaining three were iMucA-like. Neither *Acropora digitifera* XP_015759787.1 nor the C-terminally incomplete *Pocillopora damicornis* XP_027054112.1 had an accepted CTCK match. In *Stylophora pistillata* XP_022788291.1, the annotation included a CTCK and a third C8 but no accepted third VWD match. This gap alone cannot establish truncation in a model labelled full length.

### 2.4 The iMucAB pattern recurs on several branches related to iMucA

Two accepted N-terminal TIL regions distinguished the iMucAB pattern. The AB-like proteins *Acropora millepora* XP_044166778.1 and *Porites lutea* plut2.m8.16309.m1 shared this pattern and clustered with AB-like *Stylophora pistillata* XP_022788292.1 in both trees (100% support). Support for the *Acropora*-*Porites* pair rose from 95% in Figure 3 to 99% in Figure 4. The *Acropora* model was C-terminally incomplete, whereas the status of the *Porites* model was unspecified. The “-like” suffix recognises the N-terminal pattern while qualifying the whole-protein assignments.

In *Hydra vulgaris* XP_047137778.1 and AB-like *Actinia tenebrosa* XP_031556696.1, the first TIL followed the first C8. The second varied in position between the second and third VWDs. The overlapping *Hydra* matches at residues 693-748 and 698-748 represent one region. Applying the PF01826.25 gathering threshold locally reproduced the exact accepted TIL intervals in all 12 A/AB records. Additional matches in iMucA fell below 24.5 bits, whereas some iMucAB matches lay just above this threshold. The second-region *Hydra* matches scored 24.83 and 24.90 bits. Profile scores alone therefore cannot establish domain loss or gain.

*Hydra vulgaris* XP_047137780.1 and *Xenia elongata* XP_046859867.1 also had two accepted N-terminal TIL regions and three VWD/C8 pairs. Both *Hydra* records met the full AB criteria, whereas *Xenia* XP_046859867.1 lacked an accepted CTCK match and qualified as iMucAB-like. The two *Hydra* records, XP_047137778.1 and XP_047137780.1, represent isoforms X1 and X2 of the same NCBI gene, LOC100197067. They paired with 100% support. *Xenia* XP_046859867.1 joined the subgroup containing *Hydra* and the A group with 83% support.

Support for the combined iMucA/iMucAB assemblage reached 99% in Figure 3 and 97% in Figure 4. Within it, iMucA formed an exclusive group, whereas AB records occupied several branches. The name iMucAB therefore describes a recurring pattern of TIL matches without implying a distinct clade.

The threshold for detecting a second TIL region was central to the distinction between A and AB. All five iMucA/A-like proteins had weak TIL-like matches after the second C8 (12.67-19.66 bits). In XP_020607174.1, XP_027054112.1 and XP_022788291.1, one alignment per protein spanned all 55 model positions and matched all ten consensus cysteines. All seven AB/AB-like records had an accepted match in this interval (24.83-32.33 bits). In *Actinia* XP_031556696.1, a weaker match with conserved cysteines preceded the accepted match. Since conserved cysteines alone cannot establish domain folding, we compared predicted structures of the weak matches with reference folds.

Predicted structures of the weak iMucA matches resembled TIL references more closely than alternative cysteine-rich folds. For the nine weak cores modelled by ESMFold with flanking sequences, the best query-normalised TM-scores ranged from 0.497 to 0.527 against TIL references and from 0.287 to 0.305 against alternatives. Accepted early TIL controls scored higher against TIL references (0.721-0.775 across A/AB records). Yet reference-normalised scores overlapped for weak A cores (0.419-0.509) and accepted AB cores (0.428-0.685). The difference in profile counts thus had no clear counterpart in predicted folds. Mean local confidence was lower for the *Acropora digitifera* XP_015759787.1 core at residues 672-718 (66.6/100) than for the other weak A cores (79.6-92.1/100).

Changing fragment boundaries in nine predictions altered local confidence but yielded similar core folds (core-to-core TM-scores 0.857-0.987). Public AlphaFold models with identical segment sequences also supported TIL-like folds in both weak *Pocillopora* regions. A TIL-like fold may therefore persist even when the sequence score falls below the gathering threshold. Although the trees support iMucA as a sequence group, the difference in accepted TIL matches between A and AB cannot establish TIL domain number or boundaries, or whether a domain was gained or lost.

### 2.5 Shared features of cnidarian and human mucin assembly regions

All 16 iMucB candidates contained three VWD/C8 pairs. In 14 candidates, the first two regions matched the module order of human MUC2 and MUC6 (VWD-C8-TIL followed by VWD-C8-TIL-TIL) (Figures 1 and 7). The human MUC5AC and MUC5B reference diagrams show the same arrangement. Twelve of the 14 candidates had a further TIL match after the third C8, giving VWD-C8-TIL when intervening sequences and other domain types are omitted. In the sea anemone *Actinia tenebrosa*, these three regions precede PTS-rich stretches and an arrangement of LDLRA and F5/8 domains distinct from those in the human examples (Figure 7).

Although the modules followed the same order, their spacing varied considerably. Only 2-10 residues separated the third C8 from the next TIL in both *Actinia* records and all four *Dendronephthya* and *Xenia* candidates. In the other six records, the gap spanned 418-1132 residues and, in KXJ12647.1, included an LDLRA domain. At such distances, order alone cannot place the TIL within the third VWD assembly.

Four candidates departed from this pattern. The first TIL went undetected in AIPCC7_1694.t1, and only one TIL matched between VWD2 and VWD3 in *Hydra* XP_047137084.1. Neither RMX57548.1 nor XP_020623229.1 had an accepted TIL match after the third C8. XP_020623229.1 is C-terminally incomplete. In the other records, a missing profile match alone cannot establish that the domain is absent.

In all three proteins examined at the residue level, individual cysteines aligned with human assembly sites. In the coral *Galaxea fascicularis*, C981 of the iMucB-like protein gfas1.m1.5351.m1 lay in a well-conserved region and aligned with human MUC5AC C1132, where a disulfide bond joins two MUC5AC molecules (Trillo-Muyo et al. 2025). In *Hydra vulgaris*, both C1531 of iMucAB XP_047137778.1 and C1406 of iMucB-like XP_047137084.1 aligned with human MUC2 C1088, which forms an intermolecular disulfide bond in the third VWD assembly (Javitt et al. 2020). Two further matches paired *Galaxea* C1021 with MUC5AC C1174 and *Hydra* iMucB-like C1442 with MUC2 C1130. The surrounding sequences were more divergent, so both assignments to intermolecular bonding sites remain tentative.

At the C-terminus, cysteine pairs in all three annotated CTCK regions also aligned with human reference sites. *Galaxea* iMucB-like C2781/C2783 aligned with MUC5AC C5579/C5581, *Hydra* iMucAB C4833/C4835 with MUC2 C5229/C5231 and *Hydra* iMucB-like C3049/C3051 with VWF C2771/C2773. In the experimentally resolved VWF dimer, the latter two cysteines form reciprocal disulfide bonds between chains (Zhou and Springer 2014), providing a structural reference for the related mucin dimerisation region (Gallego et al. 2023). A third CTCK cysteine in *G. fascicularis* lies two residues from the aligned reference position but could also form an intersubunit bond by analogy with VWF. Together, the matches at both ends of each protein suggest disulfide-linked assembly, although the precise bonding pattern remains unknown.

The domain arrangements and candidate assembly sites linked cnidarian and human mucins more clearly than did the deeper branches of the tree. In Figure 3, iMucB clustered with the sampled non-vertebrate chordate sequences (97% bootstrap support). This group joined the vertebrate mucins at the highlighted 86% node. The 86% support therefore applies to the broader split separating these sequences from A/AB. Maximum-likelihood analyses recovered the original iMucB group more consistently than its position relative to chordates (Section 2.7).

### 2.6 Unassigned candidates and verification of C-terminal domains

Of the five cnidarian records outside the named groups in Figure 4, four clustered together with 79% support (*Hydra vulgaris* XP_004206639.3, *Exaiptasia diaphana* AIPCC7_14371.t1, *Actinia equina* evm.utg3797.32 and *Actinia tenebrosa* XP_031565460.1). Support fell to 59% at the node joining them to iMucB. *Dendronephthya gigantea* XP_028416080.1 lay outside this larger group and contained two VWD matches and overlapping VWA/VWA_2 profiles. An RVT_1 match in evm.utg3797.32 (residues 190-437, E-value 3.3 × 10^−31^) raises questions about the gene model and the protein’s functional identity. All five remain unassigned.

PROSITE identified a single near-terminal CTCK domain in each of 18 proteins. SMART supported 12 assignments. A weak internal PROSITE match in *Hydra vulgaris* XP_004206639.3 (residues 2783-2861, normalised score 6.790) was excluded from the maps. PROSITE supported 13 of the 14 original CTCK annotations, including the match in *Pachyseris speciosa* at residues 3329-3415 (normalised score 12.828). Neither method detected an accepted CTCK in *Acropora digitifera* XP_015759787.1. Conversely, five proteins with no CTCK label in the original maps met the standard PROSITE threshold. All figures show the accepted PROSITE intervals. These predictions do not establish biochemical activity, and a missing match alone cannot establish biological absence.

### 2.7 iMucA and the anthozoan iMucB core persist across phylogenetic analyses

All eight maximum-likelihood analyses described in Section 4.9 recovered the five iMucA proteins as an exclusive group (100% SH-aLRT, 100% UFBoot2). The combined A/AB assemblage also formed an exclusive group throughout (100% SH-aLRT, 96-100% UFBoot2), although the AB records alone never did. All three cross-lineage analyses recovered the original 12 iMucB proteins as an exclusive group (99.8-100% SH-aLRT, 99-100% UFBoot2). ModelFinder selected WAG+R4 for four of the five initial analyses and WAG+R3 for the filtered cnidarian alignment.

Within iMucB, the 11-protein anthozoan core remained exclusive throughout (97.5-100% SH-aLRT, 96-100% UFBoot2). Both additional octocoral pairs, XP_028404417.1/XP_046856213.1 and XP_028403859.1/XP_046848663.1, retained 100% UFBoot2 support. How these pairs and *Hydra* XP_047137084.1 grouped with the core was less certain. UFBoot2 support for the expanded 16-protein group rose from 37% in the full cnidarian analysis to 55% after removal of one *Hydra* AB isoform. In the filtered unrooted tree with outgroups, the smallest group containing all 16 candidates on one side of a branch also included the choanoflagellate XP_004991631.1. Removing both outgroups restored the 16-protein split with 36% UFBoot2 support for the full alignment and 69% for the filtered alignment.

The two choanoflagellate outgroups never formed an exclusive pair in the initial likelihood analyses. Composition tests flagged 5-16 sequences per initial dataset at the unadjusted 5% threshold without identifying the cause of any topological differences. Across the three cross-lineage analyses, the branch joining iMucB to non-vertebrate chordates received 56-77% UFBoot2 support. With both outgroups present, no branch united iMucB with all sampled chordates. Without them, this grouping received 43.2% SH-aLRT and 62% UFBoot2 support. Thus, the original iMucB group persisted across analyses, while its deeper placement remained uncertain.

Independent realignment again resolved the anthozoan core more clearly than the full iMucB group. E-INS-i and L-INS-i yielded 1088 and 1087 columns, respectively, of which 672 and 671 remained after occupancy filtering. Across all four analyses, iMucA and A/AB each retained 100% SH-aLRT and UFBoot2 support, while AB records occupied several branches. Support for the anthozoan iMucB core (97.6-99.2% SH-aLRT, 98-99% UFBoot2) exceeded that for the expanded 16-record group (29.5-43.2% SH-aLRT, 50-61% UFBoot2).

Under LG+C20+F+G4, the smallest group containing all 16 records on one side of an unrooted branch also included XP_028416080.1. Support for iMucA and A/AB remained at 100% by both measures. The anthozoan core received 97.3% SH-aLRT and 97% UFBoot2 support. Because some mixture weights approached zero in IQ-TREE, this analysis served only as a test of sensitivity to model choice. Model adequacy remains unresolved.

The original 12 iMucB records formed an exclusive group in the smaller cross-lineage dataset but in none of the unconstrained trees for the expanded dataset. Constraining the 12 records to group together yielded AU p-values of 0.0867 for the full E-INS-i alignment and 0.0854 after occupancy filtering. Neither test rejected an exclusive group at the 5% threshold, leaving its status unresolved. For each alignment, constraining all 16 records to group together reproduced the unconstrained unrooted topology, with only numerical differences in optimised likelihood. Each test therefore had a single candidate topology containing the expanded group. The uncertainty lies in the relationships among *Hydra*, the octocoral pairs and the anthozoan core.

In all seven analyses, each octocoral pair received 100% support by both measures. The unadjusted composition test consistently flagged the same four sequences (XP_004206639.3, XP_031556696.1, XP_028416080.1 and XP_046859867.1). Mapping the alignments back to the source sequences revealed no column combining accepted first and second VWD regions, although the homology of individual aligned residues remains unresolved.

## 3 Discussion

### 3.1 Recognising mucin types across cnidarian species

The reef coral *Galaxea fascicularis* illustrates the difficulty of assigning a cnidarian mucin to a vertebrate family. Its iMucB-like protein shares the order of key assembly domains with human MUC2 and MUC6, yet one of its cysteines aligns with a bonding site in a third human mucin, MUC5AC. The nomenclature proposed here draws on patterns that recur among cnidarians themselves.

The clearest evidence for these patterns comes from comparing two parts of the same proteins. At the N-terminus, five coral sequences consistently grouped together as iMucA and 11 anthozoan sequences formed the core of iMucB. Further along the same proteins, beyond the regions used to infer the trees, LDLRA domains occurred in nine of the 11 core proteins and in none of the 12 iMucA and iMucAB candidates.

The three representative proteins also differ in how their PTS-rich regions are distributed. In *Acropora millepora* iMucA and *Hydra vulgaris* iMucAB, a single long PTS-rich stretch lies between the third VWD region and the terminal cystine knot. In *Actinia tenebrosa* iMucB, four separate stretches alternate with other domains (Figures 6 and 7). All three types therefore include candidates that meet the PTS criterion.

Elsewhere in the dataset, some sequences rich in serine and threonine fell short of the proline threshold, while others lacked any qualifying 100-residue window. The maps pinpoint regions in which to compare the extent and distribution of glycosylation.

The distinction between iMucA and iMucAB is more subtle. The five iMucA proteins consistently grouped together, whereas the iMucAB pattern recurred on several related branches. At the position of the second accepted TIL match in iMucAB, the iMucA sequences scored below the detection threshold. Yet these same sequences were predicted to adopt TIL-like folds, with reference-normalised scores overlapping those of the accepted iMucAB regions. A difference in the number of detectable matches is therefore insufficient evidence for the loss of a domain.

Within iMucB, the greatest uncertainty concerns where the additional octocoral pairs and *Hydra* join the anthozoan core. The suffix “-like” preserves the distinction between a protein’s position in the tree and the completeness of its domain architecture. It accommodates incomplete, atypical or uncertain records while reserving the full designation for candidates that meet all criteria, including a supported CTCK. The length and composition of PTS-rich stretches can vary within those criteria. How readily these definitions transfer to other species remains to be tested.

### 3.2 How might a coral mucin assemble?

The iMucB candidate from the soft coral *Dendronephthya gigantea* (XP_028403859.1) shares the full N-terminal pattern of VWD, C8 and TIL modules illustrated for human MUC2 (Figures 2b, 7 and 8a). Of the three cnidarian types, only iMucB combines two TIL matches in the second region with a further match after the third C8. In this coral, the latter match lies within ten residues of the third C8. In human MUC2, disulfide bonds between C-terminal cystine knots join subunits into dimers, which in turn polymerise through disulfide bonds in the third VWD region (Javitt et al. 2020; Gallego et al. 2023). The combination of this N-terminal architecture and a predicted CTCK in coral iMucB suggests a similar route to polymer formation (Figure 8b, c).

**Fig. 8.**
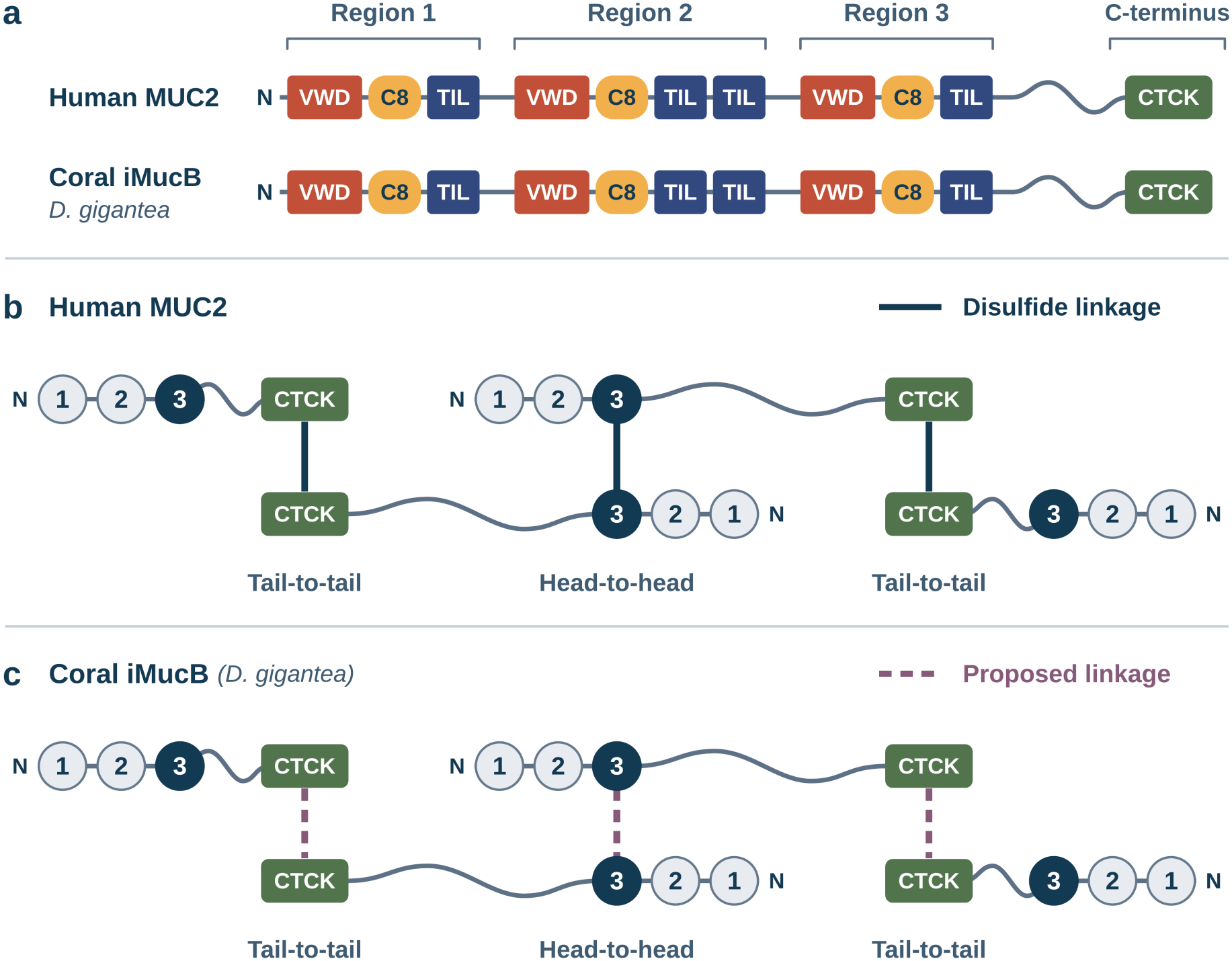
A model for the assembly of coral iMucB. (a) Human MUC2 and *Dendronephthya gigantea* iMucB (XP_028403859.1) share the order of the selected N-terminal modules (Figures 2b and 7). Red, orange and blue denote VWD, C8 and TIL, respectively. Green marks the C-terminal cystine knot (CTCK). Curved lines represent intervening sequences, including PTS-rich regions and, in MUC2, the fourth VWD assembly. (b) In human MUC2, disulfide linkages (solid lines) join subunits tail-to-tail at the CTCK and connect dimers head-to-head through region 3 (Javitt et al. 2020; Gallego et al. 2023). (c) Dashed lines indicate proposed linkages in coral iMucB. The circles numbered 1-3 correspond to the regions in panel a, and N marks the N-terminus. Each vertical line represents a junction irrespective of the number of bonds. The diagrams show connectivity only. The proposed coral linkages await experimental confirmation. ChatGPT (OpenAI, GPT-6) assisted with diagram code and layout. **Alt text:** A comparison of MUC2 and coral iMucB maps is followed by two chain diagrams. Solid lines mark known tail-to-tail and head-to-head junctions in human MUC2. Dashed lines mark the corresponding proposed junctions in *Dendronephthya gigantea*.

A second coral offers a clue to where an intersubunit bond might form. In the iMucB-like protein of *Galaxea*, C981 aligns with C1132 of human MUC5AC, which forms a disulfide bond with C1132 on the adjacent subunit (Trillo-Muyo et al. 2025). In *Hydra*, both iMucAB and iMucB-like proteins carry a cysteine aligned with C1088 of human MUC2, another site of intersubunit bonding (Javitt et al. 2020). At the opposite end of all three cnidarian proteins, cysteine pairs align with sites in the C-terminal regions of human MUC5AC, MUC2 or VWF.

The organisation of a mucin polymer also depends on how its dimers interact. In human MUC5AC, covalent bonds hold each dimer together, while TIL3 helps bring separate dimers into contact (Carpenter et al. 2021; Trillo-Muyo et al. 2025). In both cnidarian iMucB-like proteins examined at residue level, the second candidate N-terminal bonding site lies in a more divergent region. The disulfide partners, polymer architecture and properties of any resulting gel remain to be established.

Even closely related mucins differ in the domains available for other molecular interactions. Of the 11 proteins in the iMucB core, eight carried both LDLRA and F5/8 domains and ten met the PTS criterion. Across iMucB as a whole, 11 of 16 candidates carried LDLRA. In *Exaiptasia diaphana* KXJ12647.1, seven LDLRA matches flanked a single F5/8 region (Figure 6b). Five iMucB candidates lacked a detectable LDLRA domain, while the unassigned AIPCC7_14371.t1 carried one. Lang et al. (2016) also reported LDLRA and F5/8 domains in other VWD-containing proteins. Their distribution here links a shared assembly architecture to several combinations of potential interaction domains.

At the C-terminus, the cnidarian maps resemble human MUC6 in lacking the fourth VWD assembly that precedes the cystine knot in several other human mucins (Figure 1). Evidence for the knot itself varies among cnidarian records, and we did not independently verify CysD domains. In vertebrates, CysD domains vary in their calcium-binding sites and loop organisation. In MUC2, transglutaminase-mediated cross-linking stabilises interactions involving the second CysD domain (Khmelnitsky et al. 2023; Recktenwald et al. 2024), while an additional disulfide bond stabilises the MUC2 C-terminal assembly (Gallego et al. 2023). Variation outside the shared N-terminal regions could therefore influence how mucus is organised.

### 3.3 Mucin diversity beyond vertebrates

Lang et al. (2007) identified gel-forming mucin-like proteins in a sea anemone. A broader survey subsequently distinguished the vertebrate Muc2, Muc5 and Muc6 families but left the invertebrate proteins unassigned to those families, as shown in Figure 2 of Lang et al. (2016). Haridi (2022) documented the diversity of mucins within *Actinia tenebrosa*. By comparing species, we can now recognise a parallel with vertebrate mucin families. Proteins from different cnidarians group together by type, and some groups share features well beyond the sequences used to infer the trees. Several evolutionary histories could produce this pattern. It provides insufficient evidence for one-to-one orthology between iMucB and any particular human mucin.

Whether similar groups occur in sponges and ctenophores remains unclear. Among the studies examined here, none linked several recurring gel-forming mucin architectures to sequence groups across species in either lineage. Two *Mnemiopsis* sequences in Figure 3 and a recent preprint reporting mucin-related proteins in ctenophore mesoglea (Siwiecki et al. 2026) provide a starting point. Inferring when particular domains arose will also depend on the branching order of the earliest animal lineages (Redmond and McLysaght 2021; Schultz et al. 2023).

### 3.4 Did mucins diversify before the cnidarian-bilaterian split?

A common origin for the assembly regions of mucins would tell us little on its own about when these proteins diversified. A more informative question is which combinations of domains have persisted together as animal lineages diverged.

Within Cnidaria, the distribution of LDLRA domains follows the N-terminal sequence groups closely enough to favour inheritance and subsequent modification of a shared architecture. Unrelated proteins can acquire mucin properties independently through the addition of PTS-rich repeats (Pajic et al. 2022). That process alone, however, would leave unexplained why the sequence groups also differ in the distribution of domains outside the repeats.

Across more distant lineages, simply counting VWD domains tells us little about the timing of diversification. Both ctenophore proteins illustrated in Figure 7 contain three VWD domains (Lang et al. 2016). The two *Mnemiopsis leidyi* diagrams also show two N-terminal TIL regions. A C8 appears in the first region of ML0322_B but is absent from the annotation of ML0322_A. Before interpreting this difference as a gain or loss, both proteins would need to be annotated using the same criteria.

A more detailed resemblance emerges when the modules are read in sequence. Fourteen of the 16 iMucB candidates share the order of VWD, C8 and TIL modules in the first two assembly regions of human MUC2 and MUC6. In both *Actinia* proteins and four octocoral proteins, a TIL also follows within ten residues of the third C8. Thus, the close spacing illustrated for *Actinia* in Figure 7 recurs in the anthozoan core and two well-supported octocoral pairs, even though the branches connecting them remain uncertain.

The order of these modules and the positions of individual cysteines may both have been inherited from a common precursor of cnidarian and human gel-forming mucins. The deeper branches of the trees are compatible with two histories. A single ancestral mucin may have diversified independently in cnidarians and bilaterians. Alternatively, several gel-forming mucins may already have existed in their last common ancestor, with subsequent changes to the arrangement of domains in each lineage.

A rooted gene tree could place the duplications before or after the divergence of cnidarians and bilaterians. Broader sampling should include other VWD-containing proteins, particularly SCO-spondins, which resemble invertebrate mucin-like proteins (Lang et al. 2016). Human MUC2 and VWF show how related regions can contribute to different extracellular structures (Javitt and Fass 2022). The similarities in Figure 7 leave function, orthology to individual vertebrate mucins and the direction of change among cnidarian types unresolved.

Independent realignment, occupancy filtering and a profile-mixture model consistently recovered iMucA and the anthozoan iMucB core. Support for the original 12-member and expanded 16-member iMucB groups depended on sequence and model choice. These analyses test the sensitivity of results obtained from the same fragments. Composition warnings and near-zero mixture weights warrant caution about model fit. Realignment kept the first two VWD repeats separate, although the homology of individual residues remains uncertain.

Some uncertainty stems from the gene models themselves. The composition survey covered all 42 records, with detailed PTS maps for the three examples in Figure 7. The inferred boundaries depend on the window criteria, and some sequences lack complete termini. Two *Hydra* iMucAB records represent isoforms of one gene. Whether other similar sequences represent distinct genes remains unclear, given the frequency of tandem duplications in corals (Noel et al. 2023). Structural predictions cover selected fragments and reference folds. Local confidence varies with fragment boundaries, and agreement between predictions cannot establish native disulfide bonds.

### 3.5 From sequence to biological function

The alignment of *Galaxea* C981 with human MUC5AC C1132 suggests that C981 may link neighbouring subunits in the coral protein. The corresponding candidates in the two *Hydra* proteins aligned with human MUC2 are C1531 and C1406. Identifying the bonding partners of these cysteines would reveal whether the resemblance extends to the chemistry of assembly.

The distribution of these proteins may be equally informative. Single-cell and extracellular matrix data for *Nematostella*, together with observations of environmentally responsive mucus shedding, offer a way to relate cnidarian mucin types to tissues and developmental stages (Bergheim et al. 2025; Cole et al. 2024; Lachnit 2026). Comparisons across epithelial, gastrovascular and internal extracellular sites could reveal whether variation in TIL regions, terminal cystine knots and LDLRA repeats accompanies differences in assembly or interactions with surrounding tissues.

### 3.6 Conclusions

The names iMucA, iMucAB and iMucB distinguish three recurring domain architectures in candidate cnidarian gel-forming mucins. Five coral proteins consistently grouped as iMucA, and 11 anthozoan proteins formed a stable core within iMucB. The iMucAB pattern spanned several related branches. Many iMucB proteins share the order of assembly domains found in human MUC2 and MUC6. In *Galaxea* and *Hydra*, the resemblance extends to individual cysteines at sites where human airway and intestinal mucins form bonds between molecules. These sites may preserve a feature of mucin assembly that dates back more than half a billion years. Whether the last common ancestor of corals and humans already possessed several distinct gel-forming mucins remains an open question.

## 4 Materials and Methods

### 4.1 Candidate selection and domain annotation

Searches of the National Center for Biotechnology Information (NCBI, https://www.ncbi.nlm.nih.gov/) and ReefGenomics (http://refuge2020.reefgenomics.org/) databases identified candidate cnidarian gel-forming mucins. For a subset of NCBI entries, we checked protein identifiers and species names against the linked gene records. The initial HMMER screen used Pfam 31.0 profiles for VWD (PF00094), C8 (PF08742) and TIL (PF01826). Proteins with repeated VWD-associated modules were subsequently inspected for PTS-rich tandem repeats. Manual assessment considered domain order, available CTCK annotations and a threshold of >40% combined serine and threonine in the repeat region. Short and potentially incomplete records were retained.

The original domain maps, drawn in Illustrator for Biological Sequences (IBS), show Pfam matches with E-values <0.0001 in Motif-finder (https://www.genome.jp/tools/motif/). Figure 1 was prepared in IBS 2.0 (Xie et al. 2022). The cnidarian maps are scaled to sequence length, with overlapping matches on separate tracks. Figure 7 compares their architectures and PTS-rich regions with those of human mucins (Figure 1) and ctenophore proteins (Lang et al. 2016).

ChatGPT (OpenAI, GPT-6) assisted with code for sequence processing, domain annotation checks, phylogenetic and structural analyses, cysteine mapping and figure preparation.

### 4.2 Protein records and domain verification

Of the 42 protein sequences we compiled, 31 were retrieved by NCBI accession and version, six came from our FASTA files and five were retrieved by identifier from ReefGenomics or CnidoSite. Nine of the 11 locally named sequences matched public records exactly.

For all 42 sequences, GenomeNet MOTIF Search supplied Pfam scores and one-based inclusive coordinates for matches with independent E-values <0.0001. Counts refer to profile matches because several can overlap a single domain, while one interval can span multiple epidermal growth factor (EGF) repeats.

ScanProsite (CTCK_2, PS01225, https://prosite.expasy.org/PS01225) and SMART (CT, SM00041, https://smart.embl.de/) provided independent CTCK predictions for comparison with the original maps. PROSITE level 0 matches (normalised score ≥8.5) qualified for inclusion, whereas weak level -1 matches (≥6.5) were analysed separately. Only SMART CT hits marked visible|OK counted as support.

### 4.3 Selection of phylogenetic markers

Both phylogenies used the first two N-terminal VWD regions and adjacent conserved residues. The third VWD assembly varied in domain order and was therefore excluded. The alignments also omitted PTS-rich repeats, which can arise independently in unrelated proteins (Pajic et al. 2022).

All but one cnidarian fragment matched a contiguous source segment exactly. The KXJ12647.1 fragment matched residues 188-849 after omission of three unknown residues at positions 271, 425 and 556.

### 4.4 Cross-lineage phylogeny

The cross-lineage dataset comprised 22 cnidarian, 20 vertebrate, two ctenophore and four non-vertebrate chordate sequences, with two choanoflagellate sequences as outgroups (Supplementary Table S1). MUSCLE (Edgar 2004) in MEGA11 (Tamura et al. 2021) aligned the 50 sequences across 1111 positions. From this alignment, we inferred a neighbour-joining tree using amino acid p-distances and pairwise deletion of gaps and missing data. Branch support estimates used 1000 bootstrap replicates.

### 4.5 Cnidarian phylogeny

Applying the same methods to 33 cnidarian sequences and two choanoflagellate outgroups yielded a 1207-position alignment and neighbour-joining tree.

### 4.6 Mucin type assignment

Full assignment required three VWD/C8 pairs in N-to-C order followed by a PROSITE level 0 CTCK ending within the final 10% of the sequence. Candidates also required at least one PTS-rich window (Section 4.8) and the type-specific TIL arrangement.

All three types require a TIL region after the first C8. In iMucA, this is the only accepted TIL. Between the second C8 and third VWD, iMucAB requires one further TIL and iMucB two. After the third C8, iMucB requires at least one TIL, whereas iMucA and iMucAB permit none. Overlapping matches counted as one region.

Each VWD and C8 match, and each TIL match in the first two regions, had to span ≥80% of the longest observed consensus alignment (156 positions for VWD, 68 for C8, 55 for TIL and 53 for TIL_OTOGL_Mucin). Sensitivity analyses used 70% and 90% thresholds.

Classification combined architecture and sequence. Candidates that failed a criterion, were marked partial or had a core match at either terminus received the suffix “-like”. Group counts and support values include these records.

For comparison with human mucins, we recorded the order of VWD, C8 and TIL domains in all 16 iMucB candidates, along with the distance and intervening modules between the third C8 and the next TIL. Low-density lipoprotein receptor class A (LDLRA) and factor V/VIII type C (F5/8) domains were mapped relative to the aligned fragments. Neither determined type assignment.

### 4.7 Sensitivity of TIL detection

To assess how the detection threshold affected TIL counts, we screened all 12 iMucA and iMucAB sequences twice with PyHMMER 0.12.3 (PF01826.25, Z = domZ = 1, seed 42). The initial hmmscan used 24.5-bit sequence and domain gathering thresholds. The second retained null2 correction, disabled the MSV, Viterbi, Forward and composition-bias filters and set T = domT = 0 bits. Weak matches were tabulated separately. NCBI records confirmed both *Hydra* isoforms.

Within each protein, accepted TIL matches nearer the N-terminus served as references for positive-scoring matches between the second C8 and the third VWD (or the third C8 if VWD3 went undetected). Mapping residues to the 55 model positions identified those corresponding to the ten consensus cysteines.

### 4.8 Mapping PTS-rich regions

Figure 7 maps PTS-rich regions downstream of the third VWD assembly in *Acropora millepora* XP_044181992.1 (iMucA), *Hydra vulgaris* XP_047137778.1 (iMucAB) and *Actinia tenebrosa* XP_031570800.1 (iMucB). The scan used 100-residue windows at one-residue intervals and excluded windows overlapping accepted Pfam or PROSITE matches. Adjacent or overlapping windows containing ≥40% S+T and ≥5% P were merged. The subsequent scan covered all 42 sequences in full, counting windows meeting both thresholds separately from those meeting the original >40% S+T criterion.

### 4.9 Maximum-likelihood sensitivity analyses

Maximum-likelihood analyses in IQ-TREE 2.4.0 (Minh et al. 2020) tested the stability of the neighbour-joining groups. ModelFinder Plus selected nuclear amino acid models by the Bayesian information criterion (Kalyaanamoorthy et al. 2017). Branch support estimates used 1000 ultrafast bootstrap replicates refined by nearest-neighbour interchange (UFBoot2 + BNNI) (Hoang et al. 2018) and 1000 Shimodaira-Hasegawa-like approximate likelihood ratio test (SH-aLRT) replicates (seed 20261118).

Each alignment was analysed in full and after filtering for ≥80% standard amino acid occupancy, leaving 658 cross-lineage and 674 cnidarian positions. A fifth analysis omitted *Hydra* isoform XP_047137780.1 from the cnidarian alignment but retained XP_047137778.1.

The full cross-lineage and both cnidarian analyses were repeated without outgroups, retaining the same models and columns. For each tree, we recorded composition warnings and checked group membership on both sides of every unrooted branch.

### 4.10 Structural comparisons of weak TIL matches

For each of the 12 iMucA and iMucAB candidates, ESMFold v1 (Lin et al. 2023) predicted structures for an accepted N-terminal TIL and the interval in Section 4.7. Each unique fragment was modelled once. Separate models of nine weak iMucA matches included 20 flanking residues on each side.

Comparisons with AlphaFold Database models required identical sequences (Varadi et al. 2024). For *Pocillopora damicornis* XP_027054112.1, OmegaFold model 2 (Wu et al. 2022) also modelled the accepted and two weak TIL regions (ten cycles, 15 pseudo-MSA sequences, deterministic mask rate 0.12).

US-align (Zhang et al. 2022) aligned each core and flanked segment to *Ascaris* TIL structures (1ATA and 1EAI) and human MUC2 TIL1 and TIL2 (7POV) (Javitt et al. 2020). Alternative folds included MUC2 E1 and E-prime (7POV and 7A5O), Kunitz (5PTI) and EGF (1EGF). Predictions for the full experimental sequences of 1ATA, 5PTI and 1EGF served as controls. Comparisons used TM-scores normalised to each length, aligned lengths, root-mean-square deviation, sequence identity and local confidence, with no universal cut-off.

### 4.11 Realignment and tests of group boundaries

MAFFT 7.526 (Katoh and Standley 2013) independently realigned 33 ungapped cnidarian fragments without outgroups. Both E-INS-i and L-INS-i alignments (1000 iterative refinements each) were analysed before and after applying the 80% occupancy filter. Each alignment was checked for columns combining the first and second VWD regions. Model selection and support estimation followed Section 4.9 (seed 20261119). Reanalysing the full E-INS-i alignment under LG+C20+F+G4 (Le et al. 2008) tested sensitivity to model choice.

For each 33-sequence E-INS-i alignment, separate constraints required either the original 12 or all 16 iMucB sequences to form an exclusive group. Under the selected model, IQ-TREE compared distinct constrained and unconstrained trees using approximately unbiased tests (Shimodaira 2002) with 10,000 RELL replicates.

### 4.12 Mapping cysteines to human assembly sites

Exact sequence matches located the aligned fragments within *Hydra vulgaris* XP_047137778.1 (iMucAB), *Hydra vulgaris* XP_047137084.1 (iMucB-like) and *Galaxea fascicularis* gfas1.m1.5351.m1 (iMucB-like). Annotated pairwise alignments then mapped cysteines to human MUC2 (UniProt Q02817, sequence version 3), MUC5AC (P98088, version 4) and von Willebrand factor (VWF, P04275, version 4) for comparison with published assembly structures and CTCK intervals.

## Supporting information

Mucin data

## Data Availability

Supplementary Data S1-S21 include the sequences, alignments, trees and analysis code. Version 1 of the Mendeley Data record is available at https://doi.org/10.17632/g58nvmn6t7.1. The supplementary PDF contains Supplementary Table S1 and an index to Supplementary Data S1-S21.

## Acknowledgements

We thank Gunnar C. Hansson and Deborah Fass for their encouragement and insightful discussions. Deborah Fass also provided annotated sequence comparisons and examined cysteines implicated in mucin assembly.

## Use of generative AI and AI-assisted technologies

ChatGPT (OpenAI, GPT-6) assisted with literature searches, drafting and editing. The Methods and accompanying files document the computational procedures, inputs and verification records. Figures were generated programmatically from recorded data and cited schematics. ChatGPT also assisted with the code described in Section 4.1, preparation of the diagrams and formatting for submission. The authors take responsibility for the scientific interpretation, accuracy and final content of the manuscript.

## Author contributions

**Josephine M. Oakley** Conceptualization, Methodology, Investigation, Formal analysis, Data curation, Visualization, Writing - original draft, Writing - review & editing.

**John C. Bythell** Conceptualization, Supervision, Writing - review & editing.

**J Grant Burgess** Supervision, Writing - review & editing, Project administration (publication coordination).

