## Supplementary material for "From corals to humans: the ancient origins of mucus?": Mucin data: DEPOSIT_DESCRIPTION.txt

Research data supporting “From corals to humans: the ancient origins of mucus?” by Josephine M. Oakley, John C. Bythell and J Grant Burgess.

Contents
Supplementary Table S1 lists all 50 sequence identifiers and taxon labels in Figure 3 order. Its CSV copy is in Tables/Supplementary_Table_S1.csv. Supplementary Data S1 is the original sequence alignment.
S1–S8: original alignments (50 × 1111; 35 × 1207), MEGA sessions, settings, label crosswalk and portable NJ trees.
S9–S10: 42 proteins, sequences, Pfam/CTCK reports and coordinates: 518 Pfam and 18 PROSITE intervals. Overlaps are not independent domains.
S11–S12: architecture/tree audit, targeted TIL check and historical assignments.
S13: eleven local identifiers; nine exact public matches and two unresolved Aiptasia annotation releases.
S14: PTS composition and mapped spans for three representatives.
S15: eight likelihood sensitivity analyses, inputs, models, trees and fragment mappings.
S16: accepted and weak TIL-profile comparisons and cysteine correspondence.
S17: all 42 records; 36 have >40% S/T windows and 32 meet >=40% S/T plus >=5% P outside accepted profiles. Failed thresholds do not prove absence.
S18: TIL structural assessment, ESMFold/OmegaFold predictions, public AlphaFold comparisons and confidence/boundary checks.
S19: independent MAFFT alignments, seven likelihood scenarios, constraints, AU tests, AIP-exclusion analyses and B-group module-order audit.
S20: three annotated assembly comparisons: Hydra XP_047137778.1, Hydra XP_047137084.1 and Galaxea gfas1.m1.5351.m1. Annotated notes with revised Galaxea wording, sequences, 11 cysteine correspondences, coordinate crosswalks and verification code.
S21: current strict type labels, all 42 outcomes, 85-tip crosswalk, core-profile span screen and label-only Newick/PDF exports of all 17 trees.
Sequences, Tables and Source: FASTA/CSV exports, scripts and checksums. Both manifests describe and hash package files and nested archive contents.

Scope
The candidate collection was assembled in 2023 (corrected year); later checks concern these proteins, not an exhaustive survey. S1–S20 retain the same sequence and numerical evidence. Historical labels/year statements inside them are superseded by S21.

A/AB/B groups contain 2/2/5 full-pattern and 3/5/11 corresponding “-like” records. Full-pattern criteria require ordered VWD/C8/TIL support, accepted CTCK and PTS enrichment. “Like” qualifies evidence; it does not prove truncation. PTS length may vary. Sequence-group memberships and tree support are unchanged. A and an anthozoan B core are supported; broader B boundaries remain provisional and AB is not exclusive. A/AB labels do not establish biological TIL copy numbers.

S20 supports predicted assembly potential, not measured disulfide connectivity, glycosylation or gel properties. ChatGPT assisted with code, processing and documentation; inputs and outputs are archived.

Two AIP source releases remain unresolved. See README and RIGHTS_AND_ATTRIBUTION.md for provenance and reuse limits.
