## Supplementary material for "From corals to humans: the ancient origins of mucus?": Mucin data: README.md

# Cnidarian mucin domain architectures and archived phylogenetic analyses

Research data supporting “From corals to humans: the ancient origins of mucus?” by Josephine M. Oakley, John C. Bythell and J Grant Burgess.

The creators of this dataset are listed separately in DATASET_METADATA.json. Documentation updated on 22 December 2026.

## Supplementary Table S1

Supplementary Table S1 lists all 50 sequence identifiers and taxon labels in Figure 3 order. Its CSV copy is in Tables/Supplementary_Table_S1.csv. Supplementary Data S1 is the original sequence alignment. The two columns reproduce Supplementary Table S1 in the supplementary PDF. All 50 identifiers follow the top-to-bottom order of the cross-lineage tree, as checked against S7 and the current tip crosswalk in S21.

This update changes only the documentation and file manifest and adds the table export. All 21 numbered supplementary data files are byte-for-byte identical to those in the supplied research archive.

## Contents

- Supplementary/S1–S8: the two original amino acid alignments (50 sequences × 1111 positions; 35 sequences × 1207 positions), original MEGA sessions, recorded settings, 85-tip label crosswalk and portable Newick transcriptions.
- Supplementary/S9–S10: current verification of 42 cnidarian protein records, Pfam and targeted CTCK reports, source sequences, coordinates and scripts. The figure-mapping table has 536 profile intervals (518 Pfam and 18 PROSITE CTCK). Overlap does not establish independent biological domains.
- Supplementary/S11–S12: architecture/tree membership audit and targeted TIL check supporting documented type assignments. Historical and current assignments are distinguished.
- Supplementary/S13: subsequent source-provenance checks for eleven local identifiers; nine exact public protein matches and two unresolved Aiptasia annotation-release records.
- Supplementary/S14: direct PTS sequence-composition documentation for the three Figure 7 representatives, with source sequences, window counts, supported spans, parameters and reproducible code.
- Supplementary/S15: eight new maximum-likelihood sensitivity analyses, original and derived inputs, model-selection/run outputs, bootstrap trees, support summaries, cladograms, fragment-to-source mappings and reproducible scripts.
- Supplementary/S16: position-specific comparison of accepted and weak TIL-profile evidence in all twelve A/AB records, with exact intervals, scores, model-position alignments, cysteine correspondence and a diagram.
- Supplementary/S17: whole-record S/T and PTS composition check for all 42 archived proteins, including exact window counts, profile exclusion, qualifying spans, input hashes and reproducible code.
- Supplementary/S18: TIL structural assessment of all twelve A/AB records, including public-source sequence checks, ESMFold predictions, targeted OmegaFold checks, exact-segment public AlphaFold comparisons, experimental reference folds, boundary-sensitivity analyses and reproducible code.
- Supplementary/S19: independent MAFFT E-INS-i/L-INS-i alignments, seven likelihood sensitivity analyses, original/expanded B constraints and approximately unbiased tests, AIP-record exclusion analyses, selected iMucB module-order audit, source-coordinate projections and reproducible commands.
- Supplementary/S20: three annotated assembly-region comparisons, exact sequence checks, 11 candidate cysteine correspondences, full-coordinate mappings, source-note discrepancies and an offline verification script.
- Supplementary/S21: strict current type labels, all 42 outcomes, archived core-profile span checks, 85-tip label crosswalk and label-only exports of all 17 trees.
- Sequences: an accessible FASTA export of the 42 archived domain-catalogue proteins and sequence hashes.
- Tables: CSV exports of all six S9 workbook sheets, preserving their existing rows and blank cells, plus the S13 source crosswalk, S14 PTS tables, S15 likelihood/mapping summaries, S16 TIL comparisons, S17 composition tables, S18 structural summaries, S19 alignment/group-boundary results S20 assembly-site crosswalks and S21 curation tables. The XLSX file remains the formatted reference.
- Source: membership-audit script and its current/historical assignment and profile inputs.

S1–S19 are preserved byte-for-byte. Two interpretive passages in the S20 Galaxea note use Deborah Fass’s wording for publication. The sequence and residue mappings are unchanged. Their internal historical notes and figure numbers remain part of the original evidence record; read Supplementary/README.txt for the current figure-number mapping. The deposited collection was assembled in 2023. Current verification documents later checks of those same candidates and is not a new exhaustive survey. S15 adds new maximum-likelihood inference and ultrafast-bootstrap/SH-aLRT support calculations using the archived alignments and specified sensitivity variants. The original neighbour-joining outputs remain unchanged. No new candidate search, realignment or Pfam/PROSITE profile search was performed for S15/S16. S14 is a descriptive PTS composition check; S16 compares archived TIL matches.

## Interpretation and limitations

The manuscript treats architecture and sequence clustering as complementary evidence. The archived neighbour-joining trees support the inspected iMucB and curated iMucA groups. S15 supports iMucA throughout its sensitivity analyses and the original 12-protein iMucB group in the smaller cross-lineage analyses, but the expanded 16-protein iMucB boundary is weak or absent under some settings. Its original eleven-protein anthozoan core remains strongly supported. iMucAB is an operational accepted-profile category within the related assemblage, not a demonstrated exclusive clade. S16 finds weak TIL-like sequence in all five A records. S18 adds computational support for TIL-like folds in these weak regions. iMucA and an anthozoan iMucB core remain strongly supported after realignment and AIP exclusion. The broader B boundary remains provisional; AB is not exclusive. The original twelve-record B set is supported in the smaller cross-lineage dataset but is not an exclusive subset of the expanded trees. A/AB labels therefore distinguish accepted-profile patterns and sequence relationships, not verified TIL copy-number classes; neither profile non-detection nor model agreement demonstrates biological domain loss. A category label does not by itself establish a separate evolutionary family. Domain predictions and gene-model completeness remain distinct from experimental validation.

S13 documents the exact scope of source verification. AIPCC7_14371.t1 and AIPCC7_1694.t1 retain their supplied identifiers because the source annotation release could not be established by exact matches in the checked public releases. Some legacy ReefGenomics proteins have exact public protein-file matches but no verified INSDC assembly/contig counterpart in this check. Associated raw-read projects are explicitly labelled and are not presented as protein accessions. The sequences used in the study are included, so these limitations are visible and reproducible.

S14 directly documents PTS-rich stretches in one representative of each proposed type. Acropora iMucA and Hydra iMucAB have long supported spans before CTCK; Actinia iMucB has four separated downstream spans. The sequence composition supports their presence and placement. Span boundaries depend on the stated window criteria, and O-glycosylation was not measured. S14 mapped only these three representatives; S17 separately evaluates composition across all 42 records.

## Reuse and reproducibility

Open FASTA and Newick files with any compatible sequence/tree software; S6 resolves the stable tip identifiers. MEGA sessions preserve the original settings and outputs. S9 opens in a spreadsheet application. Unpack S10–S21 to inspect individual raw reports and local scripts. FILE_MANIFEST.csv describes and hashes each top-level package file; NESTED_ARCHIVE_MANIFEST.csv describes and hashes every file within the supplementary archives.

The membership audit uses the S21 current assignment table when present, preserves its historical comparison columns, and requires Python 3 and its standard library:

    python Source/Architecture_tree_audit.py --package . --output audit_rerun

S13/verify_source_matches.py (after extracting that archive) validates nine exact matches offline; adding --download downloads public proteomes and repeats the comparisons. It does not assign the two unresolved Aiptasia identifiers. S12's archived local_til_check.py requires pyhmmer; its model, inputs, thresholds and original raw outputs are included. Run archived scripts in a copy of their extracted folder, since some write beside their inputs. Historical S10 scripts retain their original working-path assumptions and are supplied as original analysis records, not promised as turnkey commands.

After extracting S14, run `python pts_sequence_check.py` in a copy of its folder to reproduce the composition tables and JSON summary. It requires only Python 3 and its standard library.

After extracting S15, consult its README for exact input regeneration, IQ-TREE 2.4.0 reruns and branch-membership checks. All eight outcomes, including weak or conflicting relationships, are retained. After extracting S16, run `python compare_til_regions.py --package .` to reproduce its tables from the unchanged archived inputs. The original alignment-to-source discrepancy for KXJ12647.1 is explained by omission of three unknown X residues; exact positions are documented in S15.

S17 records 36 proteins with >40% S/T windows and 32 meeting the combined >=40% S/T and >=5% P criterion, outside accepted profile intervals. All three proposed types have qualifying PTS-rich members. Six records meet neither 100-residue rule; four have S/T-rich sequence without satisfying the proline criterion. These are descriptive operational thresholds, not a universal mucin definition or evidence of biological absence. Run `python pts_catalogue_check.py --package .` in an extracted S17 copy to reproduce all results. S14 Figure 7 spans remain unchanged.

S18 archives the structural predictions and all comparison inputs. Its README explains offline reproduction with Python, Biopython, NumPy and US-align, and distinguishes original context predictions from subsequent boundary checks. All models are predictions; exact domain boundaries, disulfide bonding and activity were not experimentally measured.

Source datasets and model resources retain their original rights and provenance. See RIGHTS_AND_ATTRIBUTION.md before reuse. The repository record determines the DOI and version for each release.

S19 adds independent realignment and seven new IQ-TREE analyses (fifteen sensitivity scenarios across S15/S19), four constrained searches and two approximately unbiased test sets. Original sequence residues, accepted calls and category assignments remain unchanged. Its README explains `verify_archived.py` (Python standard library), `summarize.py` (Biopython) and `reproduce.py` (MAFFT and IQ-TREE). The archived outputs identify the actual analyses; re-inference is not expected to be byte-identical across platforms. The two initial failed launches before alignment completion are recorded separately and do not contribute results. Source-record exclusion tests assess dependence on those records, not their annotation-release provenance.

S20 verifies supplied comparisons for Hydra vulgaris XP_047137778.1 (iMucAB), H. vulgaris XP_047137084.1 (iMucB-like) and Galaxea fascicularis gfas1.m1.5351.m1 (iMucB-like). All three full sequences and 68 aligned cnidarian segments match the archived records exactly; 68 vertebrate segments map exactly to the checked UniProt references. Eleven highlighted cysteine correspondences support predicted disulfide-linked assembly. The second N-terminal site in each iMucB-like example remains tentative. Exact cnidarian connectivity and gel properties were not measured, and no iMucA example was examined. No new alignment or domain annotation was performed. Source notes are preserved unchanged; derived tables resolve a reversed row heading and mixed fragment/full numbering. After extraction, run `python scripts/verify_assembly_comparisons.py --package . --output audit_rerun` using Python 3 and its standard library.

## Preparation and computational assistance

Current type suffixes and the collection-year correction are documented in S21, prepared on 19 November 2026. S1–S20 retain the same analytical evidence. ChatGPT (OpenAI; GPT-6) assisted with analysis and verification code, record processing and documentation. The archive preserves source sequences, software outputs, parameters and scripts so that the reported results can be checked without relying on conversational assertions. S18 contains explicitly labelled computational structure predictions. Automated checks do not replace author review of the methods and interpretation. ChatGPT assisted with the 22 December 2026 documentation update, table export and file checks.

## Current type labels (S21)

The collection year is 2023, correcting earlier documentation. S21 is authoritative for current type suffixes: 2 iMucA, 2 iMucAB and 5 iMucB full-pattern records; 3, 5 and 11 corresponding “-like” records. Ten suffixes change without altering sequence-group memberships. Full-pattern criteria require ordered VWD/C8/TIL support, accepted near-terminal CTCK and PTS enrichment, with a conservative core-profile span screen. PTS length and composition may vary. Every qualification is given per record; missing annotation does not prove biological truncation. The two full-pattern AB proteins are Hydra isoforms.

The sequences, numerical profile intervals, PTS spans and tree results in S1–S20 are unchanged. Historical labels and earlier collection-year statements inside them are retained as original records and superseded by S21. Current tree-tip labels, 17 Newick/PDF exports and reversibility checks are supplied in S21. This revision performs nomenclature curation and presentation exports, not new tree inference or domain annotation.

Reproduce the current curation: `python Source/audit_type_labels.py --package . --output type_label_audit_rerun`. Use the S21 label crosswalk when reading earlier tables, structure predictions or cysteine notes.
