## Supplementary material for "From corals to humans: the ancient origins of mucus?": Mucin data: RIGHTS_AND_ATTRIBUTION.md

# Rights and attribution

The authors' original tabulations, crosswalks and documentation are prepared for release under Creative Commons Attribution 4.0 (https://creativecommons.org/licenses/by/4.0/). Author-created analysis scripts are provided for reproducibility and reuse under the MIT terms below. No authorship or ownership of public source records or third-party models is claimed.

Third-party material remains subject to its original terms: NCBI/INSDC records, ReefGenomics and CnidoSite protein records, Pfam/InterPro models, PROSITE models and SMART/GenomeNet reports. Their source identifiers, URLs and original attribution are retained in S9–S13. The dataset licence does not override those rights. Cite the source genome studies and relevant database/method papers when reusing those materials. Historical source records are included only as scientific evidence for the reported analyses; whole source proteomes are not redistributed in the new S13 check. No literature figures or article PDFs were added to this deposit.

MIT terms for author-created scripts: Copyright (c) 2026 Josephine Oakley and contributors. Permission is hereby granted, free of charge, to any person obtaining a copy of this software and associated documentation files, to deal in the Software without restriction, including without limitation the rights to use, copy, modify, merge, publish, distribute, sublicense, and/or sell copies, and to permit persons to whom the Software is furnished to do so, subject to inclusion of this copyright and permission notice in all copies or substantial portions. THE SOFTWARE IS PROVIDED “AS IS”, WITHOUT WARRANTY OF ANY KIND, EXPRESS OR IMPLIED, INCLUDING BUT NOT LIMITED TO MERCHANTABILITY, FITNESS FOR A PARTICULAR PURPOSE AND NONINFRINGEMENT. IN NO EVENT SHALL THE AUTHORS OR COPYRIGHT HOLDERS BE LIABLE FOR ANY CLAIM, DAMAGES OR OTHER LIABILITY ARISING FROM, OUT OF OR IN CONNECTION WITH THE SOFTWARE OR THE USE OR OTHER DEALINGS IN THE SOFTWARE.


S18 adds newly generated structure predictions, exact-region public AlphaFold DB models and experimental coordinates from wwPDB/RCSB PDB (1ATA, 1EAI, 5PTI, 1EGF, 7POV and 7A5O). AlphaFold DB models are attributed to AlphaFold DB/DeepMind and EMBL-EBI under their CC BY 4.0 terms. UniProt Q02817 provides the MUC2 mapping reference. Source accessions, sequence equality checks, original coordinates, method citations and request metadata are retained. ESMFold, OmegaFold and US-align software and model weights retain their own licences; the large model weights are not redistributed. S18's README and reference registry provide detailed attribution. New figures are data-derived drawings, not copied literature figures or generated experimental images.

S19 adds derived MAFFT alignments, IQ-TREE inference outputs and original scripts/plots. Source protein sequences retain their original rights and attribution. MAFFT, IQ-TREE and Biopython are cited; their executables are not redistributed in the research archive.

S20 includes three annotated comparison documents whose creator metadata identifies Deborah Fass, acknowledged in the manuscript, and retains their source attribution and original rights. Two interpretive passages in the Galaxea document use Deborah Fass’s wording for publication. The dataset licence does not relicense those notes or imply independently verified authorship or permission beyond the supplied records. Current UniProt Q02817, P98088 and P04275 sequences are retained as mapping references with source URLs and sequence versions. Derived coordinate tables and the verification script document the authors’ use of those comparisons. No article PDFs or literature figures are redistributed.
