## Supplementary material for "From corals to humans: the ancient origins of mucus?": Mucin data: Architecture_tree_audit.py

```
from pathlib import Path
import re,json,csv,hashlib
from collections import Counter
import argparse
ap=argparse.ArgumentParser(description='Inspect archived Newick membership and existing architecture calls; no inference.')
ap.add_argument('--package',type=Path,default=Path(__file__).resolve().parents[1])
ap.add_argument('--output',type=Path,default=Path('Tree_audit'))
args=ap.parse_args();P=args.package;W=args.output;W.mkdir(parents=True,exist_ok=True)
rows=list(csv.DictReader(open(P/'Supplementary/Supplementary_Data_S6_Sequence_Label_Crosswalk.csv')))
proteins={r['Protein identifier']:r for r in csv.DictReader(open(P/'Source/Mucin_Proteins.csv'))}
hits=json.loads((P/'Source/figure_profile_matches.json').read_text())
norm=lambda s:re.sub('[^a-z0-9]','',s.lower())
def ident(r):
 h=norm(r['identifier_bearing_source_header']); options=[p for p in proteins if h.startswith(norm(p)) or (p.endswith('.1') and h.startswith(norm(p[:-2])))]
 assert len(options)<=1,(h,options)
 return options[0] if options else r['identifier_bearing_source_header']
groups={p:g for _,g,ids in json.loads((P/'Source/group_memberships.json').read_text()) for p in ids}
extraB=['XP_028404417.1','XP_028403859.1','XP_046856213.1','XP_046848663.1']
for p in extraB:groups[p]='iMucB (Figure 4 extension)'
for p in ['XP_047137780.1','XP_046859867.1']:groups[p]='iMucAB'
current_labels={}
current_csv=P/'Source/Current_type_assignments.csv'
if current_csv.exists():
 current_labels={r['identifier']:r for r in csv.DictReader(current_csv.open())}
 for ac,r in current_labels.items():
  if r['current_label'].startswith('iMuc'):groups[ac]=r['current_label']
historical={p:g for _,g,ids in json.loads((P/'Source/Type_correction/historical_group_memberships.json').read_text()) for p in ids}
for p in extraB:historical[p]='iMucB (Figure 4 extension)'
for p in ['XP_047137780.1','XP_046859867.1']:historical[p]='A/AB envelope; individual type unresolved'
changes=json.loads((P/'Source/type_assignment_changes.json').read_text())
def parse(s):
 ts=re.findall(r'\(|\)|,|:|;|[^\s(),:;]+',s);i=0;nodes=[]
 def rec():
  nonlocal i
  n={'children':[],'support':None,'length':None}
  if ts[i]=='(':
   i+=1;n['children'].append(rec())
   while ts[i]==',':i+=1;n['children'].append(rec())
   assert ts[i]==')';i+=1
   if ts[i] not in [':',',',')',';']:n['support']=float(ts[i]);i+=1
  else:n['tip']=ts[i];i+=1
  if ts[i]==':':i+=1;n['length']=float(ts[i]);i+=1
  n['tips']=sum((x['tips'] for x in n['children']),[]) if n['children'] else [n['tip']]
  nodes.append(n);return n
 root=rec();assert ts[i]==';';return root,nodes
allout={};tipout=[]
for k in [1,2]:
 m={r['newick_tip_id']:r for r in rows if r['analysis']==str(k)}
 root,nodes=parse((P/f'Supplementary/Supplementary_Data_S{6+k}_Tree{k}_NJ.nwk').read_text())
 assert set(root['tips'])==set(m)
 for t in root['tips']:
  r=m[t];p=ident(r);g=groups.get(p,'unassigned' if p in proteins else 'comparator')
  hs=sorted([x for x in hits if x['Protein identifier']==p],key=lambda x:(x['start'],x['end']))
  c=Counter(x['display'] for x in hs)
  v=[x for x in hs if x['display']=='VWD'];cut=v[2]['end'] if len(v)>=3 else (v[-1]['end'] if v else 0)
  tipout.append({'tree':k,'tip':t,'identifier':p,'display_label':r['figure_label'],'type':g,'species':proteins.get(p,{}).get('Species',''),'completeness':proteins.get(p,{}).get('Source completeness metadata',''),'LDLRA':c['LDLRA'],'F5/8':c['F5/8'],'CTCK':c['CTCK'],'VWD':c['VWD'],'C8':c['C8'],'TIL':c['TIL'],'ordered_VWD_C8_TIL':'; '.join(f"{x['display']} {x['start']}-{x['end']}" for x in hs if x['display'] in ['VWD','C8','TIL'])})
 for rr in tipout:
  ac=rr['identifier'];rr['historical_type']=historical.get(ac,'unassigned' if ac in proteins else 'comparator');rr['assignment_reason']=changes.get(ac,['','','Retained'])[2];rr['current_suffix_reason']=current_labels.get(ac,{}).get('suffix_reason','');rr['gene_id']='100197067' if ac in ['XP_047137778.1','XP_047137780.1'] else ''
  if rr['type']=='comparator':
   for kk in ['LDLRA','F5/8','CTCK','VWD','C8','TIL']:rr[kk]=''
 print('\nTREE',k)
 for g in ['iMucB','iMucA','iMucAB']:
  wanted={t for t,r in m.items() if groups.get(ident(r),'').split(' ')[0].replace('-like','')==g}
  a=min([n for n in nodes if wanted<=set(n['tips'])],key=lambda n:len(n['tips']))
  print(g,'n',len(wanted),'MRCA n',len(a['tips']),'support',a['support'],'extra',[ident(m[t]) for t in a['tips'] if t not in wanted])
 out=[]
 for n in nodes:
  if n['children']:
   r={'support':n['support'],'tips':n['tips'],'ids':[ident(m[t]) for t in n['tips']],'types':[groups.get(ident(m[t]),'unassigned' if ident(m[t]) in proteins else 'comparator') for t in n['tips']]};out.append(r)
   if all(ident(m[t]) in proteins for t in n['tips']):print(n['support'],r['ids'])
 allout[str(k)]=out
(W/'tree_nodes.json').write_text(json.dumps(allout,indent=2))
with open(W/'Tree_architecture_audit.csv','w') as f:
 w=csv.DictWriter(f,fieldnames=list(tipout[0]));w.writeheader();w.writerows(tipout)
print('\nTREE2 ARCHITECTURES')
for r in tipout:
 if r['tree']==2 and r['species']:print(r['tip'],r['identifier'],r['type'],r['completeness'],f"VWD={r['VWD']} LDLRA={r['LDLRA']} F5/8={r['F5/8']} CTCK={r['CTCK']}",r['ordered_VWD_C8_TIL'])
```
