## Supplementary material for "From corals to humans: the ancient origins of mucus?": Mucin data: audit_type_labels.py

```
"""Audit type suffixes from archived calls; no domain annotation or tree inference.
Run: python audit_type_labels.py --package PATH --output PATH
"""
from pathlib import Path
from collections import defaultdict,Counter
import argparse,csv,io,json,zipfile,hashlib,re
ap=argparse.ArgumentParser();ap.add_argument('--package',type=Path,required=True);ap.add_argument('--output',type=Path,required=True);a=ap.parse_args();P=a.package;O=a.output;O.mkdir(parents=True,exist_ok=True)
def readcsv(n):return list(csv.DictReader((P/n).open()))
def writecsv(n,rr):
 with (O/n).open('w',newline='') as f:
  w=csv.DictWriter(f,fieldnames=list(rr[0]));w.writeheader();w.writerows(rr)
proteins=readcsv('Tables/S9_Proteins.csv');PTS={r['accession']:r for r in readcsv('Tables/S17_PTS_by_protein.csv')};H=json.loads((P/'Source/figure_profile_matches.json').read_text());hs=defaultdict(list)
for h in H:hs[h['Protein identifier']].append(h)
# Exports preserve annotation-era labels; the immutable input is deliberately used.
previous={r['accession']:r['current_type'] for r in PTS.values()}
rawzip=next((P/'Supplementary').glob('*S10*'));coverage=[]
with zipfile.ZipFile(rawzip) as z:
 for p in proteins:
  ac=p['Protein identifier'];name='raw/genome_net/'+ac+'.txt'
  for r in csv.DictReader(io.StringIO(z.read(name).decode()),delimiter='\t'):
   if r['ID'] not in ['VWD','C8','TIL','TIL_OTOGL_Mucin']:continue
   fields=[r[k].split(',') for k in ['POS','FNDSEQ','FNDSBJ']];assert len(set(map(len,fields)))==1
   for pos,query,cons in zip(*fields):
    start,end=map(int,pos.split('..'));aligned=re.sub('[^A-Za-z]','',cons)
    coverage.append(dict(identifier=ac,model=r['ID'],start=start,end=end,aligned_consensus_positions=len(aligned),aligned_consensus=aligned))
maxspan={m:max(r['aligned_consensus_positions'] for r in coverage if r['model']==m) for m in set(r['model'] for r in coverage)}
# Relative to longest archived consensus alignment for the SAME profile; not a
# claim that the complete HMM/model length was supplied by the web service.
for r in coverage:
 r['archived_reference_span']=maxspan[r['model']];r['span_fraction']=round(r['aligned_consensus_positions']/r['archived_reference_span'],6)
 r['passes_80_percent_span_screen']=r['span_fraction']>=.8
lookup={(r['identifier'],r['model'],r['start'],r['end']):r for r in coverage}
def til_regions(tt):
 merged=[]
 for t in sorted(tt,key=lambda h:h['start']):
  if merged and t['start']<=merged[-1][1]:merged[-1][1]=max(merged[-1][1],t['end'])
  else:merged.append([t['start'],t['end']])
 return merged
results=[]
for p in proteins:
 ac=p['Protein identifier'];h=sorted(hs[ac],key=lambda x:x['start']);v=[x for x in h if x['display']=='VWD'];c=[x for x in h if x['display']=='C8'];t=til_regions([x for x in h if x['display']=='TIL']);ct=[x for x in h if x['display']=='CTCK'];base=re.match(r'iMuc(?:AB|A|B)',previous[ac]);base=base[0] if base else ''
 paired=len(v)==len(c)==3 and all(v[i]['end']<c[i]['start'] and (i==2 or c[i]['end']<v[i+1]['start']) for i in range(3));regions=[[],[],[]]
 if paired:
  for i in range(3):regions[i]=[x for x in t if c[i]['end']<x[0] and (i==2 or x[1]<v[i+1]['start'])]
 tc=list(map(len,regions));patterns={'iMucA':paired and tc==[1,0,0],'iMucAB':paired and tc==[1,1,0],'iMucB':paired and tc[0]==1 and tc[1]==2 and tc[2]>=1}
 core=[x for x in h if x['display'] in ['VWD','C8'] or (x['display']=='TIL' and (not paired or x['start']<v[2]['start']))]
 # Every VWD/C8 call and each of the first-two-region TIL calls is screened.
 core_cov=[lookup[(ac,x['model'],x['start'],x['end'])] for x in core];short=[x for x in core_cov if not x['passes_80_percent_span_screen']]
 boundary=[x for x in core_cov if x['start']==1 or x['end']==int(p['Record length (aa)'])]
 ctok=len(ct)==1 and (not c or ct[0]['start']>max(x['end'] for x in c)) and ct[0]['end']/int(p['Record length (aa)'])>=.9
 ptsok=int(PTS[ac]['PTS_qualifying_windows'])>0;partial='incomplete' in p['Source completeness metadata'].lower()
 reasons=[]
 if base:
  if not paired:reasons.append('three ordered VWD/C8 pairs not fully supported')
  if paired and not patterns[base]:reasons.append('type-specific accepted TIL order not fully matched')
  if not ctok:reasons.append('no accepted near-terminal CTCK')
  if short:reasons.append('abbreviated core profile alignment: '+', '.join(f"{x['model']} {x['start']}-{x['end']} ({x['aligned_consensus_positions']}/{x['archived_reference_span']} archived consensus positions)" for x in short))
  if boundary:reasons.append('core profile match reaches record boundary')
  if not ptsok:reasons.append('no qualifying PTS-rich window under S17 rule')
  if partial:reasons.append('source explicitly marks C-terminal incompleteness')
 current=(base+('-like' if reasons else '')) if base else ('unassigned' if previous[ac]=='unassigned' else 'not_assigned_no_tree')
 results.append(dict(identifier=ac,species=p['Species'],previous_label=previous[ac],sequence_group=base or current,current_label=current,changed=bool(base and current!=previous[ac].replace(' (Figure 4 extension)','')),record_length_aa=p['Record length (aa)'],source_completeness=p['Source completeness metadata'],VWD_calls=len(v),C8_calls=len(c),ordered_three_pairs=paired,accepted_TIL_regions_by_position=json.dumps(tc),matches_reference_profile_order=patterns.get(base,False),CTCK_supported=ctok,CTCK_coordinates='; '.join(f"{x['start']}-{x['end']}" for x in ct),PTS_supported=ptsok,ST_supported=int(PTS[ac]['ST_qualifying_windows'])>0,min_core_span_fraction=min([x['span_fraction'] for x in core_cov],default=0),boundary_core_match=bool(boundary),suffix_reason='; '.join(reasons) if base else 'No new group assignment; architecture similarity alone does not determine the sequence group.',sequence_sha256=p['Sequence SHA-256']))
writecsv('Current_type_assignments.csv',results);writecsv('Core_profile_alignment_spans.csv',coverage)
counts={g:dict(Counter(r['current_label'] for r in results if r['sequence_group']==g)) for g in ['iMucA','iMucAB','iMucB']}
sensitivity=[]
for threshold in [.7,.8,.9]:
 accepted=[]
 for r in results:
  if r['sequence_group'].startswith('iMuc') and r['matches_reference_profile_order'] and r['CTCK_supported'] and r['PTS_supported'] and not r['boundary_core_match'] and 'incomplete' not in r['source_completeness'].lower() and r['min_core_span_fraction']>=threshold:accepted.append(r['identifier'])
 sensitivity.append({'fraction':threshold,'unsuffixed_identifiers':accepted})
summary={'date':'2026-11-19','collection_year':2023,'scope':'Post hoc nomenclature curation of archived annotations, not a new sequence or domain analysis. Memberships and tree topology/support unchanged.','archived_reference_spans':maxspan,'span_screen_fraction':.8,'counts':counts,'changed':[r['identifier'] for r in results if r['changed']],'span_screen_sensitivity':sensitivity,'profiles_sha256':hashlib.sha256((P/'Source/figure_profile_matches.json').read_bytes()).hexdigest()}
(O/'Curation_summary.json').write_text(json.dumps(summary,indent=2)+'\n');print(json.dumps(summary,indent=2))
```
