## Supplementary material for "From corals to humans: the ancient origins of mucus?": Mucin data: README.txt

SUPPLEMENTARY DATA
From corals to humans: the ancient origins of mucus?
Josephine M. Oakley, John C. Bythell and J Grant Burgess

Supplementary Table S1 lists all 50 sequence identifiers and taxon labels in Figure 3 order. Its CSV copy is in Tables/Supplementary_Table_S1.csv. Supplementary Data S1 is the original sequence alignment.

Both manuscript trees report the archived neighbour-joining analyses. The existing sequence collection was assembled in 2023. No new candidate search is represented. New maximum-likelihood sensitivity analyses of the existing alignments are supplied in S15; the original neighbour-joining trees remain unchanged. A targeted current verification of the existing cnidarian protein records is documented separately in S9/S10.

S1 - Supplementary_Data_S1_Tree1_Alignment.fas
Cross-lineage alignment used for Figure 3: 50 protein sequences and 1111 positions. Original file Figure1_noaccessionnumbers_MUSCLE.fas, preserved byte-for-byte.

S2 - Supplementary_Data_S2_Tree2_Alignment.fas
Cnidarian-focused alignment used for Figure 4: 33 cnidarian proteins and two choanoflagellate outgroups, 1207 positions. Original file Figure2_withaccessionnumbers_MUSCLE.fas, preserved byte-for-byte.

S3 and S4 - Supplementary_Data_S3_Tree1_MEGA_Session.mtsx and Supplementary_Data_S4_Tree2_MEGA_Session.mtsx
Original MEGA sessions for Figures 3 and 4, respectively, preserved byte-for-byte. Each records neighbour-joining, amino acid p-distance, uniform rates, pairwise deletion and 1000 bootstrap replicates. Source filenames and hashes are in S5.

S5 - Supplementary_Data_S5_Analysis_Settings.txt
Readable transcription of the archived settings, paired input filenames, alignment sizes and file hashes.

S6 - Supplementary_Data_S6_Sequence_Label_Crosswalk.csv
Mapping among alignment record order, original headers, saved-session labels, published figure labels and the stable tip IDs used in S7/S8. The identifier-bearing Tree 1 headers were matched by exact ungapped protein sequence to the supplied identifier-bearing collection. Tree 2 identifiers are carried by its alignment headers. Display-label edits do not change the sequences. Ungapped-sequence SHA-256 values allow verification of these mappings. Taxon and accession details for Figure 3 are also in Supplementary Table S1.

S7 and S8 - Supplementary_Data_S7_Tree1_NJ.nwk and Supplementary_Data_S8_Tree2_NJ.nwk
Portable Newick transcriptions of the archived Tree 1 and Tree 2 outputs. Tip IDs refer to S6. Branch lengths retain the session values in amino acid differences per site, and the original rooted display is preserved. Internal labels contain displayed integer bootstrap percentages, following MEGA's truncation convention. Nodes without a displayed positive support value are unlabelled; full recorded counts remain in the original sessions. These are conversions of archived results, not newly inferred ML trees.

FORMAT AND VALIDATION
FASTA gaps are '-' and unspecified amino acids are 'X'. Original input headers are retained. Figures 3 and 4, their Newick files and the archived sessions use one consistent set of branching relationships, branch lengths and support values per analysis. Independent NJ calculations from the paired alignments reproduced all 47 cross-lineage and 32 cnidarian internal unrooted splits, with branch-length differences below 0.000001. The original neighbour-joining bootstrap resampling was not repeated; S15 contains separate, newly computed ultrafast-bootstrap and SH-aLRT analyses. The original tree files remain unchanged. Historical search settings and the original annotation coordinates were not recovered. S9/S10 provide retrieved source evidence and current domain coordinates rather than reconstructed historical outputs; S14 directly documents current sequence-supported PTS spans for the three Figure 7 representatives.

S9 - Supplementary_Data_S9_Domain_Verification.xlsx
Current protein provenance, model completeness metadata, Pfam coordinates/counts, targeted PROSITE/SMART CTCK outcomes and per-interval Figure mapping. The source Pfam and CTCK numerical data are unchanged. Figure mapping contains 536 rows: 518 Pfam predictions and 18 standard PROSITE CTCK predictions; overlapping intervals use separate tracks and do not establish independent biological domains.

S10 - Supplementary_Data_S10_Domain_Verification_Evidence.zip
Full deposited/supplied sequences, raw GenomeNet Pfam and PROSITE/SMART reports, metadata, thresholds, checksums and scripts. Figure_reconciliation/ adds the archived plotting inputs, rules, vector outputs and a reproducible script. Historical audit notes are retained and explicitly superseded where appropriate.

Current interpretation
All cnidarian protein maps in Figures 2 and 3–6 now use the recorded profile intervals. Figures 2–5 remain profile maps. Figures 6A and 7 additionally show composition-supported PTS spans for the three cnidarian representatives, documented in S14. Current type suffixes follow S21; S11/S12 retain historical assignments and their evidence. The unsupported XP_015759787.1 CTCK symbol is absent; the Pachyseris CTCK is supported. KXJ12647.1 shows seven LDLRA matches. The unusual RVT_1-containing Actinia record remains unassigned and its gene-model/function status is unresolved. Unsupported negative-search claims for unrepresented taxa have been removed. No new candidate records were added. Original aligned sequences, saved sessions and portable neighbour-joining trees are unchanged; S15 adds separately identified likelihood results; figure-number metadata in S5/S6 and this README follow the revised manuscript numbering.

FIGURE NUMBERING AND ARCHIVED MATERIAL
Figures 3 and 4 in the current manuscript show the cross-lineage tree and the cnidarian tree, respectively. Figures 5–7 compare domain architecture and Figure 8 presents the coral assembly model. Earlier materials included a separate ctenophore diagram as Figure 3. Figures 4–8 in that earlier numbering correspond to Figures 3–7 in the current manuscript. The current Figure 8 is a separate illustration. S9 and S10 retain the original verification records, including historical figure numbers in the scripts and notes. The manuscript contains the current figures.

S11: Architecture/tree membership audit of the archived analyses, with all 85 tip mappings, node membership, domain-call counts and historical-to-revised assignments.

S12: New targeted local TIL check of all 12 A/AB-associated records. Includes exact assignment changes, input verification, PF01826.25 model, raw outputs, scores and reproducible code. No accepted plotted domain intervals changed.

S13: Source-provenance check of eleven locally named domain-catalogue proteins on 18 November 2026. Nine exact matches to public protein files are documented with source records and hashes. AIPCC7_14371.t1 and AIPCC7_1694.t1 remain unresolved annotation-release records. Associated raw-read projects and assemblies are distinguished from exact protein and contig mappings. No sequences, trees, classifications or accepted domain intervals were changed.

S14: Direct PTS sequence-composition documentation for the three Figure 7 representatives (Acropora millepora XP_044181992.1, Hydra vulgaris XP_047137778.1 and Actinia tenebrosa XP_031570800.1). Includes unchanged source sequences and accepted profile intervals, 100-residue window counts, descriptive display criteria, supported span coordinates, checksums and a reproducible Python standard-library script. It establishes PTS-rich sequence and schematic placement in these three records; it does not measure glycosylation or remap the remaining 39 records. No tree, classification or Pfam/PROSITE interval changed.

S15: Eight maximum-likelihood sensitivity analyses, analysis plans, unchanged and derived inputs, exact commands and software checksums, model-selection outputs, trees, 1000 bootstrap trees per run, membership/support summaries, cladogram displays, a sequence-fragment mapping audit and reproducible scripts. The original 12-protein iMucB group is robust in the cross-lineage analyses; its expanded 16-protein boundary is weak or absent under some settings. A and the original anthozoan B core remain strongly supported. AB is not exclusive. The KXJ12647.1 fragment omits three archived unknown X residues and otherwise matches exactly.

S16: Position-specific comparison of the archived TIL-profile alignments for all twelve A/AB records. Includes exact scores, coordinates, model coverage, cysteine correspondence, sequence verification, a diagram and scripts. Weak TIL-like matches occur in all five A records. Accepted annotations are unchanged, and non-detection is not treated as demonstrated biological domain loss.

S17: Whole-record S/T and PTS composition check across all 42 available candidates. Thirty-six records contain >40% S/T windows; 32 meet the combined >=40% S/T and >=5% P criterion. Includes unchanged sequences and accepted profile intervals, parameters, every 100-residue window, per-record summaries, span coordinates, code and independent count/regeneration checks. This operational criterion does not establish glycosylation or biological absence when not met. Original S1–S16 remain unchanged.

S18: Structural assessment of accepted and weak TIL-like regions across all twelve A/AB records. Includes 34 unique ESMFold models, targeted local OmegaFold comparisons, exact-segment public AlphaFold models, eight experimental reference regions, both length-normalised structural scores, predictor confidence, nine fragment-boundary checks, a structural figure and an offline comparison workflow. Weak iMucA regions are compatible with TIL-like folds, so one versus two accepted-profile regions is not interpreted as proof of different biological TIL counts or domain loss. The supported iMucA sequence group and operational A/AB labels are retained; iMucAB is not an exclusive evolutionary clade. Prediction does not experimentally establish folding, bonds or function. S1–S17, all original tree outputs and all 536 accepted domain-profile intervals remain unchanged. Figure 7 notes distinguish accepted TIL calls from the S18 structural assessment; its PTS spans and plotted domain coordinates are unchanged.

S19: Independent MAFFT alignments and iMucB group-boundary tests. Seven new likelihood sensitivity scenarios, four constrained searches, two AU test sets, AIP-record exclusion checks, preserved-residue and VWD-position audits, raw outputs, summaries and portable reproduction commands. iMucA and an anthozoan iMucB core remain strongly supported after realignment and AIP exclusion. The broader B boundary remains provisional; AB is not exclusive. The original twelve-record B set is supported in the smaller cross-lineage dataset but is not an exclusive subset of the expanded trees. Original S1–S18 archives, main NJ trees and accepted domain calls are unchanged.

S20: Three annotated sequence comparisons for Hydra XP_047137778.1 (iMucAB), Hydra XP_047137084.1 (iMucB-like) and Galaxea gfas1.m1.5351.m1 (iMucB-like). Includes the publication wording requested for the Galaxea note, exact sequence checks, checked UniProt references, 11 assembly-cysteine correspondences, complete row/fragment coordinate maps, source-note discrepancies and an offline Python verification script. All S1–S19 evidence files are unchanged. Sequence correspondence supports predicted assembly potential, not experimental disulfide connectivity or gel formation.

S21: Current strict type labels and 2023 collection-year correction. Includes all 42 outcomes, 85-tip crosswalk, core profile-alignment spans and current-label versions of all 17 trees. The numerical evidence and sequence records in S1–S20 are unchanged. Use S21 for suffixes; historical labels or collection-year statements inside earlier archives are superseded. Unsuffixed A/AB/B counts are 2/2/5, with 3/5/11 corresponding “-like” records.
