## Supplementary material for "From corals to humans: the ancient origins of mucus?": Mucin data: README.txt

TARGETED CTCK VERIFICATION — 14 NOVEMBER 2026

Scope and results
The same 42 existing complete record sequences were submitted unchanged. PROSITE CTCK_2 (PS01225) returned 18 standard matches in 18 proteins; SMART CT returned 12 accepted matches in 12 of those proteins. No additional candidate sequences were collected. The 18 standard PROSITE matches end 11–75 residues before the submitted protein terminus.

Methods
ScanProsite REST: sig=PS01225, output=json, lowscore=0 for the standard run and lowscore=1 for a sensitivity check. Level 0 has normalised score cutoff 8.5; level -1 has cutoff 6.5. The archived PS01225 profile records a data update of 10 May 2017 and information update of 29 May 2024. One additional weak internal match in XP_004206639.3 (2783–2861, score 6.790, level -1) was not counted as an additional domain.
Direct SMART submissions used SEQUENCE and TEXTONLY=1 and followed the official one-sequence-at-a-time batch example. Optional Pfam, SignalP, repeat and homology searches were not enabled. The service can return precomputed results for identical sequences. CT is SMART SM00041 (displayed as SM000041 on the domain page). Only TYPE=SMART, DOMAIN=CT, STATUS=visible|OK entries count as SMART support. Five CT entries flagged hidden|threshold were excluded. The text reports did not provide a per-model version. Full raw reports, submitted sequences and metadata are archived.
An attempted NCBI Batch CD-Search request returned a CAPTCHA rather than results and was not used. SMART results here come from the direct SMART service.

Figure audit and changes
Fourteen explicit CTCK labels were present in the original Figure 2 panels. Thirteen have PROSITE support. Acropora digitifera XP_015759787.1 had no accepted CTCK match in either method and its original CTCK symbol has been removed from Figures 2, 5 and 6.
Five proteins with PROSITE support lacked explicit CTCK labels: XP_028403859.1, evm.utg3797.32, AIPCC7_1694.t1, AIPCC7_14371.t1 and evm.utg8.10. Their CTCK symbols have been added wherever those records appear in Figures 2, 5 and 6. The cropped Hydra XP_047137778.1 strip in Figure 5 was replaced by the complete schematic from the same accession in Figure 2, restoring its supported terminal CTCK.
Protein diagrams remain schematic. Other domain symbols and PTS extents retain the source annotations; terminal symbol width is not a coordinate-scale measurement. The exact current CTCK coordinates are reported in ctck_verification.csv and S9. Tree topology, branch lengths, support values and all original S1–S8 data are unchanged.

Interpretation
These are profile-based predictions, not biochemical validation. Non-detection is not proof of biological absence. No accepted match cells are blank in the coordinate table; they must not be read as zero coordinates. Weak/hidden entries are retained in ctck_hits.json and raw reports rather than promoted into positive calls. PTS-region composition and original boundaries were not re-estimated.

Reproducibility
Run python summarise_ctck.py from this directory, using only the Python standard library. The script verifies sequence hashes, uniquely maps PROSITE's sanitised identifiers, checks coordinate bounds and result counts, and reconstructs the CSV/JSON summaries from archived raw reports. It does not submit new requests. run_smart.py is not required to verify these archived outputs.

Sources
https://prosite.expasy.org/PS01225
https://prosite.expasy.org/scanprosite/scanprosite_doc.html
https://smart.embl.de/smart/do_annotation.pl?DOMAIN=SM00041
https://smart.embl.de/faq.cgi
https://smart.embl.de/help/batch.zip
