## Supplementary material for "From corals to humans: the ancient origins of mucus?": Mucin data: summarise_ctck.py

```
from pathlib import Path
import json,re,csv,hashlib
ROOT=Path(__file__).resolve().parent
# This script works in the evidence archive too when raw/ and inputs/ are alongside it.
seqpath=ROOT/'inputs/sequences.json'
invpath=ROOT/'inputs/inventory.json'
seqs=json.loads(seqpath.read_text()); inv=json.loads(invpath.read_text()); tax={x['accession']:x['species'] for x in inv}
byid={x['accession']:x for x in seqs}; norm={a.replace('.','-'):a for a in byid};assert len(norm)==42
pstd=json.loads((ROOT/'raw/prosite_standard.json').read_text()); psens=json.loads((ROOT/'raw/prosite_sensitive.json').read_text())
std={};weak={};hits=[]
for source,r in [('standard',pstd),('sensitivity',psens)]:
 assert r['n_match']==len(r['matchset'])
 for h in r['matchset']:
  a=norm[h['sequence_ac']];assert h['signature_ac']=='PS01225';assert 1<=h['start']<=h['stop']<=len(byid[a]['sequence'])
  if source=='standard': assert h['level']==0 and h['score']>=8.5;std.setdefault(a,[]).append(h)
  elif h['level']<0: weak.setdefault(a,[]).append(h)
  hits.append({'accession':a,'method':'PROSITE '+source,**h})
assert len(std)==18
explicit={a for a in ['XP_044181992.1','XP_015759787.1','XP_031570800.1','KXJ12647.1','XP_047137778.1','XP_047137780.1','XP_004206639.3','XP_047137084.1','XP_020607174.1','XP_020607205.1','plut2.m8.14647.m1','XP_022788291.1','pspe0.1.m1.27315.m1','gfas1.m1.5351.m1']}
rows=[];smartall={};accepted={};pending=[]
for s in seqs:
 a=s['accession'];assert hashlib.sha256(s['sequence'].encode()).hexdigest()==s['sha256']
 f=ROOT/'raw'/f'smart_{a}.txt';sh=[]
 if not f.exists():pending.append(a)
 else:
  text=f.read_text();assert '-- SMART RESULT TEXTFORMAT --' in text
  allfeatures=[]
  for b in re.split(r'\n\s*\n',text):
   vals=dict(l.split('=',1) for l in b.splitlines() if '=' in l)
   if 'DOMAIN' not in vals:continue
   allfeatures.append(vals)
   if vals['DOMAIN']!='CT':continue
   assert vals['TYPE']=='SMART';vals['START']=int(vals['START']);vals['END']=int(vals['END']);vals['EVALUE']=float(vals['EVALUE'])
   assert 1<=vals['START']<=vals['END']<=len(s['sequence'])
   sh.append(vals);hits.append({'accession':a,'method':'SMART CT',**vals})
  n=int(re.search(r'NUMBER_OF_FEATURES_FOUND=(\d+)',text)[1]);assert n==len(allfeatures),(a,n,len(allfeatures))
 smartall[a]=sh
 ok=[h for h in sh if h['STATUS']=='visible|OK'];accepted[a]=ok
 st=std.get(a,[]);w=weak.get(a,[])
 notes=[]
 if w:notes.append('Additional weak internal PS01225 hit '+', '.join(f"{h['start']}–{h['stop']} (score {h['score']:.3f}; level -1)" for h in w)+'; not counted as an additional domain.')
 hidden=[h for h in sh if h['STATUS']!='visible|OK']
 if hidden:notes.append('SMART excluded: '+', '.join(f"{h['START']}–{h['END']} (E={h['EVALUE']:.3g}; {h['STATUS']})" for h in hidden)+'.')
 if a in explicit and not(st or ok):notes.append('Original Figure 2 CTCK label (before update) remains unconfirmed; no biological-absence claim.')
 if a not in explicit and (st or ok):notes.append('Current profile support; no explicit CTCK text label in original Figure 2. CTCK symbol added to updated diagrams; other source annotations retained.')
 if not(st or ok) and not notes:notes.append('No accepted match under these methods; does not establish biological absence.')
 status='PROSITE + SMART' if st and ok else 'PROSITE only' if st else 'SMART only' if ok else 'No accepted match'
 if a in pending:status+='; SMART pending'
 rows.append([a,tax[a],len(s['sequence']),'Yes' if a in explicit else 'No explicit label',status,
              st[0]['start'] if st else None,st[0]['stop'] if st else None,st[0]['score'] if st else None,
              ok[0]['START'] if ok else None,ok[0]['END'] if ok else None,ok[0]['EVALUE'] if ok else None,' '.join(notes)])
headers=['Protein identifier','Species','Sequence length (aa)','Original Figure 2 CTCK label (before update)','Current support','PROSITE start (aa)','PROSITE end (aa)','PROSITE normalised score','SMART start (aa)','SMART end (aa)','SMART E-value','Interpretation / excluded matches']
summary={'proteins':42,'prosite_standard_proteins':len(std),'prosite_standard_matches':sum(map(len,std.values())),'prosite_weak_extra_matches':sum(map(len,weak.values())), 'smart_completed':42-len(pending),'smart_accepted_proteins':sum(bool(v) for v in accepted.values()),'smart_accepted_matches':sum(map(len,accepted.values())),'smart_excluded_matches':sum(h['STATUS']!='visible|OK' for v in smartall.values() for h in v),'supported_either':sum(bool(std.get(a) or accepted[a]) for a in byid),'supported_both':sum(bool(std.get(a) and accepted[a]) for a in byid),'original_explicit_labels':len(explicit),'original_labels_unconfirmed':[a for a in byid if a in explicit and not(std.get(a) or accepted[a])],'newly_supported_unlabelled':[a for a in byid if a not in explicit and (std.get(a) or accepted[a])],'pending':pending}
(ROOT/'ctck_table.json').write_text(json.dumps({'headers':headers,'rows':rows},indent=2));(ROOT/'ctck_summary.json').write_text(json.dumps(summary,indent=2));(ROOT/'ctck_hits.json').write_text(json.dumps(hits,indent=2))
with (ROOT/'ctck_verification.csv').open('w',newline='') as f:csv.writer(f).writerows([headers,*rows])
print(json.dumps(summary,indent=2))
```
