## Supplementary material for "From corals to humans: the ancient origins of mucus?": Mucin data: README.txt

COORDINATE-BASED FIGURE RECONCILIATION — 14 NOVEMBER 2026

This update supersedes historical source-architecture schematics for the cnidarian proteins in Figures 2 and 4–7. No new candidate sequences, PTS measurements or phylogenetic analyses were generated.

Coverage and display
The flat figure_profile_matches table contains all 518 retained Pfam model matches and 18 standard PROSITE CTCK_2 matches for the existing 42 records. Each retained prediction is one interval with one-based inclusive coordinates. No prediction is merged or discarded. Overlapping intervals occupy separate tracks; track numbers in the CSV/JSON are zero-based, whereas the S9 worksheet displays tracks starting at 1. A box denotes a profile match, not necessarily one independent biological domain. In particular, EGF-related profile spans can encompass multiple repeats. SMART evidence corroborates CTCK and is not plotted as a second box.

Colours group related profiles for readability. The exact model name, accession, coordinates, score and source remain in each mapping row. TIL groups TIL and TIL_OTOGL_Mucin; EGF-related groups EGF, EGF_TEN, EGF_Teneurin, EGF_PEAR1L and EGF_DL_JAG; VWA groups VWA and VWA_2. VWC-related is VWC2L_2nd; F5/8-related is F5_F8_type_C_2. VWF-like (PF23244) is not VWD or VWC. A Pfam score is a bit score; a PROSITE score is a normalised score, not directly comparable. PROSITE has no independent E-value in this table.

No positioned PTS region is shown: original PTS boundaries and calculation details were not recorded. Blank backbone therefore does not identify PTS, disorder or missing sequence. Record length is the full retrieved record length, not proof of a complete biological protein. Historical working group assignments are retained; maps are not consensus architectures or new group definitions.

Interpretation corrections
KXJ12647.1 has seven separate LDLRA matches, shown in the Figure 7B enlargement. The Results describe recurrent LDLRA/F5/8 combinations with variable complement and order, rather than a fixed five-domain unit. Current TIL calls do not reproduce every feature of the earlier vertebrate-like schematic. Unsupported negative-search statements about unsampled classes/phyla have been removed. CysD absence is not asserted from a dedicated current test.
Actinia equina evm.utg3797.32 includes RVT_1 at 190–437, E-value 3.3e-31. Its gene-model structure and functional identity remain unresolved; it remains an unassigned exploratory record, not a confirmed mucin.

Tree preservation
Only protein images and the cnidarian colour keys were replaced in the existing tree SVGs. Every original branch, branch-length scale, support number, taxon label and grouping boundary was retained byte-for-byte at the XML element level. tree_preservation_audit.json records the hashes. Original S1–S8 remain unchanged. Figure 4 uses individual examples for the cnidarian groups; vertebrate reference strips retain their historical source detail.

Reproduction
Run python scripts/build_maps.py from this extracted folder. Dependencies: Python 3, lxml, Pillow and an Inkscape executable on PATH. The script uses only supplied CSV/JSON and the archived pre-update tree SVGs; no network requests occur. It rebuilds the coordinate maps and figures in submission_figures/ and writes the mapping/audit outputs in reconcile_work/. final_vector/ stores the delivered SVGs for direct inspection without installing the plotting dependencies.
