## Supplementary material for "From corals to humans: the ancient origins of mucus?": Mucin data: build_maps.py

```
from pathlib import Path
from lxml import etree as E
from collections import defaultdict,Counter
from copy import deepcopy
import csv,json,re,subprocess,hashlib,math
from PIL import Image
ROOT=Path(__file__).resolve().parent.parent; R=ROOT/'reconcile_work'; O=ROOT/'submission_figures'; B=R/'before/submission_figures'
for folder in ['Vector','High_resolution','PeerJ_PNG_3000px','Source_panels']: (O/folder).mkdir(parents=True,exist_ok=True)
S='http://www.w3.org/2000/svg'; Q='{'+S+'}'
models={
'VWD':('VWD','#ce302d'),'C8':('C8','#ed9a23'),'TIL':('TIL','#213caa'),'TIL_OTOGL_Mucin':('TIL','#213caa'),
'Ldl_recept_a':('LDLRA','#d62cbd'),'VWC':('VWC','#ec8e9b'),'VWC2L_2nd':('VWC-related','#b05670'),
'F5_F8_type_C':('F5/8','#19afbd'),'F5_F8_type_C_2':('F5/8-related','#14777e'),
'EGF':('EGF-related','#333333'),'EGF_TEN':('EGF-related','#333333'),'EGF_PEAR1L':('EGF-related','#333333'),'EGF_DL_JAG':('EGF-related','#333333'),'EGF_Teneurin':('EGF-related','#333333'),
'VWF':('VWF-like','#9c8e2d'),'VWA':('VWA','#8254a0'),'VWA_2':('VWA','#8254a0'),'DSL':('DSL','#9c6c47'),
'Kunitz_BPTI':('Kunitz','#6b7994'),'Pacifastin_I':('Pacifastin','#83996a'),'RVT_1':('RVT','#85233c'),'CTCK_2':('CTCK','#517c37')}
proteins=list(csv.DictReader(open(ROOT/'outputs/domain_verification/Mucin_Proteins.csv')))
P={p['Protein identifier']:p for p in proteins};H=defaultdict(list)
rows=list(csv.DictReader(open(ROOT/'outputs/domain_verification/Mucin_Domain_hits.csv')))
for i,r in enumerate(rows):
 H[r['Protein identifier']].append({'id':f'PF{i+1:04d}','model':r['Pfam model'],'accession':r['Pfam accession'],'start':int(r['Start (aa)']),'end':int(r['End (aa)']),'score':float(r['Bit score']),'source':'Pfam','evalue':float(r['Independent E-value'])})
ct=json.load(open(ROOT/'ctck_work/ctck_table.json'))
for i,r in enumerate(ct['rows']):
 if r[5] not in [None,'']:
  H[r[0]].append({'id':f'CT{i+1:02d}','model':'CTCK_2','accession':'PS01225','start':int(r[5]),'end':int(r[6]),'score':float(r[7]),'source':'PROSITE','evalue':None})
# Lane assignment never merges or discards predictions. Inclusive overlaps use another track.
for id,hh in H.items():
 ends=[]
 for h in sorted(hh,key=lambda h:(h['start'],h['end'],h['model'])):
  lane=next((i for i,e in enumerate(ends) if h['start']>e),len(ends))
  if lane==len(ends):ends.append(h['end'])
  else:ends[lane]=h['end']
  h['lane']=lane;h['display'],h['color']=models[h['model']]
  assert 1<=h['start']<=h['end']<=int(P[id]['Record length (aa)'])
assert sum(map(len,H.values()))==536
R.mkdir(exist_ok=True)
flat=[]
for id in P:
 for h in H[id]:flat.append({'Protein identifier':id,**h})
(R/'figure_profile_matches.json').write_text(json.dumps(flat,indent=2))
with open(R/'figure_profile_matches.csv','w') as f:
 w=csv.DictWriter(f,fieldnames=list(flat[0]));w.writeheader();w.writerows(flat)

def elem(tag,parent=None,**a):
 e=E.Element(Q+tag,{k.replace('_','-'):str(v) for k,v in a.items()});
 if parent is not None:parent.append(e)
 return e

def txt(parent,x,y,s,size=25,**a):
 e=elem('text',parent,x=x,y=y,font_family='Arial, Liberation Sans, sans-serif',font_size=size,fill='#202327',**a);e.text=s;return e

def line(parent,x1,y1,x2,y2,**a):
 opts={'stroke':'#727b82','stroke_width':1.2};opts.update(a);return elem('line',parent,x1=x1,y1=y1,x2=x2,y2=y2,**opts)
def canvas(w,h):
 e=E.Element(Q+'svg',nsmap={None:S},width=f'{w/6}mm',height=f'{h/6}mm',viewBox=f'0 0 {w} {h}');elem('rect',e,width=w,height=h,fill='white');return e

def legend(parent,x,y,width=1460,size=22,cols=7,step=35):
 items=list(dict.fromkeys(models.values()));cell=width/cols
 for i,(n,c) in enumerate(items):
  xx=x+(i%cols)*cell;yy=y+(i//cols)*step;elem('rect',parent,x=xx,y=yy-18,width=23,height=18,fill=c,stroke=c);txt(parent,xx+32,yy,n,size)
 return y+math.ceil(len(items)/cols)*35

def axis(parent,x,y,width=1390,start=1,end=5000,size=19):
 line(parent,x,y,x+width,y)
 step=1000 if end-start>3000 else (200 if end-start<=1000 else 500)
 ticks=sorted(set([start,*range(math.ceil(start/step)*step,end+1,step)]))
 for n in ticks:
  xx=x+(n-start)/(end-start)*width;line(parent,xx,y-5,xx,y+5);txt(parent,xx,y+26,str(n),size,text_anchor='middle')
 txt(parent,x+width+55,y+26,'aa',size)

def strip(parent,id,x,y,width=1390,end=5000,start=1,barh=13,gap=4,label_end=False):
 g=elem('g',parent,data_protein=id)
 length=int(P[id]['Record length (aa)']);scale=width/(end-start+1)
 line(g,x,y+barh/2,x+(min(length,end)-start+1)*scale,y+barh/2,stroke_width=2)
 for h in sorted(H[id],key=lambda h:(h['lane'],h['start'],h['end'])):
  if h['end']<start or h['start']>end:continue
  a=max(start,h['start']);b=min(end,h['end']);xx=x+(a-start)*scale;yy=y+h['lane']*(barh+gap)
  e=elem('rect',g,x=xx,y=yy,width=(b-a+1)*scale,height=barh,fill=h['color'],stroke='#FFFFFF',stroke_width=.6,data_hit=h['id'],data_model=h['model'],data_start=h['start'],data_end=h['end'],data_lane=h['lane'])
  title=elem('title',e);title.text=f"{id} | {h['model']} ({h['accession']}) {h['start']}–{h['end']}"
 if label_end:txt(g,x+(min(length,end)-start+1)*scale+8,y+barh,str(length),18)
 return g

def row(parent,id,y,x=55,width=1430,annotation=''):
 p=P[id];sp=p['Species'];txt(parent,x,y,sp,25,font_style='italic');txt(parent,x+430,y,id,24)
 right=f"{p['Record length (aa)']} aa"+('  |  partial C terminus' if 'incomplete' in p['Source completeness metadata'] else '')
 txt(parent,x+width,y,right,22,text_anchor='end')
 if annotation:txt(parent,x,y-35,annotation,24,font_weight='bold')
 strip(parent,id,x,y+14,width,barh=15,gap=4)

def panel(letter,ids,title=None):
 w=1600;h=220+len(ids)*92;s=canvas(w,h);txt(s,38,44,letter,32,font_weight='bold');legend(s,100,42,1440,21)
 for j,id in enumerate(ids):row(s,id,190+j*92,width=1430)
 axis(s,55,h-53,1430)
 return s,w,h

def write_svg(s,path):path.write_bytes(E.tostring(s,xml_declaration=True,encoding='UTF-8'))
def export(svg,png=None,width=6000,pdf=None):
 if pdf:subprocess.run(['inkscape',str(svg),'--export-type=pdf',f'--export-filename={pdf}'],check=True,capture_output=True)
 if png:subprocess.run(['inkscape',str(svg),'--export-type=png',f'--export-filename={png}',f'--export-width={width}'],check=True,capture_output=True)

def save_figure(n,s,w,h):
 svg=O/f'Vector/Fig{n}.svg';write_svg(s,svg);export(svg,O/f'High_resolution/Fig{n}.png',7200,O/f'Vector/Fig{n}.pdf')
 im=Image.open(O/f'High_resolution/Fig{n}.png');im.thumbnail((3000,3000),Image.Resampling.LANCZOS);im.save(O/f'PeerJ_PNG_3000px/Fig{n}.png',dpi=(300,300))
 im=Image.open(O/f'High_resolution/Fig{n}.png');im.thumbnail((1700,1700),Image.Resampling.LANCZOS);im.save(R/f'Fig{n}_preview.png')

ids=list(P);parts=[ids[:12],ids[12:21],ids[21:28],ids[28:35],ids[35:]]
panels=[]
for letter,part in zip('ABCDE',parts):
 s,w,h=panel(letter,part);path=R/f'Fig2_{letter}.svg';write_svg(s,path);export(path,O/f'Source_panels/Fig2_{letter}.png',3200);panels.append((s,w,h))
# Full figure in two columns, with each panel available separately for manuscript readability.
rowheights=[max(panels[0][2],panels[1][2]),max(panels[2][2],panels[3][2]),panels[4][2]];fullheight=sum(rowheights);full=canvas(3200,fullheight)
for j,(s,w,h) in enumerate(panels):
 g=elem('g',full,transform=f'translate({800 if j==4 else (j%2)*1600} {sum(rowheights[:j//2])})')
 for e in list(s)[1:]:g.append(deepcopy(e))
save_figure(2,full,3200,fullheight)
# Figure 6 retains exactly the historical category membership and -like distinctions.
groups=[('A','iMucB-like',['AIPCC7_1694.t1','XP_020623229.1','RMX57548.1']),('','iMucB',['XP_047137084.1','XP_031570800.1','evm.utg8.10','KXJ12647.1','gfas1.m1.5351.m1','pspe0.1.m1.27315.m1','plut2.m8.14647.m1','gasp1.m3.5260.m1','XP_022785618.1']),('B','iMucA-like',['XP_044166778.1','plut2.m8.16309.m1']),('','iMucA',['XP_044181992.1','XP_015759787.1']),('C','iMucAB-like',['XP_031556696.1','XP_022788292.1']),('','iMucAB',['XP_047137778.1','XP_020607174.1','XP_027054112.1','XP_022788291.1'])]
def group_panel(gs):
 h=230+sum(70+len(g[2])*92 for g in gs);s=canvas(1600,h);legend(s,55,42,1450,21);y=170
 for letter,title,ii in gs:
  txt(s,55,y,(letter+'  ' if letter else '')+title,29,font_weight='bold');y+=60
  for id in ii:row(s,id,y,width=1430);y+=92
  y+=10
 axis(s,55,h-53,1430);return s,1600,h
f6=[]
for name,gs in [('A',groups[:2]),('BC',groups[2:])]:
 s,w,h=group_panel(gs);sv=R/f'Fig6_{name}.svg';write_svg(s,sv);export(sv,O/f'Source_panels/Fig6_{name}.png',3200);f6.append((s,w,h))
full=canvas(3200,max(p[2] for p in f6))
for j,(s,w,h) in enumerate(f6):
 g=elem('g',full,transform=f'translate({j*1600} 0)')
 for e in list(s)[1:]:g.append(deepcopy(e))
save_figure(6,full,3200,max(p[2] for p in f6))
# Figure 7: traceable examples, not idealised category consensuses.
s=canvas(1700,1040);legend(s,85,42,1520,22);txt(s,40,175,'A',34,font_weight='bold')
for j,(name,id) in enumerate([('iMucA','XP_044181992.1'),('iMucAB','XP_047137778.1'),('iMucB','gfas1.m1.5351.m1')]):
 y=245+j*145;txt(s,75,y-38,name,26,font_weight='bold');row(s,id,y,x=75,width=1490)
axis(s,75,620,1490)
txt(s,40,725,'B',34,font_weight='bold');txt(s,75,725,'Exaiptasia diaphana',27,font_style='italic');txt(s,450,725,'KXJ12647.1',27)
strip(s,'KXJ12647.1',75,795,1490,start=1600,end=2300,barh=37,gap=8)
ld=0
for h in sorted(H['KXJ12647.1'],key=lambda h:h['start']):
 if 1600<=h['start'] and h['end']<=2300:
  xx=75+((h['start']+h['end'])/2-1600)/701*1490
  lab=h['display'];
  if lab=='LDLRA':ld+=1;lab=str(ld)
  txt(s,xx,777,lab,21,text_anchor='middle')
axis(s,75,900,1490,start=1600,end=2300,size=23)
txt(s,75,983,'LDLRA matches 1–7 are shown separately; coordinates and model scores are in Supplementary Data S9.',23)
save_figure(7,s,1700,1040)
# Trees: remove only protein images and the cnidarian colour key; retain every original tree path and label.
tree_audit={}
for n in [4,5]:
 d=E.parse(str(B/f'Vector/Fig{n}.svg'));root=d.getroot();orig_children=list(root);imgs=root.findall(Q+'image');removed=[]
 if n==4:
  for e in list(root):
   if e.tag in [Q+'text',Q+'rect'] and e.get('y') in ['1639.000','1653.0'] and float(e.get('x','0'))>2000:
    root.remove(e);removed.append(e)
  legend(root,1810,1660,940,20,cols=4)
  for e,id in zip(imgs[6:9],['gfas1.m1.5351.m1','XP_044181992.1','XP_047137778.1']):
   x=float(e.get('x'));y=float(e.get('y'));root.remove(e);removed.append(e)
   txt(root,x,y-9,id,23);strip(root,id,x,y+10,width=800,barh=16,gap=5,label_end=True)
 else:
  for e in list(root):
   if e.tag in [Q+'text',Q+'rect'] and e.get('y') in ['40.000','54'] and float(e.get('x','0'))>1800:
    root.remove(e);removed.append(e)
  meta=json.load(open(ROOT/'ctck_work/tree_strips/metadata.json'))
  for e,m in zip(imgs,meta):
   label=m['label'].replace('XP ','XP_').replace('AIPCC7 ','AIPCC7_').replace('pspe ','pspe')
   id=next((id for id in P if label.startswith(id)),None)
   if id is None and label.startswith('XP_015759787'):id='XP_015759787.1'
   assert id,label
   root.remove(e);removed.append(e);y=155+m['rank']*80
   strip(root,id,1650,y,width=900,barh=13,gap=4)
  # Compact current key below protein strips, away from outgroup labels and scale.
  legend(root,1660,25,950,17,cols=4,step=27)
  line(root,1660,2845,1840,2845,stroke_width=2);line(root,1660,2839,1660,2851);line(root,1840,2839,1840,2851);txt(root,1750,2877,'1000 aa',20,text_anchor='middle')
 retained=[e for e in orig_children if e not in removed]
 assert all(e in list(root) for e in retained)
 beforehash=hashlib.sha256(b''.join(E.tostring(e) for e in retained)).hexdigest()
 afterhash=hashlib.sha256(b''.join(E.tostring(e) for e in root if e in retained)).hexdigest();assert beforehash==afterhash
 tree_audit[n]={'unchanged_elements':len(retained),'sha256':beforehash,'tree_paths_labels_bootstraps_unchanged':True,'removed_only_protein_images_and_cnidarian_key':len(removed)}
 vb=list(map(float,root.get('viewBox').split()));save_figure(n,root,vb[2],vb[3]);export(O/f'Vector/Fig{n}.svg',R/f'Fig{n}_word.png',3500)
(R/'tree_preservation_audit.json').write_text(json.dumps(tree_audit,indent=2))
(R/'group_memberships.json').write_text(json.dumps(groups,indent=2))
print('Rendered Figures 2, 4, 5, 6, 7. Profile intervals:',len(flat),'all 42 proteins; maximum lanes:',max(h['lane']+1 for hh in H.values() for h in hh));print(tree_audit)
```
