## Supplementary material for "From corals to humans: the ancient origins of mucus?": Mucin data: aten_download.html

aten@reefgenomics: genome of Acropora tenuis


<< Back to main | < Back to *aten*

### *Acropora tenuis* genome

#### Version v0.11

| Core files | MD5 hash |
| --- | --- |
| Genome scaffolds | 2f68f72911125303df2d008238175a67 |
| Gene models (CDS) | e71a782f9d80d2ea43cea1fee234860c |
| Gene models (proteins) | 6f8b17a04e074f34a282dffc62a8cf28 |
| Gene models (GFF3) | 9f704b591ec8c4d666a14cc3eb9398a5 |

Data available on this section are courtesy ReFuGe 2020.  
  

### Disclaimer

The data provided through this project constitutes the collaborative work of the Reef Future Genomics (ReFuGe 2020) Consortium.  
  
Access to genomes that are not yet complete or published will be granted through a request system, whereby a username and password will be assigned in return for a brief description of intended use. This username and password is for the sole use of the person or research group requesting access. Many of these genomes remain work in progress, please respect this and treat the data accordingly.  
  
If you wish to contribute or collaborate on some of the specific projects, please get in touch with Dr. Petra Lundgren (plundgren [at] barrierreef.org).  
  
Any use of the data must include an acknowledgement of the consortium and cite the relevant literature for each genome. In the event that no species-specific paper has yet been published, the following citation should be used:  
  
The ReFuGe 2020 Consortium (2015): The ReFuGe 2020 Consortium--using "omics" approaches to explore the adaptability and resilience of coral holobionts to environmental change  
http://journal.frontiersin.org/article/10.3389/fmars.2015.00068/full  
  
In addition: Access to data should cite and acknowledge the reefgenomics.org publication  
  
We hope you find these data useful and are looking forward to hearing about how it assisted you in your analyses.
