## Supplementary material for "From corals to humans: the ancient origins of mucus?": Mucin data: gasp_http.html

gasp@reefgenomics: genome of Goniastrea aspera


<< Back to main | < Back to *gasp*

### *Goniastrea aspera* genome

#### Version v1.0

| Core files | MD5 hash |
| --- | --- |
| Genome scaffolds | b4078e4fe3dc7a6257e473add67c69a2 |
| Gene models (CDS) | 189bf87f135e2bebcf0ed64020acd0fd |
| Gene models (proteins) | 8402bea50ced3e51b2bc823d26d1fef6 |
| Gene models (GFF3) | 2310c773ee0c239ae2553f2ef37a93c7 |

Data available on this section are courtesy ReFuGe 2020.
