## Supplementary material for "From corals to humans: the ancient origins of mucus?": Mucin data: AIPCC7_1694.t1.html

Result of MotifFinder 

### Result of MotifFinder

  
**Number of found motifs: 7**     

---

  
**Pfam** (7 motifs)  
  

| Pfam | Position(Independent E-value) | Description |
| --- | --- | --- |
| VWD | 169..317(2.3e-33) 436..585(2.4e-36) 888..1036(2.3e-32) \| | PF00094, von Willebrand factor type D domain |
| C8 | 366..433(1.7e-17) 629..690(5.5e-16) 1079..1147(8.1e-21) \| | PF08742, C8 domain |
| Ldl\_recept\_a | 2085..2121(1.9e-08) 2289..2323(5.1e-09) 2495..2524(7.1e-09) 2528..2563(3.1e-10) 2567..2601(2.9e-08) 2616..2646(6e-06) 2648..2684(2.1e-05) \| | PF00057, Low-density lipoprotein receptor domain class A |
| F5\_F8\_type\_C | 2342..2474(1.1e-21) \| | PF00754, F5/8 type C domain |
| TIL | 703..756(3.6e-08) 796..848(5.2e-09) 2164..2220(2e-05) 3003..3051(8.1e-05) \| | PF01826, Trypsin Inhibitor like cysteine rich domain |
| VWC | 2222..2277(2.5e-08) 2942..2995(1.7e-07) \| | PF00093, von Willebrand factor type C domain |
| F5\_F8\_type\_C\_2 | 2371..2459(6.3e-08) \| | PF22633, NedA-like, galactose-binding domain |
