## Supplementary material for "From corals to humans: the ancient origins of mucus?": Mucin data: AIPCC7_14371.t1.html

Result of MotifFinder 

### Result of MotifFinder

  
**Number of found motifs: 6**     

---

  
**Pfam** (6 motifs)  
  

| Pfam | Position(Independent E-value) | Description |
| --- | --- | --- |
| VWD | 219..368(2.7e-33) 583..738(4e-32) 1004..1159(4.1e-33) \| | PF00094, von Willebrand factor type D domain |
| C8 | 419..486(1.6e-17) 782..847(4.3e-21) 1202..1265(1.5e-16) \| | PF08742, C8 domain |
| F5\_F8\_type\_C | 1487..1621(3.9e-19) 2831..2961(2e-17) \| | PF00754, F5/8 type C domain |
| TIL | 489..543(9e-07) 912..964(3.9e-09) 1271..1330(1.1e-08) \| | PF01826, Trypsin Inhibitor like cysteine rich domain |
| Ldl\_recept\_a | 1710..1744(2e-09) \| | PF00057, Low-density lipoprotein receptor domain class A |
| VWF | 884..904(2.2e-05) \| | PF23244, Von Willebrand factor-like domain |
