## Supplementary material for "From corals to humans: the ancient origins of mucus?": Mucin data: aten.0.1.m1.32967.m1.html

Result of MotifFinder 

### Result of MotifFinder

  
**Number of found motifs: 3**     

---

  
**Pfam** (3 motifs)  
  

| Pfam | Position(Independent E-value) | Description |
| --- | --- | --- |
| C8 | 122..177(1.8e-07) 574..641(1.7e-19) \| | PF08742, C8 domain |
| VWD | 31..66(3.3e-05) 355..524(9.7e-16) \| | PF00094, von Willebrand factor type D domain |
| TIL | 211..262(2.7e-06) \| | PF01826, Trypsin Inhibitor like cysteine rich domain |
