## Supplementary material for "From corals to humans: the ancient origins of mucus?": Mucin data: evm.utg8.10.html

Result of MotifFinder 

### Result of MotifFinder

  
**Number of found motifs: 7**     

---

  
**Pfam** (7 motifs)  
  

| Pfam | Position(Independent E-value) | Description |
| --- | --- | --- |
| VWD | 244..391(6.3e-35) 604..754(1.9e-34) 1093..1228(2.9e-25) \| | PF00094, von Willebrand factor type D domain |
| C8 | 439..508(1e-16) 832..895(1.7e-15) 1271..1339(3.4e-21) \| | PF08742, C8 domain |
| Ldl\_recept\_a | 2035..2071(4.2e-10) 2233..2268(8e-10) 2442..2471(9.9e-09) 2475..2510(1.2e-10) 2514..2548(7.8e-09) \| | PF00057, Low-density lipoprotein receptor domain class A |
| TIL | 511..564(2.1e-08) 908..961(6e-09) 1001..1053(6.7e-08) 1350..1401(2.9e-07) 3233..3283(4.1e-05) \| | PF01826, Trypsin Inhibitor like cysteine rich domain |
| F5\_F8\_type\_C | 2289..2421(7.3e-26) \| | PF00754, F5/8 type C domain |
| VWC | 2162..2220(2.3e-08) \| | PF00093, von Willebrand factor type C domain |
| VWF | 571..598(6.5e-08) 1061..1086(1e-05) \| | PF23244, Von Willebrand factor-like domain |
