## Supplementary material for "From corals to humans: the ancient origins of mucus?": Mucin data: evm.utg777.11.html

Result of MotifFinder 

### Result of MotifFinder

  
**Number of found motifs: 3**     

---

  
**Pfam** (3 motifs)  
  

| Pfam | Position(Independent E-value) | Description |
| --- | --- | --- |
| C8 | 449..517(1.1e-17) \| | PF08742, C8 domain |
| VWD | 238..407(8.2e-17) \| | PF00094, von Willebrand factor type D domain |
| TIL | 156..195(7.4e-06) \| | PF01826, Trypsin Inhibitor like cysteine rich domain |
