## Supplementary material for "From corals to humans: the ancient origins of mucus?": Mucin data: evm.utg3797.32.html

Result of MotifFinder 

### Result of MotifFinder

  
**Number of found motifs: 6**     

---

  
**Pfam** (6 motifs)  
  

| Pfam | Position(Independent E-value) | Description |
| --- | --- | --- |
| VWD | 726..877(1.5e-34) 1091..1246(3e-29) 1548..1703(1.3e-31) \| | PF00094, von Willebrand factor type D domain |
| C8 | 926..994(6.1e-18) 1291..1355(2.9e-19) 1746..1810(7.9e-19) \| | PF08742, C8 domain |
| F5\_F8\_type\_C | 1994..2129(1.9e-17) 3112..3242(2.7e-20) \| | PF00754, F5/8 type C domain |
| RVT\_1 | 190..437(3.3e-31) \| | PF00078, Reverse transcriptase (RNA-dependent DNA polymerase) |
| TIL | 997..1051(5.6e-07) 1358..1414(9.9e-10) 1456..1508(2.3e-08) 1815..1874(2.7e-08) \| | PF01826, Trypsin Inhibitor like cysteine rich domain |
| VWC | 2823..2887(3.5e-05) \| | PF00093, von Willebrand factor type C domain |
