## Supplementary material for "From corals to humans: the ancient origins of mucus?": Mucin data: gasp1.m3.5260.m1.html

Result of MotifFinder 

### Result of MotifFinder

  
**Number of found motifs: 7**     

---

  
**Pfam** (7 motifs)  
  

| Pfam | Position(Independent E-value) | Description |
| --- | --- | --- |
| VWD | 180..327(1.3e-30) 540..690(9.7e-40) 963..1114(5.1e-37) \| | PF00094, von Willebrand factor type D domain |
| C8 | 377..444(3.7e-14) 733..796(5.4e-15) 1132..1188(7e-07) \| | PF08742, C8 domain |
| TIL | 447..500(2.2e-09) 808..860(4.6e-10) 900..947(2.3e-05) 2321..2376(3.6e-08) \| | PF01826, Trypsin Inhibitor like cysteine rich domain |
| Ldl\_recept\_a | 2442..2478(1.3e-10) 2646..2678(2.7e-06) 2681..2715(6.8e-07) \| | PF00057, Low-density lipoprotein receptor domain class A |
| VWC | 2378..2436(1.1e-07) \| | PF00093, von Willebrand factor type C domain |
| VWF | 508..533(1.3e-07) \| | PF23244, Von Willebrand factor-like domain |
| EGF\_Teneurin | 4..33(5.4e-07) \| | PF23106, Teneurin-like EGF domain |
