## Supplementary material for "From corals to humans: the ancient origins of mucus?": Mucin data: gfas1.m1.5351.m1.html

Result of MotifFinder 

### Result of MotifFinder

  
**Number of found motifs: 8**     

---

  
**Pfam** (8 motifs)  
  

| Pfam | Position(Independent E-value) | Description |
| --- | --- | --- |
| VWD | 1..83(1.8e-16) 296..445(1.3e-33) 748..900(2e-37) \| | PF00094, von Willebrand factor type D domain |
| C8 | 133..200(7.1e-14) 488..552(1.5e-17) 943..1011(3.7e-19) \| | PF08742, C8 domain |
| TIL | 203..256(2.6e-09) 564..616(1.1e-09) 656..708(8e-08) 1430..1487(2e-08) \| | PF01826, Trypsin Inhibitor like cysteine rich domain |
| F5\_F8\_type\_C | 1615..1740(1.4e-21) \| | PF00754, F5/8 type C domain |
| Ldl\_recept\_a | 1556..1591(1.4e-10) 1763..1794(8.7e-10) 1798..1832(3e-05) \| | PF00057, Low-density lipoprotein receptor domain class A |
| VWC | 1489..1547(5e-08) 2577..2630(1.1e-05) \| | PF00093, von Willebrand factor type C domain |
| VWF | 265..289(7.2e-06) 716..741(1.8e-06) \| | PF23244, Von Willebrand factor-like domain |
| Pacifastin\_I | 267..293(3e-05) \| | PF05375, Pacifastin inhibitor (LCMII) |
