## Supplementary material for "From corals to humans: the ancient origins of mucus?": Mucin data: KAJ7372214.1.html

Result of MotifFinder 

### Result of MotifFinder

  
**Number of found motifs: 6**     

---

  
**Pfam** (6 motifs)  
  

| Pfam | Position(Independent E-value) | Description |
| --- | --- | --- |
| VWD | 11..161(1.3e-39) 456..607(1.2e-37) \| | PF00094, von Willebrand factor type D domain |
| C8 | 204..264(6.8e-16) 650..718(4.9e-19) \| | PF08742, C8 domain |
| TIL | 280..332(3.4e-09) 364..416(1.8e-09) 1859..1914(4.3e-09) \| | PF01826, Trypsin Inhibitor like cysteine rich domain |
| Ldl\_recept\_a | 1981..2016(2e-11) \| | PF00057, Low-density lipoprotein receptor domain class A |
| VWC | 1916..1974(1.1e-07) \| | PF00093, von Willebrand factor type C domain |
| VWF | 424..450(3.3e-07) \| | PF23244, Von Willebrand factor-like domain |
