## Supplementary material for "From corals to humans: the ancient origins of mucus?": Mucin data: KXJ12647.1.html

Result of MotifFinder 

### Result of MotifFinder

  
**Number of found motifs: 7**     

---

  
**Pfam** (7 motifs)  
  

| Pfam | Position(Independent E-value) | Description |
| --- | --- | --- |
| VWD | 183..239(3.5e-10) 452..601(3.6e-36) 889..1037(8.6e-33) \| | PF00094, von Willebrand factor type D domain |
| C8 | 288..356(1.8e-17) 645..700(1e-10) 1080..1148(9.2e-21) \| | PF08742, C8 domain |
| Ldl\_recept\_a | 1655..1691(6e-08) 1858..1893(1.5e-08) 2065..2094(2e-08) 2098..2133(1.9e-09) 2137..2171(2.2e-08) 2186..2216(6.7e-06) 2218..2254(3.7e-05) \| | PF00057, Low-density lipoprotein receptor domain class A |
| TIL | 359..412(5.6e-08) 704..757(5.1e-09) 797..849(5.9e-09) 1734..1790(3e-05) 3407..3455(7.6e-05) \| | PF01826, Trypsin Inhibitor like cysteine rich domain |
| F5\_F8\_type\_C | 1912..2044(4.5e-23) \| | PF00754, F5/8 type C domain |
| VWC | 1792..1847(2.8e-08) 3346..3399(2.5e-07) \| | PF00093, von Willebrand factor type C domain |
| VWF | 421..445(1.7e-06) 856..882(1.3e-06) \| | PF23244, Von Willebrand factor-like domain |
