## Supplementary material for "From corals to humans: the ancient origins of mucus?": Mucin data: plut2.m8.14647.m1.html

Result of MotifFinder 

### Result of MotifFinder

  
**Number of found motifs: 8**     

---

  
**Pfam** (8 motifs)  
  

| Pfam | Position(Independent E-value) | Description |
| --- | --- | --- |
| VWD | 407..551(2.3e-33) 764..914(2e-39) 1217..1361(1.9e-35) \| | PF00094, von Willebrand factor type D domain |
| C8 | 601..668(8.3e-16) 957..1020(1.5e-14) 1404..1472(3.8e-18) \| | PF08742, C8 domain |
| TIL | 671..724(8.5e-09) 1032..1084(1.3e-07) 1124..1176(2.6e-08) 2226..2281(4.7e-09) \| | PF01826, Trypsin Inhibitor like cysteine rich domain |
| F5\_F8\_type\_C | 2407..2532(4e-22) \| | PF00754, F5/8 type C domain |
| Ldl\_recept\_a | 2347..2383(1e-11) 2553..2585(1.4e-08) 2588..2621(1.5e-06) \| | PF00057, Low-density lipoprotein receptor domain class A |
| VWC | 2283..2341(2e-07) \| | PF00093, von Willebrand factor type C domain |
| VWF | 732..757(8.9e-06) \| | PF23244, Von Willebrand factor-like domain |
| EGF\_DL\_JAG | 270..293(7.4e-05) \| | PF21700, Delta-like/Jagged, EGF-like domain |
