## Supplementary material for "From corals to humans: the ancient origins of mucus?": Mucin data: plut2.m8.16309.m1.html

Result of MotifFinder 

### Result of MotifFinder

  
**Number of found motifs: 4**     

---

  
**Pfam** (4 motifs)  
  

| Pfam | Position(Independent E-value) | Description |
| --- | --- | --- |
| VWD | 210..372(4e-20) 569..726(1.7e-19) 1004..1173(8.4e-10) \| | PF00094, von Willebrand factor type D domain |
| C8 | 404..470(1e-12) 781..843(1.7e-09) 1217..1285(2.5e-17) \| | PF08742, C8 domain |
| Kunitz\_BPTI | 148..185(7.5e-12) \| | PF00014, Kunitz/Bovine pancreatic trypsin inhibitor domain |
| TIL | 473..524(4.3e-08) 851..904(2.1e-05) \| | PF01826, Trypsin Inhibitor like cysteine rich domain |
