## Supplementary material for "From corals to humans: the ancient origins of mucus?": Mucin data: pspe0.1.m1.27315.m1.html

Result of MotifFinder 

### Result of MotifFinder

  
**Number of found motifs: 7**     

---

  
**Pfam** (7 motifs)  
  

| Pfam | Position(Independent E-value) | Description |
| --- | --- | --- |
| VWD | 361..506(1.3e-31) 721..870(3.8e-36) 1165..1317(8.1e-36) \| | PF00094, von Willebrand factor type D domain |
| C8 | 558..625(8.4e-15) 913..977(1.3e-17) 1360..1428(2.5e-18) \| | PF08742, C8 domain |
| TIL | 628..681(2.7e-07) 989..1041(1.9e-09) 1081..1133(9.7e-09) 1971..2026(2.1e-08) \| | PF01826, Trypsin Inhibitor like cysteine rich domain |
| F5\_F8\_type\_C | 2152..2277(3.3e-24) \| | PF00754, F5/8 type C domain |
| Ldl\_recept\_a | 2093..2128(1.4e-10) 2300..2331(3.6e-09) 2335..2369(4.6e-06) \| | PF00057, Low-density lipoprotein receptor domain class A |
| VWC | 2028..2086(8.9e-08) 3168..3221(3.1e-05) \| | PF00093, von Willebrand factor type C domain |
| VWF | 690..714(2.9e-06) \| | PF23244, Von Willebrand factor-like domain |
