## Supplementary material for "From corals to humans: the ancient origins of mucus?": Mucin data: RMX57548.1.html

Result of MotifFinder 

### Result of MotifFinder

  
**Number of found motifs: 7**     

---

  
**Pfam** (7 motifs)  
  

| Pfam | Position(Independent E-value) | Description |
| --- | --- | --- |
| VWD | 479..622(1e-30) 836..985(6.3e-38) 1268..1419(4.8e-38) \| | PF00094, von Willebrand factor type D domain |
| C8 | 673..740(4.5e-16) 1029..1092(1.2e-17) 1462..1530(2.6e-18) \| | PF08742, C8 domain |
| TIL | 743..796(2.9e-09) 1104..1156(6.1e-10) 1196..1248(2.8e-09) \| | PF01826, Trypsin Inhibitor like cysteine rich domain |
| EGF\_TEN | 225..406(5.1e-21) \| | PF25024, Teneurin EGF domain |
| EGF\_PEAR1L | 313..343(2.8e-05) 344..375(3.4e-06) \| | PF23301, Platelet endothelial aggregation receptor 1-like, EGF domain |
| VWF | 804..829(5.8e-07) \| | PF23244, Von Willebrand factor-like domain |
| EGF\_Teneurin | 283..311(6.4e-05) \| | PF23106, Teneurin-like EGF domain |
