## Supplementary material for "From corals to humans: the ancient origins of mucus?": Mucin data: XP_004206639.3.html

Result of MotifFinder 

### Result of MotifFinder

  
**Number of found motifs: 5**     

---

  
**Pfam** (5 motifs)  
  

| Pfam | Position(Independent E-value) | Description |
| --- | --- | --- |
| VWD | 26..169(7.1e-28) 374..520(4.1e-23) 832..984(4.7e-27) \| | PF00094, von Willebrand factor type D domain |
| C8 | 211..276(2.5e-09) 567..632(6.6e-21) 1027..1090(3.6e-18) \| | PF08742, C8 domain |
| TIL | 279..332(1.1e-07) 638..694(3.5e-08) 1100..1158(3.9e-05) \| | PF01826, Trypsin Inhibitor like cysteine rich domain |
| VWC | 1426..1481(4.9e-08) \| | PF00093, von Willebrand factor type C domain |
| VWF | 799..825(4.3e-05) \| | PF23244, Von Willebrand factor-like domain |
