## Supplementary material for "From corals to humans: the ancient origins of mucus?": Mucin data: XP_015759787.1.html

Result of MotifFinder 

### Result of MotifFinder

  
**Number of found motifs: 3**     

---

  
**Pfam** (3 motifs)  
  

| Pfam | Position(Independent E-value) | Description |
| --- | --- | --- |
| C8 | 194..264(1.7e-12) 582..648(1.2e-15) 907..975(2e-18) \| | PF08742, C8 domain |
| VWD | 15..129(6.3e-12) 361..532(1.3e-19) 760..863(7.5e-06) \| | PF00094, von Willebrand factor type D domain |
| TIL | 267..321(5.5e-09) \| | PF01826, Trypsin Inhibitor like cysteine rich domain |
