## Supplementary material for "From corals to humans: the ancient origins of mucus?": Mucin data: XP_015766713.1.html

Result of MotifFinder 

### Result of MotifFinder

  
**Number of found motifs: 2**     

---

  
**Pfam** (2 motifs)  
  

| Pfam | Position(Independent E-value) | Description |
| --- | --- | --- |
| C8 | 302..369(4.3e-20) \| | PF08742, C8 domain |
| VWD | 83..251(1.5e-14) \| | PF00094, von Willebrand factor type D domain |
