## Supplementary material for "From corals to humans: the ancient origins of mucus?": Mucin data: XP_015766742.1.html

Result of MotifFinder 

### Result of MotifFinder

  
**Number of found motifs: 3**     

---

  
**Pfam** (3 motifs)  
  

| Pfam | Position(Independent E-value) | Description |
| --- | --- | --- |
| VWD | 72..232(1.7e-23) \| | PF00094, von Willebrand factor type D domain |
| C8 | 265..338(1.6e-12) \| | PF08742, C8 domain |
| Kunitz\_BPTI | 9..44(2.4e-12) \| | PF00014, Kunitz/Bovine pancreatic trypsin inhibitor domain |
