## Supplementary material for "From corals to humans: the ancient origins of mucus?": Mucin data: XP_020607174.1.html

Result of MotifFinder 

### Result of MotifFinder

  
**Number of found motifs: 4**     

---

  
**Pfam** (4 motifs)  
  

| Pfam | Position(Independent E-value) | Description |
| --- | --- | --- |
| VWD | 394..549(2e-23) 763..931(9.8e-23) 1250..1417(1.8e-11) \| | PF00094, von Willebrand factor type D domain |
| C8 | 597..666(4.5e-14) 979..1045(1.2e-15) 1460..1528(7.7e-18) \| | PF08742, C8 domain |
| EGF\_TEN | 73..152(2.7e-14) 141..216(5.2e-06) \| | PF25024, Teneurin EGF domain |
| TIL | 669..723(1.9e-09) \| | PF01826, Trypsin Inhibitor like cysteine rich domain |
