## Supplementary material for "From corals to humans: the ancient origins of mucus?": Mucin data: XP_020623229.1.html

Result of MotifFinder 

### Result of MotifFinder

  
**Number of found motifs: 6**     

---

  
**Pfam** (6 motifs)  
  

| Pfam | Position(Independent E-value) | Description |
| --- | --- | --- |
| VWD | 524..672(1.5e-32) 884..1034(3.6e-40) 1336..1487(3.8e-36) \| | PF00094, von Willebrand factor type D domain |
| C8 | 721..788(7.7e-14) 1077..1140(5.2e-16) 1530..1598(4.1e-19) \| | PF08742, C8 domain |
| TIL | 791..844(5.9e-10) 1152..1204(6.6e-10) 1244..1296(1.8e-09) \| | PF01826, Trypsin Inhibitor like cysteine rich domain |
| VWF | 851..877(2.1e-08) 1304..1329(3.1e-07) \| | PF23244, Von Willebrand factor-like domain |
| Pacifastin\_I | 855..881(1.3e-05) \| | PF05375, Pacifastin inhibitor (LCMII) |
| EGF\_Teneurin | 348..377(1.4e-06) \| | PF23106, Teneurin-like EGF domain |
