## Supplementary material for "From corals to humans: the ancient origins of mucus?": Mucin data: XP_022785618.1.html

Result of MotifFinder 

### Result of MotifFinder

  
**Number of found motifs: 9**     

---

  
**Pfam** (9 motifs)  
  

| Pfam | Position(Independent E-value) | Description |
| --- | --- | --- |
| VWD | 590..732(7.2e-30) 947..1078(3.5e-28) 1381..1532(6.8e-36) \| | PF00094, von Willebrand factor type D domain |
| C8 | 784..851(1.9e-15) 1122..1185(1.4e-16) 1575..1643(2.6e-18) \| | PF08742, C8 domain |
| TIL | 854..907(1.1e-08) 1198..1249(2.3e-09) 1289..1341(5.6e-05) 2338..2393(2.8e-07) \| | PF01826, Trypsin Inhibitor like cysteine rich domain |
| F5\_F8\_type\_C | 2520..2646(5e-20) \| | PF00754, F5/8 type C domain |
| Ldl\_recept\_a | 2461..2497(1.3e-09) 2661..2691(4.1e-08) 2697..2730(5.2e-06) \| | PF00057, Low-density lipoprotein receptor domain class A |
| EGF\_PEAR1L | 378..408(8.2e-05) 409..440(1.2e-05) 472..502(2.1e-05) \| | PF23301, Platelet endothelial aggregation receptor 1-like, EGF domain |
| VWC | 2395..2453(4e-08) \| | PF00093, von Willebrand factor type C domain |
| EGF\_Teneurin | 348..377(3.7e-06) 443..471(4.1e-05) \| | PF23106, Teneurin-like EGF domain |
| VWF | 922..940(1.6e-05) \| | PF23244, Von Willebrand factor-like domain |
