## Supplementary material for "From corals to humans: the ancient origins of mucus?": Mucin data: XP_022788291.1.html

Result of MotifFinder 

### Result of MotifFinder

  
**Number of found motifs: 3**     

---

  
**Pfam** (3 motifs)  
  

| Pfam | Position(Independent E-value) | Description |
| --- | --- | --- |
| VWD | 24..181(1.4e-23) 393..561(1.4e-23) \| | PF00094, von Willebrand factor type D domain |
| C8 | 225..296(7.9e-11) 610..675(2.2e-15) 1029..1097(4.5e-18) \| | PF08742, C8 domain |
| TIL | 299..353(1.4e-09) \| | PF01826, Trypsin Inhibitor like cysteine rich domain |
