## Supplementary material for "From corals to humans: the ancient origins of mucus?": Mucin data: XP_022788292.1.html

Result of MotifFinder 

### Result of MotifFinder

  
**Number of found motifs: 4**     

---

  
**Pfam** (4 motifs)  
  

| Pfam | Position(Independent E-value) | Description |
| --- | --- | --- |
| VWD | 231..389(5.9e-24) 599..751(2.1e-18) 1037..1206(1.3e-14) \| | PF00094, von Willebrand factor type D domain |
| C8 | 436..505(2.2e-13) 814..871(3.5e-10) 1259..1327(6.8e-18) \| | PF08742, C8 domain |
| TIL | 508..559(7e-09) 886..940(1.2e-05) \| | PF01826, Trypsin Inhibitor like cysteine rich domain |
| Kunitz\_BPTI | 157..192(5.8e-11) \| | PF00014, Kunitz/Bovine pancreatic trypsin inhibitor domain |
