## Supplementary material for "From corals to humans: the ancient origins of mucus?": Mucin data: XP_027054112.1.html

Result of MotifFinder 

### Result of MotifFinder

  
**Number of found motifs: 3**     

---

  
**Pfam** (3 motifs)  
  

| Pfam | Position(Independent E-value) | Description |
| --- | --- | --- |
| VWD | 145..302(1.4e-21) 514..682(6e-23) 1001..1169(2.1e-14) \| | PF00094, von Willebrand factor type D domain |
| C8 | 346..417(2.1e-10) 731..796(5.1e-15) 1211..1279(3.6e-18) \| | PF08742, C8 domain |
| TIL | 420..474(2.3e-09) \| | PF01826, Trypsin Inhibitor like cysteine rich domain |
