## Supplementary material for "From corals to humans: the ancient origins of mucus?": Mucin data: XP_028403859.1.html

Result of MotifFinder 

### Result of MotifFinder

  
**Number of found motifs: 8**     

---

  
**Pfam** (8 motifs)  
  

| Pfam | Position(Independent E-value) | Description |
| --- | --- | --- |
| VWD | 615..761(3e-34) 973..1121(5.5e-36) 1432..1583(2.9e-37) \| | PF00094, von Willebrand factor type D domain |
| C8 | 808..876(7.4e-18) 1165..1230(1.5e-18) 1626..1693(1.4e-22) \| | PF08742, C8 domain |
| VWC | 2115..2171(1.2e-06) 3065..3119(9.8e-05) 3143..3200(3.3e-07) 3205..3261(9.4e-07) 3281..3337(1.6e-05) 3368..3425(6.2e-05) 3448..3504(2.3e-06) 3541..3596(4.9e-07) 3607..3663(2.8e-05) 3687..3743(6.3e-05) \| | PF00093, von Willebrand factor type C domain |
| Ldl\_recept\_a | 1997..2030(1.8e-07) 2183..2218(4.1e-09) 2400..2434(4.6e-08) 2437..2472(7.6e-08) 2516..2554(2e-07) 2555..2592(4e-07) \| | PF00057, Low-density lipoprotein receptor domain class A |
| TIL | 879..933(4.3e-09) 1241..1293(6e-11) 1340..1392(1.7e-09) 1696..1750(8.9e-08) \| | PF01826, Trypsin Inhibitor like cysteine rich domain |
| VWC2L\_2nd | 3143..3197(2.4e-05) 3368..3423(9.7e-05) 3448..3502(5.3e-07) 3541..3594(2.5e-06) 3607..3661(6.5e-05) 3687..3741(1.5e-06) \| | PF23334, VWC2L-like domain |
| F5\_F8\_type\_C | 2245..2373(5.6e-18) \| | PF00754, F5/8 type C domain |
| EGF\_DL\_JAG | 475..499(5.2e-05) \| | PF21700, Delta-like/Jagged, EGF-like domain |
