## Supplementary material for "From corals to humans: the ancient origins of mucus?": Mucin data: XP_028404417.1.html

Result of MotifFinder 

### Result of MotifFinder

  
**Number of found motifs: 7**     

---

  
**Pfam** (7 motifs)  
  

| Pfam | Position(Independent E-value) | Description |
| --- | --- | --- |
| VWD | 205..354(2.9e-38) 568..717(1.2e-41) 1019..1170(6.1e-32) \| | PF00094, von Willebrand factor type D domain |
| C8 | 403..471(3.5e-14) 758..821(5.5e-17) 1213..1280(2e-22) \| | PF08742, C8 domain |
| EGF\_TEN | 5..182(6.8e-29) \| | PF25024, Teneurin EGF domain |
| TIL | 475..528(4e-09) 833..886(3.4e-09) 928..979(1.1e-05) 1283..1337(1.8e-08) \| | PF01826, Trypsin Inhibitor like cysteine rich domain |
| EGF\_PEAR1L | 51..81(1.6e-07) 82..118(2.6e-05) 145..177(3.4e-05) \| | PF23301, Platelet endothelial aggregation receptor 1-like, EGF domain |
| VWF | 538..561(9.6e-06) \| | PF23244, Von Willebrand factor-like domain |
| VWC | 888..944(3.8e-05) \| | PF00093, von Willebrand factor type C domain |
