## Supplementary material for "From corals to humans: the ancient origins of mucus?": Mucin data: XP_028416080.1.html

Result of MotifFinder 

### Result of MotifFinder

  
**Number of found motifs: 6**     

---

  
**Pfam** (6 motifs)  
  

| Pfam | Position(Independent E-value) | Description |
| --- | --- | --- |
| VWD | 298..450(1.1e-32) 771..918(1e-34) \| | PF00094, von Willebrand factor type D domain |
| VWA | 1202..1386(6.4e-33) \| | PF00092, von Willebrand factor type A domain |
| C8 | 479..539(4.4e-16) 944..1004(8.7e-15) \| | PF08742, C8 domain |
| EGF | 260..290(1.3e-05) 733..761(9.7e-05) 1160..1188(4.2e-06) \| | PF00008, EGF-like domain |
| TIL | 559..611(6.6e-11) 1026..1077(1.6e-10) \| | PF01826, Trypsin Inhibitor like cysteine rich domain |
| VWA\_2 | 1204..1316(1.5e-10) \| | PF13519, von Willebrand factor type A domain |
