## Supplementary material for "From corals to humans: the ancient origins of mucus?": Mucin data: XP_028517760.1.html

Result of MotifFinder 

### Result of MotifFinder

  
**Number of found motifs: 4**     

---

  
**Pfam** (4 motifs)  
  

| Pfam | Position(Independent E-value) | Description |
| --- | --- | --- |
| VWD | 534..688(2e-21) 910..1061(1.4e-24) 1379..1548(2e-20) \| | PF00094, von Willebrand factor type D domain |
| C8 | 742..813(4.7e-11) 1114..1179(7.4e-16) 1590..1658(7.2e-19) \| | PF08742, C8 domain |
| EGF\_TEN | 179..286(4.6e-13) 276..352(1.8e-08) \| | PF25024, Teneurin EGF domain |
| TIL | 816..870(9e-10) \| | PF01826, Trypsin Inhibitor like cysteine rich domain |
