## Supplementary material for "From corals to humans: the ancient origins of mucus?": Mucin data: XP_031556696.1.html

Result of MotifFinder 

### Result of MotifFinder

  
**Number of found motifs: 4**     

---

  
**Pfam** (4 motifs)  
  

| Pfam | Position(Independent E-value) | Description |
| --- | --- | --- |
| VWD | 544..702(1.7e-23) 918..1076(2.3e-28) 1392..1561(1e-16) \| | PF00094, von Willebrand factor type D domain |
| C8 | 753..821(1.5e-13) 1127..1192(1.9e-16) 1603..1671(1.5e-17) \| | PF08742, C8 domain |
| EGF\_TEN | 170..296(2e-11) 220..393(1.7e-19) 290..447(2.9e-05) \| | PF25024, Teneurin EGF domain |
| TIL | 824..878(5.4e-09) 1310..1349(1.1e-05) \| | PF01826, Trypsin Inhibitor like cysteine rich domain |
