## Supplementary material for "From corals to humans: the ancient origins of mucus?": Mucin data: XP_031565460.1.html

Result of MotifFinder 

### Result of MotifFinder

  
**Number of found motifs: 5**     

---

  
**Pfam** (5 motifs)  
  

| Pfam | Position(Independent E-value) | Description |
| --- | --- | --- |
| VWD | 247..398(1.5e-34) 612..767(6.4e-31) 1069..1224(5.9e-32) \| | PF00094, von Willebrand factor type D domain |
| C8 | 447..515(3e-18) 812..876(1.4e-19) 1267..1331(4.4e-19) \| | PF08742, C8 domain |
| TIL | 518..572(2.8e-07) 879..935(4.9e-10) 977..1029(7.6e-07) 1336..1395(1.3e-08) \| | PF01826, Trypsin Inhibitor like cysteine rich domain |
| F5\_F8\_type\_C | 1515..1650(3.8e-18) \| | PF00754, F5/8 type C domain |
| VWF | 946..969(4.6e-05) \| | PF23244, Von Willebrand factor-like domain |
