## Supplementary material for "From corals to humans: the ancient origins of mucus?": Mucin data: XP_031570800.1.html

Result of MotifFinder 

### Result of MotifFinder

  
**Number of found motifs: 7**     

---

  
**Pfam** (7 motifs)  
  

| Pfam | Position(Independent E-value) | Description |
| --- | --- | --- |
| VWD | 261..409(9e-35) 621..771(1.3e-34) 1074..1222(2.2e-34) \| | PF00094, von Willebrand factor type D domain |
| C8 | 456..525(9.4e-17) 813..876(1.9e-15) 1265..1333(4.9e-22) \| | PF08742, C8 domain |
| Ldl\_recept\_a | 1699..1735(3e-10) 1898..1932(2.5e-09) 2106..2135(9e-09) 2139..2174(1.1e-10) 2178..2212(7.1e-09) \| | PF00057, Low-density lipoprotein receptor domain class A |
| F5\_F8\_type\_C | 1953..2085(6.9e-27) \| | PF00754, F5/8 type C domain |
| TIL | 528..581(1.9e-08) 889..942(1.5e-07) 982..1034(3.3e-08) 1344..1395(4.6e-07) 2888..2938(2.7e-05) \| | PF01826, Trypsin Inhibitor like cysteine rich domain |
| VWC | 1826..1884(2.6e-09) 2827..2881(1e-06) \| | PF00093, von Willebrand factor type C domain |
| VWF | 588..615(5.9e-08) 1042..1067(4.4e-06) \| | PF23244, Von Willebrand factor-like domain |
