## Supplementary material for "From corals to humans: the ancient origins of mucus?": Mucin data: XP_044166778.1.html

Result of MotifFinder 

### Result of MotifFinder

  
**Number of found motifs: 4**     

---

  
**Pfam** (4 motifs)  
  

| Pfam | Position(Independent E-value) | Description |
| --- | --- | --- |
| VWD | 215..375(5.8e-22) 577..743(1.9e-21) 1017..1185(2.1e-11) \| | PF00094, von Willebrand factor type D domain |
| C8 | 408..482(7.4e-12) 799..858(9.4e-08) 1236..1303(2.3e-19) \| | PF08742, C8 domain |
| TIL | 485..537(2.5e-07) 863..917(1.3e-07) \| | PF01826, Trypsin Inhibitor like cysteine rich domain |
| Kunitz\_BPTI | 152..187(4.4e-12) \| | PF00014, Kunitz/Bovine pancreatic trypsin inhibitor domain |
