## Supplementary material for "From corals to humans: the ancient origins of mucus?": Mucin data: XP_044181992.1.html

Result of MotifFinder 

### Result of MotifFinder

  
**Number of found motifs: 4**     

---

  
**Pfam** (4 motifs)  
  

| Pfam | Position(Independent E-value) | Description |
| --- | --- | --- |
| VWD | 394..550(8.1e-22) 782..953(2.8e-19) 1275..1441(1.4e-13) \| | PF00094, von Willebrand factor type D domain |
| C8 | 615..685(3.4e-12) 1003..1069(3.1e-15) 1485..1553(4e-18) \| | PF08742, C8 domain |
| EGF\_TEN | 88..241(1.5e-22) 116..306(4.7e-16) \| | PF25024, Teneurin EGF domain |
| TIL | 688..742(1.1e-08) \| | PF01826, Trypsin Inhibitor like cysteine rich domain |
