## Supplementary material for "From corals to humans: the ancient origins of mucus?": Mucin data: XP_046848663.1.html

Result of MotifFinder 

### Result of MotifFinder

  
**Number of found motifs: 7**     

---

  
**Pfam** (7 motifs)  
  

| Pfam | Position(Independent E-value) | Description |
| --- | --- | --- |
| VWD | 198..345(1.2e-33) 556..702(4e-36) 1015..1161(7.1e-36) \| | PF00094, von Willebrand factor type D domain |
| C8 | 403..460(1.2e-13) 748..811(1.8e-18) 1204..1271(4.3e-22) \| | PF08742, C8 domain |
| TIL | 463..516(4.6e-09) 823..875(6.5e-11) 923..975(4.3e-09) 1274..1328(2.2e-08) \| | PF01826, Trypsin Inhibitor like cysteine rich domain |
| EGF\_TEN | 21..179(1e-25) \| | PF25024, Teneurin EGF domain |
| EGF\_PEAR1L | 51..81(2.9e-07) \| | PF23301, Platelet endothelial aggregation receptor 1-like, EGF domain |
| VWC | 2186..2242(1.1e-07) \| | PF00093, von Willebrand factor type C domain |
| EGF\_DL\_JAG | 58..82(6.6e-05) \| | PF21700, Delta-like/Jagged, EGF-like domain |
