## Supplementary material for "From corals to humans: the ancient origins of mucus?": Mucin data: XP_046856213.1.html

Result of MotifFinder 

### Result of MotifFinder

  
**Number of found motifs: 6**     

---

  
**Pfam** (6 motifs)  
  

| Pfam | Position(Independent E-value) | Description |
| --- | --- | --- |
| VWD | 84..233(1.5e-34) 441..590(2.6e-43) 892..1043(7.3e-33) \| | PF00094, von Willebrand factor type D domain |
| C8 | 280..347(1.3e-14) 632..695(1.3e-15) 1085..1153(3.1e-22) \| | PF08742, C8 domain |
| TIL | 350..403(6.3e-10) 708..760(2e-08) 801..852(4.2e-06) 1156..1200(1.9e-05) \| | PF01826, Trypsin Inhibitor like cysteine rich domain |
| VWF | 860..885(7.9e-07) \| | PF23244, Von Willebrand factor-like domain |
| VWC | 762..813(1.5e-05) \| | PF00093, von Willebrand factor type C domain |
| Pacifastin\_I | 864..890(6.4e-06) \| | PF05375, Pacifastin inhibitor (LCMII) |
