## Supplementary material for "From corals to humans: the ancient origins of mucus?": Mucin data: XP_046856218.1.html

Result of MotifFinder 

### Result of MotifFinder

  
**Number of found motifs: 7**     

---

  
**Pfam** (7 motifs)  
  

| Pfam | Position(Independent E-value) | Description |
| --- | --- | --- |
| VWD | 7..156(7.2e-43) 458..590(5.8e-22) \| | PF00094, von Willebrand factor type D domain |
| C8 | 198..261(9.8e-18) \| | PF08742, C8 domain |
| TIL | 274..326(1.7e-08) 367..418(1.8e-06) \| | PF01826, Trypsin Inhibitor like cysteine rich domain |
| VWC | 328..379(6e-06) \| | PF00093, von Willebrand factor type C domain |
| VWF | 426..451(1.3e-07) \| | PF23244, Von Willebrand factor-like domain |
| VWC2L\_2nd | 328..367(5e-06) \| | PF23334, VWC2L-like domain |
| Pacifastin\_I | 430..456(1.5e-05) \| | PF05375, Pacifastin inhibitor (LCMII) |
