## Supplementary material for "From corals to humans: the ancient origins of mucus?": Mucin data: XP_046859867.1.html

Result of MotifFinder 

### Result of MotifFinder

  
**Number of found motifs: 4**     

---

  
**Pfam** (4 motifs)  
  

| Pfam | Position(Independent E-value) | Description |
| --- | --- | --- |
| VWD | 5..160(9.6e-26) 383..540(8.6e-22) 847..1008(5.8e-15) \| | PF00094, von Willebrand factor type D domain |
| C8 | 208..285(3.4e-09) 586..640(4.8e-10) 1049..1117(2.2e-18) \| | PF08742, C8 domain |
| TIL | 289..343(7e-10) 658..719(4.2e-06) \| | PF01826, Trypsin Inhibitor like cysteine rich domain |
| Pacifastin\_I | 730..760(6.7e-07) \| | PF05375, Pacifastin inhibitor (LCMII) |
