## Supplementary material for "From corals to humans: the ancient origins of mucus?": Mucin data: XP_047137084.1.html

Result of MotifFinder 

### Result of MotifFinder

  
**Number of found motifs: 8**     

---

  
**Pfam** (8 motifs)  
  

| Pfam | Position(Independent E-value) | Description |
| --- | --- | --- |
| VWD | 383..520(4.8e-25) 728..874(4.1e-36) 1179..1325(4.3e-31) \| | PF00094, von Willebrand factor type D domain |
| C8 | 569..631(6.1e-12) 919..982(4.2e-18) 1368..1436(4.3e-22) \| | PF08742, C8 domain |
| Ldl\_recept\_a | 2096..2131(5.5e-06) 2286..2321(2.1e-09) 2500..2535(5.8e-09) 2539..2573(3e-09) 2579..2610(1.1e-07) 2629..2661(9e-05) 2661..2701(3.9e-06) \| | PF00057, Low-density lipoprotein receptor domain class A |
| TIL | 635..688(3.5e-10) 991..1043(1.1e-09) 2157..2211(1.5e-05) \| | PF01826, Trypsin Inhibitor like cysteine rich domain |
| F5\_F8\_type\_C | 2346..2477(2e-16) \| | PF00754, F5/8 type C domain |
| DSL | 205..250(2.5e-08) 268..310(5.8e-06) 329..370(5.3e-07) \| | PF01414, Delta serrate ligand |
| VWC | 2220..2269(6.2e-05) 2794..2848(6.2e-05) \| | PF00093, von Willebrand factor type C domain |
| VWF | 695..721(2.1e-06) \| | PF23244, Von Willebrand factor-like domain |
