## Supplementary material for "From corals to humans: the ancient origins of mucus?": Mucin data: XP_047137778.1.html

Result of MotifFinder 

### Result of MotifFinder

  
**Number of found motifs: 4**     

---

  
**Pfam** (4 motifs)  
  

| Pfam | Position(Independent E-value) | Description |
| --- | --- | --- |
| VWD | 420..576(3.6e-24) 788..952(4.7e-28) 1273..1451(4.2e-21) \| | PF00094, von Willebrand factor type D domain |
| C8 | 623..690(2.9e-14) 1006..1071(1e-15) 1494..1561(5.5e-19) \| | PF08742, C8 domain |
| TIL | 693..748(4.9e-10) 1093..1139(2.9e-05) \| | PF01826, Trypsin Inhibitor like cysteine rich domain |
| TIL\_OTOGL\_Mucin | 698..748(4.9e-05) \| | PF25962, Otogelin-like/Mucin TIL domain |
