## Supplementary material for "From corals to humans: the ancient origins of mucus?": Mucin data: XP_047137780.1.html

Result of MotifFinder 

### Result of MotifFinder

  
**Number of found motifs: 4**     

---

  
**Pfam** (4 motifs)  
  

| Pfam | Position(Independent E-value) | Description |
| --- | --- | --- |
| VWD | 420..576(2.8e-24) 788..952(3.6e-28) 1273..1451(3.2e-21) \| | PF00094, von Willebrand factor type D domain |
| C8 | 623..690(2.2e-14) 1006..1071(7.8e-16) 1494..1561(4.3e-19) \| | PF08742, C8 domain |
| TIL | 693..748(3.8e-10) 1093..1139(2.8e-05) \| | PF01826, Trypsin Inhibitor like cysteine rich domain |
| TIL\_OTOGL\_Mucin | 698..748(3.8e-05) \| | PF25962, Otogelin-like/Mucin TIL domain |
