## Supplementary material for "From corals to humans: the ancient origins of mucus?": Mucin data: README.txt

MUCIN DOMAIN VERIFICATION EVIDENCE

CURRENT STATUS — 14 NOVEMBER 2026
Figure_reconciliation/ contains the current coordinate-based maps and their reproducible inputs. All 518 retained Pfam matches and 18 standard PROSITE CTCK matches are shown consistently across the applicable cnidarian diagrams. Original PTS boundaries are not plotted. KXJ12647.1 has seven separate LDLRA matches; evm.utg3797.32 remains an unresolved RVT_1-containing record. See Figure_reconciliation/README.txt for complete display rules and interpretation changes. The current S9 workbook adds a Figure mapping sheet. Original sequence, Pfam and CTCK reports are preserved unchanged.

Historical notes below and in CTCK_verification/ document earlier stages; statements there that only CTCK symbols were updated or that other source maps remain unchanged are superseded by the current full reconciliation.

HISTORICAL VERIFICATION NOTES BEFORE FULL FIGURE RECONCILIATION
MUCIN DOMAIN VERIFICATION EVIDENCE

The original Pfam/record verification is preserved below and in its original tables. CTCK_verification/ contains the subsequent dedicated PROSITE and SMART checks on the same 42 sequences. Those targeted results supersede the earlier Pfam-only CTCK uncertainty. S9 is the current coordinated workbook.

Current summary: 18 proteins have standard PROSITE CTCK_2 support; 12 are also supported by SMART CT. Five missing CTCK symbols have been added to the protein diagrams. The unsupported original CTCK symbol for XP_015759787.1 has been removed. Weak/hidden matches were excluded. The Pachyseris CTCK is supported at residues 3329–3415. See CTCK_verification/README.txt for methods, provenance, figure changes and reproducibility.

The earlier audit's Hydra-length and Acropora TIL-numbering issues have already been corrected in the manuscript and figures. Historical audit text below is retained for provenance, not a list of outstanding errors.

ORIGINAL PFAM VERIFICATION NOTES (PRE-CTCK FOLLOW-UP)
MUCIN DOMAIN VERIFICATION

Purpose
Verification of the existing cnidarian protein collection. This table does not replace the original domain calls automatically.

Verification date
2026-11-14

Scope
42 existing cnidarian protein identifiers from the comparative figures and cnidarian tree. No new candidate proteins were added.

Sequence recovery
42 full-length record sequences recovered. Here full-length record means the entire deposited or supplied sequence, not proof of biological completeness.

NCBI records
Exact accession.version records were retrieved with NCBI EFetch. The accession, record metadata, protein sequence and existing feature annotations are archived.

Other sequences
Author-supplied FASTA files or exact identifiers in ReefGenomics/CnidoSite protein files were used. Identifier aliases are recorded on the Proteins sheet.

Domain method
GenomeNet MOTIF Search, Pfam option only, pfam_cuteval=0.0001. The submitted sequence and returned text/HTML reports are archived.

Threshold
Only reported matches with independent E-value strictly less than 0.0001 were retained.

Coordinate convention
One-based, inclusive positions on the complete submitted protein record. Positions refer to amino acids, not alignment columns or genomic bases.

Counts
Counts are reported Pfam model matches. Overlapping matches to the same model are flagged and included in the reported count. They must not be treated as independent non-overlapping biological domains without curation.

Overlaps
Two matches overlap when their inclusive amino-acid intervals intersect. The overlap flag compares the same Pfam accession within the same protein. Cross-model overlaps remain visible in the coordinates.

Model meaning
A model can cover more than one structural repeat. For example, do not interpret EGF_TEN model-match counts as the number of individual EGF repeats.

Missing calls
Only model types reported for a protein have a row in Domain counts. No row means not reported at this threshold; it does not establish biological absence.

Historical results
These are current verification results. They are not recovered 2024 outputs and do not establish which Pfam model versions were used for each original figure call.

Database release
The GenomeNet report does not expose the installed Pfam release or model-version suffixes. Pfam accessions, result reports, input sequences and retrieval date have been retained. Do not label this run Pfam 31.0.

PTS regions
PTS is a compositionally enriched region, not a Pfam domain count. Original PTS boundaries and the exact original calculation procedure are not reconstructed here.

CTCK labels
No CTCK-labelled model match was returned in this verification run. This does not establish absence of a C-terminal cystine-knot region and does not justify removing original CTCK labels automatically.

Completeness
NCBI completeness metadata describe the predicted record. Full length in a model record is not experimental confirmation of a complete biological protein.

Confirmed length issue
XP_047137780.1: figure label 3851 aa; exact NCBI accession record 3901 aa. The saved tree segment matches this record.

TIL assembly numbering
XP_044181992.1: the current TIL hit at 688–742 lies between VWD matches at 394–550 and 782–953. The manuscript says the detected TIL/E belongs to the second VWD assembly. Check assembly numbering against Figure 2 before submission.

Additional model calls
XP_044181992.1 has overlapping current EGF_TEN matches at 88–241 and 116–306. Such current model calls need curation before adding or changing symbols in the historical architecture diagrams.

Use before submission
Review differences between these current calls and the original diagrams. Retain supported assignments and explain any curated assignments. Do not silently combine old figure calls and current counts as one analysis.

GenomeNet documentation
https://www.genome.jp/tools/motif/pfam-hmmer.htm

NCBI CDD documentation
https://www.ncbi.nlm.nih.gov/Structure/cdd/cdd_help.shtml

Source archive
Mucin_Domain_Verification_Evidence.zip contains the submitted sequences, raw returned results, NCBI metadata, source manifest and processing scripts.
