## Supplementary material for "From corals to humans: the ancient origins of mucus?": Mucin data: verify_results.py

```
"""Verify the archived inputs and domain tables using Python's standard library.

Run this file from any directory after extracting the evidence archive.
"""
from pathlib import Path
import json,csv,re,hashlib,collections
ROOT=Path(__file__).resolve().parent
seqs={r['accession']:r for r in json.loads((ROOT/'sequences.json').read_text())}
scans={r['accession']:r for r in json.loads((ROOT/'scans.json').read_text())}
assert len(seqs)==len(scans)==42
model_counts=collections.Counter(); n=0
for ac,record in seqs.items():
    seq=record['sequence']
    assert hashlib.sha256(seq.encode()).hexdigest()==record['sha256']
    html=(ROOT/'raw'/'genome_net'/(ac+'.html')).read_text()
    submitted=re.findall(r'name="SEQ" value="([A-Z]+)"',html)
    assert submitted and all(s==seq for s in submitted), ac
    for hit in scans[ac]['hits']:
        assert 1<=hit['start']<=hit['end']<=len(seq)
        assert re.fullmatch('PF[0-9]{5}',hit['pfam'])
        if hit['passes_threshold']:
            assert hit['evalue']<0.0001
            n+=1;model_counts[ac,hit['domain']]+=1
with (ROOT/'Mucin_Domain_counts.csv').open() as f:
    rows=list(csv.DictReader(f))
    for row in rows:
        assert int(row['Reported matches'])==model_counts[row['Protein identifier'],row['Pfam model']]
assert len(rows)==len(model_counts)
print(f'Verified {len(seqs)} sequences, {n} qualifying reported matches and {len(rows)} per-protein/model counts.')
```
