## Supplementary material for "From corals to humans: the ancient origins of mucus?": Mucin data: S11_README.txt

SUPPLEMENTARY DATA S11 — CURRENT ARCHITECTURE / TREE MEMBERSHIP AUDIT
17 November 2026

This descriptive inspection uses existing trees, not new phylogenetic inference. Tree 1 is Figure 3 (50 tips); Tree 2 is Figure 4 (35 tips). S6 maps every tip to its source identifier. S7/S8 preserve topology, branch lengths and recorded bootstrap labels. Original MEGA metadata/hashes were checked against S5; sessions were not reopened in desktop MEGA and bootstrap resampling was not repeated in this audit.

Tree_architecture_audit.csv provides identifiers, current display labels, current and historical types, completeness metadata, accepted match counts and intervals, assignment reasons and the resolved Hydra GeneID. Counts are profile calls, not necessarily separate biological domains. Overlapping Hydra TIL/TIL_OTOGL matches occupy one region. Comparator counts are blank because they were outside the 42-record verification. Zero means no accepted match, not biological absence.

Five historical A/AB assignments were corrected against current accepted architectures; two additional records received explicit AB labels. See S12 for exact changes and a local targeted TIL check. All iMucB assignments are retained. Other candidates remain unassigned. Original alignment/session labels remain unchanged for traceability; current display labels in S6 and the CSV reflect the corrections.

tree_nodes.json lists every internal node's support, descendant tips, identifiers and revised types. Null is an unlabelled node, not zero support. These memberships apply to the archived rooting/display.

Current result: A/A-like contains five records and forms an exclusive 100%-supported subtree in both trees. B/B-like is exclusive at 98% (12 records, Figure 3) and 95% (16 records, Figure 4). AB/AB-like contains five and seven records, respectively, but is not exclusive: its MRCA includes the five A records, yielding combined A/AB assemblages of 10 records at 99% and 12 at 97%. The two Hydra AB records are isoforms of one gene, not two genes.

Eleven of 16 B records contain LDLRA and ten also contain F5/8. None of the 12 A/AB records has either; unassigned AIPCC7_14371.t1 has both. Thus this is a frequent group-associated combination, not an exclusive diagnostic rule. See manuscript for B exceptions and gene-model qualifications.

Assignments were curated from accepted maps and then compared to the unchanged trees. This is post hoc descriptive corroboration, not independent classification validation. The datasets overlap. All 536 plotted intervals remain unchanged from S9/S10; PTS boundaries were not predicted. Current assignments supersede historical membership files inside S10. Source/Architecture_tree_audit.py reproduces these files from the supplied package.
