## Supplementary material for "From corals to humans: the ancient origins of mucus?": Mucin data: local_til_check.py

```
from pathlib import Path
import sys,json,hashlib,csv
W=Path(__file__).resolve().parent
import pyhmmer
from pyhmmer.easel import Alphabet,TextSequence
from pyhmmer.plan7 import HMMFile
seqs={x['accession']:x for x in json.loads((W/'input_sequences.json').read_text())}
ids=[x['accession'] for x in json.loads((W/'input_validation.json').read_text())]
queries=[TextSequence(name=x.encode(),sequence=seqs[x]['sequence']).digitize(Alphabet.amino()) for x in ids]
with HMMFile(W/'PF01826.hmm') as f:models=list(f)
allrows=[]
for mode,kwargs in [('gathering',{'bit_cutoffs':'gathering'}),('sensitive',{'T':0,'domT':0,'incT':24.5,'incdomT':24.5,'F1':1.0,'F2':1.0,'F3':1.0,'bias_filter':False})]:
 results=pyhmmer.hmmer.hmmscan(queries,models,cpus=1,Z=1,domZ=1,seed=42,**kwargs)
 for ac,th in zip(ids,results):
  with (W/f'til_{mode}_{ac}.txt').open('wb') as f:th.write(f,format='domains',header=True)
  for h in th:
   for d in h.domains:
    a=d.alignment;r={'mode':mode,'accession':ac,'start':a.target_from,'end':a.target_to,'score':d.score,'sequence_score':h.score,'domain_included':d.included,'hit_included':h.included,'model_start':a.hmm_from,'model_end':a.hmm_to,'pvalue':d.pvalue,'evalue_single_model':d.i_evalue,'sequence':str(a.target_sequence),'hmm_sequence':str(a.hmm_sequence)};allrows.append(r)
    print(mode,ac,r['start'],r['end'],round(d.score,2),d.included)
(W/'til_local_results.json').write_text(json.dumps(allrows,indent=2))
(W/'til_local_method.json').write_text(json.dumps({'pyhmmer':pyhmmer.__version__,'HMM':'PF01826.25','HMM_sha256':hashlib.sha256((W/'PF01826.hmm').read_bytes()).hexdigest(),'download':'https://www.ebi.ac.uk/interpro/api/entry/pfam/PF01826/?annotation=hmm','GA_sequence_and_domain_bits':24.5,'date':'2026-11-17','Z':1,'domZ':1,'note':'Single-model local sensitivity check, not a reproduction of whole-Pfam GenomeNet E-values. All 12 accepted TIL interval sets match the archived accepted calls; no plotted annotations changed. Sequence and domain scores assessed against model GA.'},indent=2))
```
