## Supplementary material for "From corals to humans: the ancient origins of mucus?": Mucin data: README.txt

SUPPLEMENTARY DATA S12 — TARGETED TIL CHECK AND TYPE CORRECTIONS
17 November 2026

This archive records a NEW local, targeted annotation check of 12 existing A/AB-associated protein records. It is not a new candidate search, whole-proteome annotation, alignment, phylogenetic inference or bootstrap analysis. No sequences were sent to a remote annotation service for this check.

Inputs were checked by SHA-256 against the full record sequences used for the archived GenomeNet runs in S10. input_validation.json records metadata and input checks. The two Hydra records XP_047137778.1 and XP_047137780.1 are isoforms X1/X2 of GeneID 100197067 (LOC100197067), according to archived NCBI record annotations. They are not counted as two genes.

Model: PF01826.25 (TIL), downloaded 17 November 2026 from https://www.ebi.ac.uk/interpro/api/entry/pfam/PF01826/?annotation=hmm . The HMM is included with its checksum in til_local_method.json, alongside public InterPro metadata. Its sequence and domain gathering thresholds are 24.5 bits. Run: Python with pyhmmer==0.12.3, then python local_til_check.py in this directory. Input sequences are included as JSON and FASTA. The script runs full-record hmmscan against this single model with cpus=1, seed=42, Z=domZ=1. The primary pass uses the model gathering thresholds. The sensitivity pass disables the MSV/Viterbi/Forward filters (F1=F2=F3=1) and bias filter, retains default null2 correction, reports scores above zero, and retains 24.5-bit inclusion thresholds. The archived outputs are those actually run; explicit seed=42 in the portable script matches the software default used in the original run.

Interpretation: only results for which BOTH hit_included and domain_included are true are accepted. The JSON also contains weak/unreported domain objects returned by the API; their presence is not an accepted detection. The text domain tables are raw reported output. Single-model E-values differ from whole-Pfam search E-values and must not be compared directly. Current PF01826 model version and original whole-library model release may differ; this is a consistency/sensitivity check, not exact reproduction of an earlier database scan.

All 12 gathering-threshold accepted interval sets exactly reproduce archived accepted TIL intervals. Overlapping TIL and TIL_OTOGL calls occupy one region, not separate modules. Five revised A/A-like records have one accepted N-terminal TIL region; seven revised AB/AB-like records have two. Weak extra matches in A remain below the gathering threshold. Some AB second-region matches are close to it, notably Hydra (24.83/24.90 bits). The distinction is therefore operational and model dependent; it does not demonstrate biological domain loss or gain.

Type_assignment_corrections.csv lists every record, old/new types, accepted intervals, scores, completeness, rationale, gene ID and sequence checksum. Five historical assignments were corrected, and two previously unresolved records were assigned AB. The original Figure 3 Pocillopora suffix differed from Figure 5; both now read A-like. The -like suffix covers partial records, uncertain complete architecture or an atypical core; it is not proof of truncation. Stylophora XP_022788291.1 lacks an accepted third VWD despite retaining its third C8 and full-length model metadata.

Assignments were corrected using accepted domain maps, then compared descriptively with the existing trees. S11 contains revised memberships and unchanged node supports. A/A-like is exclusive at 100% in both trees; AB/AB-like is a structural category spanning multiple branches. These post hoc observations are not independent classification validation.

Public method documentation:
https://pyhmmer.readthedocs.io/en/stable/api/plan7/pli.html
https://pfam-docs.readthedocs.io/en/latest/scores.html
https://www.genome.jp/tools/motif/pfam-hmmer.htm

S9/S10 remain the unchanged full annotation evidence. No accepted plotted interval was added, deleted or moved by this check.
