## Supplementary material for "From corals to humans: the ancient origins of mucus?": Mucin data: README.md

# S13 — protein-source provenance check

Checked 18 November 2026. This is an additional provenance check of existing study sequences, not a new candidate search, domain annotation or tree inference.

Nine of eleven local identifiers in the 42-protein domain catalogue exactly match public protein files: aten.0.1.m1.32967.m1, plut2.m8.14647.m1, plut2.m8.16309.m1, gfas1.m1.5351.m1, gasp1.m3.5260.m1, pspe0.1.m1.27315.m1, evm.utg8.10, evm.utg3797.32 and evm.utg777.11. FASTA wrapping and a terminal stop character are ignored; internal residues are compared exactly.

AIPCC7_14371.t1 (3174 aa) and AIPCC7_1694.t1 (3260 aa) remain supplied study records. Neither was an exact match in the checked legacy Aiptasia ReefGenomics protein files, linked GenBank proteome, or downloaded RefSeq proteome for GCF_001417965.1. The original annotation release/download source remains needed. Numerical similarities to AIPGENE identifiers do not establish correspondence. Partial k-mer matches in aiptasia_refseq_checks.json are exploratory candidates only and must not be used to replace identifiers, merge records or infer orthology. No classification change follows from this provenance check.

Protein_source_crosswalk.csv separates exact sequence matches from associated study projects and assemblies. A read-project identifier is not a protein accession. Newer same-species genome assemblies were not substituted for older ReefGenomics releases. The Actinia public protein headers contain WHPX contig coordinates. For Pachyseris, a study assembly accession is identified but scaffold equivalence has not been independently checked. For Acropora, Porites, Galaxea and Goniastrea, exact INSDC assembly/contig counterparts of the legacy protein release remain unestablished by this check. This package does not assert that raw-read project links alone fulfil the journal's sequence-deposition requirements.

Files: Study_local_sequences_11.fasta contains the exact study inputs; Exact_public_records contains the nine matched public records with original headers; Source_GFF preserves the matched six gene-model feature extracts. Protein_source_checks.json records all legacy-proteome comparisons, including failed numeric-name matches. download_records.json records the complete downloaded file URLs and hashes; those large whole-proteome files are not redistributed here. Public_project_metadata archives retrieved public project/assembly metadata; project_records.json records retrieval outcomes. Exact_public_record_index.json links each verified sequence to its original download and selected record. verify_source_matches.py checks the supplied records locally and can repeat the remote exact-match comparison with --download. Public resources can change; SHA-256 values identify the actual checked releases.

Scope: these eleven records are the non-NCBI-accession identifiers in the existing 42-protein domain catalogue. Historical comparator labels such as ML0322_A/B in the cross-lineage alignment are not included in this exact-proteome check; their aligned sequences and original labels remain available in S1/S6. No standalone accession mapping for those labels is claimed.
