## Supplementary material for "From corals to humans: the ancient origins of mucus?": Mucin data: verify_source_matches.py

```
"""Validate exact public-source records. Python 3 standard library only."""
from pathlib import Path
from urllib.request import urlopen,Request
import argparse,json,hashlib,gzip
ap=argparse.ArgumentParser();ap.add_argument('--download',action='store_true',help='Repeat exact comparisons against public whole-proteome downloads');args=ap.parse_args()
root=Path(__file__).resolve().parent
def records(text):
    header=None;seq=[]
    for line in text.splitlines():
        if line.startswith('>'):
            if header is not None:yield header,''.join(seq).rstrip('*')
            header=line[1:];seq=[]
        else:seq.append(line.strip())
    if header is not None:yield header,''.join(seq).rstrip('*')
def sha(b):return hashlib.sha256(b).hexdigest()
study=dict(records((root/'Study_local_sequences_11.fasta').read_text()))
index=json.loads((root/'Exact_public_record_index.json').read_text());cache={};results=[]
for r in index:
    local=list(records((root/r['selected_record']).read_text()))
    assert len(local)==1
    h,s=local[0]
    assert h==r['source_header'] and s==study[r['target']] and sha(s.encode())==r['sequence_sha256']
    out={'target':r['target'],'offline_exact_match':True}
    if args.download:
        u=r['source_url']
        if u not in cache:
            with urlopen(Request(u,headers={'User-Agent':'Mucin-source-verification/1.0'}),timeout=90) as response:b=response.read()
            text=(gzip.decompress(b) if b[:2]==b'\x1f\x8b' else b).decode()
            cache[u]=(sha(b),list(records(text)))
        digest,rec=cache[u]
        out.update({'remote_file_same_sha256':digest==r['source_file_sha256'],'remote_exact_match_count':sum(seq==s for _,seq in rec)})
        assert out['remote_exact_match_count']>=1,(r['target'],'no exact sequence in current remote file')
    results.append(out)
assert len(results)==9
print(json.dumps({'checks':results,'unresolved_study_identifiers':sorted(set(study)-{r['target'] for r in index}),'note':'Partial similarity is not an accession assignment. Remote hashes can change if source releases change.'},indent=2))
```
