## Supplementary material for "From corals to humans: the ancient origins of mucus?": Mucin data: pts_sequence_check.py

```
#!/usr/bin/env python3
"""Reproduce descriptive PTS composition support for the three Figure 7 records.

Uses only the Python standard library. No statistical inference, profile search,
glycosylation prediction or phylogenetic inference is performed.
"""
import csv
import hashlib
import json
from collections import Counter
from pathlib import Path

ROOT = Path(__file__).resolve().parent

def read_fasta(path):
    records = {}
    accession = None
    for line in path.read_text().splitlines():
        if line.startswith('>'):
            accession = line[1:].split()[0]
            records[accession] = ''
        elif line.strip():
            records[accession] += line.strip()
    return records

def composition(seq):
    counts = Counter(seq)
    length = len(seq)
    return {'length_aa': length, 'P_count': counts['P'], 'T_count': counts['T'],
            'S_count': counts['S'], 'P_percent': round(100*counts['P']/length, 3),
            'T_percent': round(100*counts['T']/length, 3),
            'S_percent': round(100*counts['S']/length, 3),
            'ST_percent': round(100*(counts['S']+counts['T'])/length, 3),
            'PTS_percent': round(100*sum(counts[a] for a in 'PTS')/length, 3)}

def write_csv(name, rows):
    with (ROOT/name).open('w', newline='') as handle:
        writer = csv.DictWriter(handle, fieldnames=list(rows[0]))
        writer.writeheader()
        writer.writerows(rows)

def main():
    parameters = json.loads((ROOT/'parameters.json').read_text())
    sequences = read_fasta(ROOT/'input_sequences.fasta')
    profiles = json.loads((ROOT/'input_profile_intervals.json').read_text())
    window = parameters['window_length']
    assert window == 100
    all_windows, regions, examples, report = [], [], [], []
    example_starts = {'XP_044181992.1':2801, 'XP_047137778.1':3401, 'XP_031570800.1':1501}
    for record in parameters['records']:
        accession = record['accession']
        seq = sequences[accession]
        assert len(seq) == record['length_aa']
        assert hashlib.sha256(seq.encode()).hexdigest() == record['sequence_sha256']
        mask = [0] * len(seq)
        for hit in profiles:
            if hit['Protein identifier'] == accession:
                assert 1 <= hit['start'] <= hit['end'] <= len(seq)
                mask[hit['start']-1:hit['end']] = [1]*(hit['end']-hit['start']+1)
        qualifying = []
        for start0 in range(record['core_end'], len(seq)-window+1, parameters['step']):
            end = start0 + window
            part = seq[start0:end]
            comp = composition(part)
            overlaps = bool(sum(mask[start0:end]))
            passes = (not overlaps and comp['S_count']+comp['T_count'] >= parameters['minimum_ST_count']
                      and comp['P_count'] >= parameters['minimum_P_count'])
            all_windows.append({'accession':accession,'start':start0+1,'end':end,
                                **comp,'overlaps_profile':int(overlaps),'qualifying':int(passes)})
            if passes:
                qualifying.append((start0+1,end))
        merged = []
        for start,end in qualifying:
            if merged and start <= merged[-1][1]+1:
                merged[-1][1] = max(merged[-1][1],end)
            else:
                merged.append([start,end])
        per_record=[]
        for index,(start,end) in enumerate(merged,1):
            assert not any(mask[start-1:end])
            row={'accession':accession,'species':record['species'],'type':record['type'],
                 'region':index,'start':start,'end':end,**composition(seq[start-1:end]),
                 'qualifying_windows':sum(a>=start and b<=end for a,b in qualifying),
                 'sequence_sha256':record['sequence_sha256']}
            regions.append(row);per_record.append(row)
        start=example_starts[accession];end=start+99
        examples.append({'accession':accession,'species':record['species'],'type':record['type'],
                         'start':start,'end':end,**composition(seq[start-1:end]),
                         'sequence':seq[start-1:end],'scope':'Illustrative 100-residue stretch, not complete PTS boundaries'})
        report.append({'accession':accession,'type':record['type'],'qualifying_windows':len(qualifying),
                       'regions':per_record})
    write_csv('PTS_all_windows.csv',all_windows)
    write_csv('PTS_supported_spans.csv',regions)
    write_csv('PTS_example_stretches.csv',examples)
    (ROOT/'PTS_summary.json').write_text(json.dumps({'parameters':parameters,'results':report},indent=2)+'\n')
    print(json.dumps([{'accession':r['accession'],'windows':r['qualifying_windows'],
                       'spans':[[x['start'],x['end'],x['PTS_percent']] for x in r['regions']]} for r in report],indent=2))

if __name__ == '__main__':
    main()
```
