## Supplementary material for "From corals to humans: the ancient origins of mucus?": Mucin data: README.txt

SUPPLEMENTARY DATA S14
Sequence composition and PTS placement for the three Figure 7 representatives
Prepared 18 November 2026

Purpose
This archive documents directly observable PTS-rich sequence in Acropora
millepora XP_044181992.1 (iMucA), Hydra vulgaris XP_047137778.1 (iMucAB) and
Actinia tenebrosa XP_031570800.1 (iMucB). PTS means proline, threonine and serine.
The three sequences are exact copies of the records already archived in S10;
their sequence SHA-256 checksums are verified by the supplied script.

Method
We counted P, T and S in 100-residue windows advanced by one residue downstream
of the third VWD-associated core. The core ends were taken from the accepted
Figure 7 profile intervals: 1553, 1561 and 1395, respectively. Windows overlapping
any accepted Pfam or PROSITE profile interval from S9 were excluded from PTS
display spans, preserving the separate domain annotations. The descriptive
display criterion was at least 40% S+T and at least 5% P in a window. Overlapping
or adjacent qualifying windows were merged into coordinate spans. No gap
bridging beyond adjacency, profile inference or statistical testing was used.
All window counts, including windows that do not meet the display criterion,
are retained. The exact thresholds are operational annotation choices, not a
universal definition of mucins. Composition-based PTS identification is used in
Lang et al. (2016), doi:10.1093/molbev/msw066, and Pajic et al. (2022),
doi:10.1126/sciadv.abm8757; this script is a transparent residue-count check and
does not claim to be an implementation of their PTSpred software.

Results and figure interpretation
Acropora: one supported span, residues 1570-3043, 79.783% P+T+S.
Hydra: one supported span, residues 1621-4718, 48.838% P+T+S.
Actinia: four supported spans, residues 1421-1698, 2289-2556, 2651-2767 and
2985-3152, containing 55.396%, 51.493%, 49.573% and 55.952% P+T+S, respectively.
The Actinia spans lie before the first downstream LDLRA, after the final LDLRA
and before VWC (two separated spans), and between the downstream TIL and CTCK.
Figure 7 draws these spans in sequence order with hatched PTS boxes. The iMucB
downstream architecture continues on a separate row to keep the labels legible.
Displayed block widths and gaps are schematic, not amino-acid distances.

The sequence evidence establishes PTS richness. The returned span boundaries
depend on the stated window, thresholds and profile exclusions; they are not
experimentally defined domain boundaries. The check does not determine actual
O-glycosylation, protein expression, gel formation, or sequence completeness.
It does not determine the PTS status of the other 39 records. PTS blocks absent
from profile-only maps in Figures 2-6 must not be interpreted as biological
absence. Existing sequences, trees, support values, type assignments and Pfam/
PROSITE intervals were not changed.

Files
input_sequences.fasta: three archived protein sequences.
input_profile_intervals.json: unchanged accepted intervals for these records.
parameters.json: thresholds, core ends, source URLs and sequence checksums.
PTS_all_windows.csv: counts and qualification flags for every evaluated window.
PTS_supported_spans.csv: merged spans, composition and sequence checksums.
PTS_example_stretches.csv: three illustrative 100-residue stretches and sequences;
these examples are not the complete PTS spans.
PTS_summary.json: parameters and results in a machine-readable form.
pts_sequence_check.py: reproducible Python 3 standard-library script.

Reproduce
Run in a copy of the extracted folder:
    python pts_sequence_check.py
The command recalculates the CSV and JSON outputs beside the script. It requires
no internet access or additional packages. Original source data retain their
original rights and attribution. This check was added during manuscript revision;
it is not described as part of the original 2024 candidate search.
