## Supplementary material for "From corals to humans: the ancient origins of mucus?": Mucin data: check_alignment_mapping.py

```
from pathlib import Path
import argparse,csv,json,hashlib
ap=argparse.ArgumentParser();ap.add_argument('--package',type=Path,default=Path(__file__).resolve().parent);a=ap.parse_args();P=a.package;O=P/'results';O.mkdir(exist_ok=True)
def fasta(path):return {x.splitlines()[0].split()[0]:''.join(x.splitlines()[1:]).upper() for x in path.read_text().split('>')[1:]}
seqs=fasta(P/'inputs/Cnidarian_proteins_42.fasta');ann=list(csv.DictReader((P/'inputs/Current_tip_assignments.csv').open()));rows=[]
for k in [1,2]:
 ali=fasta(P/f'inputs/tree{k}_full.fasta')
 for r in ann:
  if r['tree']!=str(k) or r['identifier'] not in seqs:continue
  acc=r['identifier'];frag=ali[r['tip']].replace('-','').replace('?','');full=seqs[acc];pos=full.find(frag)
  omitted=[]
  if pos<0:
   # The only tolerated discrepancy is omission of archived unknown residues.
   clean=''.join(c for c in full if c!='X');p=clean.find(frag)
   assert p>=0,(acc,'not an exact match even with X removed')
   coordinates=[i+1 for i,c in enumerate(full) if c!='X'];lo=coordinates[p];hi=coordinates[p+len(frag)-1]
   omitted=[i for i in range(lo,hi+1) if full[i-1]=='X']
   assert full[lo-1:hi].replace('X','')==frag
  else:lo=pos+1;hi=pos+len(frag)
  rows.append(dict(analysis=k,tip=r['tip'],identifier=acc,fragment_length=len(frag),full_sequence_start=lo,full_sequence_end=hi,match='exact contiguous' if not omitted else 'exact after omission of unknown X residues',omitted_X_positions=';'.join(map(str,omitted)),fragment_sha256=hashlib.sha256(frag.encode()).hexdigest(),full_sequence_sha256=hashlib.sha256(full.encode()).hexdigest()))
with (O/'Alignment_fragment_source_mapping.csv').open('w',newline='') as f:w=csv.DictWriter(f,fieldnames=list(rows[0]));w.writeheader();w.writerows(rows)
print(json.dumps([r for r in rows if r['omitted_X_positions']],indent=2));print('Compared',len(rows),'cnidarian tip occurrences')
```
