## Supplementary material for "From corals to humans: the ancient origins of mucus?": Mucin data: prepare_checks.py

```
from pathlib import Path
import json,csv,hashlib,shutil
from zipfile import ZipFile
from datetime import datetime,timezone
ROOT=Path(__file__).resolve().parents[2]
P=ROOT/'output/package'
OUT=ROOT/'output/scientific_checks'
S=OUT/'S15_Phylogenetic_Robustness'
(S/'inputs').mkdir(parents=True,exist_ok=True)
(S/'runs').mkdir(exist_ok=True)
rows=list(csv.DictReader((P/'Supplementary/Supplementary_Data_S6_Sequence_Label_Crosswalk.csv').open()))
AA=set('ACDEFGHIKLMNPQRSTVWY')
scenarios=[]
def write_alignment(name,records,cols,description,k):
    path=S/'inputs'/f'{name}.fasta'
    path.write_text(''.join('>'+tip+'\n'+''.join(seq[i] for i in cols)+'\n' for tip,seq in records))
    colfile=S/'inputs'/f'{name}_columns.csv'
    with colfile.open('w',newline='') as f:
        w=csv.writer(f);w.writerow(['derived_column','original_column']);w.writerows((i+1,c+1) for i,c in enumerate(cols))
    og=[r['newick_tip_id'] for r in rows if r['analysis']==str(k) and 'choanoflagellate' in r['figure_label'].lower() and r['newick_tip_id'] in dict(records)]
    assert len(og)==2,og
    scenarios.append(dict(name=name,original_analysis=k,description=description,input=path.relative_to(S).as_posix(),sequences=len(records),columns=len(cols),sha256=hashlib.sha256(path.read_bytes()).hexdigest(),outgroup=og))
for k in [1,2]:
    path=P/f'Supplementary/Supplementary_Data_S{k}_Tree{k}_Alignment.fas'
    shutil.copy2(path,S/'inputs'/path.name)
    records=[''.join(t.splitlines()[1:]).strip().upper() for t in path.read_text().split('>')[1:]]
    records=[(r['newick_tip_id'],records[int(r['alignment_record_number'])-1]) for r in rows if r['analysis']==str(k)]
    cols=list(range(len(records[0][1])))
    write_alignment(f'tree{k}_full',records,cols,'Original alignment; only headers replaced by S6 stable tip identifiers.',k)
    retained=[i for i in cols if sum(seq[i] in AA for _,seq in records)/len(records)>=.8]
    write_alignment(f'tree{k}_occupancy80',records,retained,'Columns retained when at least 80% of records have a standard amino acid; no realignment or manual outcome-based trimming.',k)
    if k==2:
        iso=next(r['newick_tip_id'] for r in rows if r['analysis']=='2' and '047137780' in r['identifier_bearing_source_header'])
        write_alignment('tree2_one_Hydra_isoform',[(t,s) for t,s in records if t!=iso],cols,'Original alignment with Hydra isoform XP_047137780.1 removed; XP_047137778.1 retained. Other repeated species records retained because locus equivalence is unresolved.',k)
shutil.copy2(P/'Supplementary/Supplementary_Data_S6_Sequence_Label_Crosswalk.csv',S/'inputs/Sequence_Label_Crosswalk.csv')
with ZipFile(P/'Supplementary/Supplementary_Data_S11_Architecture_Tree_Audit.zip') as z:
    (S/'inputs/Current_tip_assignments.csv').write_bytes(z.read('Tree_architecture_audit.csv'))
for k in [1,2]:shutil.copy2(P/f'Supplementary/Supplementary_Data_S{6+k}_Tree{k}_NJ.nwk',S/f'inputs/Original_tree{k}_NJ.nwk')
plan={'created_utc':datetime.now(timezone.utc).isoformat(),'software':'IQ-TREE 2.4.0','purpose':'Sensitivity of existing category clustering to model-based inference, occupancy filtering and redundant Hydra isoforms. This does not establish biological function or independent classifier validation.',
      'model_selection':'ModelFinder Plus restricted to nuclear amino-acid substitution matrices (-m MFP -msub nuclear); default candidate frequency/rate options retained.',
      'support':'1000 ultrafast bootstrap replicates with BNNI refinement, plus 1000 SH-aLRT replicates. These support measures differ from the archived standard NJ bootstrap percentages.',
      'seed':20261118,'threads_per_run':2,'scenarios':scenarios,'outcome_rule':'Report all scenarios, including conflicting or weakly supported relationships; do not select the variant that best preserves the original categories. No original tree or annotation is overwritten.'}
(S/'analysis_plan.json').write_text(json.dumps(plan,indent=2)+'\n')
print(json.dumps(scenarios,indent=2))
```
