## Supplementary material for "From corals to humans: the ancient origins of mucus?": Mucin data: run_ml_checks.py

```
from pathlib import Path
import argparse,json,subprocess,concurrent.futures,time
ap=argparse.ArgumentParser();ap.add_argument('--iqtree',required=True);ap.add_argument('--package',required=True);ap.add_argument('--jobs',type=int,default=4);args=ap.parse_args()
P=Path(args.package).resolve();plan=json.loads((P/'analysis_plan.json').read_text())
def run(s):
    out=P/'runs'/s['name'];out.mkdir(exist_ok=True,parents=True)
    cmd=[str(Path(args.iqtree).resolve()),'-s',str(P/s['input']),'-m','MFP','-msub','nuclear','-B','1000','-bnni','-alrt','1000','-seed',str(plan['seed']),'-nt',str(plan['threads_per_run']),'-wbtl','-o',','.join(s['outgroup']),'-pre',str(out/s['name'])]
    (out/'command.json').write_text(json.dumps(cmd,indent=2)+'\n');t=time.time()
    with (out/'console.txt').open('w') as f:r=subprocess.run(cmd,stdout=f,stderr=subprocess.STDOUT)
    result={'scenario':s['name'],'returncode':r.returncode,'wall_seconds':round(time.time()-t,2)}
    (out/'execution.json').write_text(json.dumps(result,indent=2)+'\n');print(json.dumps(result),flush=True);return result
with concurrent.futures.ThreadPoolExecutor(max_workers=args.jobs) as pool:
    results=list(pool.map(run,plan['scenarios']))
(P/'execution_summary.json').write_text(json.dumps(results,indent=2)+'\n')
assert all(r['returncode']==0 for r in results),results
```
