## Supplementary material for "From corals to humans: the ancient origins of mucus?": Mucin data: run_outgroup_sensitivity.py

```
from pathlib import Path
import json,csv,subprocess,time,hashlib
from datetime import datetime,timezone
ROOT=Path(__file__).resolve().parents[2];P=ROOT/'output/scientific_checks/S15_Phylogenetic_Robustness';exe=ROOT/'working/scientific_checks/software/iqtree-2.4.0-Linux-intel/bin/iqtree2'
original=json.loads((P/'analysis_plan.json').read_text());scenarios=[]
for parent in ['tree1_full','tree2_full','tree2_occupancy80']:
 s=next(s for s in original['scenarios'] if s['name']==parent);log=(P/'runs'/parent/'console.txt').read_text();import re
 model=re.search(r'Best-fit model: (\S+) chosen according to BIC',log).group(1)
 inp=P/s['input'];chunks=inp.read_text().split('>')[1:];out=''.join('>'+x for x in chunks if x.splitlines()[0] not in s['outgroup'])
 name=parent+'_no_outgroups';path=P/'inputs'/(name+'.fasta');path.write_text(out)
 import shutil;shutil.copy2(P/'inputs'/(parent+'_columns.csv'),P/'inputs'/(name+'_columns.csv'))
 scenarios.append(dict(name=name,parent_scenario=parent,original_analysis=s['original_analysis'],description='Both choanoflagellate sequences removed; original retained columns and corresponding parent BIC-selected model held fixed. Unrooted analysis.',input=path.relative_to(P).as_posix(),sequences=s['sequences']-2,columns=s['columns'],sha256=hashlib.sha256(path.read_bytes()).hexdigest(),outgroup=[],model=model))
plan={'created_utc':datetime.now(timezone.utc).isoformat(),'status':'Additional sensitivity analysis specified after the tree2_occupancy80 result; not part of the initial five-scenario plan.','reason':'In tree2_occupancy80 the two designated outgroups do not share an exclusive branch and the full iMucB set is not exclusive. Test sensitivity of unrooted ingroup splits to the presence of those distant sequences; do not select a preferred result or infer a root from these runs.','software':'IQ-TREE 2.4.0','seed':20261118,'threads_per_run':2,'support':'1000 UFBoot2 + BNNI and 1000 SH-aLRT','scenarios':scenarios,'outcome_rule':'Report all three runs alongside all five initial runs, regardless of support for the original categories.'}
(P/'analysis_plan_outgroup_sensitivity.json').write_text(json.dumps(plan,indent=2)+'\n')
def active_iqtree():
 n=0
 for proc in Path('/proc').iterdir():
  if not proc.name.isdigit():continue
  try:
   cmd=(proc/'cmdline').read_bytes().split(b'\0')
   if cmd and cmd[0].decode(errors='replace')==str(exe):n+=1
  except (OSError,PermissionError):pass
 return n
pending=scenarios.copy();running=[];finished=[]
while pending or running:
 for item in running[:]:
  s,proc,f,t=item
  if proc.poll() is not None:
   f.close();r=dict(scenario=s['name'],returncode=proc.returncode,wall_seconds=round(time.time()-t,2));(P/'runs'/s['name']/'execution.json').write_text(json.dumps(r,indent=2)+'\n');finished.append(r);running.remove(item);print(json.dumps(r),flush=True)
 if pending and active_iqtree()<4:
  s=pending.pop(0);D=P/'runs'/s['name'];D.mkdir(exist_ok=True)
  cmd=[str(exe),'-s',str(P/s['input']),'-m',s['model'],'-B','1000','-bnni','-alrt','1000','-seed',str(plan['seed']),'-nt','2','-wbtl','-pre',str(D/s['name'])]
  (D/'command.json').write_text(json.dumps(cmd,indent=2)+'\n');f=(D/'console.txt').open('w');proc=subprocess.Popen(cmd,stdout=f,stderr=subprocess.STDOUT);running.append((s,proc,f,time.time()));print('Started '+s['name']+' model '+s['model'],flush=True)
 else:time.sleep(5)
(P/'execution_summary_outgroup_sensitivity.json').write_text(json.dumps(finished,indent=2)+'\n');assert all(r['returncode']==0 for r in finished)
```
