## Supplementary material for "From corals to humans: the ancient origins of mucus?": Mucin data: plot_ml_trees.py

```
"""Render the saved ML trees without altering topology, lengths or support labels."""
from pathlib import Path
import argparse,json,csv
import matplotlib
matplotlib.use('Agg')
import matplotlib.pyplot as plt
from Bio import Phylo
ap=argparse.ArgumentParser();ap.add_argument('--package',type=Path,default=Path(__file__).resolve().parent);a=ap.parse_args();P=a.package
ann={r['tip']:r for r in csv.DictReader((P/'inputs/Current_tip_assignments.csv').open())};plans=json.loads((P/'analysis_plan.json').read_text())['scenarios']
if (P/'analysis_plan_outgroup_sensitivity.json').exists():plans+=json.loads((P/'analysis_plan_outgroup_sensitivity.json').read_text())['scenarios']
O=P/'results/Trees';O.mkdir(exist_ok=True,parents=True)
plt.rcParams.update({'font.family':'DejaVu Sans','font.size':8,'svg.fonttype':'none','pdf.fonttype':42})
for s in plans:
 D=P/'runs'/s['name'];f=D/(s['name']+'.treefile')
 if not f.exists() or not (D/'execution.json').exists():continue
 tree=Phylo.read(f,'newick');tips=tree.get_terminals();n=len(tips);ys={t:n-1-i for i,t in enumerate(tips)};
 def height(c):return 0 if not c.clades else 1+max(height(t) for t in c.clades)
 h=height(tree.root);xs={c:h-height(c) for c in tree.find_clades()};maxx=h
 def y(c):
  if c not in ys:ys[c]=sum(y(t) for t in c.clades)/len(c.clades)
  return ys[c]
 y(tree.root)
 fig,ax=plt.subplots(figsize=(13.2,max(8,n*.225+1.6)));fig.subplots_adjust(left=.05,right=.54,top=.90,bottom=.085)
 colors={'iMucA':'#aa8300','iMucAB':'#2476b2','iMucB':'#c75516'}
 for c in tree.find_clades(order='preorder'):
  xx=xs[c];yy=ys[c]
  if c.clades:
   ax.plot([xx,xx],[min(ys[x] for x in c.clades),max(ys[x] for x in c.clades)],color='#65727a',lw=.7)
   for child in c.clades:ax.plot([xx,xs[child]],[ys[child],ys[child]],color='#65727a',lw=.7)
   label=c.name if c.name else (str(c.confidence) if c.confidence is not None else '')
   if c is not tree.root and label:ax.text(xx,yy+.12,label,ha='right',va='bottom',fontsize=6.1,color='#39444b',bbox=dict(facecolor='white',edgecolor='none',pad=.15))
  else:
   r=ann[c.name];g=r['type'].split(' ')[0].replace('-like','');label=r['identifier']+'  |  '+r['species']+'  '+r['type'].split(' ')[0] if r['type']!='comparator' else r['display_label']+'  |  '+c.name
   ax.text(xx+maxx*.018,yy,label,ha='left',va='center',fontsize=8,color=colors.get(g,'#34444e'),clip_on=False)
 ax.set_xlim(-maxx*.015,maxx*1.03);ax.set_ylim(-1,n);ax.set_yticks([]);ax.set_xticks([])
 for side in ['top','left','right']:ax.spines[side].set_visible(False)
 ax.spines['bottom'].set_visible(False);ax.tick_params(axis='x',colors='#65727a')
 title=s['name'].replace('_',' ')
 fig.text(.04,.965,'Maximum-likelihood sensitivity analysis',fontsize=15,fontweight='bold',color='#253640')
 fig.text(.04,.936,title+'  |  '+str(s['sequences'])+' sequences, '+str(s['columns'])+' input columns',fontsize=11,color='#526572')
 fig.text(.04,.042,'Branch labels: SH-aLRT / UFBoot2 + BNNI (%), 1000 replicates each. All support values are displayed unchanged.',fontsize=8.2,color='#526572')
 fig.text(.04,.024,'Unrooted topology displayed as a cladogram; branch lengths are not shown. Exact inferred lengths are retained in the accompanying Newick files.',fontsize=8.2,color='#526572')
 for ext in ['pdf','svg','png']:fig.savefig(O/(s['name']+'.'+ext),dpi=220)
 plt.close(fig)
print('Rendered',len(list(O.glob('*.pdf'))),'completed trees')
```
