## Supplementary material for "From corals to humans: the ancient origins of mucus?": Mucin data: README.md

# Supplementary Data S15
## Maximum-likelihood sensitivity of mucin sequence groups

These are new analyses of the archived S1/S2 amino acid alignments, performed during manuscript preparation on 18 November 2026. They supplement the original neighbour-joining trees, which remain unchanged in Figures 3/4 and S7/S8. No new candidate search, sequence realignment or profile annotation was performed.

## Principal results

Values below are SH-aLRT / UFBoot2 with BNNI, in percent; each used 1000 replicates. These are not the same support measures as the original standard neighbour-joining bootstrap values. "Absent" means no unrooted edge exactly isolates the assigned set; it does not mean a bootstrap value of zero. iMucB contains 12 assigned records in cross-lineage runs and 16 in cnidarian-focused runs. The A group contains five records throughout. The A/AB assemblage contains ten, twelve or eleven records according to dataset and isoform inclusion. "-like" records are included in their corresponding categories.

| Analysis | Sequences | Columns | iMucA | iMucB | Original 11-protein B core | A/AB assemblage |
|---|---:|---:|---|---|---|---|
| Cross-lineage full | 50 | 1111 | 100/100 | 99.9/100 | 99.9/100 | 100/97 |
| Cross-lineage 80% occupancy | 50 | 658 | 100/100 | 99.8/99 | 100/100 | 100/96 |
| Cnidarian full | 35 | 1207 | 100/100 | 78.7/37 | 97.7/96 | 100/99 |
| Cnidarian 80% occupancy | 35 | 674 | 100/100 | Absent | 98.7/97 | 100/99 |
| Cnidarian one Hydra AB isoform | 34 | 1207 | 100/100 | 78.8/55 | 97.5/97 | 100/100 |
| Cross-lineage full, no outgroups | 48 | 1111 | 100/100 | 100/100 | 99.9/100 | 100/100 |
| Cnidarian full, no outgroups | 33 | 1207 | 100/100 | 38.3/36 | 98.2/97 | 100/100 |
| Cnidarian filtered, no outgroups | 33 | 674 | 100/100 | 74.4/69 | 98.8/98 | 100/100 |

The original 12-protein iMucB grouping is strongly supported in all three cross-lineage likelihood runs. Its expanded 16-protein boundary is weak or absent under the tested settings, even after outgroup removal. In the filtered cnidarian run with outgroups, the smallest branch side containing the 16 candidates additionally contains choanoflagellate XP_004991631.1. The original eleven-protein anthozoan core remains strongly supported throughout. The two added octocoral pairs are each supported at 100% UFBoot2, but their broader joins, including the position of Hydra XP_047137084.1, are uncertain. No assigned proteins were discarded or relabelled to make the trees agree.

The five-protein A group and the combined A/AB assemblage remain exclusive in all eight analyses. AB alone never forms an exclusive branch. The two designated choanoflagellate outgroups do not form an exclusive pair in any of the five initial likelihood analyses. All trees are treated as unrooted for membership auditing. The broader connection between iMucB and sampled chordates is substantially less secure than the original iMucB grouping; see the full branch table. These results do not establish vertebrate orthology, an evolutionary root or ancestral domain gains/losses.

## Analysis design

analysis_plan.json records five scenarios specified before their outcomes: both original alignments; versions retaining columns with at least 80% standard amino acid occupancy; and the original cnidarian alignment with Hydra XP_047137780.1 removed while XP_047137778.1 is retained. The latter are isoforms of one gene, not independent species observations.

analysis_plan_outgroup_sensitivity.json records the three follow-up analyses specified after the filtered cnidarian result exposed non-exclusive outgroups and iMucB. Both choanoflagellates were removed from the full cross-lineage, full cnidarian and filtered cnidarian inputs. Columns and the corresponding parent model were held fixed. These tests are explicitly subsequent sensitivity analyses, not prospectively specified independent validation. All eight outcomes are reported.

IQ-TREE 2.4.0 used seed 20261118, two threads per run, -B 1000 -bnni -alrt 1000 and branch-length-bearing bootstrap trees (-wbtl). ModelFinder Plus (-m MFP -msub nuclear) selected models by BIC for the initial five runs, using its default rate/frequency candidate options. WAG+R4 was selected in four cases; WAG+R3 was selected for the filtered cnidarian alignment. The subsequent runs held the matched parent model fixed. Raw commands and logs preserve all settings. Software origin and checksums are in software_environment.json; the executable is not redistributed.

Amino acid composition tests flag 5–16 records in the initial datasets at IQ-TREE's unadjusted 5% threshold, including both designated outgroups. Flags remain in the three outgroup-free runs. These are diagnostics, not proof that composition caused a particular topology or a complete test of model adequacy. Selecting the best candidate model, trimming by occupancy and removing outgroups do not validate every alignment column or replace broader sampling of related VWD-containing protein families.

## Sequence-fragment mapping

The 22 cross-lineage and 33 cnidarian tip occurrences map to the archived 42-protein catalogue. Twenty-one of 22 and 32 of 33, respectively, are exact contiguous subsequences. In both alignments KXJ12647.1 is the same 659-residue fragment, identical to full-protein residues 188–849 after omission of unknown X residues at 271, 425 and 556. No other residues differ. This documents the observed correspondence; it does not reconstruct the historical reason for omitting those Xs. Original aligned residues were not changed. Exact coordinates and sequence hashes are in results/Alignment_fragment_source_mapping.csv.

## Files

- inputs: original alignment copies, stable-tip inputs and derived column mappings, unchanged full cnidarian sequences, label crosswalk, current assignments and original Newick trees.
- runs: all eight actual command records, logs, model-selection files where applicable, final treefiles, bootstrap trees, checkpoints and completion records.
- results/Group_support_summary.csv: target tip sets, exact exclusivity, smallest enclosing unrooted branch sides and support of those enclosing sides. For a non-exclusive category, enclosing-branch support is not support for the category itself.
- results/All_oriented_branch_sides.csv: both orientations of every inspected branch, exact identifiers, support labels and inferred lengths.
- results/Run_diagnostics.csv: chosen models, composition flags, outgroup status and tree checksums.
- results/Trees: uncluttered cladograms of all eight saved topologies. Branch lengths are not drawn in these displays; exact inferred lengths remain in the Newick files. No support values or topology were changed.
- results/Validation.json: independent Biopython parsing verified exclusivity and support, and counted exactly 1000 bootstrap trees per run.
- execution_source: original orchestration and preparation scripts, retained as execution records with their original working-directory assumptions.

## Reproduction

Use Python 3 and IQ-TREE 2.4.0. The following commands are relative to an extracted copy of this S15 folder:

    python rebuild_ml_inputs.py --package . --output rebuilt_inputs
    python reproduce_ml.py --iqtree /path/to/iqtree2 --package . --output ml_rerun --jobs 1
    python summarize_ml_checks.py --package .
    python check_alignment_mapping.py --package .

The first command regenerates all eight input alignments and verifies their saved SHA-256 values. The second writes new analyses to ml_rerun, leaving archived runs intact; each job uses two threads. The summaries and mapping commands inspect the archived runs and overwrite their derived tables. Run them in a copy if retaining local files unchanged matters. Rendering requires matplotlib and Biopython (the supplied rendering used Biopython 1.85):

    python plot_ml_trees.py --package .
    python verify_ml_outputs.py --package .

Inputs, versions and seeds are recorded; numerical optimisation can vary across computing environments. The eight analyses reuse related alignments and are sensitivity checks, not independent biological replication or independent validation of the post hoc classification.

## Method references

Minh et al. (2020). IQ-TREE 2. Molecular Biology and Evolution 37, 1530–1534. https://doi.org/10.1093/molbev/msaa015
Kalyaanamoorthy et al. (2017). ModelFinder. Nature Methods 14, 587–589. https://doi.org/10.1038/nmeth.4285
Hoang et al. (2018). UFBoot2. Molecular Biology and Evolution 35, 518–522. https://doi.org/10.1093/molbev/msx281
