## Supplementary material for "From corals to humans: the ancient origins of mucus?": Mucin data: rebuild_ml_inputs.py

```
"""Regenerate the five specified sensitivity alignments and verify recorded hashes."""
from pathlib import Path
import argparse,csv,json,hashlib
ap=argparse.ArgumentParser();ap.add_argument('--package',type=Path,default=Path(__file__).resolve().parent);ap.add_argument('--output',type=Path,default=Path('rebuilt_inputs'));a=ap.parse_args();P=a.package;O=a.output;O.mkdir(exist_ok=True,parents=True)
plan=json.loads((P/'analysis_plan.json').read_text())
extra=P/'analysis_plan_outgroup_sensitivity.json'
if extra.exists():plan['scenarios']+=json.loads(extra.read_text())['scenarios']
cross=list(csv.DictReader((P/'inputs/Sequence_Label_Crosswalk.csv').open()));AA=set('ACDEFGHIKLMNPQRSTVWY')
for s in plan['scenarios']:
 k=s['original_analysis'];chunks=(P/f'inputs/Supplementary_Data_S{k}_Tree{k}_Alignment.fas').read_text().split('>')[1:];seqs=[''.join(x.splitlines()[1:]).upper() for x in chunks]
 recs=[(r['newick_tip_id'],seqs[int(r['alignment_record_number'])-1]) for r in cross if r['analysis']==str(k)]
 cols=list(range(len(recs[0][1])))
 if s.get('parent_scenario',s['name']).endswith('occupancy80'):cols=[i for i in cols if sum(seq[i] in AA for _,seq in recs)/len(recs)>=.8]
 if s['name']=='tree2_one_Hydra_isoform':
  iso=next(r['newick_tip_id'] for r in cross if r['analysis']=='2' and '047137780' in r['identifier_bearing_source_header']);recs=[(t,seq) for t,seq in recs if t!=iso]
 if s['name'].endswith('_no_outgroups'):
  outgroups={r['newick_tip_id'] for r in cross if r['analysis']==str(k) and 'choanoflagellate' in r['figure_label'].lower()};recs=[(t,seq) for t,seq in recs if t not in outgroups]
 data=''.join('>'+tip+'\n'+''.join(seq[i] for i in cols)+'\n' for tip,seq in recs).encode();assert hashlib.sha256(data).hexdigest()==s['sha256'],s['name']
 (O/(s['name']+'.fasta')).write_bytes(data)
 with (O/(s['name']+'_columns.csv')).open('w',newline='') as f:w=csv.writer(f);w.writerow(['derived_column','original_column']);w.writerows((i+1,c+1) for i,c in enumerate(cols))
 print(s['name'],len(recs),len(cols),'SHA-256 verified')
```
