## Supplementary material for "From corals to humans: the ancient origins of mucus?": Mucin data: reproduce_ml.py

```
"""Rerun all archived sensitivity scenarios into a new output directory."""
from pathlib import Path
import argparse,json,subprocess,concurrent.futures,shutil,time
ap=argparse.ArgumentParser();ap.add_argument('--iqtree',required=True);ap.add_argument('--package',type=Path,default=Path(__file__).resolve().parent);ap.add_argument('--output',type=Path,default=Path('ml_rerun'));ap.add_argument('--jobs',type=int,default=1);a=ap.parse_args();P=a.package.resolve();O=a.output.resolve();exe=shutil.which(a.iqtree) or str(Path(a.iqtree).resolve());assert Path(exe).is_file();O.mkdir(exist_ok=True,parents=True)
plans=[json.loads((P/'analysis_plan.json').read_text())]
if (P/'analysis_plan_outgroup_sensitivity.json').exists():plans.append(json.loads((P/'analysis_plan_outgroup_sensitivity.json').read_text()))
items=[(plan,s) for plan in plans for s in plan['scenarios']]
def run(item):
 plan,s=item;D=O/s['name'];D.mkdir(exist_ok=True)
 cmd=[exe,'-s',str(P/s['input']),'-m',s.get('model','MFP')]
 if 'model' not in s:cmd+=['-msub','nuclear']
 cmd+=['-B','1000','-bnni','-alrt','1000','-seed',str(plan['seed']),'-nt',str(plan['threads_per_run']),'-wbtl']
 if s['outgroup']:cmd+=['-o',','.join(s['outgroup'])]
 cmd+=['-pre',str(D/s['name'])];(D/'command.json').write_text(json.dumps(cmd,indent=2)+'\n');t=time.time()
 with (D/'console.txt').open('w') as f:r=subprocess.run(cmd,stdout=f,stderr=subprocess.STDOUT)
 out=dict(scenario=s['name'],returncode=r.returncode,wall_seconds=round(time.time()-t,2));(D/'execution.json').write_text(json.dumps(out,indent=2)+'\n');print(json.dumps(out),flush=True);return out
with concurrent.futures.ThreadPoolExecutor(max_workers=a.jobs) as pool:results=list(pool.map(run,items))
(O/'execution_summary.json').write_text(json.dumps(results,indent=2)+'\n');assert all(r['returncode']==0 for r in results)
```
