## Supplementary material for "From corals to humans: the ancient origins of mucus?": Mucin data: tree2_full_no_outgroups.pdf

### Maximum-likelihood sensitivity analysis

tree2 full no outgroups | 33 sequences, 1207 input columns

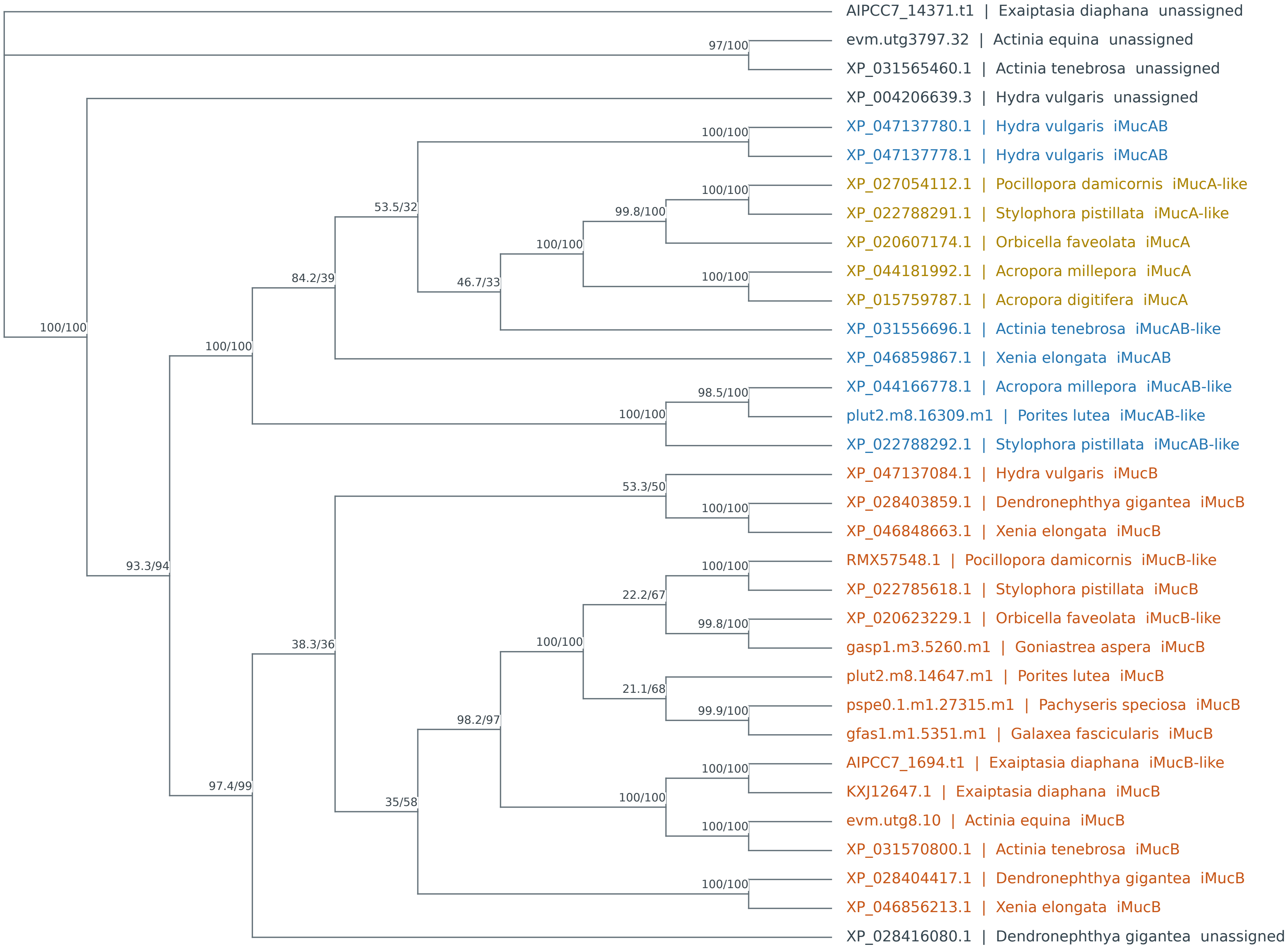



Branch labels: SH-aLRT / UFBoot2 + BNNI (%), 1000 replicates each. All support values are displayed unchanged.
Unrooted topology displayed as a cladogram; branch lengths are not shown. Exact inferred lengths are retained in the accompanying Newick files.
