## Supplementary material for "From corals to humans: the ancient origins of mucus?": Mucin data: summarize_ml_checks.py

```
"""Audit exact tip sets in unrooted IQ-TREE branches; standard library only."""
from pathlib import Path
import re,json,csv,argparse
ap=argparse.ArgumentParser();ap.add_argument('--package',type=Path,default=Path(__file__).resolve().parent);ap.add_argument('--allow-partial',action='store_true');args=ap.parse_args();P=args.package;O=P/'results';O.mkdir(exist_ok=True)
plan=json.loads((P/'analysis_plan.json').read_text())
extra=P/'analysis_plan_outgroup_sensitivity.json'
if extra.exists():plan['scenarios']+=json.loads(extra.read_text())['scenarios']
ann=list(csv.DictReader((P/'inputs/Current_tip_assignments.csv').open()))
def parse(s):
 tokens=re.findall(r'\(|\)|,|:|;|[^\s(),:;]+',s);i=0;nodes=[]
 def rec():
  nonlocal i
  n={'children':[],'label':'','length':None}
  if tokens[i]=='(':
   i+=1;n['children'].append(rec())
   while tokens[i]==',':i+=1;n['children'].append(rec())
   assert tokens[i]==')';i+=1
   if tokens[i] not in [':',',',')',';']:n['label']=tokens[i].strip("'");i+=1
  else:n['tip']=tokens[i];i+=1
  if tokens[i]==':':i+=1;n['length']=float(tokens[i]);i+=1
  n['tips']=sum((x['tips'] for x in n['children']),[]) if n['children'] else [n['tip']];nodes.append(n);return n
 root=rec();assert tokens[i]==';';return root,nodes
summary=[];allbranches=[];diagnostics=[]
for s in plan['scenarios']:
 name=s['name'];D=P/'runs'/name;f=D/(name+'.treefile');done=D/'execution.json'
 if not f.exists() or not done.exists():
  if args.allow_partial:continue
  raise RuntimeError('Scenario not complete: '+name)
 assert json.loads(done.read_text())['returncode']==0
 root,nodes=parse(f.read_text());alltips=set(root['tips']);m={r['tip']:r for r in ann if r['tree']==str(s['original_analysis']) and r['tip'] in alltips}
 assert len(alltips)==s['sequences'] and set(m)==alltips
 group=lambda g:{t for t,r in m.items() if r['type'].split(' ')[0].replace('-like','')==g}
 groups={g:group(g) for g in ['iMucA','iMucAB','iMucB']};groups['iMucA_plus_iMucAB']=groups['iMucA']|groups['iMucAB'];
 core_ids={r['identifier'] for r in ann if r['tree']=='1' and r['type'].split(' ')[0].replace('-like','')=='iMucB' and r['identifier']!='XP_047137084.1'}
 groups['original_iMucB_anthozoan_subset']={t for t,r in m.items() if r['identifier'] in core_ids}
 if s['original_analysis']==2:
  groups['octocoral_iMucB_pair_1']={t for t,r in m.items() if r['identifier'] in ['XP_028404417.1','XP_046856213.1']}
  groups['octocoral_iMucB_pair_2']={t for t,r in m.items() if r['identifier'] in ['XP_028403859.1','XP_046848663.1']}

 if s['outgroup']:groups['choanoflagellate_outgroups']=set(s['outgroup'])
 if s['original_analysis']==1:
  nonvert={f'T1_{i:03}' for i in [34,35,36,37]};vert={f'T1_{i:03}' for i in list(range(25,34))+list(range(38,49))}
  groups['iMucB_plus_nonvertebrate_chordates']=groups['iMucB']|nonvert
  groups['iMucB_plus_all_chordates']=groups['iMucB']|nonvert|vert
 branches=[]
 for n in nodes:
  if n is root:continue
  vals=n['label'].split('/');sha=uf=''
  if len(vals)==2:sha,uf=map(float,vals)
  for tips in [set(n['tips']),alltips-set(n['tips'])]:
   if len(tips)<2:continue
   b={'scenario':name,'tip_count':len(tips),'SH_aLRT_percent':sha,'UFBoot2_BNNI_percent':uf,'branch_length':n['length'],'tips':';'.join(sorted(tips)),'identifiers':';'.join(m[t]['identifier'] for t in sorted(tips))}
   branches.append((tips,b));allbranches.append(b)
 for g,wanted in groups.items():
  assert wanted
  # Both orientations of every unrooted edge are inspected; no assumed root.
  candidates=[(t,b) for t,b in branches if wanted<=t]
  if not candidates:candidates=[(alltips,dict(SH_aLRT_percent='',UFBoot2_BNNI_percent=''))]
  tips,b=min(candidates,key=lambda x:len(x[0]));extra=tips-wanted
  summary.append({'scenario':name,'target_group':g,'target_n':len(wanted),'exclusive_split':not extra,'smallest_enclosing_side_n':len(tips),'enclosing_SH_aLRT_percent':b['SH_aLRT_percent'],'enclosing_UFBoot2_BNNI_percent':b['UFBoot2_BNNI_percent'],'additional_identifiers':';'.join(m[t]['identifier'] for t in sorted(extra)),'target_tips':';'.join(sorted(wanted))})
 log=(D/'console.txt').read_text();model=re.search(r'Best-fit model: (\S+) chosen according to BIC',log);bad=re.findall(r'^\s*\d+\s+(T[12]_\d+)\s+[\d.]+%\s+failed\s+([\d.]+)%',log,re.M);conv=re.findall(r'(?:Pearson|correlation coefficient)[^\n]*',log,re.I)
 diagnostics.append({'scenario':name,'sequence_count':s['sequences'],'alignment_columns':s['columns'],'model':model.group(1) if model else s.get('model',''), 'model_basis':'BIC selected in this run' if model else 'held fixed from matched parent run', 'designated_outgroup_split_present':any(set(s['outgroup'])==t for t,b in branches) if s['outgroup'] else 'not applicable', 'composition_flagged_n':len(bad),'composition_flagged_tips':';'.join(t for t,p in bad),'composition_flagged_identifiers':';'.join(m[t]['identifier'] for t,p in bad),'bootstrap_convergence_log':' | '.join(conv[-3:]),'treefile_sha256':__import__('hashlib').sha256(f.read_bytes()).hexdigest()})
def save(filename,rows):
 if not rows:return
 with (O/filename).open('w',newline='') as f:w=csv.DictWriter(f,fieldnames=list(rows[0]));w.writeheader();w.writerows(rows)
save('Group_support_summary.csv',summary);save('All_oriented_branch_sides.csv',allbranches);save('Run_diagnostics.csv',diagnostics)
print(json.dumps(diagnostics,indent=2))
for r in summary:print(r['scenario'],r['target_group'],r['target_n'],r['exclusive_split'],str(r['enclosing_SH_aLRT_percent'])+'/'+str(r['enclosing_UFBoot2_BNNI_percent']),r['additional_identifiers'])
```
