## Supplementary material for "From corals to humans: the ancient origins of mucus?": Mucin data: verify_ml_outputs.py

```
from pathlib import Path
import csv,json,hashlib
from Bio import Phylo
import argparse
ap=argparse.ArgumentParser();ap.add_argument('--package',type=Path,default=Path(__file__).resolve().parent);a=ap.parse_args();P=a.package;rows=list(csv.DictReader((P/'results/Group_support_summary.csv').open()));checks=[]
for name in sorted({r['scenario'] for r in rows}):
 D=P/'runs'/name;t=Phylo.read(D/(name+'.treefile'),'newick');alltips={x.name for x in t.get_terminals()};splits=[]
 for c in t.find_clades():
  if c is t.root:continue
  one={x.name for x in c.get_terminals()};splits.extend([(one,c),(alltips-one,c)])
 for r in [r for r in rows if r['scenario']==name]:
  wanted=set(r['target_tips'].split(';'));matches=[c for x,c in splits if x==wanted];assert bool(matches)==(r['exclusive_split']=='True'),(name,r)
  if matches:
   label=matches[0].name;sha,uf=map(float,label.split('/'));assert sha==float(r['enclosing_SH_aLRT_percent']) and uf==float(r['enclosing_UFBoot2_BNNI_percent'])
 boot=D/(name+'.ufboot');n=sum(1 for line in boot.open() if line.strip().endswith(';'));assert n==1000,(name,n)
 assert json.loads((D/'execution.json').read_text())['returncode']==0
 checks.append(dict(scenario=name,tip_count=len(alltips),bootstrap_trees=n,independent_Biopython_split_check=True,tree_sha256=hashlib.sha256((D/(name+'.treefile')).read_bytes()).hexdigest()))
(P/'results/Validation.json').write_text(json.dumps(checks,indent=2)+'\n');print('Verified',len(checks),'trees, 1000 bootstrap trees per run, and all exclusive-group support values.')
```
