## Supplementary material for "From corals to humans: the ancient origins of mucus?": Mucin data: compare_til_regions.py

```
"""Compare archived PF01826 alignments; no new domain calls or structural prediction."""
from pathlib import Path
import csv,json,hashlib,argparse
ap=argparse.ArgumentParser();ap.add_argument('--package',type=Path,default=Path(__file__).resolve().parent);args=ap.parse_args()
P=args.package;I=P/'inputs';O=P/'results';O.mkdir(exist_ok=True)
seqs={r['accession']:r['sequence'].upper() for r in json.loads((I/'input_sequences.json').read_text())}
assign={r['identifier']:r for r in csv.DictReader((I/'Type_assignment_corrections.csv').open())}
profiles=list(csv.DictReader((I/'S9_Figure_mapping.csv').open()))
hits=json.loads((I/'til_local_results.json').read_text());GA=24.5
consensus='CPANEEYSECGSACEKTCSNLEKKEECEEECVEGCVCKEGFVL SSEGKCVPLEEC'.replace(' ','')
assert len(consensus)==55,len(consensus)
cys=[i+1 for i,c in enumerate(consensus) if c=='C']
assert cys==[1,10,14,18,27,31,35,37,49,55],cys
rows=[];summary=[]
for acc,seq in seqs.items():
 a=assign[acc];ps=[r for r in profiles if r['Protein identifier']==acc]
 c8=sorted([(int(r['Start (aa)']),int(r['End (aa)'])) for r in ps if r['Model accession']=='PF08742'])
 vwd=sorted([(int(r['Start (aa)']),int(r['End (aa)'])) for r in ps if r['Model accession']=='PF00094'])
 assert len(c8)>=3,(acc,c8)
 left=c8[1][1];right=vwd[2][0] if len(vwd)>=3 else c8[2][0]
 bound='third VWD start' if len(vwd)>=3 else 'third C8 start (third VWD not accepted)'
 ah=[r for r in hits if r['accession']==acc and r['mode']=='sensitive' and r['score']>0]
 ah.sort(key=lambda r:r['start'])
 relevant=[]
 for h in ah:
  if h['end']>=right:continue
  region='between second C8 and '+bound if h['start']>left else 'earlier N-terminal region'
  # Include accepted earlier TIL calls as within-protein positive controls only.
  accepted=h['domain_included'] and h['hit_included']
  if h['start']<=left and not accepted:continue
  modelpos=h['model_start']-1;aligned=['-']*55;covered=set()
  assert len(h['sequence'])==len(h['hmm_sequence'])
  assert h['sequence'].replace('-','').upper()==seq[h['start']-1:h['end']],(acc,h)
  for aa,mm in zip(h['sequence'],h['hmm_sequence']):
   if mm!='.':
    modelpos+=1;covered.add(modelpos);aligned[modelpos-1]=aa.upper()
  assert modelpos==h['model_end']
  overlaps=[f"{k['start']}-{k['end']}" for k in ah if k is not h and max(k['start'],h['start'])<=min(k['end'],h['end'])]
  r=dict(identifier=acc,current_type=a['revised_type'],start=h['start'],end=h['end'],region=region,status='accepted' if accepted else 'below gathering threshold',domain_bits=round(h['score'],4),sequence_bits=round(h['sequence_score'],4),domain_margin_from_GA_bits=round(h['score']-GA,4),model_start=h['model_start'],model_end=h['model_end'],model_coverage_percent=round(100*len(covered)/55,2),profile_cysteine_positions_covered=sum(p in covered for p in cys),profile_cysteine_positions_matched=sum(aligned[p-1]=='C' for p in cys),cysteines_in_reported_query=sum(c.upper()=='C' for c in h['sequence']),overlapping_sensitive_intervals=';'.join(overlaps),model_aligned_query=''.join(aligned))
  rows.append(r)
  if h['start']>left:relevant.append(r)
 summary.append(dict(identifier=acc,current_type=a['revised_type'],second_C8_end=left,downstream_boundary_start=right,downstream_boundary=bound,accepted_intervals=';'.join(f"{r['start']}-{r['end']}" for r in relevant if r['status']=='accepted'),accepted_scores=';'.join(str(r['domain_bits']) for r in relevant if r['status']=='accepted'),below_GA_intervals=';'.join(f"{r['start']}-{r['end']}" for r in relevant if r['status']!='accepted'),below_GA_scores=';'.join(str(r['domain_bits']) for r in relevant if r['status']!='accepted'),sequence_sha256=hashlib.sha256(seq.encode()).hexdigest()))
def save(name,records):
 with (O/name).open('w',newline='') as f:
  w=csv.DictWriter(f,fieldnames=list(records[0]));w.writeheader();w.writerows(records)
save('TIL_region_comparison.csv',rows);save('TIL_by_protein.csv',summary)
(O/'Model_position_alignment.fasta').write_text('>PF01826_25_consensus_model_positions_1_55\n'+consensus+'\n'+''.join(f">{r['identifier']}__{r['start']}_{r['end']}__{r['status'].replace(' ','_')}\n{r['model_aligned_query']}\n" for r in rows))
method={'purpose':'Position- and profile-alignment comparison of archived S12 results; no new HMM search, domain annotation or structure prediction.','profile':'PF01826.25','GA_bits':GA,'profile_cysteine_positions':cys,'alignment':'Query letters mapped to the archived HMM match-state positions; insertions omitted, unaligned or deleted positions shown as a dash. Mapping is profile-guided, not independent evidence of homology.','selection':'All sensitive-pass score>0 hits strictly after the second accepted C8 and before the third accepted VWD (or third C8 where VWD absent), plus accepted earlier N-terminal TIL regions as positive controls. Overlapping hits remain separate reported alignments, not independent biological domains.','source_verification':'Every reported query interval matches the unchanged full sequence exactly after alignment gaps are removed.','interpretation':'Weak matches and conserved cysteines are compatible with divergent TIL-like sequence but cannot establish domain presence, boundaries, disulfide bonds or fold. Non-detection is not demonstrated domain loss. Accepted calls retain S12 criteria.'}
(O/'method.json').write_text(json.dumps(method,indent=2)+'\n')
print(json.dumps(summary,indent=2))
```
