## Supplementary material for "From corals to humans: the ancient origins of mucus?": Mucin data: plot_til_comparison.py

```
from pathlib import Path
import csv,argparse
import matplotlib
matplotlib.use('Agg')
import matplotlib.pyplot as plt
from matplotlib.lines import Line2D
ap=argparse.ArgumentParser();ap.add_argument('--package',type=Path,default=Path(__file__).resolve().parent);a=ap.parse_args();P=a.package
rows=list(csv.DictReader((P/'results/TIL_region_comparison.csv').open()));proteins=list(csv.DictReader((P/'results/TIL_by_protein.csv').open()))
plt.rcParams.update({'font.family':'DejaVu Sans','font.size':9,'svg.fonttype':'none','pdf.fonttype':42})
fig,ax=plt.subplots(figsize=(10.7,7.3));fig.subplots_adjust(left=.29,right=.96,top=.83,bottom=.16)
blue='#246392';grey='#727c85'
for n,p in enumerate(proteins):
 y=len(proteins)-1-n;left=int(p['second_C8_end']);right=int(p['downstream_boundary_start']);length=right-left
 ax.plot([0,length],[y,y],color='#bdc6ce',lw=1.4,zorder=1)
 ax.plot([0],[y],'s',color='#d29a25',markersize=5)
 ax.plot([length],[y],'|',color='#52606d',markersize=10)
 r=[r for r in rows if r['identifier']==p['identifier'] and r['region'].startswith('between')]
 for j,h in enumerate(r):
  start=int(h['start'])-left;end=int(h['end'])-left;yes=h['status']=='accepted';yy=y+(0.08 if yes else -.09)
  ax.plot([start,end],[yy,yy],color=blue if yes else grey,lw=5 if yes else 2.5,solid_capstyle='butt',linestyle='-' if yes else '--')
  ax.text((start+end)/2,y+.23,f"{float(h['domain_bits']):.2f}",ha='center',va='bottom',fontsize=7.8,color=blue if yes else '#555d65')
 ax.text(-7,y,p['identifier']+'  '+p['current_type'],ha='right',va='center',fontsize=8.7)
 ax.text(length+5,y,('C8₃*' if 'not accepted' in p['downstream_boundary'] else 'VWD₃'),ha='left',va='center',fontsize=7.7,color='#52606d')
ax.set_xlim(-3,405);ax.set_ylim(-.6,12);ax.set_yticks([]);ax.set_xticks(range(0,401,50));ax.set_xlabel('Residues after the end of the second accepted C8 match',labelpad=10)
for s in ['left','right','top']:ax.spines[s].set_visible(False)
ax.spines['bottom'].set_color('#adb5bd');ax.tick_params(axis='x',colors='#52606d')
fig.text(.04,.96,'TIL profile evidence in the second assembly region',fontsize=15,fontweight='bold',color='#243640')
fig.text(.04,.92,'Accepted and weak matches occupy comparable parts of the VWD/C8 framework.',fontsize=10,color='#52606d')
fig.legend(handles=[Line2D([0],[0],color=blue,lw=5,label='Accepted in S12'),Line2D([0],[0],color=grey,lw=2.5,ls='--',label='Below gathering threshold')],loc='upper left',bbox_to_anchor=(.28,.89),frameon=False,ncol=2,fontsize=9)
fig.text(.04,.075,'Numbers are archived PF01826.25 domain bit scores; gathering threshold = 24.5 bits. Coordinates are relative, not normalised.',fontsize=8.2,color='#52606d')
fig.text(.04,.051,'*Third C8 anchors XP_022788291.1 because no third VWD match was accepted. Weak overlapping calls are not independent domains.',fontsize=8.2,color='#52606d')
fig.text(.04,.027,'These profile matches do not establish domain absence, a folded TIL domain or disulfide bonding. Exact intervals and alignments are in the CSV files.',fontsize=8.2,color='#52606d')
for ext in ['png','svg','pdf']:fig.savefig(P/'results'/f'TIL_region_comparison.{ext}',dpi=300)
```
