## Supplementary material for "From corals to humans: the ancient origins of mucus?": Mucin data: README.txt

Supplementary Data S16 — Position-specific comparison of TIL profile evidence

Purpose
This comparison examines what the archived S12 matches actually imply for the iMucA/iMucAB distinction. It does not run another domain search or establish a folded structure. Original sequences, S12 outputs and accepted S9 profile coordinates are unchanged.

Results
All five iMucA/A-like proteins contain one or two reported subthreshold TIL-like alignments after the second accepted C8. Domain scores range from 12.67 to 19.66 bits, below the PF01826.25 gathering threshold of 24.5 bits. Three proteins (XP_020607174.1, XP_027054112.1 and XP_022788291.1) each have a weak alignment spanning all 55 model positions and matching all ten consensus cysteine positions. This is compatible with divergent TIL-like sequence, but the alignment is guided by the same profile and is not independent structural confirmation.

All seven AB/AB-like records have an accepted match in that interval (24.83–32.33 bits). Several also have weak matches. The two Hydra records are isoforms of one gene and have second-region scores only 0.33 and 0.40 bits above the domain gathering threshold. The Porites record is 0.82 bits above it. In Actinia XP_031556696.1, the accepted match is later in the interval, while an earlier weak alignment matches all ten consensus cysteines. Thus, the accepted AB match need not occupy precisely the same position in every member. The Porites weak 902–957 alignment overlaps the accepted 851–904 match and must not be counted as an independent domain.

Interpretation
Retain the reproducible distinction between one and two accepted N-terminal TIL regions at the stated criteria. Do not translate that distinction into proven absence of a second TIL domain in A, or a demonstrated gain/loss event. A different profile, structural evidence or experimentally supported gene models could revise this interpretation. These uncertainties affect the biological meaning of the A/AB annotation criterion; they do not automatically negate sequence clustering or downstream architectural associations.

Files and reproduction
- inputs: unchanged S12 sequences, model, metadata, raw local-search results and assignment table; unchanged S9 figure-mapping CSV.
- results/TIL_region_comparison.csv: each selected match, absolute coordinates, scores, coverage, consensus cysteine correspondence and overlapping intervals.
- results/TIL_by_protein.csv: accepted and weak intervals for all 12 proteins.
- results/Model_position_alignment.fasta: 55 model-position columns. Insertions omitted; dashes include unaligned or deleted positions. This is a display of the archived HMM alignments, not an independently inferred multiple alignment.
- results/TIL_region_comparison.pdf/.svg/.png: relative-coordinate display of the intervening regions. No biological domain boundaries are inferred from this schematic.
- results/method.json: exact selection and mapping rules.

Run with Python 3 standard library:
  python compare_til_regions.py --package .
The optional plot requires matplotlib:
  python plot_til_comparison.py --package .
The comparison verifies that each aligned query segment matches its archived full sequence exactly. No weak hit is promoted to the accepted maps. Cysteine correspondence does not establish disulfide pairing, inhibitory activity or folding. The original S12 local search can be rerun using its archived script and PyHMMER environment.
