## Supplementary material for "From corals to humans: the ancient origins of mucus?": Mucin data: TIL_region_comparison.pdf

### TIL profile evidence in the second assembly region

Accepted and weak matches occupy comparable parts of the VWD/C8 framework.

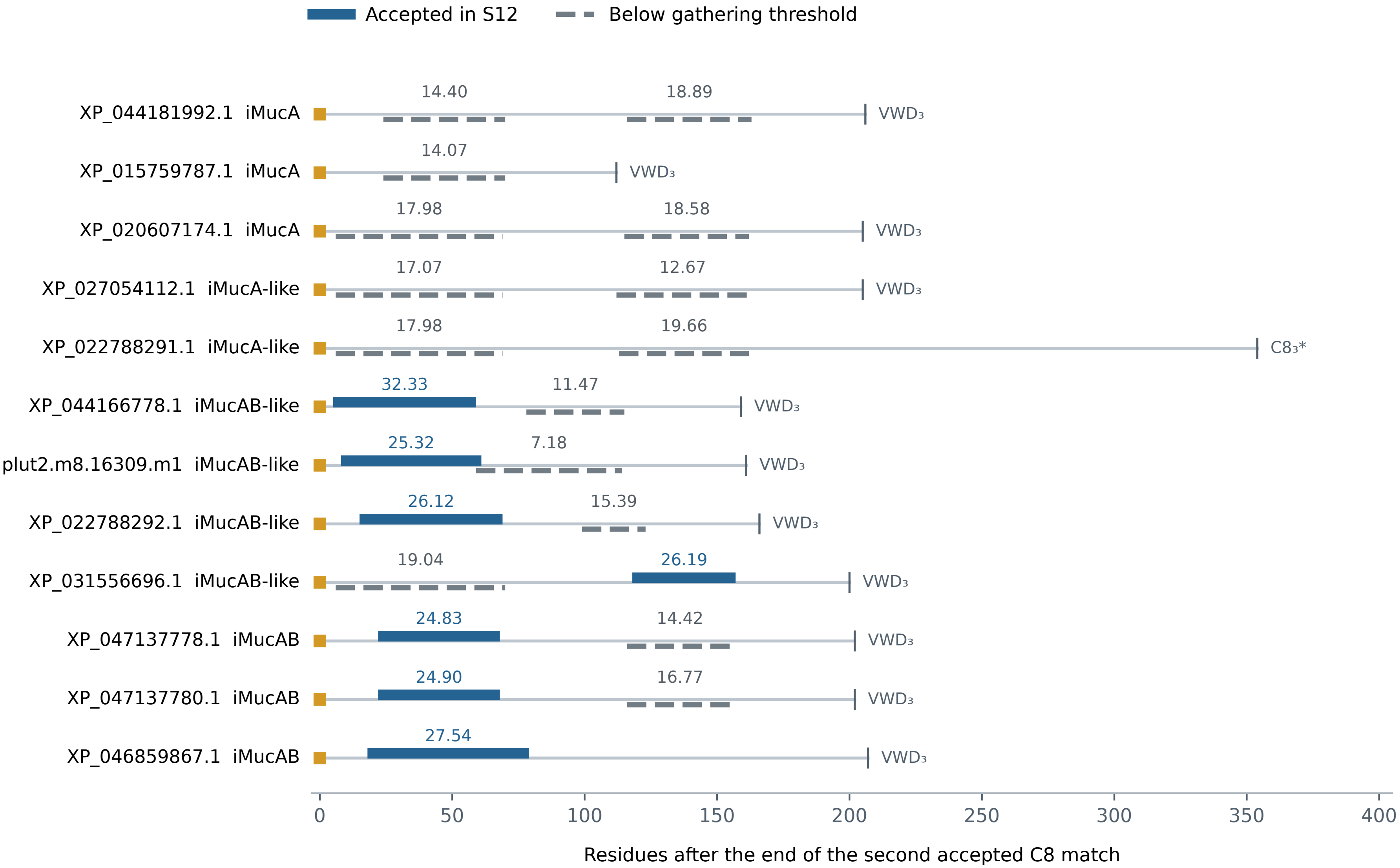



Numbers are archived PF01826.25 domain bit scores; gathering threshold = 24.5 bits. Coordinates are relative, not normalised.

*Third C8 anchors XP_022788291.1 because no third VWD match was accepted. Weak overlapping calls are not independent domains.

These profile matches do not establish domain absence, a folded TIL domain or disulfide bonding. Exact intervals and alignments are in the CSV files.
