## Supplementary material for "From corals to humans: the ancient origins of mucus?": Mucin data: pts_catalogue_check.py

```
#!/usr/bin/env python3
"""Reproduce descriptive ST/PTS composition evidence in the 42 archived proteins.
Python standard library only. Run in an extracted copy; writes results beside inputs.
"""
from pathlib import Path
import argparse,csv,gzip,hashlib,json,io

def read_fasta(path):
 out={};acc=None
 for line in path.read_text().splitlines():
  if line.startswith('>'):acc=line[1:].split()[0];out[acc]=''
  elif line.strip():out[acc]+=line.strip()
 return out

def write_csv(path,rows,fields=None):
 with path.open('w',newline='') as f:
  w=csv.DictWriter(f,fieldnames=fields or list(rows[0]));w.writeheader();w.writerows(rows)

def main(root):
 pars=json.loads((root/'parameters.json').read_text());seqs=read_fasta(root/'inputs/Cnidarian_proteins_42.fasta')
 profiles=json.loads((root/'inputs/accepted_profile_intervals.json').read_text());assign=list(csv.DictReader((root/'inputs/Current_tip_assignments.csv').open()));a={x['identifier']:x for x in assign}
 assert len(seqs)==42 and len(profiles)==536
 rows=[];regions={'ST':[],'PTS':[]};allwins=[];out=root/'results';out.mkdir(exist_ok=True)
 for acc,seq in seqs.items():
  assert hashlib.sha256(seq.encode()).hexdigest()==pars['sequence_hashes'][acc]
  n=len(seq);mask=[0]*n
  for h in profiles:
   if h['Protein identifier']==acc:
    assert 1<=h['start']<=h['end']<=n
    mask[h['start']-1:h['end']]=[1]*(h['end']-h['start']+1)
  pref={k:[0] for k in ['S','T','P','unknown','profile']}
  for i,c in enumerate(seq):
   for k in ['S','T','P']:pref[k].append(pref[k][-1]+int(c==k))
   pref['unknown'].append(pref['unknown'][-1]+int(c not in 'ACDEFGHIKLMNPQRSTVWY'));pref['profile'].append(pref['profile'][-1]+mask[i])
  qualified={'ST':[],'PTS':[]};eligible=0;maxst=-1;maxpts=-1
  for i in range(n-99):
   j=i+100;v={k:pref[k][j]-pref[k][i] for k in pref};ok=v['profile']==0;st=v['S']+v['T'];pts=st+v['P'];passst=ok and st>40;passpts=ok and st>=40 and v['P']>=5
   allwins.append(dict(accession=acc,start=i+1,end=j,P_count=v['P'],T_count=v['T'],S_count=v['S'],unknown_count=v['unknown'],overlap_residues=v['profile'],ST_qualifies=int(passst),PTS_qualifies=int(passpts)))
   if ok:eligible+=1;maxst=max(maxst,st);maxpts=max(maxpts,pts)
   if passst:qualified['ST'].append((i+1,j))
   if passpts:qualified['PTS'].append((i+1,j))
  bykind={}
  for kind,intervals in qualified.items():
   merged=[]
   for start,end in intervals:
    if merged and start<=merged[-1][1]+1:merged[-1][1]=end
    else:merged.append([start,end])
   bykind[kind]=len(merged)
   for ix,(start,end) in enumerate(merged,1):
    q=seq[start-1:end];assert not any(mask[start-1:end]);L=len(q)
    regions[kind].append(dict(accession=acc,criterion=kind,region=ix,start=start,end=end,length_aa=L,P_count=q.count('P'),T_count=q.count('T'),S_count=q.count('S'),PTS_percent=round(100*sum(q.count(c) for c in 'PTS')/L,3),ST_percent=round(100*sum(q.count(c) for c in 'ST')/L,3),qualifying_windows=sum(x>=start and y<=end for x,y in intervals)))
  row=dict(accession=acc,current_type=a.get(acc,{}).get('type','not_in_trees'),species=a.get(acc,{}).get('species',''),completeness=a.get(acc,{}).get('completeness',''),length_aa=n,eligible_windows=eligible,ST_qualifying_windows=len(qualified['ST']),PTS_qualifying_windows=len(qualified['PTS']),ST_merged_spans=bykind['ST'],PTS_merged_spans=bykind['PTS'],max_eligible_ST_percent=maxst if maxst>=0 else '',max_eligible_PTS_percent=maxpts if maxpts>=0 else '',sequence_sha256=pars['sequence_hashes'][acc]);rows.append(row)
 write_csv(out/'PTS_by_protein.csv',rows)
 for k,v in regions.items():write_csv(out/(k+'_supported_spans.csv'),v)
 buf=io.StringIO(newline='');w=csv.DictWriter(buf,fieldnames=list(allwins[0]));w.writeheader();w.writerows(allwins)
 with (out/'All_windows.csv.gz').open('wb') as f:
  with gzip.GzipFile(fileobj=f,mode='wb',filename='',mtime=0) as z:z.write(buf.getvalue().encode())
 summary={'records':len(rows),'windows':len(allwins),'ST_supported_records':sum(x['ST_qualifying_windows']>0 for x in rows),'PTS_supported_records':sum(x['PTS_qualifying_windows']>0 for x in rows),'ST_only':[x['accession'] for x in rows if x['ST_qualifying_windows'] and not x['PTS_qualifying_windows']],'neither_criterion':[x['accession'] for x in rows if not x['ST_qualifying_windows'] and not x['PTS_qualifying_windows']]}
 (out/'Summary.json').write_text(json.dumps(summary,indent=2)+'\n');print(json.dumps(summary,indent=2))
if __name__=='__main__':
 p=argparse.ArgumentParser();p.add_argument('--package',type=Path,default=Path(__file__).resolve().parent);main(p.parse_args().package.resolve())
```
