## Supplementary material for "From corals to humans: the ancient origins of mucus?": Mucin data: README.md

# ST and PTS composition in the archived candidate collection

This post hoc descriptive check extends the S14 composition assessment to all 42 available protein records. It does not change the candidate set, accepted domain intervals, type assignments, alignments or phylogenies. S14 and its three Figure 7 examples are preserved unchanged.

The whole available sequence was scanned in 100-residue windows advanced by one residue. Windows overlapping any accepted Pfam or PROSITE interval were excluded. Two composition criteria were tabulated: more than 40 S/T residues, reflecting the historical S/T criterion; and at least 40 S/T plus at least 5 P residues, matching the S14 descriptive PTS criterion. These are operational composition rules, not a universal definition of a mucin. The S/T-only tally does not reconstruct the original tandem-repeat identification. Unknown residues remain in the denominator and are counted separately.

Of 42 records, 36 have qualifying S/T-rich windows; 32 also meet the PTS criterion. This includes all five A records, four of seven AB records and fourteen of sixteen B records. Four proteins have S/T-rich windows without qualifying PTS windows: XP_044166778.1, XP_020607205.1, XP_022788292.1 and plut2.m8.16309.m1. Six meet neither window criterion: XP_015766713.1, XP_015766742.1, XP_028416080.1, RMX57548.1, XP_046856213.1 and XP_046856218.1. RMX57548.1 and XP_046856213.1 are B-associated architectural exceptions within the current candidate classification; a failed window criterion does not prove biological absence, and available gene models may be incomplete or atypical. Shorter and proline-poor stretches require separate interpretation.

The summary counts protein records, not independent genes. Current labels come from S15; the two Hydra AB isoforms are retained. The original full protein sequences and all 536 accepted profile intervals are included with checksums. No sequence, domain call or assignment was edited to obtain the results. This check neither predicts nor measures glycosylation or protein function.

## Reproduce

With Python 3 and its standard library, run in an extracted copy:

    python pts_catalogue_check.py --package .

Outputs are written to `results`. `PTS_by_protein.csv` is the per-record summary. `ST_supported_spans.csv` and `PTS_supported_spans.csv` merge overlapping/adjacent qualifying windows separately for the two criteria. Merged-span composition is descriptive; the threshold is applied to its component windows, not reapplied to the merged span. `All_windows.csv.gz` contains every 100-residue window, residue counts, profile overlap and qualification flags; decompress to read as CSV. Coordinates are one-based and inclusive.

`Validation.json` records agreement with a separate, simple window-counting implementation and deterministic regeneration hashes. Unlike S14, this whole-record check can also find N-terminal/interdomain stretches; it does not replace the explicitly downstream Figure 7 spans or claim exact biological boundaries.
