## Supplementary material for "From corals to humans: the ancient origins of mucus?": Mucin data: check_cysteine_geometry.py

```
from pathlib import Path
import csv,json
from Bio.PDB import PDBParser
import numpy as np
import argparse
ap=argparse.ArgumentParser();ap.add_argument('--package',type=Path,default=Path('.'));ap.add_argument('--usalign',type=Path);args=ap.parse_args();O=args.package.resolve();parser=PDBParser(QUIET=True)
rows=list(csv.DictReader((O/'results/Structural_comparisons.csv').open()));seen=set();out=[];pairs=[(1,7),(2,6),(3,5),(4,10),(8,9)]
for row in rows:
 path=row['region_pdb']
 if path in seen or row['flank']!='0':continue
 seen.add(path);s=parser.get_structure('q',O/path);cys=[r for r in s[0].get_residues() if r.resname=='CYS' and 'SG' in r]
 if len(cys)!=10:continue
 d={f'Cys{a}_Cys{b}_SG_angstrom':round(float(cys[a-1]['SG']-cys[b-1]['SG']),3) for a,b in pairs}
 out.append({k:row[k] for k in ['predictor','prediction_id','region','source_id','core_start','core_end','profile_status','mean_confidence']}|{'cysteines_in_core':len(cys),'test':'geometric correspondence only; no disulfide bonds experimentally established',**d})
if out:
 with (O/'results/Ten_cysteine_geometries.csv').open('w',newline='') as f:w=csv.DictWriter(f,fieldnames=list(out[0]));w.writeheader();w.writerows(out)
 for r in out:
  if r['profile_status']!='accepted':print(r)
```
