## Supplementary material for "From corals to humans: the ancient origins of mucus?": Mucin data: compare_predictions.py

```
from pathlib import Path
import csv,subprocess,json,hashlib
from Bio.PDB import PDBParser
from Bio.SeqUtils import seq1
import argparse
ap=argparse.ArgumentParser();ap.add_argument('--package',type=Path,default=Path('.'));ap.add_argument('--usalign',type=Path,required=True);args=ap.parse_args();O=args.package.resolve();U=args.usalign.resolve();p=PDBParser(QUIET=True)
raw=list(csv.DictReader((O/'results/Structural_comparisons.csv').open()));rows=[];seen=set()
for r in raw:
 if r['flank']!='0' or r['region_pdb'] in seen:continue
 rows.append(r);seen.add(r['region_pdb'])
folder=O/'results/prediction_comparisons';folder.mkdir(exist_ok=True);out=[]
for q in rows:
 if q['predictor']=='ESMFold' and q['region']=='R2_boundary_followup':
  targets=[r for r in rows if r['predictor']=='ESMFold' and r['region']=='R2_context' and r['source_id']==q['source_id'] and r['core_start']==q['core_start'] and r['core_end']==q['core_end']];kind='ESM fragment-boundary sensitivity'
 elif q['predictor'] in ['AlphaFold_public','OmegaFold'] and q['source_id'].startswith('XP_'):
  targets=[r for r in rows if r['predictor']=='ESMFold' and r['region']!='R2_boundary_followup' and r['source_id']==q['source_id'] and r['core_start']==q['core_start'] and r['core_end']==q['core_end']];kind='Cross-predictor same-sequence core'
 else:continue
 assert len(targets)<=1,(q,targets)
 for r in targets:
  qpath=O/q['region_pdb'];rpath=O/r['region_pdb']
  seq=lambda f:''.join(seq1(a.resname) for a in p.get_structure('x',f)[0].get_residues() if a.id[0]==' ')
  assert seq(qpath)==seq(rpath)
  name=f"{q['predictor']}_{q['prediction_id']}__{r['predictor']}_{r['prediction_id']}__{q['source_id']}_{q['core_start']}_{q['core_end']}"
  rp=folder/(name+'.txt');text=subprocess.check_output([str(U),str(qpath),str(rpath),'-outfmt','2'],text=True);rp.write_text(text);f=[x for x in text.splitlines() if x and not x.startswith('#')][-1].split('\t')
  out.append({'comparison':kind,'source_id':q['source_id'],'core_start':q['core_start'],'core_end':q['core_end'],'query_predictor':q['predictor'],'query_prediction_id':q['prediction_id'],'reference_predictor':r['predictor'],'reference_prediction_id':r['prediction_id'],'query_confidence':q['mean_confidence'],'reference_confidence':r['mean_confidence'],'TM_query':f[2],'TM_reference':f[3],'RMSD':f[4],'aligned_length':f[10],'core_length':f[8],'identical_core_sequence':True,'raw_alignment':str(rp.relative_to(O))})
if out:
 with (O/'results/Prediction_agreement.csv').open('w',newline='') as f:w=csv.DictWriter(f,fieldnames=list(out[0]));w.writeheader();w.writerows(out)
 print('Prediction comparisons:',len(out))
```
