## Supplementary material for "From corals to humans: the ancient origins of mucus?": Mucin data: reproduce_structural_comparisons.py

```
from pathlib import Path
import csv,json,subprocess,hashlib
from Bio.PDB import PDBParser,PDBIO,Select
from Bio.SeqUtils import seq1
import numpy as np
import argparse,shutil,sys
ap=argparse.ArgumentParser(description='Reproduce S18 comparisons from archived structure coordinates, without new prediction or network access.')
ap.add_argument('--package',type=Path,default=Path('.'));ap.add_argument('--output',type=Path,required=True);ap.add_argument('--usalign',type=Path,required=True)
args=ap.parse_args();source=args.package.resolve();O=args.output.resolve();U=args.usalign.resolve()
if O.exists():raise SystemExit('Output directory already exists; choose a new output directory.')
if not U.is_file():raise SystemExit('US-align executable is missing.')
O.mkdir(parents=True)
for folder in ['inputs','models','esm_models','public_models','references']:shutil.copytree(source/folder,O/folder)
(O/'results').mkdir();shutil.copy2(source/'results/Public_model_region_evidence.csv',O/'results/Public_model_region_evidence.csv')
P=PDBParser(QUIET=True)
inputs=json.loads((O/'inputs/Input_mapping.json').read_text())+json.loads((O/'inputs/Boundary_input_mapping.json').read_text());hits=list(csv.DictReader((O/'inputs/TIL_region_comparison.csv').open())) if (O/'inputs/TIL_region_comparison.csv').exists() else list(csv.DictReader((O/'inputs/TIL_region_comparison.csv').open()))
refs=sorted((O/'references').glob('*.pdb'))
(O/'results/structural_alignments').mkdir(exist_ok=True);(O/'analysed_regions').mkdir(exist_ok=True)
class Slice(Select):
 def __init__(self,a,b):self.a=a;self.b=b
 def accept_model(self,m):return m.id==0
 def accept_residue(self,r):return r.id[0]==' ' and self.a<=r.id[1]<=self.b

def analyse(path,model,source,start,end,core_a,core_b,offset,confscale,meta):
 s=P.get_structure('q',str(path));res=[r for r in s[0].get_residues() if r.id[0]==' ' and 'CA' in r]
 rr=[r for r in res if core_a-offset<=r.id[1]<=core_b-offset]
 conf=np.array([r['CA'].bfactor*confscale for r in rr]);assert len(conf)==core_b-core_a+1,(source,core_a,core_b,len(conf))
 assert np.isfinite(conf).all() and conf.min()>=0 and conf.max()<=100
 base={**meta,'predictor':model,'source_id':source,'core_start':core_a,'core_end':core_b,'core_length':len(rr),'mean_confidence':round(float(conf.mean()),3),'min_confidence':round(float(conf.min()),3),'fraction_confidence_ge70':round(float((conf>=70).mean()),4)}
 for flank in [0,20]:
  a=max(start,core_a-flank);b=min(end,core_b+flank)
  name=f'{model}_{meta["prediction_id"]}_{source}_{core_a}_{core_b}_flank{flank}'.replace('/','_')
  target=O/'analysed_regions'/f'{name}.pdb';io=PDBIO();io.set_structure(s);io.save(str(target),Slice(a-offset,b-offset))
  for ref in refs:
   outpath=O/'results/structural_alignments'/f'{name}__{ref.stem}.txt'
   out=outpath.read_text() if outpath.exists() else subprocess.check_output([str(U),str(target),str(ref),'-outfmt','2'],text=True);outpath.write_text(out)
   lines=[x for x in out.splitlines() if x and not x.startswith('#')];f=lines[-1].split('\t')
   if len(f)!=11:raise ValueError(out)
   tm1,tm2,rmsd,id1,id2,ida=map(float,f[2:8]);l1,l2,la=map(int,f[8:11])
   yield {**base,'flank':flank,'window_start':a,'window_end':b,'window_length':l1,'reference':ref.stem,'reference_group':'TIL' if ('TIL' in ref.stem or ref.stem in ['1ATA','1EAI_TIL_chainC']) else 'other cysteine-rich','TM_query':tm1,'TM_reference':tm2,'RMSD':rmsd,'aligned_length':la,'reference_length':l2,'query_coverage':round(la/l1,4),'reference_coverage':round(la/l2,4),'aligned_sequence_identity':ida,'region_pdb':str(target.relative_to(O)),'raw_alignment':str(outpath.relative_to(O))}

allrows=[];valid=[]
for model,folder,zero,scale in [('OmegaFold','models',True,1),('ESMFold','esm_models',False,100)]:
 for row in inputs:
  file=O/folder/(row['prediction_id']+'.pdb')
  if not file.exists():continue
  s=P.get_structure('q',str(file));seq=''.join(seq1(r.resname) for r in s[0].get_residues() if r.id[0]==' ')
  assert seq==row['sequence'],(model,row['source_id'],seq,row['sequence'])
  valid.append({'predictor':model,'source_id':row['source_id'],'prediction_id':row['prediction_id'],'region':row['region'],'exact_sequence':True,'model_sha256':hashlib.sha256(file.read_bytes()).hexdigest()})
  offset=row['start'] if zero else row['start']-1
  selected=[h for h in hits if h['identifier']==row['source_id'] and row['start']<=int(h['start'])<=int(h['end'])<=row['end']]
  if row['region'].startswith('R1'):selected=[h for h in selected if h['region']=='earlier N-terminal region']
  elif row['region'].startswith('R2'):selected=[h for h in selected if h['region']!='earlier N-terminal region']
  else:selected=[{'start':str(row['start']),'end':str(row['end']),'status':'experimental sequence control','domain_bits':'','region':'control'}]
  for h in selected:
   meta={'prediction_id':row['prediction_id'],'type':row['type'],'region':row['region'],'profile_status':h['status'],'domain_bits':h['domain_bits'],'model_context_start':row['start'],'model_context_end':row['end']}
   allrows.extend(analyse(file,model,row['source_id'],row['start'],row['end'],int(h['start']),int(h['end']),offset,scale,meta))
# Exact public-model regional matches; windows are clipped to the contiguous exact sequence span.
for row in csv.DictReader((O/'results/Public_model_region_evidence.csv').open()):
 a=int(row['target_start']);b=int(row['target_end']);ma=int(row['model_start']);offset=a-ma
 path=O/'public_models'/f"{row['model_id']}_pdbUrl.pdb"
 meta={'prediction_id':row['model_id'],'type':'iMucA-like','region':row['region'],'profile_status':row['status'],'domain_bits':next(h['domain_bits'] for h in hits if h['identifier']==row['target'] and int(h['start'])==a),'model_context_start':int(row['exact_target_start']),'model_context_end':int(row['exact_target_end'])}
 allrows.extend(analyse(path,'AlphaFold_public',row['target'],int(row['exact_target_start']),int(row['exact_target_end']),a,b,offset,1,meta))
with (O/'results/Structural_comparisons.csv').open('w',newline='') as f:
 w=csv.DictWriter(f,fieldnames=list(allrows[0]));w.writeheader();w.writerows(allrows)
(O/'results/Model_sequence_validation.json').write_text(json.dumps(valid,indent=2)+'\n')
print('Rows',len(allrows),'validated model/source pairs',len(valid))
# Per-core summary uses matched length normalisation for both reference families; scores remain descriptive.
keys={tuple(r[k] for k in ['predictor','prediction_id','source_id','core_start','core_end']) for r in allrows}
summary=[]
for key in sorted(keys):
 rr=[r for r in allrows if tuple(r[k] for k in ['predictor','prediction_id','source_id','core_start','core_end'])==key and r['flank']==0]
 t=max((r for r in rr if r['reference_group']=='TIL'),key=lambda x:x['TM_query']);n=max((r for r in rr if r['reference_group']!='TIL'),key=lambda x:x['TM_query'])
 summary.append({k:t[k] for k in ['predictor','prediction_id','source_id','type','region','core_start','core_end','profile_status','domain_bits','mean_confidence','fraction_confidence_ge70']}|{'best_TIL_reference':t['reference'],'TIL_TM_query':t['TM_query'],'TIL_TM_reference':t['TM_reference'],'TIL_RMSD':t['RMSD'],'TIL_aligned':t['aligned_length'],'TIL_reference_length':t['reference_length'],'best_other_reference':n['reference'],'other_TM_query':n['TM_query'],'other_TM_reference':n['TM_reference']})
with (O/'results/Core_comparison_summary.csv').open('w',newline='') as f:
 w=csv.DictWriter(f,fieldnames=list(summary[0]));w.writeheader();w.writerows(summary)
print('Core summary saved',len(summary))

# The following steps compare boundary contexts/predictors and describe cysteine geometry.
for script in ['compare_predictions.py','check_cysteine_geometry.py']:
 subprocess.run([sys.executable,str(source/'analysis'/script),'--package',str(O),'--usalign',str(U)],check=True)
print('Offline reproduction complete:',O)
```
