## Supplementary material for "From corals to humans: the ancient origins of mucus?": Mucin data: validate_input_and_reference_mappings.py

```
"""Independently verify archived sequence slices and experimental/public coordinates."""
from pathlib import Path
import argparse,csv,json,hashlib
from Bio import SeqIO
from Bio.PDB import PDBParser,MMCIFParser
from Bio.SeqUtils import seq1
import numpy as np
ap=argparse.ArgumentParser();ap.add_argument('--package',type=Path,default=Path('.'));args=ap.parse_args();O=args.package.resolve()
P=PDBParser(QUIET=True);M=MMCIFParser(QUIET=True)
seq=lambda rs:''.join(seq1(r.resname) for r in rs)
sources={r['accession']:r['sequence'] for r in json.loads((O/'inputs/input_sequences.json').read_text())}
mapping=json.loads((O/'inputs/Input_mapping.json').read_text())+json.loads((O/'inputs/Boundary_input_mapping.json').read_text())
checked=[]
for r in mapping:
    if r['source_id'] not in sources:continue # experimental controls below
    expected=sources[r['source_id']][r['start']-1:r['end']]
    assert expected==r['sequence']
    assert hashlib.sha256(expected.encode()).hexdigest()==r['sequence_sha256']
    checked.append([r['source_id'],r['prediction_id'],r['start'],r['end']])
public=[]
for f in list((O/'public_refseq').glob('*.fasta'))+list((O/'public_sources').glob('*.fasta')):
    for rec in SeqIO.parse(f,'fasta'):
        key=next((k for k in sources if k in rec.id or k in rec.description or k in f.name),None)
        assert key is not None,(f,rec.id)
        assert str(rec.seq)==sources[key],(f,key)
        public.append({'source_id':key,'fasta':str(f.relative_to(O)),'exact_full_sequence':True})
refs=[]
for r in csv.DictReader((O/'references/Reference_registry.csv').open()):
    s=M.get_structure(r['PDB'],O/'experimental_sources'/f"{r['PDB']}.cif")[0]
    a,b=int(r['first']),int(r['last']);rs=[q for q in s[r['chains']] if q.id[0]==' ' and a<=q.id[1]<=b and 'CA' in q]
    t=P.get_structure(r['reference'],O/'references'/f"{r['reference']}.pdb")[0]
    ts=[q for q in t.get_residues() if q.id[0]==' ' and 'CA' in q]
    assert len(rs)==int(r['observed_residues'])==b-a+1
    assert seq(rs)==seq(ts)==r['sequence']
    assert np.allclose([q['CA'].coord for q in rs],[q['CA'].coord for q in ts],atol=.00051,rtol=0)
    refs.append({'reference':r['reference'],'complete_observed_span':True,'sequence_and_coordinates_match_deposit':True})
af=[]
for r in csv.DictReader((O/'results/Public_model_region_evidence.csv').open()):
    s=P.get_structure(r['model_id'],O/'public_models'/f"{r['model_id']}_pdbUrl.pdb")[0]
    rs=[q for q in s.get_residues() if q.id[0]==' ' and 'CA' in q]
    ma,mb=int(r['exact_model_start']),int(r['exact_model_end']);ta,tb=int(r['exact_target_start']),int(r['exact_target_end'])
    exact=[q for q in rs if ma<=q.id[1]<=mb]
    assert seq(exact)==sources[r['target']][ta-1:tb]
    assert ma<=int(r['comparison_model_start'])<=int(r['comparison_model_end'])<=mb
    assert (O/r['comparison_pdb']).is_file()
    window=P.get_structure('window',O/r['comparison_pdb'])[0]
    wr=[q for q in window.get_residues() if q.id[0]==' ' and 'CA' in q]
    lo,hi=int(r['comparison_model_start']),int(r['comparison_model_end'])
    assert seq(wr)==seq([q for q in rs if lo<=q.id[1]<=hi])
    af.append({'target':r['target'],'model':r['model_id'],'target_core':[int(r['target_start']),int(r['target_end'])],'entire_comparison_window_exact':True,'full_protein_identity_claimed':False})
out={'input_slices_checked':len(checked),'source_prediction_mappings':checked,'public_source_files_checked':public,'experimental_references':refs,'public_AlphaFold_regional_mappings':af}
(O/'results/Input_reference_validation.json').write_text(json.dumps(out,indent=2)+'\n')
print('Verified',len(checked),'input slices;',len(refs),'experimental references;',len(af),'exact public-model windows')
```
