## Supplementary material for "From corals to humans: the ancient origins of mucus?": Mucin data: Figure_S18_Caption.txt

Structural evidence for weak TIL-like regions. (A) Comparison of the nine weak iMucA cores and seven accepted iMucAB second-region cores from the longer ESMFold contexts. The plot displays the reference-normalised TM-score for the TIL reference selected by the highest query-normalised score; profile bit scores and core confidence are shown alongside. The Hydra isoform rows share identical predicted input sequences and are not independent observations. These scores are descriptive and are not converted into a binary domain assignment. (B) Cα superposition of the exact-segment public AlphaFold model for Pocillopora XP_027054112.1 residues 802–865 and experimental MUC2 TIL2 from 7POV. US-align aligned 54 of 64 query residues, with query-normalised TM-score 0.507, RMSD 2.89 Å and mean public-model core confidence 74.7/100. The drawing uses deposited and predicted coordinates, not generated imagery. Similarity supports a TIL-like interpretation but does not establish experimental fold, copy number or disulfide connectivity.
