## Supplementary material for "From corals to humans: the ancient origins of mucus?": Mucin data: Figure_S18_Structural_Assessment.pdf

### TIL structure and profile recognition

Weak iMucA regions retain predicted TIL-like similarity

#### A Post-second-C8 TIL regions

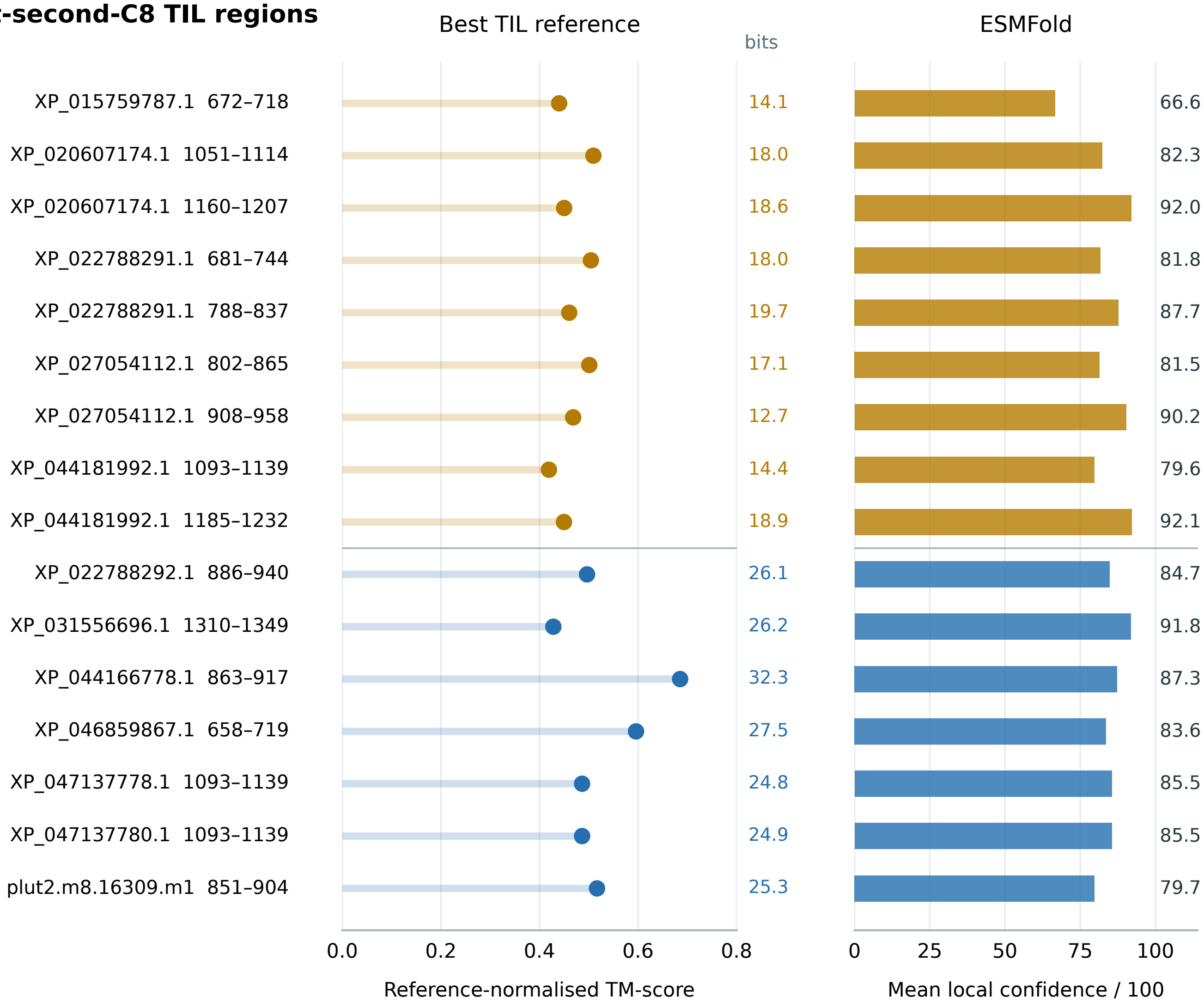



TIL reference selected by the highest query-normalised score among four experimental TIL references.
The displayed score is normalised to that reference. Profile scores are in bits; gathering threshold = 24.5.
Rows are protein records; the two Hydra isoforms have identical modelled segments.

#### B A weak core in an exact-segment public model

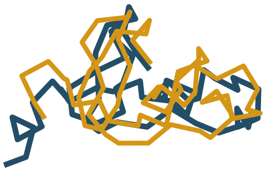



**Pocillopora damicornis**
**XP_027054112.1: 802–865**

AlphaFold model A0A3M6T841: residues 31–94
Experimental comparator: 7POV, TIL2 656–719
Mean predicted confidence: 74.7/100
TM-score: 0.507 · aligned residues: 54/64
$C\alpha$ RMSD over the alignment: 2.89 Å

Predictions provide structural corroboration, not experimental domain validation.
Moderate fold similarity, fragment boundaries and sequence completeness limit biological copy-number inference.
