## Supplementary material for "From corals to humans: the ancient origins of mucus?": Mucin data: Overlay_alignment.txt

 ********************************************************************
 * US-align (Version 20261019)                                      *
 * Universal Structure Alignment of Proteins and Nucleic Acids      *
 * Reference: C Zhang, L Freddolino, Y Zhang. (2026) Nat Protoc     *
 *            C Zhang, M Shine, AM Pyle, Y Zhang. (2022) Nat Methods*
 *            C Zhang, AM Pyle (2022) iScience.                     *
 * Please email comments and suggestions to zhanglab@zhanggroup.org *
 ********************************************************************

Name of Structure_1: output/structural_check/S18_TIL_Structural_Assessment/analysed_regions/AlphaFold_public_AF-A0A3M6T841-F1_XP_027054112.1_802_865_flank0.pdb:A (to be superimposed onto Structure_2)
Name of Structure_2: output/structural_check/S18_TIL_Structural_Assessment/references/7POV_TIL2_656_719.pdb:A
Length of Structure_1: 64 residues
Length of Structure_2: 64 residues

Aligned length= 54, RMSD=   2.89, Seq_ID=n_identical/n_aligned= 0.222
TM-score= 0.50697 (normalized by length of Structure_1: L=64, d0=2.74)
TM-score= 0.50697 (normalized by length of Structure_2: L=64, d0=2.74)
(You should use TM-score normalized by length of the reference structure)

(":" denotes residue pairs of d < 5.0 Angstrom, "." denotes other aligned residues)
-----CGADMKLEQCHRHNNGSLAC-PQTCEDLNPDQDGDCRRR-G-CVEACYCKNEDQVLR-SNKCVLKEE-C
     :::::::::.       .:: :::::::::..:::  :. : :::::::.:: :::: ::::::::: :
KDVGSCPNSQVFLYN-------LTTCQQTCRSLSEADSHC--LEGFAPVDGCGCPDH-TFLDEKGRCVPLAKCS

#Total CPU time is  0.01 seconds
