## Supplementary material for "From corals to humans: the ancient origins of mucus?": Mucin data: prepare_inputs.py

```
from pathlib import Path
import json,csv,hashlib,shutil,datetime
W=Path('working/structural_check');O=Path('output/structural_check/S18_TIL_Structural_Assessment');(O/'inputs').mkdir(parents=True,exist_ok=True);(O/'results').mkdir(exist_ok=True);(O/'models').mkdir(exist_ok=True)
seqs={x['accession']:x['sequence'] for x in json.loads((W/'S16/inputs/input_sequences.json').read_text())};rows=list(csv.DictReader((W/'S16/results/TIL_region_comparison.csv').open()));bounds=list(csv.DictReader((W/'S16/results/TIL_by_protein.csv').open()));entries=[]
for r in bounds:
 id=r['identifier'];s=seqs[id];assert hashlib.sha256(s.encode()).hexdigest()==r['sequence_sha256']
 first=next(h for h in rows if h['identifier']==id and h['region']=='earlier N-terminal region')
 for kind,a,b in [('R1_accepted_control',int(first['start'])-20,int(first['end'])+20),('R2_context',int(r['second_C8_end'])+1-20,int(r['downstream_boundary_start'])-1+20)]:
  a=max(1,a);b=min(len(s),b);entries.append({'source_id':id,'type':r['current_type'],'region':kind,'start':a,'end':b,'sequence':s[a-1:b]})
# Positive reference and distinct cysteine-rich fold controls, from deposited sequences.
for pdb,kind in [('1ATA','TIL_experimental_control'),('5PTI','Kunitz_negative_control'),('1EGF','EGF_negative_control')]:
 d=json.loads((W/'public_structures'/f'{pdb}_entity1.json').read_text());s=d['entity_poly']['pdbx_seq_one_letter_code_can'];assert s.isalpha();entries.append({'source_id':pdb,'type':'reference','region':kind,'start':1,'end':len(s),'sequence':s})
# Deduplicate only identical complete prediction inputs; all source mappings are retained.
unique={}
for e in entries:
 s=e['sequence'];h=hashlib.sha256(s.encode()).hexdigest()
 if h not in unique:unique[h]={'prediction_id':f'S18_{len(unique)+1:02d}','sequence':s,'sha256':h,'length':len(s)}
 e['prediction_id']=unique[h]['prediction_id'];e['sequence_sha256']=h
(O/'inputs/Input_mapping.json').write_text(json.dumps(entries,indent=2)+'\n');(O/'inputs/Unique_predictions.json').write_text(json.dumps(list(unique.values()),indent=2)+'\n')
with (O/'inputs/Prediction_inputs.fasta').open('w') as f:
 for x in unique.values():f.write('>'+x['prediction_id']+'\n'+x['sequence']+'\n')
for name in ['input_sequences.json','S9_Figure_mapping.csv']:shutil.copy2(W/'S16/inputs'/name,O/'inputs'/name)
for name in ['TIL_region_comparison.csv','TIL_by_protein.csv']:shutil.copy2(W/'S16/results'/name,O/'inputs'/name)
plan={
 'question':'Do subthreshold TIL-like regions support a TIL-like fold when assessed using structural predictions and experimental TIL reference structures?',
 'prepared_before_local_predictions':True,
 'inputs':'All five iMucA/A-like and seven iMucAB/AB-like archived full sequences. R1: accepted early TIL match +/-20 residues. R2: complete interval after second C8 and before third VWD (third C8 when VWD absent), with 20 flanking residues on each side. Exact duplicated input sequences predicted once, all mappings retained.',
 'local_predictor':'OmegaFold model 2; official repository pinned to 313c873ad190b64506a497c926649e15fcd88fcd. CPU float32, ten cycles, 15 pseudo-MSA sequences, mask rate 0.12, deterministic length-based masking, subbatch 64. Model 2 official weights; checksum recorded after download.',
 'comparators':'Experimental Ascaris TIL structure 1ATA, and structurally characterised human mucin/VWF TIL regions where exact coordinate mapping and residue completeness can be established. Distinct cysteine-rich fold controls: Kunitz 5PTI and EGF 1EGF.',
 'structural_metrics':'US-align structural alignments, TM-scores normalised separately to both sequences, aligned length, RMSD, sequence identity, reference coverage, and predictor per-residue confidence. Full region comparisons and reported-hit windows +/-20 residues; overlapping windows are not independent domains. Report all candidates, controls and failures; no outcome-based selection.',
 'additional_evidence':'Retrieve existing public AlphaFold models where an exact target-region match can be established. Record model/target sequence differences and coordinates; do not substitute a near match as the original protein. Public matches can corroborate regional folds but not whole-record identity.',
 'interpretation':'Prediction confidence and fold similarity are descriptive corroboration, not proof of biological folding, disulfide bonding, function or ancestral domain loss. Low-confidence/negative predictions cannot establish absence. A structural result may require changing the architectural interpretation while retaining supported sequence groups.',
 'boundary_sensitivity':'If a weak candidate gives a clear TIL-like result in its longer R2 context, predict the corresponding reported interval +/-20 residues separately and compare fold consistency. These follow-up predictions will be labelled subsequent checks, not initial runs.',
 'remote_submission':'ESM Atlas trial was blocked by automatic approval review before a prediction response. No further remote sequence submission is used; all new predictions are local.'}
(O/'Analysis_plan.json').write_text(json.dumps(plan,indent=2)+'\n');shutil.copy2(__file__,O/'prepare_inputs.py')
print('Source rows',len(entries),'unique inputs',len(unique));print([(x['prediction_id'],x['length']) for x in unique.values()])
```
