## Supplementary material for "From corals to humans: the ancient origins of mucus?": Mucin data: README.md

# S18 — Structural assessment of weak TIL-like regions

Research data supporting “Recurring domain architectures and sequence clustering differentiate candidate cnidarian mucin types”, Josephine Oakley, J Grant Burgess and John Bythell. This supplement adds structural predictions and comparisons to the accepted and weak TIL-profile evidence in S12/S16. No original sequence, tree, support value or accepted domain interval was altered.

## Main interpretation

The weak post-second-C8 regions in the five iMucA records are compatible with TIL-like folds. This undermines interpreting one versus two *accepted profile regions* as proof that iMucA and iMucAB contain different biological numbers of folded TIL domains. It does not erase the strongly supported iMucA sequence group, the recurring accepted-profile patterns or the broader iMucB architectural comparison. iMucAB remains an operational profile category within the related A/AB assemblage; these trees do not establish it as an exclusive evolutionary family.

For all nine weak iMucA cores in their longer ESMFold contexts, the best TIL-reference query-normalised TM-score is 0.497–0.527, compared with 0.287–0.305 for the best of four alternative cysteine-rich references. Accepted early TIL controls give stronger scores (0.721–0.775 across A/AB). Similarity is moderate, not a binary fold assignment. The reference-normalised scores overlap between weak A (0.419–0.509) and accepted AB second-region calls (0.428–0.685). The corresponding query-normalised ranges are 0.497–0.527 and 0.530–0.702 and are not described as overlapping.

All nine weak A cores retain similar shapes when predicted with shorter fragment boundaries: same-core TM-scores 0.857–0.987. Confidence is context-sensitive. Acropora digitifera XP_015759787.1 residues 672–718 have mean ESMFold confidence 66.6/100 in the longer context and 73.2 in the shorter fragment. Shorter-fragment confidence also falls just below 70 for Pocillopora XP_027054112.1 residues 802–865 (69.2) and Stylophora XP_022788291.1 residues 788–837 (69.8). A low-confidence result is not evidence of absence.

Exact-segment public AlphaFold models corroborate the two weak Pocillopora regions: their same-core agreement with the longer ESMFold models is 0.917 and 0.977. These public models are not identical to the archived full proteins. Every exact regional match, including the short shared Stylophora/Pocillopora segment, is explicitly mapped; foreign flanking residues are excluded from comparison windows. Targeted OmegaFold outputs provide an additional comparison, with their complete results in the tables rather than being used to select or omit candidates.

Predictions do not establish experimental folding, exact domain counts, disulfide bonds, glycosylation, function or evolutionary gains/losses. Small cysteine-rich domains and divergent boundaries limit structural comparisons. Related predictors may share training information; method agreement is descriptive corroboration, not independent biological replication. No significance test or universal TM-score threshold is applied.

For the targeted Pocillopora check, OmegaFold core confidence was 85.9/100 at residues 420–474, 73.6/100 at residues 802–865, 82.3/100 at residues 908–958. The corresponding same-core agreement with the longer ESMFold contexts was 0.937, 0.867, 0.970. These six completed local models (three cnidarian inputs and three technical controls) are all retained; method agreement does not experimentally validate a domain.

## Inputs and completed scope

* `inputs/Input_mapping.json` maps two contexts for each of twelve archived A/AB records: an accepted early TIL match with 20 flanking residues, and the interval after the second accepted C8 and before the third VWD, with 20 flanking residues. A third C8 anchors the latter where no third VWD was accepted.
* `inputs/Unique_predictions.json` and `Prediction_inputs.fasta` contain 22 unique cnidarian contexts plus three experimental-sequence controls. The two Hydra isoforms share both input contexts; each was predicted once and both mappings are retained. Duplicates are not independent observations.
* `inputs/Boundary_input_mapping.json` contains all nine weak iMucA hit intervals with 20 flanking residues. These are subsequent sensitivity checks, not a preregistered validation set. Nearby/overlapping windows do not establish separate domains.
* ESMFold v1 produced all 34 unique models (22 contexts, three controls, nine boundary checks). The public endpoint received only sequences freshly retrieved from public NCBI, ReefGenomics or RCSB records after exact comparison with archived inputs. The source responses, hashes, request times and failures/retries are archived. Two initial 504 responses were retried successfully; their error records are retained.
* Local OmegaFold model 2 supplied three experimental-sequence controls and targeted Pocillopora comparisons. `results/Completed_scope.json` lists the exact completed outputs, and per-run JSON records identify their parameters. Interrupted attempts contributed no coordinates. The full A/AB panel uses ESMFold; do not describe all twelve proteins as independently predicted with OmegaFold.
* Two existing AlphaFold DB v6 models provide four exact regional mappings. Their original coordinates, pLDDT, PAE and response metadata are included. No full-protein identity is inferred from a regional match.

## Methods and numerical conventions

The ESMFold service was `https://api.esmatlas.com/foldSequence/v1/pdb/`. Model PDB B-factors supplied confidence on a 0–1 scale, converted to 0–100 for analysis. Two-decimal PDB storage limits precision. The server's fixed PDB header date is not the prediction request date; use archived request timestamps. These are unrelaxed models.

OmegaFold used the official repository commit `313c873ad190b64506a497c926649e15fcd88fcd`, model 2 weights SHA-256 `3752a7131dc03015532139a6f5c8539fd5d9459882e6cbb108d697d54a2b9569`, CPU float32, ten cycles, fifteen pseudo-MSA inputs, mask rate 0.12 and the official deterministic length-based masking seed. Pseudo-MSA here means single-sequence masking, not an evolutionary homolog alignment. Per-run method files record subbatch size and memory-efficient loading where used. The original OmegaFold PDB residue identifiers are zero-based: input residue 1 is PDB residue 0. Reported source coordinates are always one-based and inclusive. Weights and environments are identified but not redistributed.

US-align version 20261019, commit `23f14ffcf8647f2dc1c0e01043db3a7f3a661c28`, compared each reported core and its context-clipped ±20-residue window with all eight experimental reference regions. `Structural_comparisons.csv` reports TM-scores normalised separately by query and reference length, RMSD, aligned length, coverage and sequence identity. Each model's sequence is verified before use. `Core_comparison_summary.csv` chooses the best TIL and non-TIL reference separately by query-normalised TM-score; both normalisations are retained. The references differ in length, so neither normalisation alone removes every length effect.

Four TIL references are Ascaris 1ATA chain A (62 residues; first NMR conformer), 1EAI chain C (61 residues; inhibitor rather than elastase), and human MUC2 TIL1 (295–351) and TIL2 (656–719) from 7POV. Four alternative cysteine-rich references are Kunitz 5PTI, EGF 1EGF, MUC2 E1 (7POV 352–387) and MUC2 E-prime (7A5O 822–857). MUC2 boundaries were mapped against UniProt Q02817. `references/Reference_registry.csv` and original mmCIF files document chains, coordinates and complete observed sequences. Partially observed MUC2 TIL-prime was excluded as a complete-domain reference. This small reference panel cannot establish general classifier specificity.

`Prediction_agreement.csv` compares identical core sequences across context boundaries and predictors. These scores measure model agreement, not agreement with an experimentally determined cnidarian structure. `Ten_cysteine_geometries.csv` measures SG–SG distances for cores containing exactly ten cysteines, pairing cysteines in sequence order as 1–7, 2–6, 3–5, 4–10 and 8–9. It is a geometric diagnostic, not a disulfide assignment. Some unrelaxed ESMFold distances are physically implausible; compatible distances in other models still do not validate biological bonds.

## Files and reproducibility

`esm_models/` holds raw service PDBs and request metadata/errors. `models/` holds completed local OmegaFold PDBs. `public_models/` holds exact-source public AlphaFold files; `source_metadata/` records their identities. `public_refseq/` and `public_sources/` hold retrieved public sequences and provenance used for remote predictions. `inputs/` preserves the study sequences, accepted/weak profile evidence and every input mapping. `references/` holds extracted experimental regions and `experimental_sources/` their deposited sources. `analysed_regions/` contains the exact cores and clipped windows used in final comparisons. `results/structural_alignments/` and `results/prediction_comparisons/` preserve raw US-align outputs. `figures/` includes Figure S18 as PDF, SVG and PNG. `source_records/` preserves scripts and execution logs used during preparation. `FILE_MANIFEST.csv` hashes all other files in this supplement.

The portable offline comparison workflow requires Python, Biopython 1.88, NumPy 1.26.4 and a separately compiled US-align executable. From the extracted S18 directory:

```bash
python -m pip install -r analysis/requirements.txt
python analysis/reproduce_structural_comparisons.py --package . --output ../s18_rerun --usalign /absolute/path/to/USalign
```

Choose a new output directory; the script refuses to overwrite an existing one. It reproduces comparisons from archived coordinates without network access or new predictions. The resulting scientific tables were compared against the archived tables; see `results/Offline_reproduction_validation.json`. Raw alignment headers contain absolute execution paths and will differ after relocation, while numerical results remain comparable.

Prediction-generation scripts in `source_records/` preserve the actual research workflow and its working-path assumptions; they are not the portable offline entry point. Re-running remote predictions depends on endpoint availability and may not be bit-identical. Local reruns require the pinned OmegaFold repository, model weights and dependencies. `Analysis_plan.json` distinguishes original intentions, subsequent scope changes, boundary checks, interruptions and completed work. No incomplete attempt is counted as a result.

## Figure S18 caption

**Structural evidence for weak TIL-like regions.** (A) Comparison of the nine weak iMucA cores and seven accepted iMucAB second-region cores from the longer ESMFold contexts. The plot displays the reference-normalised TM-score for the TIL reference selected by the highest query-normalised score; profile bit scores and core confidence are shown alongside. The Hydra isoform rows share identical predicted input sequences and are not independent observations. These scores are descriptive and are not converted into a binary domain assignment. (B) Cα superposition of the exact-segment public AlphaFold model for Pocillopora XP_027054112.1 residues 802–865 and experimental MUC2 TIL2 from 7POV. US-align aligned 54 of 64 query residues, with query-normalised TM-score 0.507, RMSD 2.89 Å and mean public-model core confidence 74.7/100. The drawing uses deposited and predicted coordinates, not generated imagery. Similarity supports a TIL-like interpretation but does not establish experimental fold, copy number or disulfide connectivity.

## Sources and rights

Cite the original sequence/genome studies, the protein-structure deposits and the methods below. Public structures and third-party sequence records retain their original terms. AlphaFold Data Copyright (2022) DeepMind Technologies Limited. AlphaFold DB models are credited to Google DeepMind and EMBL-EBI under CC BY 4.0 (https://creativecommons.org/licenses/by/4.0/). Original model coordinates are retained; extracted regions and aligned visualisations are derived comparisons. Source and attribution guidance: https://alphafold.ebi.ac.uk/download. RCSB/wwPDB experimental coordinates and UniProt records are identified by accession. No ownership of source models, prediction software or model weights is asserted. Author-created analysis scripts follow the parent package's MIT terms; author-created documentation and figures follow its stated CC BY 4.0 terms. This does not override third-party rights.

* Lin et al. (2023), ESMFold: https://doi.org/10.1126/science.ade2574
* Wu et al. (2022), OmegaFold **preprint**: https://doi.org/10.1101/2022.07.21.500999
* Zhang et al. (2022), US-align: https://doi.org/10.1038/s41592-022-01585-1
* Jumper et al. (2021), AlphaFold method: https://doi.org/10.1038/s41586-021-03819-2
* Fleming et al. (2025), current AlphaFold DB resource: https://doi.org/10.1016/j.jmb.2025.168967
* Varadi et al. (2024), AlphaFold DB: https://doi.org/10.1093/nar/gkad1011
* Javitt et al. (2020), MUC2 structural work: https://doi.org/10.1016/j.cell.2020.09.021
