## Supplementary material for "From corals to humans: the ancient origins of mucus?": Mucin data: build_reproducer.py

```
from pathlib import Path
O=Path('output/structural_check/S18_TIL_Structural_Assessment');W=Path('working/structural_check');A=O/'analysis';A.mkdir(exist_ok=True)
s=(W/'analyse_structures.py').read_text()
old="R=Path.cwd();W=R/'working/structural_check';O=R/'output/structural_check/S18_TIL_Structural_Assessment'\nP=PDBParser(QUIET=True);U=W/'USalign/USalign'"
new='''import argparse,shutil,sys
ap=argparse.ArgumentParser(description='Reproduce S18 comparisons from archived structure coordinates, without new prediction or network access.')
ap.add_argument('--package',type=Path,default=Path('.'));ap.add_argument('--output',type=Path,required=True);ap.add_argument('--usalign',type=Path,required=True)
args=ap.parse_args();source=args.package.resolve();O=args.output.resolve();U=args.usalign.resolve()
if O.exists():raise SystemExit('Output directory already exists; choose a new output directory.')
if not U.is_file():raise SystemExit('US-align executable is missing.')
O.mkdir(parents=True)
for folder in ['inputs','models','esm_models','public_models','references']:shutil.copytree(source/folder,O/folder)
(O/'results').mkdir();shutil.copy2(source/'results/Public_model_region_evidence.csv',O/'results/Public_model_region_evidence.csv')
P=PDBParser(QUIET=True)'''
assert old in s;s=s.replace(old,new).replace("W/'S16/results/TIL_region_comparison.csv'","O/'inputs/TIL_region_comparison.csv'").replace("W/'public_structures'","O/'public_models'")
s+='''\n# The following steps compare boundary contexts/predictors and describe cysteine geometry.
for script in ['compare_predictions.py','check_cysteine_geometry.py']:
 subprocess.run([sys.executable,str(source/'analysis'/script),'--package',str(O),'--usalign',str(U)],check=True)
print('Offline reproduction complete:',O)
'''
(A/'reproduce_structural_comparisons.py').write_text(s)
s=(W/'compare_predictions.py').read_text();old="O=Path('output/structural_check/S18_TIL_Structural_Assessment');U=Path('working/structural_check/USalign/USalign').resolve();p=PDBParser(QUIET=True)";new="import argparse\nap=argparse.ArgumentParser();ap.add_argument('--package',type=Path,default=Path('.'));ap.add_argument('--usalign',type=Path,required=True);args=ap.parse_args();O=args.package.resolve();U=args.usalign.resolve();p=PDBParser(QUIET=True)";assert old in s;s=s.replace(old,new).replace("print(json.dumps(out,indent=2))","print('Prediction comparisons:',len(out))");(A/'compare_predictions.py').write_text(s)
s=(W/'check_cysteine_geometry.py').read_text();old="O=Path('output/structural_check/S18_TIL_Structural_Assessment');parser=PDBParser(QUIET=True)";new="import argparse\nap=argparse.ArgumentParser();ap.add_argument('--package',type=Path,default=Path('.'));ap.add_argument('--usalign',type=Path);args=ap.parse_args();O=args.package.resolve();parser=PDBParser(QUIET=True)";assert old in s;s=s.replace(old,new);(A/'check_cysteine_geometry.py').write_text(s)
(A/'requirements.txt').write_text('biopython==1.88\nnumpy==1.26.4\n')
print('Portable offline comparison scripts prepared')
```
