## Supplementary material for "From corals to humans: the ancient origins of mucus?": Mucin data: finalize_s18.py

```
from pathlib import Path
import csv,json,hashlib,shutil,subprocess
from zipfile import ZipFile,ZIP_DEFLATED
R=Path.cwd();W=R/'working/structural_check';O=R/'output/structural_check/S18_TIL_Structural_Assessment'
sha=lambda p:hashlib.sha256(p.read_bytes()).hexdigest()
expected=['S18_07','S18_23','S18_24','S18_25','S18_B06','S18_B07']
assert sorted(p.stem for p in (O/'models').glob('*.pdb'))==expected
assert len(list((O/'esm_models').glob('*.pdb')))==34
assert len(list((O/'references').glob('*.pdb')))==8
runs=[json.loads((O/'results'/f'{i}_run.json').read_text()) for i in expected]
for r in runs:
 assert r['pdb_sha256']==sha(O/'models'/f"{r['id']}.pdb")
plan=json.loads((O/'Analysis_plan.json').read_text())
plan['execution_note']='The broad local batch was stopped after its three experimental controls. A targeted batch completed S18_B07, then exited with code 137 during S18_07 while document rendering also ran. A separate subbatch-32 attempt at S18_07 also exited with code 137. Neither interrupted attempt produced a model. S18_07 was completed using memory-mapped weight loading, assign=True and subbatch size 8; S18_B06 used the per-run setting recorded in its method JSON. Model tensors, CPU float32, ten cycles and all other prediction settings were retained. Only the six completed coordinate outputs listed in Completed_scope.json contribute to results.'
(O/'Analysis_plan.json').write_text(json.dumps(plan,indent=2)+'\n')
rows=list(csv.DictReader((O/'results/Core_comparison_summary.csv').open()))
assert len(rows)==56,len(rows)
comparisons=list(csv.DictReader((O/'results/Structural_comparisons.csv').open()));assert len(comparisons)==896
agree=list(csv.DictReader((O/'results/Prediction_agreement.csv').open()));assert len(agree)==16
models=json.loads((O/'results/Model_sequence_validation.json').read_text());assert len(models)==42 and all(x['exact_sequence'] for x in models)
scope={'unique_ESMFold_models':34,'ESMFold_initial_cnidarian_contexts':22,'ESMFold_experimental_controls':3,'ESMFold_subsequent_boundary_checks':9,'cnidarian_full_records':12,'A_records':5,'AB_records':7,'duplicate_Hydra_inputs':'Two isoforms share both contexts; predicted once per context and retained as two mappings.','unique_OmegaFold_models':6,'OmegaFold_runs':[{k:v for k,v in r.items() if k!='confidence_per_residue'} for r in runs],'public_AlphaFold_models':2,'public_exact_regional_mappings':4,'experimental_reference_regions':8,'core_rows':len(rows),'core_and_window_reference_comparisons':len(comparisons),'same_sequence_prediction_comparisons':len(agree),'validated_predicted_model_source_pairs':len(models),'experimental_validation_of_cnidarian_folds':False}
(O/'results/Completed_scope.json').write_text(json.dumps(scope,indent=2)+'\n')
summary={'OmegaFold_core_results':[r for r in rows if r['predictor']=='OmegaFold'],'OmegaFold_ESMFold_agreement':[r for r in agree if r['query_predictor']=='OmegaFold'],'experimental_sequence_control_results':[r for r in rows if r['source_id'] in ['1ATA','5PTI','1EGF']],'interpretation':'Scores are descriptive. Predictions and experimental-sequence controls do not experimentally validate cnidarian folds, domain count, function or domain loss.'}
(O/'results/Targeted_OmegaFold_and_control_summary.json').write_text(json.dumps(summary,indent=2)+'\n')
u=W/'USalign/USalign'
(O/'results/USalign_method.json').write_text(json.dumps({'software':'US-align','version':'20261019','repository':'https://github.com/pylelab/USalign','commit':'23f14ffcf8647f2dc1c0e01043db3a7f3a661c28','executable_sha256':sha(u),'command':['USalign','query.pdb','reference.pdb','-outfmt','2'],'licence':'See the source repository licence; executable is not redistributed.','normalisation':'Both query and reference TM-score normalisations are retained.'},indent=2)+'\n')
# Include the final targeted results without changing the earlier all-record ESMFold findings.
bycore={r['core_start']:r for r in rows if r['predictor']=='OmegaFold' and r['source_id']=='XP_027054112.1'}
byagreement={r['core_start']:r for r in agree if r['query_predictor']=='OmegaFold'}
paragraph='For the targeted Pocillopora check, OmegaFold core confidence was '+', '.join(f"{float(bycore[k]['mean_confidence']):.1f}/100 at residues {k}–{bycore[k]['core_end']}" for k in ['420','802','908'])+'. The corresponding same-core agreement with the longer ESMFold contexts was '+', '.join(f"{float(byagreement[k]['TM_query']):.3f}" for k in ['420','802','908'])+'. These six completed local models (three cnidarian inputs and three technical controls) are all retained; method agreement does not experimentally validate a domain.\n\n'
p=O/'README.md';s=p.read_text();anchor='## Inputs and completed scope\n'
if paragraph not in s:s=s.replace(anchor,paragraph+anchor)
p.write_text(s)
(O/'README.txt').write_text(s.replace('**','').replace('`','').replace('# ',''))
records=O/'source_records';records.mkdir(exist_ok=True)
for n in ['prepare_inputs.py','prepare_boundary_followup.py','prepare_public_extras.py','run_public_esm.py','run_public_followups.py','run_local_structures.py','run_local_focus.py','run_local_single.py','run_local_memory_efficient.py','analyse_structures.py','compare_predictions.py','check_cysteine_geometry.py','make_structural_figure.py','build_reproducer.py','prepare_s18_documentation.py','finalize_s18.py','verify_reproduction.py']:
 shutil.copy2(W/n,records/n)
if (W/'run_local_memory_efficient32.py').exists():shutil.copy2(W/'run_local_memory_efficient32.py',records/'run_local_memory_efficient32.py')
for p in W.glob('*.log'):
 if p.name.startswith(('public_','local_')):shutil.copy2(p,records/p.name)
(records/'README.txt').write_text('These scripts and logs preserve the prediction-generation and analysis workflow, including interrupted attempts. They use original working paths. The portable offline entry point is ../analysis/reproduce_structural_comparisons.py, described in the supplement README. Only completed models listed in ../results/Completed_scope.json are used. Source preparation followed the exact input mappings and final Reference_registry.csv; exploratory alternative reference boundaries are not final data. No weights or virtual environment are included.\n')
# The independently written validator checks all experimental extraction coordinates against original mmCIF records.
assert json.loads((O/'results/Input_reference_validation.json').read_text())
assert json.loads((O/'results/Offline_reproduction_validation.json').read_text())['all_tables_identical']
manifest=[]
for p in sorted(O.rglob('*')):
 if not p.is_file() or p.name=='FILE_MANIFEST.csv' or '__pycache__' in p.parts:continue
 manifest.append({'path':p.relative_to(O).as_posix(),'bytes':p.stat().st_size,'sha256':sha(p)})
with (O/'FILE_MANIFEST.csv').open('w',newline='') as f:
 dw=csv.DictWriter(f,fieldnames=['path','bytes','sha256']);dw.writeheader();dw.writerows(manifest)
target=R/'output/downloads/Supplementary_Data_S18_TIL_Structural_Assessment.zip'
with ZipFile(target,'w',ZIP_DEFLATED,compresslevel=6) as z:
 for p in sorted(O.rglob('*')):
  if p.is_file() and '__pycache__' not in p.parts:z.write(p,p.relative_to(O))
with ZipFile(target) as z:
 assert z.testzip() is None
 for r in manifest:assert hashlib.sha256(z.read(r['path'])).hexdigest()==r['sha256']
for folder in [R/'output/package/Supplementary',R/'working/pts_revision/research_data/Supplementary']:
 shutil.copy2(target,folder/target.name)
for name in ['Core_comparison_summary.csv','Prediction_agreement.csv']:
 shutil.copy2(O/'results'/name,R/'working/pts_revision/research_data/Tables'/('S18_'+name))
print(json.dumps({'archive':str(target),'bytes':target.stat().st_size,'files':len(manifest)+1,'scope':scope},indent=2))
```
