## Supplementary material for "From corals to humans: the ancient origins of mucus?": Mucin data: make_structural_figure.py

```
from pathlib import Path
import csv,subprocess,re
import numpy as np
import matplotlib
matplotlib.use('Agg')
import matplotlib.pyplot as plt
from matplotlib.lines import Line2D
O=Path('output/structural_check/S18_TIL_Structural_Assessment');F=O/'figures';F.mkdir(exist_ok=True)
rows=list(csv.DictReader((O/'results/Core_comparison_summary.csv').open()));raw=list(csv.DictReader((O/'results/Structural_comparisons.csv').open()))
a=[r for r in rows if r['predictor']=='ESMFold' and r['region']=='R2_context' and r['type'] in ['iMucA','iMucA-like']]
b=[r for r in rows if r['predictor']=='ESMFold' and r['region']=='R2_context' and r['type'] in ['iMucAB','iMucAB-like'] and r['profile_status']=='accepted']
a.sort(key=lambda r:(r['source_id'],int(r['core_start'])));b.sort(key=lambda r:(r['source_id'],int(r['core_start'])));data=a+b
plt.rcParams.update({'font.family':'DejaVu Sans','font.size':8,'svg.fonttype':'none','pdf.fonttype':42})
fig=plt.figure(figsize=(8.1,11.0),facecolor='white');fig.text(.055,.965,'TIL structure and profile recognition',size=17,weight='bold',color='#22353D');fig.text(.055,.941,'Weak iMucA regions retain predicted TIL-like similarity',size=10,color='#58717B')
gs=fig.add_gridspec(1,2,left=.36,right=.955,bottom=.43,top=.875,wspace=.32,width_ratios=[1.15,1])
ax=fig.add_subplot(gs[0,0]);cx=fig.add_subplot(gs[0,1],sharey=ax);y=np.arange(len(data))[::-1];A='#B47B00';B='#256EB1'
for i,(r,yi) in enumerate(zip(data,y)):
 color=A if i<len(a) else B
 ax.hlines(yi,0,float(r['TIL_TM_reference']),color=color,alpha=.22,lw=3)
 ax.scatter(float(r['TIL_TM_reference']),yi,s=32,color=color,zorder=4)
 cx.barh(yi,float(r['mean_confidence']),height=.50,color=color,alpha=.8)
 cx.text(101.5,yi,f"{float(r['mean_confidence']):.1f}",va='center',ha='left',size=7.5,color='#26373D')
 label=f"{r['source_id']}  {r['core_start']}–{r['core_end']}"
 ax.text(-.13,yi,label,ha='right',va='center',size=7.7,transform=ax.get_yaxis_transform(),clip_on=False)
 ax.text(1.03,yi,f"{float(r['domain_bits']):.1f}",ha='left',va='center',size=7.3,color=color,transform=ax.get_yaxis_transform())
for aa in [ax,cx]:
 aa.set_ylim(-.8,len(data)-.2);aa.set_yticks([]);aa.spines[['top','right','left']].set_visible(False);aa.spines['bottom'].set_color('#A4B5BC');aa.grid(axis='x',color='#E4EBED',lw=.6);aa.set_axisbelow(True);aa.tick_params(length=0,pad=5)
 aa.axhline(len(b)-.5,color='#A6B7BE',lw=.7)
ax.set_xlim(0,.8);ax.set_xticks([0,.2,.4,.6,.8]);ax.set_xlabel('Reference-normalised TM-score',size=8,labelpad=8)
cx.set_xlim(0,114);cx.set_xticks([0,25,50,75,100]);cx.set_xlabel('Mean local confidence / 100',size=8,labelpad=8)
fig.text(.055,.895,'A  Post-second-C8 TIL regions',size=10,weight='bold');ax.set_title('Best TIL reference',fontsize=9,pad=12);cx.set_title('ESMFold',fontsize=9,pad=12);ax.text(1.02,1.015,'bits',transform=ax.transAxes,size=7.5,color='#58717B')
fig.legend(handles=[Line2D([],[],marker='o',ls='',color=A,label='iMucA / A-like: weak'),Line2D([],[],marker='o',ls='',color=B,label='iMucAB / AB-like: accepted')],loc='upper left',bbox_to_anchor=(.055,.932),ncol=2,frameon=False,fontsize=8)
fig.text(.055,.365,'TIL reference selected by the highest query-normalised score among four experimental TIL references.\nThe displayed score is normalised to that reference. Profile scores are in bits; gathering threshold = 24.5.\nRows are protein records; the two Hydra isoforms have identical modelled segments.',size=7.8,color='#58717B',linespacing=1.45,va='top')
# Exact public AlphaFold core, superposed onto an experimental MUC2 TIL2 reference.
q=next(r for r in raw if r['predictor']=='AlphaFold_public' and r['source_id']=='XP_027054112.1' and r['core_start']=='802' and r['flank']=='0' and r['reference']=='7POV_TIL2_656_719')
query=O/q['region_pdb'];ref=O/'references/7POV_TIL2_656_719.pdb';matrix=F/'Overlay_transform.txt'
out=subprocess.check_output([str(Path('working/structural_check/USalign/USalign').resolve()),str(query),str(ref),'-m',str(matrix)],text=True);(F/'Overlay_alignment.txt').write_text(out)
lines=matrix.read_text().splitlines();vals=[]
for line in lines:
 f=line.split()
 if len(f)==5 and f[0] in ['0','1','2']:vals.append([float(x) for x in f[1:]])
assert len(vals)==3;mat=np.array(vals);rot=mat[:,1:];trans=mat[:,0]
def ca(path):return np.array([[float(l[30:38]),float(l[38:46]),float(l[46:54])] for l in path.read_text().splitlines() if l.startswith('ATOM') and l[12:16].strip()=='CA'])
qq=ca(query)@rot.T+trans;rr=ca(ref);center=rr.mean(0);_,_,v=np.linalg.svd(rr-center);qq=(qq-center)@v.T;rr=(rr-center)@v.T
ax3=fig.add_axes([.045,.065,.42,.245],projection='3d');ax3.plot(*rr.T,color='#234E68',lw=2.1,label='Human MUC2 TIL2');ax3.plot(*qq.T,color='#D59617',lw=1.8,label='Predicted Pocillopora core')
ax3.view_init(elev=22,azim=65);ax3.set_axis_off();ax3.set_box_aspect((1,1,1));allxyz=np.concatenate([rr,qq]);span=max(np.ptp(allxyz,axis=0))/2;center=(allxyz.max(0)+allxyz.min(0))/2
for fn,c in zip([ax3.set_xlim,ax3.set_ylim,ax3.set_zlim],center):fn(c-span,c+span)
fig.text(.055,.305,'B  A weak core in an exact-segment public model',size=10,weight='bold')
fig.text(.49,.264,'Pocillopora damicornis\nXP_027054112.1: 802–865',size=10,weight='bold',linespacing=1.5,color='#22353D')
fig.text(.49,.216,'AlphaFold model A0A3M6T841: residues 31–94\nExperimental comparator: 7POV, TIL2 656–719',size=8,color='#58717B',linespacing=1.5)
fig.text(.49,.167,f"Mean predicted confidence: {float(q['mean_confidence']):.1f}/100\nTM-score: {float(q['TM_reference']):.3f}  ·  aligned residues: {q['aligned_length']}/64\nCα RMSD over the alignment: {float(q['RMSD']):.2f} Å",size=9,linespacing=1.6)
fig.legend(handles=[Line2D([],[],color='#234E68',lw=2,label='Experimental TIL2'),Line2D([],[],color='#D59617',lw=2,label='Predicted weak region')],loc='lower left',bbox_to_anchor=(.48,.083),frameon=False,fontsize=8)
fig.text(.055,.039,'Predictions provide structural corroboration, not experimental domain validation.\nModerate fold similarity, fragment boundaries and sequence completeness limit biological copy-number inference.',size=8,color='#58717B',linespacing=1.5)
for ext in ['pdf','svg','png']:fig.savefig(F/f'Figure_S18_Structural_Assessment.{ext}',dpi=400,facecolor='white')
plt.close(fig);print('Figure created')
```
