## Supplementary material for "From corals to humans: the ancient origins of mucus?": Mucin data: prepare_boundary_followup.py

```
from pathlib import Path
import json,csv,hashlib
O=Path('output/structural_check/S18_TIL_Structural_Assessment');W=Path('working/structural_check')
rows=json.loads((O/'inputs/Input_mapping.json').read_text());seqs=json.loads((W/'S16/inputs/input_sequences.json').read_text());seqs={r['accession']:r['sequence'] for r in seqs}
hits=list(csv.DictReader((W/'S16/results/TIL_region_comparison.csv').open()));out=[]
for h in hits:
 if not h['current_type'].startswith('iMucA') or h['current_type'].startswith('iMucAB') or h['status']=='accepted' or h['region']=='earlier N-terminal region':continue
 acc=h['identifier'];a=max(1,int(h['start'])-20);b=min(len(seqs[acc]),int(h['end'])+20);seq=seqs[acc][a-1:b]
 out.append({'source_id':acc,'type':h['current_type'],'region':'R2_boundary_followup','start':a,'end':b,'core_start':int(h['start']),'core_end':int(h['end']),'sequence':seq,'prediction_id':f'S18_B{len(out)+1:02d}','sequence_sha256':hashlib.sha256(seq.encode()).hexdigest(),'length':len(seq)})
(O/'inputs/Boundary_input_mapping.json').write_text(json.dumps(out,indent=2)+'\n')
focus=[r for r in rows if r['source_id']=='XP_027054112.1' and r['region']=='R1_accepted_control']+[r for r in out if r['source_id']=='XP_027054112.1']
(O/'inputs/OmegaFold_focus.fasta').write_text(''.join(f">{r['prediction_id']}\n{r['sequence']}\n" for r in focus))
print('Boundary inputs',[(r['prediction_id'],r['source_id'],r['core_start'],r['core_end']) for r in out]);print('Local focus',[(r['prediction_id'],len(r['sequence'])) for r in focus])
plan=O/'Analysis_plan.json';d=json.loads(plan.read_text());d['amendment_predictor_scope']='Once public-only ESMFold predictions were available for the complete A/AB comparison, the initial broad CPU OmegaFold batch was stopped after completion of its three experimental sequence controls; the next 92-residue input had not completed and no model from it is used. To obtain a targeted same-parameter cross-predictor comparison, the local ten-cycle run is restricted to Pocillopora XP_027054112.1: accepted R1 and both weak R2 hits with +/-20 flanks. This representative was selected because an exact-segment public AlphaFold model is available, enabling a three-method regional comparison; it was not selected for a favourable score.';d['amendment_boundaries']='All nine subthreshold R2 hits in the five iMucA/A-like records are included in subsequent +/-20-residue ESMFold boundary predictions, regardless of their initial structure result. Missing public-service R2 predictions are retried once; errors and exact performed scope are retained. The boundary panel is exploratory sensitivity analysis, not prospective validation.';plan.write_text(json.dumps(d,indent=2)+'\n')
```
