## Supplementary material for "From corals to humans: the ancient origins of mucus?": Mucin data: prepare_public_extras.py

```
from pathlib import Path
import urllib.request,json,gzip,hashlib,time
from Bio.PDB import MMCIFParser
from Bio.SeqUtils import seq1
W=Path('working/structural_check');O=Path('output/structural_check/S18_TIL_Structural_Assessment');D=O/'public_sources';D.mkdir(exist_ok=True)
rows=json.loads((O/'inputs/Input_mapping.json').read_text());tasks=[]
url='http://plut.reefgenomics.org/download/plut2v1.1.proteins.fasta.gz'
b=urllib.request.urlopen(url,timeout=120).read();h=hashlib.sha256(b).hexdigest();text=gzip.decompress(b).decode();public_sequence=None
for chunk in text.split('>'):
 lines=chunk.splitlines()
 if lines and lines[0].split()[0]=='plut2.m8.16309.m1':public_sequence=''.join(lines[1:]).replace(' ','').rstrip('*');break
assert public_sequence; (D/'plut2.m8.16309.m1.fasta').write_text('>plut2.m8.16309.m1\n'+public_sequence+'\n')
for r in rows:
 if r['source_id']!='plut2.m8.16309.m1':continue
 fragment=public_sequence[r['start']-1:r['end']];assert hashlib.sha256(fragment.encode()).hexdigest()==r['sequence_sha256']
 tasks.append({**{k:r[k] for k in ['source_id','start','end','prediction_id','sequence_sha256']},'public_source_url':url,'public_download_sha256':h,'public_full_sequence_sha256':hashlib.sha256(public_sequence.encode()).hexdigest(),'sequence':fragment})
for acc,pid in [('1ATA','S18_23'),('5PTI','S18_24'),('1EGF','S18_25')]:
 url=f'https://files.rcsb.org/download/{acc}.cif';b=urllib.request.urlopen(url,timeout=90).read();p=D/f'{acc}.cif';p.write_bytes(b)
 s=MMCIFParser(QUIET=True).get_structure(acc,p);seq=''.join(seq1(r.resname) for r in s[0]['A'] if r.id[0]==' ')
 r=next(r for r in rows if r['prediction_id']==pid);assert hashlib.sha256(seq.encode()).hexdigest()==r['sequence_sha256']
 tasks.append({**{k:r[k] for k in ['source_id','start','end','prediction_id','sequence_sha256']},'public_source_url':url,'public_download_sha256':hashlib.sha256(b).hexdigest(),'sequence':seq})
(D/'Extra_public_tasks.json').write_text(json.dumps(tasks,indent=2)+'\n');print('Public extras ready',len(tasks))
```
