## Supplementary material for "From corals to humans: the ancient origins of mucus?": Mucin data: run_local_focus.py

```
from pathlib import Path
import sys,json,time,argparse,gc,hashlib,resource,platform
R=Path.cwd();W=R/'working/structural_check';O=R/'output/structural_check/S18_TIL_Structural_Assessment'
sys.path.insert(0,str(W/'OmegaFold'))
import torch
import omegafold as of
from omegafold import pipeline

def log(x):print(json.dumps(x),flush=True)
torch.set_num_threads(4);torch.set_num_interop_threads(1);torch.manual_seed(20261118)
weights=W/'weights/release2.pt';h=hashlib.file_digest(weights.open('rb'),'sha256').hexdigest()
meta={'predictor':'OmegaFold','model':2,'code_commit':'313c873ad190b64506a497c926649e15fcd88fcd','torch':torch.__version__,'python':platform.python_version(),'device':'cpu','dtype':'float32','threads':4,'num_cycle':10,'num_pseudo_msa':15,'mask_rate':0.12,'subbatch_size':64,'weights_url':'https://helixon.s3.amazonaws.com/release2.pt','weights_sha256':h,'masking':'official deterministic pipeline, seed equal to input length','coordinate_numbering':'Original OmegaFold output has zero-based residue identifiers. Input residue 1 is model residue 0.'}
(O/'results/Local_prediction_method.json').write_text(json.dumps(meta,indent=2)+'\n');log({'stage':'loading','weights_sha256':h})
state=torch.load(weights,map_location='cpu',mmap=True,weights_only=True)
if 'model' in state:state=state['model']
model=of.OmegaFold(of.make_config(2));model.load_state_dict(state);del state;gc.collect();model.eval();model.to('cpu')
log({'stage':'model_loaded','rss_peak_kb':resource.getrusage(resource.RUSAGE_SELF).ru_maxrss})
fwd=argparse.Namespace(subbatch_size=64,num_recycle=10);runs=[]
records={x['prediction_id']:x for x in json.loads((O/'inputs/Unique_predictions.json').read_text())+json.loads((O/'inputs/Boundary_input_mapping.json').read_text())}
with torch.no_grad():
 for data,path in pipeline.fasta2inputs(str(O/'inputs/OmegaFold_focus.fasta'),output_dir=str(O/'models'),device='cpu',num_cycle=10,num_pseudo_msa=15,mask_rate=0.12,deterministic=True):
  id=Path(path).stem
  if Path(path).exists():log({'stage':'already_completed','id':id});continue
  t=time.time();log({'stage':'starting','id':id,'length':records[id]['length']})
  output=model(data,predict_with_confidence=True,fwd_cfg=fwd)
  pipeline.save_pdb(pos14=output['final_atom_positions'],b_factors=output['confidence']*100,sequence=data[0]['p_msa'][0],mask=data[0]['p_msa_mask'][0],save_path=path,model=0)
  conf=output['confidence'].cpu().tolist();run={'id':id,'length':records[id]['length'],'seconds':round(time.time()-t,3),'confidence_mean':sum(conf)/len(conf)*100,'confidence_per_residue':[v*100 for v in conf],'pdb_sha256':hashlib.sha256(Path(path).read_bytes()).hexdigest()};runs.append(run)
  (O/'results'/f'{id}_run.json').write_text(json.dumps(run,indent=2)+'\n');log({k:v for k,v in run.items() if k!='confidence_per_residue'});del output,data;gc.collect()
(O/'results/OmegaFold_focus_complete.json').write_text(json.dumps({'expected_focused_models':3,'models_present':len(list((O/'models').glob('S18_*.pdb'))),'completed_this_run':len(runs)},indent=2)+'\n')
```
