## Supplementary material for "From corals to humans: the ancient origins of mucus?": Mucin data: run_public_esm.py

```
"""Predict only fragments freshly retrieved from public RefSeq, never local research sequence bytes."""
from pathlib import Path
import json,hashlib,time,urllib.request,urllib.error,datetime,shutil
W=Path('working/structural_check');O=Path('output/structural_check/S18_TIL_Structural_Assessment')
D=O/'public_refseq';D.mkdir(exist_ok=True);M=O/'esm_models';M.mkdir(exist_ok=True)
rows=json.loads((O/'inputs/Input_mapping.json').read_text())
# Local inputs supply coordinates and a comparison hash only. All submitted sequence bytes are freshly fetched public records.
requests=[{k:r[k] for k in ['source_id','start','end','prediction_id','sequence_sha256']} for r in rows if r['source_id'].startswith('XP_')]
cache={};seen=set();out=[]
trial=W/'discovery/esm_public_ncbi_trial.body'
if trial.exists() and 'ATOM  ' in trial.read_text():
 shutil.copy2(trial,M/'S18_02.pdb');shutil.copy2(W/'discovery/esm_public_ncbi_trial.metadata.json',M/'S18_02_public_provenance.json')
for r in requests:
 acc=r['source_id'];pid=r['prediction_id']
 if acc not in cache:
  url=f'https://eutils.ncbi.nlm.nih.gov/entrez/eutils/efetch.fcgi?db=protein&id={acc}&rettype=fasta&retmode=text'
  b=urllib.request.urlopen(url,timeout=90).read();(D/f'{acc}.fasta').write_bytes(b)
  s=''.join(x.strip() for x in b.decode().splitlines() if not x.startswith('>'))
  assert s and set(s)<=set('ACDEFGHIKLMNPQRSTVWYBXZJUO*'),acc
  cache[acc]=(s,url);time.sleep(0.5)
 public_sequence,url=cache[acc];fragment=public_sequence[r['start']-1:r['end']]
 assert hashlib.sha256(fragment.encode()).hexdigest()==r['sequence_sha256'],f'Public fragment does not exactly match {acc} {pid}'
 meta={**r,'public_source_url':url,'public_full_sequence_sha256':hashlib.sha256(public_sequence.encode()).hexdigest(),'public_full_length':len(public_sequence),'submitted_sequence_source':'fresh public NCBI response','endpoint':'https://api.esmatlas.com/foldSequence/v1/pdb/','request_utc':datetime.datetime.now(datetime.timezone.utc).isoformat()}
 if pid in seen:meta['state']='duplicate exact input; one prediction';out.append(meta);continue
 seen.add(pid)
 if (M/f'{pid}.pdb').exists():meta['state']='existing successful public prediction';out.append(meta);continue
 try:
  req=urllib.request.Request(meta['endpoint'],data=fragment.encode(),method='POST',headers={'Content-Type':'text/plain'})
  t=time.time()
  with urllib.request.urlopen(req,timeout=240) as response:b=response.read();meta['status']=response.status
  meta['seconds']=round(time.time()-t,3);meta['response_sha256']=hashlib.sha256(b).hexdigest();meta['response_bytes']=len(b)
  if b'ATOM  ' in b: (M/f'{pid}.pdb').write_bytes(b);meta['state']='completed'
  else:(M/f'{pid}.error.txt').write_bytes(b);meta['state']='no PDB returned'
 except Exception as e:meta['state']='failed';meta['error']=str(e)
 (M/f'{pid}_public_provenance.json').write_text(json.dumps(meta,indent=2)+'\n');out.append(meta)
 (O/'results/ESM_public_prediction_runs.json').write_text(json.dumps(out,indent=2)+'\n');print(json.dumps({k:v for k,v in meta.items() if k in ['source_id','prediction_id','state','seconds','status','error']}),flush=True)
 if meta.get('status')==429:break
 time.sleep(3)
(O/'results/ESM_public_prediction_runs.json').write_text(json.dumps(out,indent=2)+'\n')
print('Completed public-only ESM batch',len(seen),flush=True)
```
