## Supplementary material for "From corals to humans: the ancient origins of mucus?": Mucin data: run_public_followups.py

```
from pathlib import Path
import json,hashlib,urllib.request,time,datetime
O=Path('output/structural_check/S18_TIL_Structural_Assessment');M=O/'esm_models';D=O/'public_sources'
tasks=json.loads((D/'Extra_public_tasks.json').read_text());boundary=json.loads((O/'inputs/Boundary_input_mapping.json').read_text());original=json.loads((O/'inputs/Input_mapping.json').read_text());cache={};seen=set()
# Retry only failed initial public-service jobs; retain original failure records.
missing=[r for r in original if r['source_id'].startswith('XP_') and not (M/f"{r['prediction_id']}.pdb").exists()]
for r in missing+boundary:
 if r['prediction_id'] in seen:continue
 seen.add(r['prediction_id']);acc=r['source_id']
 if acc not in cache:
  url=f'https://eutils.ncbi.nlm.nih.gov/entrez/eutils/efetch.fcgi?db=protein&id={acc}&rettype=fasta&retmode=text';b=urllib.request.urlopen(url,timeout=90).read();(D/f'{acc}_followup.fasta').write_bytes(b);s=''.join(x.strip() for x in b.decode().splitlines() if not x.startswith('>'));cache[acc]=(s,url)
 s,url=cache[acc];fragment=s[r['start']-1:r['end']];assert hashlib.sha256(fragment.encode()).hexdigest()==r['sequence_sha256']
 tasks.append({**{k:r[k] for k in ['source_id','start','end','prediction_id','sequence_sha256']},'public_source_url':url,'public_full_sequence_sha256':hashlib.sha256(s.encode()).hexdigest(),'sequence':fragment,'followup_kind':'boundary' if r in boundary else 'retry after service error'})
(D/'All_public_followup_tasks.json').write_text(json.dumps(tasks,indent=2)+'\n');out=[]
for task in tasks:
 pid=task['prediction_id'];meta={k:v for k,v in task.items() if k!='sequence'};meta['request_utc']=datetime.datetime.now(datetime.timezone.utc).isoformat();meta['endpoint']='https://api.esmatlas.com/foldSequence/v1/pdb/'
 if (M/f'{pid}.pdb').exists():meta['state']='already completed';out.append(meta);continue
 try:
  req=urllib.request.Request(meta['endpoint'],data=task['sequence'].encode(),method='POST',headers={'Content-Type':'text/plain'});t=time.time()
  with urllib.request.urlopen(req,timeout=240) as r:b=r.read();meta['status']=r.status
  meta['seconds']=round(time.time()-t,3);meta['response_sha256']=hashlib.sha256(b).hexdigest();meta['response_bytes']=len(b)
  if b'ATOM  ' in b:(M/f'{pid}.pdb').write_bytes(b);meta['state']='completed'
  else:(M/f'{pid}_followup.error').write_bytes(b);meta['state']='no PDB returned'
 except Exception as e:meta['state']='failed';meta['error']=str(e)
 (M/f'{pid}_followup_public_provenance.json').write_text(json.dumps(meta,indent=2)+'\n');out.append(meta);(O/'results/ESM_public_followup_runs.json').write_text(json.dumps(out,indent=2)+'\n')
 print(json.dumps({k:v for k,v in meta.items() if k in ['prediction_id','source_id','state','error','seconds','status']}),flush=True)
 if meta.get('status')==429:break
 time.sleep(3)
print('Public followups finished',len(out),flush=True)
```
