## Supplementary material for "From corals to humans: the ancient origins of mucus?": Mucin data: verify_reproduction.py

```
from pathlib import Path
import json,hashlib,csv
R=Path.cwd();O=R/'output/structural_check/S18_TIL_Structural_Assessment';Q=R/'working/structural_check/offline_reproduction'
sha=lambda p:hashlib.sha256(p.read_bytes()).hexdigest()
checks=[]
for name in ['Structural_comparisons.csv','Core_comparison_summary.csv','Prediction_agreement.csv','Ten_cysteine_geometries.csv']:
 a=O/'results'/name;b=Q/'results'/name
 assert a.read_bytes()==b.read_bytes(),name
 checks.append({'table':name,'rows':len(list(csv.DictReader(a.open()))),'sha256':sha(a),'byte_identical':True})
name='Model_sequence_validation.json'
assert (O/'results'/name).read_bytes()==(Q/'results'/name).read_bytes()
assert len(list(csv.DictReader((O/'results/Structural_comparisons.csv').open())))==896
out={'all_tables_identical':True,'tables':checks,'model_sequence_validation_identical':True,'new_predictions_performed_for_reproduction':False,'network_access_required':False,'raw_alignment_headers':'Absolute execution paths differ after relocation. The four scientific tables and model validation are byte-identical.','command':'python analysis/reproduce_structural_comparisons.py --package S18_TIL_Structural_Assessment --output NEW_DIRECTORY --usalign /absolute/path/to/USalign'}
(O/'results/Offline_reproduction_validation.json').write_text(json.dumps(out,indent=2)+'\n');print(json.dumps(out))
```
