## Supplementary material for "From corals to humans: the ancient origins of mucus?": Mucin data: stderr.txt

outputhat23=16
treein = 0
compacttree = 0
stacksize: 8192 kb
rescale = 1
All-to-all alignment.
    0 / 33 (by thread   0) 
   10 / 33 (by thread   0) 
   20 / 33 (by thread   1) 
   30 / 33 (by thread   1) 
tbfast-pair (aa) Version 7.526
alg=N, model=BLOSUM62, 2.00, -0.00, -0.00, noshift, amax=0.0
2 thread(s)

outputhat23=16
Loading 'hat3.seed' ... 
done.
Writing hat3 for iterative refinement
rescale = 1
Gap Penalty = -1.53, +0.00, +0.00
tbutree = 1, compacttree = 0
Constructing a UPGMA tree ... 

    0 / 33
   10 / 33
   20 / 33
   30 / 33
done.

Progressive alignment ... 

STEP     1 /32 (thread    1) 
STEP     2 /32 (thread    0) 
STEP     3 /32 (thread    0) 
STEP     4 /32 (thread    1) 
STEP     5 /32 (thread    0) 
STEP     6 /32 (thread    1) 
STEP     7 /32 (thread    1) 
STEP     8 /32 (thread    0) 
STEP     9 /32 (thread    1) 
STEP    11 /32 (thread    1) 
STEP    10 /32 (thread    0) 
STEP    13 /32 (thread    0) 
STEP    12 /32 (thread    1) 
STEP    14 /32 (thread    1) 
STEP    15 /32 (thread    0) 
STEP    16 /32 (thread    0) 
STEP    17 /32 (thread    1) 
STEP    18 /32 (thread    0) 
STEP    19 /32 (thread    1) 
STEP    20 /32 (thread    0) 
STEP    22 /32 (thread    0) 
STEP    21 /32 (thread    1) 
STEP    23 /32 (thread    0) 
STEP    24 /32 (thread    1) 
STEP    26 /32 (thread    0) 
STEP    25 /32 (thread    1) 
STEP    27 /32 (thread    0) 
STEP    28 /32 (thread    1) 
STEP    29 /32 (thread    0) 
Reallocating (by thread 1) ..done. *alloclen = 2652

STEP    30 /32 (thread    1) 
STEP    31 /32 (thread    0) 
STEP    32 /32 (thread    1) 
done.
tbfast (aa) Version 7.526
alg=A, model=BLOSUM62, 1.53, -0.00, -0.00, noshift, amax=0.0
2 thread(s)

minimumweight = 0.000010
autosubalignment = 0.000000
nthread = 2
randomseed = 0
blosum 62 / kimura 200
poffset = 0
niter = 16
sueff_global = 0.100000
nadd = 16
Loading 'hat3' ... done.
rescale = 1


    0 / 33
   10 / 33
   20 / 33
   30 / 33
Segment   1/  1    1-1102
001-0000-1 (thread    2) identical     

001-0001-0 (thread    1) identical     
001-0001-0 (thread    1) better     

001-0002-1 (thread    1) identical     

001-0003-0 (thread    2) identical     

001-0004-0 (thread    1) identical     

001-0005-1 (thread    2) identical     

001-0006-0 (thread    1) identical     

001-0007-1 (thread    2) identical     

001-0008-0 (thread    1) identical     
001-0008-0 (thread    1) worse      

001-0009-1 (thread    2) identical     

001-0010-0 (thread    1) identical     
001-0010-0 (thread    1) worse      

001-0011-1 (thread    2) identical     

001-0012-0 (thread    1) identical     

001-0013-1 (thread    2) identical     

001-0014-0 (thread    1) identical     

001-0015-1 (thread    2) identical     

001-0016-1 (thread    2) identical     

001-0017-0 (thread    1) identical     

001-0018-1 (thread    1) identical     

001-0019-0 (thread    2) identical     

001-0020-0 (thread    1) identical     

001-0021-1 (thread    2) identical     
001-0021-1 (thread    2) better     

001-0022-1 (thread    2) identical     

001-0023-0 (thread    1) identical     

001-0024-0 (thread    2) identical     

001-0025-1 (thread    1) identical     
001-0025-1 (thread    1) better     

001-0026-1 (thread    1) identical     

001-0027-0 (thread    2) identical     
001-0027-0 (thread    2) worse      

001-0028-1 (thread    2) identical     
001-0028-1 (thread    2) worse      

001-0029-0 (thread    1) identical     
001-0029-0 (thread    1) better     

001-0030-0 (thread    2) identical     
001-0030-0 (thread    2) better     

001-0031-1 (thread    1) identical     
001-0031-1 (thread    1) better     

001-0032-1 (thread    1) identical     
001-0032-1 (thread    1) better     

001-0033-0 (thread    2) identical     
001-0033-0 (thread    2) better     

001-0034-1 (thread    2) identical     
001-0034-1 (thread    2) worse      

001-0035-0 (thread    1) identical     

001-0036-1 (thread    1) identical     
001-0036-0 (thread    2) identical     

001-0037-1 (thread    1) worse      

001-0038-1 (thread    1) identical     

001-0039-0 (thread    2) identical     

001-0040-0 (thread    1) identical     
001-0040-0 (thread    1) worse      

001-0041-1 (thread    2) identical     
001-0041-1 (thread    2) worse      

001-0042-1 (thread    2) identical     
001-0042-1 (thread    2) better     

001-0043-0 (thread    2) identical     
001-0043-0 (thread    2) better     

001-0044-1 (thread    2) identical     
001-0044-1 (thread    2) better     

001-0045-0 (thread    2) identical     
001-0045-0 (thread    2) better     

001-0046-0 (thread    1) identical     
001-0046-0 (thread    1) worse      

001-0047-1 (thread    2) identical     
001-0047-1 (thread    2) better     

001-0048-0 (thread    1) identical     
001-0048-0 (thread    1) better     

001-0049-0 (thread    1) identical     
001-0049-0 (thread    1) better     

001-0050-1 (thread    2) identical     
001-0050-1 (thread    2) worse      

001-0051-1 (thread    1) identical     
001-0051-1 (thread    1) worse      

001-0052-1 (thread    1) identical     
001-0052-1 (thread    1) better     

001-0053-0 (thread    2) identical     
001-0053-0 (thread    2) worse      

001-0054-0 (thread    1) identical     
001-0054-0 (thread    1) better     

001-0055-1 (thread    2) identical     
001-0055-1 (thread    2) better     

001-0056-1 (thread    2) identical     
001-0056-1 (thread    2) better     

001-0057-0 (thread    2) identical     
001-0057-0 (thread    2) better     

001-0058-1 (thread    2) identical     
001-0058-1 (thread    2) better     

001-0059-0 (thread    2) identical     

001-0060-0 (thread    1) identical     
001-0060-0 (thread    1) better     

001-0061-1 (thread    1) identical     
001-0061-1 (thread    1) better     

001-0062-1 (thread    2) identical     
001-0062-1 (thread    2) worse      

002-0000-1 (thread    2) identical     

002-0001-0 (thread    1) identical     
002-0001-0 (thread    1) worse      

002-0002-0 (thread    2) identical     

002-0003-1 (thread    1) identical     

002-0004-0 (thread    2) identical     

002-0005-0 (thread    2) identical     

002-0006-1 (thread    1) identical     

002-0007-0 (thread    1) identical     
002-0007-0 (thread    1) worse      

002-0008-1 (thread    2) identical     

002-0009-1 (thread    1) identical     
002-0009-1 (thread    1) better     

002-0010-1 (thread    1) identical     

002-0011-0 (thread    2) identical     
002-0011-0 (thread    2) better     

002-0012-1 (thread    2) identical     

002-0013-0 (thread    1) identical     

002-0014-0 (thread    2) identical     

002-0015-1 (thread    1) identical     

002-0016-1 (thread    1) identical     

002-0017-0 (thread    2) identical     

002-0018-1 (thread    2) identical     

002-0019-0 (thread    1) identical     

002-0020-0 (thread    2) identical     
002-0020-0 (thread    2) better     

002-0021-1 (thread    1) identical     

002-0022-0 (thread    2) identical     

002-0023-1 (thread    1) identical     

002-0024-0 (thread    2) identical     

002-0025-1 (thread    1) identical     

002-0026-0 (thread    2) identical     
002-0026-0 (thread    2) worse      

002-0027-1 (thread    1) identical     

002-0028-0 (thread    2) identical     

002-0029-1 (thread    1) identical     
002-0029-1 (thread    1) worse      

002-0030-1 (thread    1) identical     
002-0030-1 (thread    1) worse      

002-0031-0 (thread    2) identical     

002-0032-1 (thread    2) identical     
002-0032-1 (thread    2) better     

002-0033-0 (thread    1) identical     
002-0033-0 (thread    1) better     

002-0034-1 (thread    1) identical     
002-0034-1 (thread    1) better     

002-0035-0 (thread    2) identical     

002-0036-0 (thread    1) identical     

002-0037-1 (thread    2) identical     
002-0037-1 (thread    2) better     

002-0038-1 (thread    2) identical     

002-0039-0 (thread    1) identical     

002-0040-0 (thread    2) identical     

002-0041-1 (thread    1) identical     
002-0041-1 (thread    1) worse      

002-0042-1 (thread    1) identical     

002-0043-0 (thread    2) identical     
002-0043-0 (thread    2) better     

002-0044-0 (thread    1) identical     
002-0044-0 (thread    1) better     

002-0045-0 (thread    1) identical     
002-0045-0 (thread    1) worse      

002-0046-1 (thread    2) identical     
002-0046-1 (thread    2) better     

002-0047-0 (thread    2) identical     
002-0047-0 (thread    2) better     

002-0048-1 (thread    2) identical     
002-0048-1 (thread    2) better     

002-0049-0 (thread    2) identical     
002-0049-0 (thread    2) worse      

002-0050-1 (thread    1) identical     
002-0050-1 (thread    1) worse      

002-0051-1 (thread    2) identical     
002-0051-1 (thread    2) better     

002-0052-0 (thread    1) identical     
002-0052-0 (thread    1) better     

002-0053-1 (thread    2) identical     
002-0053-1 (thread    2) better     

002-0054-1 (thread    2) identical     
002-0054-1 (thread    2) better     

002-0055-0 (thread    2) identical     

002-0056-0 (thread    1) identical     

002-0057-1 (thread    2) identical     
002-0057-1 (thread    2) worse      

002-0058-0 (thread    1) identical     
002-0058-0 (thread    1) worse      

002-0059-1 (thread    2) identical     
002-0059-1 (thread    2) better     

002-0060-1 (thread    2) identical     
002-0060-1 (thread    2) worse      

002-0061-0 (thread    1) identical     
002-0061-0 (thread    1) better     

002-0062-1 (thread    2) identical     
002-0062-1 (thread    2) better     

003-0000-0 (thread    1) identical     

003-0001-1 (thread    2) identical     

003-0002-0 (thread    1) identical     

003-0003-0 (thread    1) identical     

003-0004-1 (thread    2) identical     

003-0005-1 (thread    1) identical     

003-0006-0 (thread    2) identical     

003-0007-1 (thread    1) identical     

003-0008-0 (thread    2) identical     
003-0008-0 (thread    2) worse      

003-0009-1 (thread    1) identical     
003-0009-1 (thread    1) better     

003-0010-0 (thread    2) identical     

003-0011-1 (thread    1) identical     

003-0012-0 (thread    2) identical     

003-0013-1 (thread    1) identical     

003-0014-1 (thread    1) identical     

003-0015-0 (thread    2) identical     

003-0016-1 (thread    2) identical     

003-0017-0 (thread    1) identical     

003-0018-1 (thread    1) identical     

003-0019-0 (thread    2) identical     

003-0020-0 (thread    1) identical     

003-0021-1 (thread    2) identical     

003-0022-1 (thread    2) identical     

003-0023-0 (thread    1) identical     

003-0024-0 (thread    2) identical     

003-0025-1 (thread    1) identical     

003-0026-0 (thread    2) identical     
003-0026-0 (thread    2) worse      

003-0027-1 (thread    1) identical     

003-0028-0 (thread    2) identical     
003-0028-0 (thread    2) worse      

003-0029-1 (thread    1) identical     
003-0029-1 (thread    1) worse      

003-0030-0 (thread    2) identical     

003-0031-1 (thread    1) identical     
003-0031-1 (thread    1) worse      

003-0032-0 (thread    2) identical     
003-0032-0 (thread    2) worse      

003-0033-1 (thread    1) identical     
003-0033-1 (thread    1) better     

003-0034-1 (thread    1) identical     

003-0035-0 (thread    2) identical     

003-0036-0 (thread    1) identical     

003-0037-1 (thread    2) identical     

003-0038-1 (thread    2) identical     

003-0039-0 (thread    1) identical     

003-0040-0 (thread    2) identical     
003-0040-0 (thread    2) worse      

003-0041-1 (thread    1) identical     
003-0041-1 (thread    1) worse      

003-0042-1 (thread    1) identical     
003-0042-1 (thread    1) better     

003-0043-0 (thread    1) identical     
003-0043-0 (thread    1) worse      

003-0044-0 (thread    2) identical     
003-0044-0 (thread    2) worse      

003-0045-1 (thread    1) identical     
003-0045-1 (thread    1) better     

003-0046-0 (thread    2) identical     
003-0046-0 (thread    2) worse      

003-0047-1 (thread    1) identical     
003-0047-1 (thread    1) worse      

003-0048-0 (thread    2) identical     
003-0048-0 (thread    2) better     

003-0049-0 (thread    2) identical     
003-0049-0 (thread    2) worse      

003-0050-1 (thread    1) identical     
003-0050-1 (thread    1) worse      

003-0051-0 (thread    1) identical     
003-0051-0 (thread    1) better     

003-0052-1 (thread    1) identical     
003-0052-1 (thread    1) worse      

003-0053-1 (thread    2) identical     

003-0054-1 (thread    2) identical     
003-0054-1 (thread    2) better     

003-0055-0 (thread    1) identical     
003-0055-0 (thread    1) worse      

003-0056-0 (thread    2) identical     

003-0057-1 (thread    1) identical     
003-0057-1 (thread    1) worse      

003-0058-0 (thread    2) identical     
003-0058-0 (thread    2) worse      

003-0059-1 (thread    1) identical     

003-0060-0 (thread    2) identical     

003-0061-1 (thread    1) identical     
003-0061-1 (thread    1) worse      

003-0062-1 (thread    2) identical     

004-0000-1 (thread    2) identical     

004-0001-0 (thread    1) identical     

004-0002-0 (thread    2) identical     

004-0003-1 (thread    1) identical     

004-0004-0 (thread    2) identical     

004-0005-1 (thread    1) identical     

004-0006-0 (thread    2) identical     

004-0007-1 (thread    1) identical     

004-0008-0 (thread    2) identical     
004-0008-0 (thread    2) worse      

004-0009-1 (thread    1) identical     

004-0010-0 (thread    2) identical     

004-0011-1 (thread    1) identical     

004-0012-0 (thread    2) identical     

004-0013-1 (thread    1) identical     

004-0014-0 (thread    2) identical     

004-0015-1 (thread    1) identical     

004-0016-1 (thread    1) identical     

004-0017-0 (thread    2) identical     

004-0018-1 (thread    2) identical     

004-0019-0 (thread    1) identical     

004-0020-0 (thread    2) identical     

004-0021-1 (thread    1) identical     

004-0022-0 (thread    2) identical     

004-0023-1 (thread    1) identical     

004-0024-0 (thread    2) identical     

004-0025-1 (thread    1) identical     

004-0026-0 (thread    2) identical     
004-0026-0 (thread    2) worse      

004-0027-1 (thread    1) identical     

004-0028-0 (thread    2) identical     
004-0028-0 (thread    2) worse      

004-0029-1 (thread    1) identical     
004-0029-1 (thread    1) worse      

004-0030-0 (thread    2) identical     
004-0030-0 (thread    2) better     

004-0031-1 (thread    1) identical     
004-0031-1 (thread    1) worse      

004-0032-0 (thread    2) identical     

004-0033-1 (thread    1) identical     

004-0034-1 (thread    1) identical     

004-0035-0 (thread    2) identical     

004-0036-1 (thread    2) identical     

004-0037-0 (thread    1) identical     

004-0038-1 (thread    1) identical     
004-0038-1 (thread    1) worse      

004-0039-0 (thread    2) identical     

004-0040-1 (thread    2) identical     
004-0040-1 (thread    2) worse      

004-0040-0 (thread    1) identical     

004-0042-1 (thread    1) identical     

004-0043-0 (thread    2) identical     
004-0043-0 (thread    2) worse      

004-0044-0 (thread    1) identical     
004-0044-0 (thread    1) worse      

004-0045-1 (thread    2) identical     
004-0045-1 (thread    2) better     

004-0046-0 (thread    1) identical     
004-0046-0 (thread    1) worse      

004-0047-1 (thread    2) identical     
004-0047-1 (thread    2) worse      

004-0048-0 (thread    1) identical     

004-0049-0 (thread    1) identical     
004-0049-0 (thread    1) worse      

004-0050-1 (thread    2) identical     
004-0050-1 (thread    2) worse      

004-0051-0 (thread    2) identical     
004-0051-0 (thread    2) better     

004-0052-1 (thread    2) identical     
004-0052-1 (thread    2) worse      

004-0053-1 (thread    1) identical     

004-0054-1 (thread    1) identical     

004-0055-0 (thread    2) identical     
004-0055-0 (thread    2) worse      

004-0056-1 (thread    2) identical     
004-0056-1 (thread    2) worse      

004-0057-0 (thread    1) identical     

004-0058-0 (thread    2) identical     
004-0058-0 (thread    2) worse      

004-0059-1 (thread    1) identical     

004-0060-1 (thread    1) identical     
004-0060-1 (thread    1) worse      

004-0061-0 (thread    2) identical     

004-0062-1 (thread    1) identical     

005-0000-1 (thread    1) identical     

005-0001-0 (thread    2) identical     

005-0002-0 (thread    1) identical     

005-0003-1 (thread    2) identical     

005-0004-0 (thread    1) identical     

005-0005-1 (thread    2) identical     

005-0006-0 (thread    1) identical     

005-0007-1 (thread    2) identical     

005-0008-0 (thread    1) identical     
005-0008-0 (thread    1) worse      

005-0009-1 (thread    2) identical     

005-0010-0 (thread    1) identical     

005-0011-1 (thread    2) identical     

005-0012-0 (thread    1) identical     

005-0013-1 (thread    2) identical     

005-0014-0 (thread    1) identical     

005-0015-1 (thread    2) identical     

005-0016-0 (thread    1) identical     

005-0017-1 (thread    2) identical     

005-0018-1 (thread    2) identical     

005-0019-0 (thread    1) identical     

005-0020-0 (thread    2) identical     

005-0021-1 (thread    1) identical     

005-0022-0 (thread    2) identical     

005-0023-1 (thread    1) identical     

005-0024-1 (thread    1) identical     

005-0025-0 (thread    2) identical     

005-0026-1 (thread    2) identical     

005-0027-0 (thread    1) identical     
005-0027-0 (thread    1) worse      

005-0028-0 (thread    2) identical     
005-0028-0 (thread    2) worse      

005-0029-1 (thread    1) identical     
005-0029-1 (thread    1) worse      

005-0030-0 (thread    2) identical     
005-0030-0 (thread    2) better     

005-0031-1 (thread    1) identical     
005-0031-1 (thread    1) worse      

005-0032-0 (thread    2) identical     

005-0033-1 (thread    1) identical     

005-0034-1 (thread    1) identical     

005-0035-0 (thread    2) identical     

005-0036-1 (thread    2) identical     

005-0037-0 (thread    1) identical     

005-0038-1 (thread    1) identical     
005-0038-1 (thread    1) worse      

005-0039-0 (thread    2) identical     

005-0040-1 (thread    2) identical     
005-0040-1 (thread    2) worse      

005-0041-0 (thread    1) identical     

005-0042-1 (thread    1) identical     

005-0043-0 (thread    2) identical     
005-0043-0 (thread    2) worse      

005-0044-0 (thread    1) identical     
005-0044-0 (thread    1) worse      

005-0045-0 (thread    1) identical     
005-0045-0 (thread    1) worse      

005-0046-1 (thread    2) identical     

005-0047-0 (thread    2) identical     

005-0048-1 (thread    1) identical     
005-0048-1 (thread    1) worse      

005-0049-1 (thread    2) identical     
005-0049-1 (thread    2) worse      

005-0050-0 (thread    1) identical     
005-0050-0 (thread    1) worse      

005-0051-0 (thread    1) identical     

005-0052-1 (thread    2) identical     

005-0053-1 (thread    1) identical     
005-0053-1 (thread    1) worse      

005-0054-1 (thread    1) identical     

005-0055-0 (thread    2) identical     
005-0055-0 (thread    2) worse      

005-0056-1 (thread    2) identical     
005-0056-1 (thread    2) worse      

005-0057-0 (thread    1) identical     

005-0058-1 (thread    1) identical     

005-0059-0 (thread    2) identical     
005-0059-0 (thread    2) worse      

005-0060-0 (thread    1) identical     

005-0061-1 (thread    2) identical     
005-0061-1 (thread    2) worse      

005-0062-1 (thread    1) identical     

Converged2.
done
dvtditr (aa) Version 7.526
alg=A, model=BLOSUM62, 1.53, -0.00, -0.00, noshift, amax=0.0
2 thread(s)


Strategy:
 E-INS-i (Suitable for sequences with long unalignable regions, very slow)
 Iterative refinement method (<16) with LOCAL pairwise alignment with generalized affine gap costs (Altschul 1998)

If unsure which option to use, try 'mafft --auto input > output'.
For more information, see 'mafft --help', 'mafft --man' and the mafft page.

The default gap scoring scheme has been changed in version 7.110 (2013 Oct).
It tends to insert more gaps into gap-rich regions than previous versions.
To disable this change, add the --leavegappyregion option.

Parameters for the E-INS-i option have been changed in version 7.243 (2015 Jun).
To switch to the old parameters, use --oldgenafpair, instead of --genafpair.
