## Supplementary material for "From corals to humans: the ancient origins of mucus?": Mucin data: analyse_topology_tests.py

```
from pathlib import Path
import json,csv,re,ast,argparse
ap=argparse.ArgumentParser();ap.add_argument('--package',type=Path,default=Path(__file__).resolve().parent);args=ap.parse_args();P=args.package;source=(Path(__file__).resolve().parent/'verify_archived.py').read_text();fn=next(x for x in ast.parse(source).body if isinstance(x,ast.FunctionDef)and x.name=='parse');scope={'re':re};exec(compile(ast.Module(body=[fn],type_ignores=[]),'parse','exec'),scope);parse=scope['parse'];groups=json.loads((P/'inputs/target_groups.json').read_text());members=[];tests=[]
for scenario in ['einsi_full','einsi_occupancy80']:
 D=P/'topology_tests'/scenario;order=json.loads((D/'candidate_tree_order.json').read_text());splits=[];mapping=json.loads((D/'unique_candidate_mapping.json').read_text())
 for i,entry in enumerate(order,1):
  root,nodes=parse((P/entry['path']).read_text());alltips=root['tips'];ss=set()
  for n in nodes:
   if n is root:continue
   a=tuple(sorted(n['tips']));b=tuple(sorted(alltips-n['tips']));ss.add(min(a,b,key=lambda x:(len(x),x)))
  splits.append(ss)
  for g,target in groups.items():
   target=set(target)&alltips
   if len(target)<2:continue
   exclusive=any(target==n['tips']or target==alltips-n['tips']for n in nodes if n is not root);members.append({'scenario':scenario,'tree_index':i,'candidate':entry['name'],'target_group':g,'target_n':len(target),'exclusive_split':exclusive})
 report=(D/'au/au.iqtree').read_text();start=report.index('USER TREES');section=report[start:];header=next(l for l in section.splitlines()if re.match(r'\s*Tree\s+logL\s+deltaL',l));columns=header.split();parsed={}
 for line in section.splitlines():
  ts=line.split()
  if not ts or not ts[0].isdigit():continue
  vals=[t for t in ts if re.fullmatch(r'-?\d+(?:\.\d*)?(?:[eE][+-]?\d+)?',t)]
  if len(vals)==len(columns):parsed[int(vals[0])]=dict(zip(columns,vals))
 assert parsed,(header,section)
 for i,entry in enumerate(order,1):
  representative=next(j+1 for j,ss in enumerate(splits)if ss==splits[i-1]);test_index=mapping[i-1]['test_index'];row=parsed[test_index];assert mapping[i-1]['representative_original_index']==representative
  out={'scenario':scenario,'tree_index':i,'test_index':test_index,'candidate':entry['name'],'duplicate_of':representative if representative!=i else'','logL':row['logL'],'deltaL':row['deltaL'],'bp_RELL':row['bp-RELL'],'p_KH':row['p-KH'],'p_SH':row['p-SH'],'c_ELW':row['c-ELW'],'p_AU':row['p-AU'],'interpretation':'conditional candidate-topology test; non-rejection is not clade confirmation'};tests.append(out)
for name,rows in [('AU_tests.csv',tests),('Candidate_topology_membership.csv',members)]:
 with(P/'results'/name).open('w')as f:w=csv.DictWriter(f,fieldnames=list(rows[0]));w.writeheader();w.writerows(rows)
print(json.dumps(tests,indent=2))
```
