## Supplementary material for "From corals to humans: the ancient origins of mucus?": Mucin data: compare_core_order.py

```
"""Describe selected iMucB VWD/C8/TIL order from unchanged accepted profile intervals."""
from pathlib import Path
import argparse,csv,json,hashlib
ap=argparse.ArgumentParser();ap.add_argument('--package',type=Path,default=Path(__file__).resolve().parent);a=ap.parse_args();P=a.package
ann=list(csv.DictReader((P/'inputs/Current_tip_assignments.csv').open()));hits=list(csv.DictReader((P/'inputs/S9_Figure_mapping.csv').open()));fragments={r['identifier']:r for r in csv.DictReader((P/'inputs/Alignment_fragment_source_mapping.csv').open())if r['analysis']=='2'};out=[]
for r in ann:
 if not r['type'].startswith('iMucB'):continue
 hh=[h for h in hits if h['Protein identifier']==r['identifier']]
 pick=lambda k:sorted([h for h in hh if h['Display category']==k],key=lambda h:int(h['Start (aa)']))
 vs,cs,ts=pick('VWD'),pick('C8'),pick('TIL');assert len(vs)==len(cs)==3
 ordered=sorted(vs+cs,key=lambda h:int(h['Start (aa)']));assert [h['Display category']for h in ordered]==['VWD','C8']*3
 assert all(int(a['End (aa)'])<int(b['Start (aa)'])for a,b in zip(ordered,ordered[1:])),r['identifier']
 regions=[]
 for i,c in enumerate(cs):
  start=int(c['End (aa)']);end=int(vs[i+1]['Start (aa)'])if i<2 else 10**9
  regs=sorted((int(h['Start (aa)']),int(h['End (aa)']))for h in ts if start<int(h['Start (aa)'])<end)
  # Overlapping calls are regions, not separate domains.
  merged=[]
  for l,u in regs:
   if merged and l<=merged[-1][1]:merged[-1][1]=max(merged[-1][1],u)
   else:merged.append([l,u])
  regions.append(merged)
 pre=(len(regions[0])==1 and len(regions[1])==2);post=regions[2];gap=post[0][0]-int(cs[2]['End (aa)'])-1 if post else''
 between=[f"{h['Model']} {h['Start (aa)']}-{h['End (aa)']}"for h in hh if post and int(cs[2]['End (aa)'])<int(h['Start (aa)'])<post[0][0]]
 out.append({'identifier':r['identifier'],'species':r['species'],'type':r['type'],'record_completeness':r['completeness'],'VWD_calls':3,'C8_calls':3,'TIL_regions_between_C8_1_and_VWD_2':len(regions[0]),'TIL_regions_between_C8_2_and_VWD_3':len(regions[1]),'TIL_regions_anywhere_after_C8_3':len(post),'first_two_selected_order_matches':pre,'full_selected_order_present_ignoring_gaps_other_models':pre and bool(post),'first_TIL_after_C8_3_start':post[0][0]if post else'','C8_3_end':int(cs[2]['End (aa)']),'intervening_residues':gap,'intervening_accepted_models':'; '.join(between),'all_TIL_region_coordinates':json.dumps(regions),'scope':'Selected profile order only; later TILs are not automatically assigned to the third VWD assembly. No domain calls changed.'})
 fragment_end=int(fragments[r['identifier']]['full_sequence_end']);down=pick('LDLRA')+pick('F5/8');assert all(int(h['Start (aa)'])>fragment_end for h in down)
 out[-1].update({'aligned_fragment_end':fragment_end,'LDLRA_F5_8_intervals':'; '.join(f"{h['Model']} {h['Start (aa)']}-{h['End (aa)']}"for h in sorted(down,key=lambda h:int(h['Start (aa)']))),'LDLRA_F5_8_intervals_n':len(down),'LDLRA_F5_8_overlap_aligned_fragment_n':0})
assert len(out)==16 and sum(r['first_two_selected_order_matches']for r in out)==14 and sum(r['full_selected_order_present_ignoring_gaps_other_models']for r in out)==12
with(P/'results/iMucB_selected_core_order.csv').open('w')as f:w=csv.DictWriter(f,fieldnames=list(out[0]));w.writeheader();w.writerows(out)
selected=[r for r in out if r['full_selected_order_present_ignoring_gaps_other_models']]
short=[r for r in selected if r['intervening_residues']in [2,10]];long=[r for r in selected if r['intervening_residues']not in [2,10]]
summary={'source_sha256':hashlib.sha256((P/'inputs/S9_Figure_mapping.csv').read_bytes()).hexdigest(),'all_records':16,'three_VWD_C8_pairs':16,'first_two_region_selected_order':14,'selected_order_with_a_later_TIL':12,'observed_short_gap_records':[r['identifier']for r in short],'observed_short_gap_residues':sorted(set(r['intervening_residues']for r in short)),'other_selected_order_records':[r['identifier']for r in long],'other_gaps_min_max':[min(r['intervening_residues']for r in long),max(r['intervening_residues']for r in long)],'interpretation':'The two observed gap ranges are descriptive, not a validated domain-assignment cutoff. An accepted TIL hundreds of residues after C8 does not establish that it belongs to the third VWD assembly. Human comparators are selected published/reference schematics, not uniformly reannotated human sequences.'}
(P/'results/iMucB_selected_core_order_summary.json').write_text(json.dumps(summary,indent=2)+'\n');print(json.dumps(summary,indent=2))
```
