## Supplementary material for "From corals to humans: the ancient origins of mucus?": Mucin data: README.txt

The two initial provenance-sensitivity IQ-TREE launches exited before inference because alignment writing had not finished. They were repeated after the alignment job completed and its residue-preservation check passed. No failed result contributes to the analysis.
