## Supplementary material for "From corals to humans: the ancient origins of mucus?": Mucin data: einsi_occupancy80_tree.pdf

### Cnidarian conserved-region sequence tree

S19 · einsi occupancy80 · WAG+R5 · 33 records · 672 alignment columns

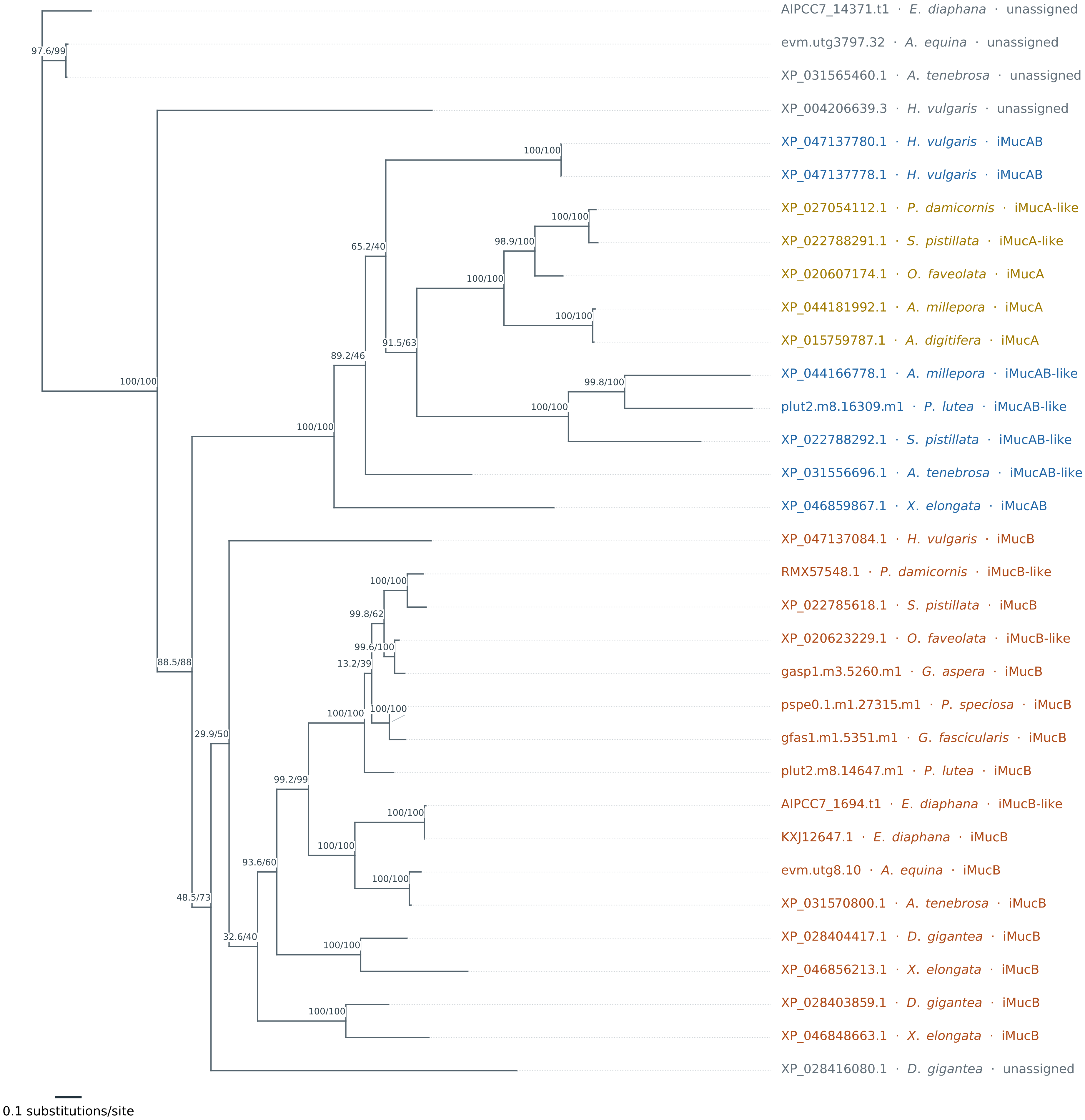


Branch values: SH-aLRT / UFBoot2 with BNNI (%), 1000 replicates each. Branch lengths are unchanged.

Unrooted inference; the displayed root is a layout choice. Tip colours show fixed category assignments, not inferred clades.

Original main-figure NJ results are preserved separately. Full tip crosswalk, commands and outputs accompany this figure.
