## Supplementary material for "From corals to humans: the ancient origins of mucus?": Mucin data: S19_Group_support.pdf

### Group support after independent realignment

Supplementary Data S19 | Exact unrooted branch membership | SH-aLRT / UFBoot2 with BNNI (%)

| | iMucA<br>5 records | Anthozoan B core<br>11 / 10 records* | Original iMucB<br>12 / 11 records* | Expanded iMucB<br>16 / 15 records* | A + AB<br>12 records | iMucAB<br>7 records |
|---|---|---|---|---|---|---|
| E-INS-i · all columns<br>n = 33 · 1088 columns · WAG+R5 | **100 / 100** | **99.2 / 98** | No split | 36.3 / 59 | **100 / 100** | No split |
| E-INS-i · ≥80% occupancy<br>n = 33 · 672 columns · WAG+R5 | **100 / 100** | **99.2 / 99** | No split | 29.9 / 50 | **100 / 100** | No split |
| L-INS-i · all columns<br>n = 33 · 1087 columns · WAG+R5 | **100 / 100** | **98.6 / 98** | No split | 29.5 / 61 | **100 / 100** | No split |
| L-INS-i · ≥80% occupancy<br>n = 33 · 671 columns · WAG+R5 | **100 / 100** | **97.6 / 99** | No split | 43.2 / 61 | **100 / 100** | No split |
| E-INS-i · profile mixture<br>n = 33 · 1088 columns · LG+C20+F+G4 | **100 / 100** | **97.3 / 97** | No split | No split | **100 / 100** | No split |
| E-INS-i · AIP records excluded<br>n = 31 · 1084 columns · WAG+I+R3 | **100 / 100** | **98.1 / 99** | No split | 28 / 57 | **100 / 100** | No split |
| E-INS-i · AIP excluded · ≥80%<br>n = 31 · 672 columns · WAG+R5 | **100 / 100** | **99.2 / 100** | No split | 65.6 / 59 | **100 / 100** | No split |

SH-aLRT ≥80 and UFBoot2 ≥95

Exact group recovered; lower support

Target group not an exclusive branch

* AIP exclusion removes AIPCC7_1694.t1 from B targets and the unassigned AIPCC7_14371.t1 from the dataset.

Categories are fixed across runs. These are sensitivity analyses of shared sequences, not independent biological replications.

Original NJ trees and S15 results remain unchanged. “No split” does not mean the proteins are unrelated.
