## Supplementary material for "From corals to humans: the ancient origins of mucus?": Mucin data: check_repeat_alignment.py

```
from pathlib import Path
from Bio import SeqIO
import csv,re,json,shutil
R=Path.cwd();P=R/'output/boundary_followup/S19_Alignment_and_Boundary_Tests';src=R/'working/pts_revision/research_data/Tables/S15_Alignment_fragment_source_mapping.csv';shutil.copy2(src,P/'inputs/Alignment_fragment_source_mapping.csv')
mapr={r['tip']:r for r in csv.DictReader(src.open())if r['analysis']=='2'};ann={r['tip']:r for r in csv.DictReader((P/'inputs/Current_tip_assignments.csv').open())};summary=[]
for an in ['einsi','linsi','einsi_no_AIP']:
 aln=list(SeqIO.parse(P/'alignments'/an/'full.fasta','fasta'));states={};residue_rows=[]
 for rec in aln:
  r=mapr[rec.id];start=int(r['full_sequence_start']);end=int(r['full_sequence_end']);omit={int(x)for x in r['omitted_X_positions'].split(';')if x};positions=[p for p in range(start,end+1)if p not in omit];assert len(positions)==len(str(rec.seq).replace('-',''))
  domains=[(int(a),int(b))for a,b in re.findall(r'VWD (\d+)-(\d+)',ann[rec.id]['ordered_VWD_C8_TIL'])];calls=[];k=0
  for col,aa in enumerate(str(rec.seq),1):
   if aa=='-':calls.append(0);continue
   pos=positions[k];k+=1;ds=[i+1 for i,(a,b)in enumerate(domains)if a<=pos<=b];assert len(ds)<=1;v=ds[0]if ds else 0;calls.append(v);residue_rows.append({'tip':rec.id,'identifier':ann[rec.id]['identifier'],'alignment_column_1based':col,'full_sequence_position_1based':pos,'residue':aa,'accepted_VWD_ordinal':v if v else ''})
  states[rec.id]=calls
 rows=[]
 for c in range(len(aln[0])):
  d={i:[t for t,seq in states.items()if seq[c]==i]for i in [1,2,3]};rows.append({'column':c+1,'VWD1_n':len(d[1]),'VWD2_n':len(d[2]),'VWD3_n':len(d[3]),'VWD1_tips':';'.join(d[1]),'VWD2_tips':';'.join(d[2]),'VWD3_tips':';'.join(d[3])})
 for name,data in [('domain_column_positions.csv',rows),('residue_coordinates.csv',residue_rows)]:
  with(P/'alignments'/an/name).open('w')as f:w=csv.DictWriter(f,fieldnames=list(data[0]));w.writeheader();w.writerows(data)
 conflicts=[r for r in rows if sum(r[k]>0 for k in ['VWD1_n','VWD2_n','VWD3_n'])>1]
 summary.append({'alignment':an,'columns':len(aln[0]),'columns_with_different_accepted_VWD_ordinals':len(conflicts),'max_minor_ordinal_count':max([min(x for x in [r['VWD1_n'],r['VWD2_n'],r['VWD3_n']]if x)for r in conflicts],default=0),'note':'Ordinal positions follow accepted profile calls; this detects gross repeat mixing but does not establish residue-level homology or compensate for missing profile calls.'})
(P/'results/Repeat_position_audit.json').write_text(json.dumps(summary,indent=2)+'\n');print(json.dumps(summary,indent=2))
```
