## Supplementary material for "From corals to humans: the ancient origins of mucus?": Mucin data: deduplicate_au.py

```
"""Collapse exactly identical unrooted candidate topologies before AU resampling."""
from pathlib import Path
import re,ast,json,argparse,shutil,subprocess,time
from datetime import datetime,timezone
ap=argparse.ArgumentParser();ap.add_argument('--package',type=Path,required=True);a=ap.parse_args();P=a.package.resolve()
source=(Path(__file__).parent/'verify_archived.py').read_text();fn=next(x for x in ast.parse(source).body if isinstance(x,ast.FunctionDef)and x.name=='parse');scope={'re':re};exec(compile(ast.Module(body=[fn],type_ignores=[]),'parse','exec'),scope);parse=scope['parse']
plan={'created_utc':datetime.now(timezone.utc).isoformat(),'reason':'Post-run exact split comparison found unconstrained and B16-constrained candidates topologically identical, although IQ-TREE evaluated both with numerically different branch lengths. Collapse identical unrooted topologies before final AU resampling. Retain initial outputs and all constrained searches; no candidate group or tree topology is edited.','rule':'Retain the first representative of each exact unrooted split set, preserving the original candidate order. Map every original candidate to its representative AU row. Same selected model, seed and 10000 RELL replicates.'}
(P/'topology_tests/duplicate_handling_amendment.json').write_text(json.dumps(plan,indent=2)+'\n')
for scenario in ['einsi_full','einsi_occupancy80']:
 D=P/'topology_tests'/scenario;order=json.loads((D/'candidate_tree_order.json').read_text());seen=[];mapping=[];unique=[]
 for i,r in enumerate(order,1):
  txt=(P/r['path']).read_text().strip();root,nodes=parse(txt);alltips=root['tips'];ss=frozenset(min(tuple(sorted(n['tips'])),tuple(sorted(alltips-n['tips'])),key=lambda v:(len(v),v))for n in nodes if n is not root)
  if ss not in seen:seen.append(ss);unique.append(txt+'\n')
  j=seen.index(ss)+1;mapping.append({'original_index':i,'candidate':r['name'],'test_index':j,'representative_original_index':next((m['original_index']for m in mapping if m['test_index']==j),i)})
 assert len(unique)==2 and mapping[1]['test_index']==1 and mapping[2]['test_index']==2
 shutil.copy2(D/'candidate_trees.nwk',D/'candidate_trees_with_duplicate.nwk');(D/'candidate_trees.nwk').write_text(''.join(unique));(D/'unique_candidate_mapping.json').write_text(json.dumps(mapping,indent=2)+'\n')
 old=D/'au';backup=D/'au_initial_with_duplicate_candidate';assert not backup.exists();old.rename(backup);old.mkdir()
 cmd=json.loads((backup/'command.json').read_text());(old/'command.json').write_text(json.dumps(cmd,indent=2)+'\n');start=time.time()
 with(old/'console.txt').open('w')as f:r=subprocess.run(cmd,stdout=f,stderr=subprocess.STDOUT)
 (old/'execution.json').write_text(json.dumps({'returncode':r.returncode,'wall_seconds':round(time.time()-start,2)}));assert r.returncode==0;print(scenario,'complete',flush=True)
```
