## Supplementary material for "From corals to humans: the ancient origins of mucus?": Mucin data: prepare_followup.py

```
from pathlib import Path
from datetime import datetime,timezone
from Bio import SeqIO
import json,csv,hashlib,shutil,subprocess,platform
R=Path(__file__).resolve().parents[2];P=R/'output/boundary_followup/S19_Alignment_and_Boundary_Tests';P.mkdir(parents=True,exist_ok=True)
for d in ['inputs','alignments','runs','topology_tests','results']: (P/d).mkdir(exist_ok=True)
src=R/'output/scientific_checks/S15_Phylogenetic_Robustness/inputs/tree2_full.fasta'
recs=list(SeqIO.parse(src,'fasta'));assert len(recs)==35
excluded={'T2_034','T2_035'};keep=[r for r in recs if r.id not in excluded];assert len(keep)==33
unaligned=P/'inputs/cnidaria33_unaligned.fasta'
unaligned.write_text(''.join('>'+r.id+'\n'+str(r.seq).replace('-','')+'\n' for r in keep))
shutil.copy2(src,P/'inputs/original_tree2_aligned.fasta')
rows=list(csv.DictReader((R/'working/pts_revision/research_data/Tables/S15_Group_support_summary.csv').open()))
groups={r['target_group']:r['target_tips'].split(';') for r in rows if r['scenario']=='tree2_full'}
# The original B membership adds Hydra B to the archived 11-record anthozoan core.
print('groups',groups)
(P/'inputs/target_groups.json').write_text(json.dumps(groups,indent=2)+'\n')
mafft=R/'working/boundary_followup/software/mafft-linux64/mafft.bat';iq=R/'working/scientific_checks/software/iqtree-2.4.0-Linux-intel/bin/iqtree2'
plan={
 'created_utc':datetime.now(timezone.utc).isoformat(),'display_date':'19 November 2026',
 'question':'Does the expanded 16-record iMucB set form a consistently supported unrooted sequence group after independent realignment? If not, is that boundary contradicted or unresolved under the tested model/alignment?',
 'status':'Prespecified before any new alignment or inference results were inspected.',
 'scope':'33 cnidarian archived N-terminal fragments; both designated choanoflagellate outgroups excluded because S15 showed unstable outgroup placement. No biological sequence, domain annotation or original S1–S18 file is changed.',
 'input_derivation':'Remove alignment gaps from S15 tree2_full input; retain every other residue, including the documented historical omission of three X residues in KXJ12647.1. Keep both Hydra AB isoform records; their relationship was tested separately in S15.',
 'source_sha256':hashlib.sha256(src.read_bytes()).hexdigest(),'unaligned_sha256':hashlib.sha256(unaligned.read_bytes()).hexdigest(),
 'alignments':[{'name':'einsi','flags':['--amino','--genafpair','--maxiterate','1000','--thread','2']},{'name':'linsi','flags':['--amino','--localpair','--maxiterate','1000','--thread','2']}],
 'filter':'For each alignment analyse full columns and columns with at least 80% standard-amino-acid occupancy (ceil(0.8*33)=27). Preserve a column crosswalk. No outcome-based trimming.',
 'ml_scenarios':[{'name':f'{al}_{f}','alignment':al,'filter':f,'model':'MFP'} for al in ['einsi','linsi'] for f in ['full','occupancy80']]+[{'name':'einsi_full_C20','alignment':'einsi','filter':'full','model':'LG+C20+F+G4'}],
 'model_selection':'For MFP: ModelFinder Plus, nuclear amino-acid matrices, BIC, default frequency/rate candidates. Fixed LG+C20+F+G4 is an additional across-site mixture sensitivity analysis, not a test of all forms of compositional heterogeneity.',
 'support':'1000 UFBoot2 replicates with BNNI; 1000 SH-aLRT replicates; unrooted branch membership on both sides.',
 'topology_tests':'For E-INS-i full and occupancy80, optimise unconstrained and B16-constrained trees under each selected model. Also assess the original 12-record B set as a separate constraint if its target list can be mapped exactly. Compare the candidate trees with 10000 RELL replicates and AU tests, reporting every result. Identical topologies may be omitted by IQ-TREE and must be reported as duplicates.',
 'interpretation':'High branch support is descriptively SH-aLRT>=80 and UFBoot2>=95. A constraint with AU p<0.05 is rejected only conditional on the tested alignment/model/candidate set; non-rejection is not confirmation. Discordance remains reported. Category names are not reassigned to improve support.',
 'seed':20261119,'threads_per_run':2,
 'software':{'MAFFT':subprocess.run([str(mafft),'--version'],capture_output=True,text=True).stdout+subprocess.run([str(mafft),'--version'],capture_output=True,text=True).stderr,'IQTREE':subprocess.run([str(iq),'--version'],capture_output=True,text=True).stdout,'platform':platform.platform()},
 'mafft_download':json.loads((R/'working/boundary_followup/software/source.json').read_text()),
 'iqtree_executable_sha256':hashlib.sha256(iq.read_bytes()).hexdigest(),
 'limits':'This does not add independent taxon sampling, validate exact folded domain counts or resolve source annotation release provenance. Original figures remain original NJ results; new trees must be supplied as S19.'}
(P/'analysis_plan.json').write_text(json.dumps(plan,indent=2)+'\n')
print('Wrote prespecified plan and unchanged 33-record unaligned input.')
```
