## Supplementary material for "From corals to humans: the ancient origins of mucus?": Mucin data: provenance_sensitivity.py

```
from pathlib import Path
from Bio import SeqIO
import json,datetime,subprocess,hashlib,time,math,csv
R=Path.cwd();P=R/'output/boundary_followup/S19_Alignment_and_Boundary_Tests';M=R/'working/boundary_followup/software/mafft-linux64/mafft.bat'
plan={'created_utc':datetime.datetime.now(datetime.timezone.utc).isoformat(),'reason':'Test whether principal groups depend on the two records with unresolved source annotation releases; planned before inspecting new tree results. This does not resolve their provenance.','removed':{'T2_001':'AIPCC7_14371.t1','T2_022':'AIPCC7_1694.t1'},'alignment':'MAFFT E-INS-i, same flags as main plan','filter':'full and >=80% standard-amino-acid occupancy (ceil(0.8*31)=25)','ml':'MFP nuclear amino-acid models, BIC, 1000 UFBoot2 with BNNI and 1000 SH-aLRT, seed 20261119, 2 threads','scenarios':[{'name':'einsi_no_AIP_full','alignment':'einsi_no_AIP','filter':'full','model':'MFP'},{'name':'einsi_no_AIP_occupancy80','alignment':'einsi_no_AIP','filter':'occupancy80','model':'MFP'}],'interpretation':'Evaluate each predefined target after removing the two specified tips, not the original target count; retain all other assignments and report every outcome. No new family assignments or change to original trees.'}
(P/'analysis_plan_provenance_sensitivity.json').write_text(json.dumps(plan,indent=2)+'\n')
records=[r for r in SeqIO.parse(P/'inputs/cnidaria33_unaligned.fasta','fasta') if r.id not in plan['removed']];assert len(records)==31
SeqIO.write(records,P/'inputs/cnidaria31_no_AIP_unaligned.fasta','fasta');D=P/'alignments/einsi_no_AIP';D.mkdir(exist_ok=True)
cmd=[str(M),'--amino','--genafpair','--maxiterate','1000','--thread','2',str(P/'inputs/cnidaria31_no_AIP_unaligned.fasta')];(D/'command.json').write_text(json.dumps(cmd,indent=2));t=time.time()
with (D/'full.fasta').open('w')as out,(D/'stderr.txt').open('w')as err:r=subprocess.run(cmd,stdout=out,stderr=err)
assert r.returncode==0
aln=list(SeqIO.parse(D/'full.fasta','fasta'));ori={r.id:str(r.seq)for r in records};assert {r.id:str(r.seq).replace('-','')for r in aln}==ori
n=len(aln[0]);standard=set('ACDEFGHIKLMNPQRSTVWY');cols=[];keep=[]
for i in range(n):
 count=sum(str(r.seq[i])in standard for r in aln)
 if count>=25:keep.append(i)
 cols.append({'full_column_1based':i+1,'n_standard_aa':count,'occupancy':count/31,'filtered_column_1based':len(keep)if i in keep else ''})
with(D/'column_crosswalk.csv').open('w')as f:w=csv.DictWriter(f,fieldnames=list(cols[0]));w.writeheader();w.writerows(cols)
for r in aln:r.seq=__import__('Bio.Seq',fromlist=['Seq']).Seq(''.join(str(r.seq)[i]for i in keep))
SeqIO.write(aln,D/'occupancy80.fasta','fasta')
(D/'execution.json').write_text(json.dumps({'returncode':0,'wall_seconds':time.time()-t,'sequences':31,'columns':n,'filtered_columns':len(keep),'original_residues_preserved':True,'sha256':{f:hashlib.sha256((D/f).read_bytes()).hexdigest()for f in ['full.fasta','occupancy80.fasta']}},indent=2))
print(n,len(keep))
```
