## Supplementary material for "From corals to humans: the ancient origins of mucus?": Mucin data: resume_mixture.py

```
from pathlib import Path
import subprocess,json,time
from datetime import datetime,timezone
P=Path('output/boundary_followup/S19_Alignment_and_Boundary_Tests').resolve();D=P/'runs/einsi_full_C20';cmd=json.loads((D/'command.json').read_text());old=cmd.copy();cmd[cmd.index('-nt')+1]='8';(D/'command.json').write_text(json.dumps(cmd,indent=2)+'\n')
record={'created_utc':datetime.now(timezone.utc).isoformat(),'reason':'Other analyses finished, freeing CPUs. Interrupted the running C20 process with Ctrl-C and resumed its unchanged IQ-TREE checkpoint using eight rather than two threads. No model, alignment, seed, search stopping rule or bootstrap setting was changed.','original_command':old,'resumed_command':cmd,'checkpoint_handling':'Unmodified .ckp.gz retained; original command, log and checkpoint snapshot retained in execution_records/C20_before_thread_adjustment.','reproducibility':'The portable rerun uses eight threads from the start; stochastic/platform and thread differences can change numerical results. The archived completed tree and raw outputs are authoritative.'};
if not (P/'execution_records/C20_thread_adjustment.json').exists():(P/'execution_records/C20_thread_adjustment.json').write_text(json.dumps(record,indent=2)+'\n')
start=time.time()
with(D/'console.txt').open('a')as f:
 f.write('\nRESUMING FROM UNMODIFIED CHECKPOINT WITH EIGHT THREADS\n');f.flush();r=subprocess.run(cmd,stdout=f,stderr=subprocess.STDOUT)
out={'scenario':'einsi_full_C20','returncode':r.returncode,'resumed_wall_seconds':round(time.time()-start,2),'threads_initial':2,'threads_after_checkpoint_resume':8,'interruption_record':'execution_records/C20_thread_adjustment.json'};(D/'execution.json').write_text(json.dumps(out,indent=2)+'\n');print(json.dumps(out));assert r.returncode==0
```
