## Supplementary material for "From corals to humans: the ancient origins of mucus?": Mucin data: run_alignments.py

```
from pathlib import Path
from Bio import SeqIO
from concurrent.futures import ThreadPoolExecutor
import json,subprocess,time,hashlib,csv
R=Path(__file__).resolve().parents[2];P=R/'output/boundary_followup/S19_Alignment_and_Boundary_Tests';plan=json.loads((P/'analysis_plan.json').read_text());exe=R/'working/boundary_followup/software/mafft-linux64/mafft.bat'
original={r.id:str(r.seq) for r in SeqIO.parse(P/'inputs/cnidaria33_unaligned.fasta','fasta')};AA=set('ACDEFGHIKLMNPQRSTVWY')
def run(a):
 name=a['name'];out=P/'alignments'/name;out.mkdir(exist_ok=True)
 cmd=[str(exe)]+a['flags']+[str(P/'inputs/cnidaria33_unaligned.fasta')]
 (out/'command.json').write_text(json.dumps(cmd,indent=2)+'\n');t=time.time()
 with (out/'full.fasta').open('w') as f,(out/'stderr.txt').open('w') as err:r=subprocess.run(cmd,stdout=f,stderr=err)
 assert r.returncode==0,(name,r.returncode)
 seqs=list(SeqIO.parse(out/'full.fasta','fasta'));assert len(seqs)==33 and {x.id for x in seqs}==set(original)
 L=len(seqs[0]);assert all(len(x)==L for x in seqs)
 assert all(str(x.seq).replace('-','')==original[x.id] for x in seqs)
 keep=[i for i in range(L) if sum(str(s.seq[i]) in AA for s in seqs)>=27]
 (out/'occupancy80.fasta').write_text(''.join('>'+s.id+'\n'+''.join(str(s.seq[i]) for i in keep)+'\n' for s in seqs))
 with (out/'column_crosswalk.csv').open('w') as f:
  w=csv.writer(f);w.writerow(['full_column_1based','standard_amino_acids','occupancy_fraction','filtered_column_1based'])
  lookup={v:i+1 for i,v in enumerate(keep)}
  for i in range(L):
   n=sum(str(s.seq[i]) in AA for s in seqs);w.writerow([i+1,n,round(n/33,6),lookup.get(i,'')])
 d={'alignment':name,'returncode':r.returncode,'wall_seconds':round(time.time()-t,2),'sequences':33,'columns':L,'filtered_columns':len(keep),'original_residues_preserved':True,'sha256':{n:hashlib.sha256((out/n).read_bytes()).hexdigest() for n in ['full.fasta','occupancy80.fasta']}}
 (out/'execution.json').write_text(json.dumps(d,indent=2)+'\n');print(json.dumps(d),flush=True);return d
with ThreadPoolExecutor(max_workers=2) as pool:results=list(pool.map(run,plan['alignments']))
(P/'results/alignment_summary.json').write_text(json.dumps(results,indent=2)+'\n')
```
