## Supplementary material for "From corals to humans: the ancient origins of mucus?": Mucin data: run_ml.py

```
from pathlib import Path
import argparse,json,subprocess,concurrent.futures,time
ap=argparse.ArgumentParser();ap.add_argument('--package',type=Path,required=True);ap.add_argument('--iqtree',type=Path,required=True);ap.add_argument('--jobs',type=int,default=4);ap.add_argument('--extra',action='store_true');args=ap.parse_args();P=args.package.resolve();plan=json.loads((P/'analysis_plan.json').read_text())
if args.extra:plan['ml_scenarios']=json.loads((P/'analysis_plan_provenance_sensitivity.json').read_text())['scenarios']
def run(s):
 d=P/'runs'/s['name'];d.mkdir(exist_ok=True,parents=True)
 if (d/'execution.json').exists():(d/'execution.json').unlink()
 cmd=[str(args.iqtree.resolve()),'-s',str(P/'alignments'/s['alignment']/(s['filter']+'.fasta')),'-m',s['model']]
 if s['model']=='MFP':cmd+=['-msub','nuclear']
 cmd+=['-B','1000','-bnni','-alrt','1000','-seed',str(plan['seed']),'-nt',str(plan['threads_per_run']),'-wbtl','-pre',str(d/s['name'])]
 (d/'command.json').write_text(json.dumps(cmd,indent=2)+'\n');start=time.time()
 with (d/'console.txt').open('w') as f:r=subprocess.run(cmd,stdout=f,stderr=subprocess.STDOUT)
 out={'scenario':s['name'],'returncode':r.returncode,'wall_seconds':round(time.time()-start,2)}
 (d/'execution.json').write_text(json.dumps(out,indent=2)+'\n');print(json.dumps(out),flush=True);return out
with concurrent.futures.ThreadPoolExecutor(max_workers=args.jobs) as ex:results=list(ex.map(run,plan['ml_scenarios']))
(P/('results/ML_execution_summary_extra.json' if args.extra else 'results/ML_execution_summary.json')).write_text(json.dumps(results,indent=2)+'\n');assert all(x['returncode']==0 for x in results),results
```
