## Supplementary material for "From corals to humans: the ancient origins of mucus?": Mucin data: run_topology_tests.py

```
from pathlib import Path
import json,subprocess,concurrent.futures,time,re,csv
P=Path('output/boundary_followup/S19_Alignment_and_Boundary_Tests').resolve();IQ=Path('working/scientific_checks/software/iqtree-2.4.0-Linux-intel/bin/iqtree2').resolve();groups=json.loads((P/'inputs/target_groups.json').read_text());ann=list(csv.DictReader((P/'inputs/Current_tip_assignments.csv').open()));tips={r['tip']for r in ann};root=P/'topology_tests'
for key in ['iMucB','original_iMucB_12']:
 assert set(groups[key])<=tips
 (root/(key+'_constraint.nwk')).write_text('('+','.join(sorted(tips-set(groups[key])))+',('+','.join(sorted(groups[key]))+'));\n')
def execute(d,cmd):
 d.mkdir(parents=True,exist_ok=True);(d/'command.json').write_text(json.dumps(cmd,indent=2)+'\n');t=time.time()
 with(d/'console.txt').open('w')as f:r=subprocess.run(cmd,stdout=f,stderr=subprocess.STDOUT)
 result={'returncode':r.returncode,'wall_seconds':round(time.time()-t,2)};(d/'execution.json').write_text(json.dumps(result,indent=2)+'\n');print(str(d.relative_to(P)),result,flush=True);assert r.returncode==0;return result
# Each alignment's selected model is fixed for all candidate topologies.
def alignment_test(name):
 source=P/'runs'/name;full=source/(name+'.iqtree');report=''
 while not (source/'execution.json').exists():
  print('Waiting for completed',name,flush=True);time.sleep(30)
 assert json.loads((source/'execution.json').read_text())['returncode']==0
 log=(source/'console.txt').read_text();model=re.search(r'Best-fit model: (\S+) chosen according to BIC',log).group(1)
 aln=P/'alignments/einsi'/('full.fasta'if name.endswith('full')else'occupancy80.fasta');D=root/name;D.mkdir(exist_ok=True)
 candidates=[{'name':'unconstrained','path':str((source/(name+'.treefile')).relative_to(P))}]
 for group in ['iMucB','original_iMucB_12']:
  out=D/group;cmd=[str(IQ),'-s',str(aln),'-m',model,'-g',str(root/(group+'_constraint.nwk')),'-seed','20261119','-nt','2','-pre',str(out/group)]
  execute(out,cmd);candidates.append({'name':group+'_constrained','path':str((out/(group+'.treefile')).relative_to(P))})
 (D/'candidate_tree_order.json').write_text(json.dumps(candidates,indent=2)+'\n');(D/'candidate_trees.nwk').write_text(''.join((P/r['path']).read_text().strip()+'\n'for r in candidates))
 out=D/'au';cmd=[str(IQ),'-s',str(aln),'-m',model,'-z',str(D/'candidate_trees.nwk'),'-n','0','-zb','10000','-au','-wsl','-seed','20261119','-nt','2','-pre',str(out/'au')]
 execute(out,cmd)
with concurrent.futures.ThreadPoolExecutor(2)as ex:list(ex.map(alignment_test,['einsi_full','einsi_occupancy80']))
print('All topology tests complete.',flush=True)
```
