## Supplementary material for "From corals to humans: the ancient origins of mucus?": Mucin data: plot_support.py

```
from pathlib import Path
import csv,json
import matplotlib
matplotlib.use('Agg')
import matplotlib.pyplot as plt
from matplotlib.patches import Rectangle
import argparse
ap=argparse.ArgumentParser();ap.add_argument('--package',type=Path,default=Path('output/boundary_followup/S19_Alignment_and_Boundary_Tests'));args=ap.parse_args();P=args.package;O=P/'figures';O.mkdir(exist_ok=True)
rows=list(csv.DictReader((P/'results/Group_support_summary.csv').open()));m={(r['scenario'],r['group']):r for r in rows};d={r['scenario']:r for r in csv.DictReader((P/'results/Run_diagnostics.csv').open())}
sc=['einsi_full','einsi_occupancy80','linsi_full','linsi_occupancy80','einsi_full_C20','einsi_no_AIP_full','einsi_no_AIP_occupancy80'];names=['E-INS-i · all columns','E-INS-i · ≥80% occupancy','L-INS-i · all columns','L-INS-i · ≥80% occupancy','E-INS-i · profile mixture','E-INS-i · AIP records excluded','E-INS-i · AIP excluded · ≥80%']
groups=['iMucA','original_iMucB_anthozoan_subset','original_iMucB_12','iMucB','iMucA_plus_iMucAB','iMucAB'];labels=['iMucA\n5 records','Anthozoan B core\n11 / 10 records*','Original iMucB\n12 / 11 records*','Expanded iMucB\n16 / 15 records*','A + AB\n12 records','iMucAB\n7 records']
fig=plt.figure(figsize=(13,7.9),facecolor='white');ax=fig.add_axes([.30,.22,.67,.60]);ax.set_xlim(0,6);ax.set_ylim(0,7);ax.invert_yaxis();ax.axis('off');fmt=lambda x:('%g'%float(x))
colors={'high':'#d8e9df','low':'#f4e4bd','absent':'#e8ebef'}
for y,s in enumerate(sc):
 for x,g in enumerate(groups):
  r=m[s,g];present=r['exclusive_split']=='True';high=present and float(r['SH_aLRT'])>=80 and float(r['UFBoot2_BNNI'])>=95;fill=colors['high'if high else'low'if present else'absent'];ax.add_patch(Rectangle((x+.025,y+.035),.95,.93,facecolor=fill,edgecolor='white'))
  txt=fmt(r['SH_aLRT'])+' / '+fmt(r['UFBoot2_BNNI'])if present else'No split';ax.text(x+.5,y+.50,txt,ha='center',va='center',fontsize=10,color='#21323c',fontweight='bold'if high else'normal')
 ax.text(-.08,y+.40,names[y],ha='right',va='center',fontsize=10,color='#21323c');ax.text(-.08,y+.68,f"n = {d[s]['n_sequences']} · {d[s]['columns']} columns · {d[s]['model']}",ha='right',va='center',fontsize=8,color='#526773')
for x,l in enumerate(labels):ax.text(x+.5,-.15,l,ha='center',va='bottom',fontsize=10,fontweight='bold',color='#21323c')
fig.text(.04,.94,'Group support after independent realignment',fontsize=20,fontweight='bold',color='#21323c')
fig.text(.04,.90,'Supplementary Data S19  |  Exact unrooted branch membership  |  SH-aLRT / UFBoot2 with BNNI (%)',fontsize=10,color='#526773')
for i,(key,label)in enumerate([('high','SH-aLRT ≥80 and UFBoot2 ≥95'),('low','Exact group recovered; lower support'),('absent','Target group not an exclusive branch')]):
 x=.04+i*.32;fig.patches.append(Rectangle((x,.145),.016,.022,transform=fig.transFigure,facecolor=colors[key],edgecolor='none'));fig.text(x+.023,.149,label,fontsize=9,color='#21323c')
fig.text(.04,.102,'* AIP exclusion removes AIPCC7_1694.t1 from B targets and the unassigned AIPCC7_14371.t1 from the dataset.',fontsize=9,color='#526773')
fig.text(.04,.075,'Categories are fixed across runs. These are sensitivity analyses of shared sequences, not independent biological replications.',fontsize=9,color='#526773')
fig.text(.04,.048,'Original NJ trees and S15 results remain unchanged. “No split” does not mean the proteins are unrelated.',fontsize=9,color='#526773')
for ext in ['png','pdf','svg']:fig.savefig(O/('S19_Group_support.'+ext),dpi=350,facecolor='white')
plt.close(fig)
```
