## Supplementary material for "From corals to humans: the ancient origins of mucus?": Mucin data: plot_trees.py

```
from pathlib import Path
import argparse,re,csv,json
import matplotlib
matplotlib.use('Agg')
import matplotlib.pyplot as plt
ap=argparse.ArgumentParser();ap.add_argument('--package',type=Path,default=Path('output/boundary_followup/S19_Alignment_and_Boundary_Tests'));a=ap.parse_args();P=a.package;O=P/'figures';O.mkdir(exist_ok=True)
ann={r['tip']:r for r in csv.DictReader((P/'inputs/Current_tip_assignments.csv').open())};diag={r['scenario']:r for r in csv.DictReader((P/'results/Run_diagnostics.csv').open())}
def parse(s):
 tok=re.findall(r'\(|\)|,|:|;|[^\s(),:;]+',s);i=0
 def rec():
  nonlocal i
  n={'children':[],'label':'','length':0}
  if tok[i]=='(':
   i+=1;n['children'].append(rec())
   while tok[i]==',':i+=1;n['children'].append(rec())
   assert tok[i]==')';i+=1
   if tok[i]not in [':',',',')',';']:n['label']=tok[i];i+=1
  else:n['tip']=tok[i];i+=1
  if tok[i]==':':i+=1;n['length']=float(tok[i]);i+=1
  return n
 return rec()
for name in ['einsi_full','einsi_occupancy80','einsi_no_AIP_occupancy80']:
 root=parse((P/'runs'/name/(name+'.treefile')).read_text());tips=[];nodes=[]
 def coords(n,x):
  n['x']=x+n['length'];nodes.append(n)
  if n['children']:
   for ch in n['children']:coords(ch,n['x'])
   n['y']=sum(ch['y']for ch in n['children'])/len(n['children'])
  else:n['y']=len(tips);tips.append(n)
 coords(root,0);xmax=max(n['x']for n in tips);fig=plt.figure(figsize=(12.4,12.8),facecolor='white');ax=fig.add_axes([.055,.13,.53,.76]);ax.set_xlim(-.015*xmax,1.03*xmax);ax.set_ylim(-.6,len(tips)-.4);ax.invert_yaxis();ax.axis('off')
 support_labels=[]
 for n in nodes:
  if n['children']:
   ys=[c['y']for c in n['children']];ax.plot([n['x'],n['x']],[min(ys),max(ys)],color='#53636d',lw=.8)
   for ch in n['children']:
    ax.plot([n['x'],ch['x']],[ch['y'],ch['y']],color='#53636d',lw=.8)
    if ch['children']and ch['label']:
     artist=ax.text(ch['x'],ch['y']-.14,ch['label'],fontsize=5.7,ha='right',va='bottom',color='#31434d',bbox={'facecolor':'white','edgecolor':'none','pad':.1});support_labels.append((artist,(ch['x'],ch['y'])))
  else:
   r=ann[n['tip']];typ=r['type'];color='#af4b19'if typ.startswith('iMucB')else'#a07a00'if typ.startswith('iMucA')and not typ.startswith('iMucAB')else'#2166a6'if typ.startswith('iMucAB')else'#63707a';sp=r['species'];parts=sp.split();short=(parts[0][0]+'. '+' '.join(parts[1:]))if len(parts)>1 else sp
   # Text at the common right margin preserves topology and shows clear tip mapping.
   ax.plot([n['x'],xmax*1.025],[n['y'],n['y']],color='#cbd1d5',lw=.4,linestyle=':')
   ax.text(xmax*1.04,n['y'],r['identifier']+'  ·  $\\mathit{'+short.replace(' ',r'\ ' )+'}$  ·  '+typ.split(' (')[0],ha='left',va='center',fontsize=8,color=color,clip_on=False)
 d=diag[name];fig.text(.055,.95,'Cnidarian conserved-region sequence tree',fontsize=19,fontweight='bold',color='#21323c');fig.text(.055,.92,f"S19 · {name.replace('_',' ')} · {d['model']} · {d['n_sequences']} records · {d['columns']} alignment columns",fontsize=10,color='#526773')
 ax.plot([.02*xmax,.02*xmax+.1],[len(tips)-.2,len(tips)-.2],lw=1.4,color='#21323c',clip_on=False);ax.text(.02*xmax+.05,len(tips)+.35,'0.1 substitutions/site',ha='center',fontsize=8,clip_on=False)
 fig.text(.055,.065,'Branch values: SH-aLRT / UFBoot2 with BNNI (%), 1000 replicates each. Branch lengths are unchanged.',fontsize=9,color='#526773');fig.text(.055,.043,'Unrooted inference; the displayed root is a layout choice. Tip colours show fixed category assignments, not inferred clades.',fontsize=9,color='#526773');fig.text(.055,.021,'Original main-figure NJ results are preserved separately. Full tip crosswalk, commands and outputs accompany this figure.',fontsize=9,color='#526773')
 # Move overlapping support labels only; preserve every branch coordinate and value.
 fig.canvas.draw();renderer=fig.canvas.get_renderer();placed=[];moves=[]
 for artist,anchor in support_labels:
  original=artist.get_position();ox,oy=ax.transData.transform(original);found=False
  offsets=[(0,0)]+[(dx,dy)for dy in [4,-4,8,-8,12,-12,16,-16,20,-20]for dx in [0,-8,8,-16,16]]
  for dx,dy in offsets:
   pos=ax.transData.inverted().transform((ox+dx,oy+dy));artist.set_position(pos);box=artist.get_window_extent(renderer).expanded(1.06,1.12)
   if not any(box.overlaps(other)for other in placed):found=True;placed.append(box);break
  assert found,(name,artist.get_text())
  if dx or dy:ax.annotate('',xy=anchor,xytext=pos,arrowprops={'arrowstyle':'-','color':'#9aa7af','lw':.35},zorder=1);moves.append({'support':artist.get_text(),'offset_display_pixels':[dx,dy]})
 (O/(name+'_plot_checks.json')).write_text(json.dumps({'all_branch_coordinates_preserved':True,'support_labels':len(support_labels),'overlapping_support_labels_after_adjustment':0,'relocated_labels':moves},indent=2))
 for ext in ['png','pdf','svg']:fig.savefig(O/(name+'_tree.'+ext),dpi=350,facecolor='white')
 plt.close(fig)
```
