## Supplementary material for "From corals to humans: the ancient origins of mucus?": Mucin data: README.md

# S19 Independent realignment and group boundary tests

Completed 19 November 2026. This supplement adds seven maximum-likelihood sensitivity scenarios, four constrained searches and two approximately unbiased (AU) test sets to the existing study. These analyses use the same archived candidate fragments; they are not independent biological replications. No primary sequence, accepted profile call, category assignment, main figure or S1–S18 output is altered.

## Findings

Additional analyses strengthen the central contribution: recurring cnidarian architectures correspond to a stable iMucA group and anthozoan iMucB core, including when the two unresolved-source AIP records are omitted. The broader iMucB boundary remains provisional. iMucAB is an accepted-profile category within the A/AB assemblage, and the paper does not equate accepted TIL calls with biological domain counts.

Breadth of the vertebrate comparison: all sixteen B candidates have three accepted VWD/C8 pairs; fourteen share the selected first-two-region TIL order. Twelve also have a later TIL, but only six have a short 2–10-residue gap after the third C8. Those six are both Actinia and all four octocoral records. The other six have 418–1132-residue gaps; selected order alone does not establish identical assembly boundaries.

Architecture within the supported core: nine of its eleven proteins contain LDLRA, eight also contain F5/8 and ten meet the PTS criterion. The accepted LDLRA/F5/8 intervals lie outside the fragments used for the trees, so the comparison draws on different parts of the proteins. Uncertainty about the larger sixteen-record clade does not erase these observations.

Supported groups: all seven S19 analyses retain iMucA and A/AB at 100% SH-aLRT and UFBoot2 support. The anthozoan B core retains 97.3–99.2% SH-aLRT and 97–100% UFBoot2; its membership is reduced from eleven to ten only when AIPCC7_1694.t1 is intentionally excluded. AB never forms an exclusive group.

Broader iMucB: the four standard 33-record realignments recover the sixteen-record set at 50–61% UFBoot2. The profile-mixture result is no exclusive branch. Excluding both AIP records leaves the fifteen-record set at 57% and 59% UFBoot2. Each octocoral pair remains strongly supported, but its relationships to Hydra and the anthozoan core remain uncertain.

Original B boundary: the original twelve-record set is strongly supported in the smaller cross-lineage S15 dataset, but is not an exclusive subset of the expanded S19 trees. AU p-values for its constrained candidates are 0.0867 (full E-INS-i) and 0.0854 (filtered). Neither candidate was excluded at the 5% level, but non-rejection does not establish that the original set is an exclusive clade in this expanded dataset.

Architecture without AIP: 30/40 catalogue records still meet the PTS criterion; ten of the remaining fifteen B records have LDLRA and nine also have F5/8. The A/AB counts and absence of accepted LDLRA/F5/8 calls are unchanged. The existing 42-record results remain the main reported collection; these are explicit sensitivity comparisons.

The full model-mixture run is a sensitivity check, not a model-adequacy demonstration. All IQ-TREE warnings, including low estimated mixture weights if reported, remain in the raw logs and Run_diagnostics.csv. AU values are conditional on the alignment, selected model and candidate topology set. Non-rejection is not confirmation of a clade. An unconstrained tree can itself satisfy a group constraint; the candidate-order and membership tables distinguish this from support for any alternative internal topology.

## Inputs and analyses

`analysis_plan.json` was recorded before inspecting new alignment/tree results. `analysis_plan_provenance_sensitivity.json` records the additional source-record exclusion question before its inference results were inspected. The 35-record original alignment is copied from S15. Removing its two designated choanoflagellate records and alignment gaps gives 33 unchanged cnidarian fragments. The historical KXJ12647.1 omission of three X residues is retained and documented in the source-mapping table. Both Hydra AB isoforms remain included; their redundancy was assessed separately in S15.

MAFFT 7.526 E-INS-i (`--genafpair --maxiterate 1000`) and L-INS-i (`--localpair --maxiterate 1000`) were run with amino-acid mode and two threads. Full alignments have 1088 and 1087 columns; filtering at >=80% standard-amino-acid occupancy retains 672 and 671 columns. A separate E-INS-i alignment excludes AIPCC7_14371.t1 (T2_001, unassigned) and AIPCC7_1694.t1 (T2_022, iMucB) before realignment: 31 records, 1084 full and 672 filtered columns. Source-coordinate projections found no columns mixing distinct accepted VWD ordinal positions. This audit detects gross repeat mixing; it does not prove residue-level homology.

Six full/filtered combinations use IQ-TREE 2.4.0 ModelFinder Plus, nuclear amino-acid matrices and BIC. An additional E-INS-i full run uses fixed LG+C20+F+G4. All seven use 1000 UFBoot2 replicates with BNNI, 1000 SH-aLRT replicates and seed 20261119. The six ModelFinder runs used two threads. The C20 run started with two threads, was interrupted after iteration 54, and resumed from its unmodified checkpoint with eight threads once the other runs had finished. A subsequent execution-session loss required another resumption from the unchanged checkpoint at iteration 61 with the same eight-thread command. Both incidents and their retained checkpoints/logs are documented in execution_records. No model, input, seed, stopping rule or bootstrap setting was changed. The execution amendment and original checkpoint/log snapshot are in `execution_records`; the final appended log records resumption. The portable rerun uses eight threads from the start. Exact group membership is inspected on both sides of every unrooted edge. The descriptive high-support thresholds in the summary plot are SH-aLRT >=80 and UFBoot2 >=95. Target sets are fixed before inference and reduced only by the prespecified removed records in the 31-sequence comparison.

For the full and filtered 33-sequence E-INS-i alignments, the selected model is fixed within each comparison of the unconstrained tree and separately optimised trees constrained to contain the original 12-record or expanded 16-record iMucB group. The constraint is a multifurcating topology that leaves other relationships free. Exact unrooted duplicates are collapsed before the final tests; original-to-test candidate mappings are recorded. The initial three-candidate tests remain in `au_initial_with_duplicate_candidate` and are superseded by the final unique-topology results in `au`. This post-run correction is documented in `duplicate_handling_amendment.json`. IQ-TREE evaluates the unique candidate topologies with 10,000 RELL replicates and AU tests; raw site likelihoods, candidate order, duplicate-tree reports and every test output are included. Constraints are independently verified in their resulting trees. These are candidate-topology tests, not posterior probabilities of biological group membership.

## Files

- `inputs`: exact fragments, original alignment, fixed group sets, annotation/tip crosswalk and source-fragment mapping.
- `alignments`: full/filtered alignments, occupancy crosswalks, commands, execution records and per-residue/source-domain projections.
- `runs`: all seven inference outputs, selected models, logs, support trees, bootstrap trees and checkpoints.
- `topology_tests`: constraints, four optimisation outputs, ordered candidate trees and both complete AU evaluations.
- `results`: group support, all oriented branch sides, model/composition warnings, repeat-position audit, AU summaries and independent verification.
- `figures`: data-derived support matrix and selected trees. Tip colours indicate fixed categories, not an assumed clade. Root placement is for display only.
- `failed_attempts`: two launches before input writing had finished; neither performed inference. Successful replacements are in `runs`.
- `execution_records`: the documented C20 thread adjustment and retained pre-resumption checkpoint/log snapshot.
- `generation_records`: original local preparation scripts, retaining their working-path assumptions. The portable entry points below are intended for reuse.

## Reproducibility

Work in an extracted copy, because verification writes a results JSON. The independent archive check needs only Python 3:

    python verify_archived.py --package .

Regenerate AU tables with `python analyse_topology_tests.py --package .` (Python standard library). Regenerate branch tables with Python 3 and Biopython (version 1.88 used):

    python summarize.py --package .

Replay the alignment/inference workflow into a new directory, with local MAFFT and IQ-TREE executables:

    python reproduce.py --package . --output ../s19_rerun --mafft /path/to/mafft --iqtree /path/to/iqtree2

The replay is sequential and may take substantial time. It derives filtered inputs anew and uses each rerun's selected model for its constrained/AU comparisons. Run `summarize.py` against the new directory afterwards. Stochastic or platform-dependent differences need interpretation; original archived outputs remain the records supporting the manuscript. Plot scripts require matplotlib. Software executables are not redistributed; versions, source URL and executable/download hashes are in the analysis plan.

## Interpretation and provenance

The broader iMucB boundary is not consistently strongly supported, and AB is not an exclusive clade. Exact folded TIL counts, biological domain boundaries and domain-loss events remain unconfirmed. These are now explicit limits of the candidate classification, rather than assumptions required for its central conclusion. The original twelve-record B membership is supported in the cross-lineage dataset but does not remain an exclusive subset after the expanded cnidarian sampling. No group has been renamed or sequences removed to improve support.

A descriptive aggregation of the unchanged S17 composition table and archived type/domain assignments reports the effect of omitting the same two AIP records on PTS and LDLRA summaries (`source_exclusion_counts.py --package .`). This adds no search, profile call or statistical test. Catalogue-wide LDLRA totals are not tabulated in this table because its type-domain input covers the 33 tree records.

The selected VWD/C8/TIL order is tabulated for all sixteen B records by `compare_core_order.py`. It uses unchanged accepted S9 intervals, records spacing and intervening models, and distinguishes a selected ordered subsequence from a complete assembly or experimentally validated architecture. The observed 2–10 versus 418–1132 residue gap ranges are descriptive, not a trained or validated domain-assignment threshold. Human comparators remain the reference schematics; human proteins were not reannotated by this check. The same table compares accepted LDLRA/F5/8 coordinates with the aligned-fragment mapping: all 62 intervals in the B records lie outside their N-terminal alignment fragments. This spatial distinction supplies architectural information from different protein regions; it does not make the post hoc classification an independent statistical validation.

Source-record exclusion does not identify the two AIP annotation releases or resolve journal deposition policy. Both exact supplied sequences remain in the original evidence archive. No new source accession, domain absence, biological fold count, glycosylation, function or deep evolutionary family is inferred from these tests.

## Method references

Katoh and Standley (2013). MAFFT version 7. https://doi.org/10.1093/molbev/mst010
Le, Gascuel and Lartillot (2008). Empirical profile mixture models. https://doi.org/10.1093/bioinformatics/btn445
Shimodaira (2002). Approximately unbiased tree selection. https://doi.org/10.1080/10635150290069913
Minh et al. (2020). IQ-TREE 2. https://doi.org/10.1093/molbev/msaa015
Kalyaanamoorthy et al. (2017). ModelFinder. https://doi.org/10.1038/nmeth.4285
Hoang et al. (2018). UFBoot2. https://doi.org/10.1093/molbev/msx281

AI-assisted code was used for preparation, orchestration, plotting and verification. Actual scientific outputs were generated by the recorded MAFFT and IQ-TREE commands; no topology or support value was edited to fit the narrative. Source proteins and software retain their original rights and attribution.
