## Supplementary material for "From corals to humans: the ancient origins of mucus?": Mucin data: reproduce.py

```
"""Repeat archived S19 analysis commands into a new directory; never overwrite the archive."""
from pathlib import Path
import argparse,json,shutil,subprocess,csv,math,re,ast
ap=argparse.ArgumentParser();ap.add_argument('--package',type=Path,default=Path(__file__).resolve().parent);ap.add_argument('--output',type=Path,required=True);ap.add_argument('--mafft',type=Path,required=True);ap.add_argument('--iqtree',type=Path,required=True);args=ap.parse_args();P=args.package.resolve();O=args.output.resolve();assert not O.exists(),'Use a new output directory';O.mkdir(parents=True);shutil.copytree(P/'inputs',O/'inputs')
for n in ['analysis_plan.json','analysis_plan_provenance_sensitivity.json']:shutil.copy2(P/n,O/n)
source=(P/'verify_archived.py').read_text();fn=next(x for x in ast.parse(source).body if isinstance(x,ast.FunctionDef)and x.name=='parse');scope={'re':re};exec(compile(ast.Module(body=[fn],type_ignores=[]),'parse','exec'),scope);parse=scope['parse']
def translate(cmd):
 out=[]
 for i,x in enumerate(cmd):
  if i==0:out.append(str(args.mafft.resolve())if'mafft'in x.lower()else str(args.iqtree.resolve()));continue
  marker='S19_Alignment_and_Boundary_Tests/'
  out.append(str(O/x.split(marker,1)[1])if marker in x else x)
 return out
def run(rel,alignment=False):
 cmd=translate(json.loads((P/rel/'command.json').read_text()))
 if rel.startswith('topology_tests/'):
  scenario=rel.split('/')[1];log=(O/'runs'/scenario/'console.txt').read_text();model=re.search(r'Best-fit model: (\S+) chosen according to BIC',log).group(1);cmd[cmd.index('-m')+1]=model
 D=O/rel;D.mkdir(parents=True,exist_ok=True);(D/'command.json').write_text(json.dumps(cmd,indent=2))
 with(D/('full.fasta'if alignment else'console.txt')).open('w')as out,(D/'stderr.txt').open('w')as err:r=subprocess.run(cmd,stdout=out,stderr=err)
 assert r.returncode==0,(rel,r.returncode)
 (D/'execution.json').write_text(json.dumps({'returncode':r.returncode}))
def fasta(p):
 d={};k=None
 for l in p.read_text().splitlines():
  if l.startswith('>'):k=l[1:].split()[0];d[k]=''
  elif l.strip():d[k]+=l.strip()
 return d
for an in ['einsi','linsi','einsi_no_AIP']:
 run('alignments/'+an,True);D=O/'alignments'/an;seqs=fasta(D/'full.fasta');n=len(seqs);std=set('ACDEFGHIKLMNPQRSTVWY');keep=[i for i in range(len(next(iter(seqs.values()))))if sum(s[i]in std for s in seqs.values())>=math.ceil(.8*n)];(D/'occupancy80.fasta').write_text(''.join('>'+k+'\n'+''.join(s[i]for i in keep)+'\n'for k,s in seqs.items()))
 with(D/'column_crosswalk.csv').open('w')as f:
  w=csv.writer(f);w.writerow(['full_column_1based','filtered_column_1based']);w.writerows([(i+1,keep.index(i)+1 if i in keep else'')for i in range(len(next(iter(seqs.values()))))])
plan=json.loads((P/'analysis_plan.json').read_text());scenarios=plan['ml_scenarios']+json.loads((P/'analysis_plan_provenance_sensitivity.json').read_text())['scenarios']
for s in scenarios:run('runs/'+s['name'])
(O/'topology_tests').mkdir(exist_ok=True)
for g in ['iMucB','original_iMucB_12']:shutil.copy2(P/'topology_tests'/(g+'_constraint.nwk'),O/'topology_tests'/(g+'_constraint.nwk'))
for s in ['einsi_full','einsi_occupancy80']:
 for g in ['iMucB','original_iMucB_12']:run('topology_tests/'+s+'/'+g)
 order=json.loads((P/'topology_tests'/s/'candidate_tree_order.json').read_text());D=O/'topology_tests'/s;(D/'candidate_tree_order.json').write_text(json.dumps(order,indent=2));seen=[];unique=[];mapping=[]
 for i,r in enumerate(order,1):
  txt=(O/r['path']).read_text().strip();root,nodes=parse(txt);tips=root['tips'];splits=frozenset(min(tuple(sorted(n['tips'])),tuple(sorted(tips-n['tips'])),key=lambda v:(len(v),v))for n in nodes if n is not root)
  if splits not in seen:seen.append(splits);unique.append(txt+'\n')
  j=seen.index(splits)+1;mapping.append({'original_index':i,'candidate':r['name'],'test_index':j,'representative_original_index':next((m['original_index']for m in mapping if m['test_index']==j),i)})
 (D/'unique_candidate_mapping.json').write_text(json.dumps(mapping,indent=2));(D/'candidate_trees.nwk').write_text(''.join(unique));run('topology_tests/'+s+'/au')
print('Inference completed. Run summarize.py --package OUTPUT to regenerate branch summaries. Numerical output may differ with software, thread behaviour or platform; archived original outputs remain authoritative for the manuscript.')
```
