## Supplementary material for "From corals to humans: the ancient origins of mucus?": Mucin data: source_exclusion_counts.py

```
"""Descriptive source-record exclusion counts from unchanged S17 and S15 tables; no reannotation."""
from pathlib import Path
import argparse,csv,json
ap=argparse.ArgumentParser();ap.add_argument('--package',type=Path,default=Path(__file__).resolve().parent);a=ap.parse_args();P=a.package
pts=list(csv.DictReader((P/'inputs/S17_PTS_by_protein.csv').open()));ann=list(csv.DictReader((P/'inputs/Current_tip_assignments.csv').open()));removed={'AIPCC7_14371.t1','AIPCC7_1694.t1'};out=[]
core_tips=set(json.loads((P/'inputs/target_groups.json').read_text())['original_iMucB_anthozoan_subset']);core_ids={r['identifier']for r in ann if r['tip']in core_tips};assert len(core_ids)==11
for scenario in ['all_records','excluding_two_AIP_records']:
 exclude=removed if scenario!='all_records'else set();pp=[r for r in pts if r['accession']not in exclude];aa=[r for r in ann if r['identifier']not in exclude]
 for group in ['catalogue','iMucA','iMucAB','iMucB','anthozoan_iMucB_core']:
  groupof=lambda s:s.split(' ')[0].replace('-like','')
  rr=pp if group=='catalogue'else[r for r in pp if groupof(r['current_type'])==group]
  ar=[r for r in aa if groupof(r['type'])==group]if group!='catalogue'else[]
  if group=='anthozoan_iMucB_core':rr=[r for r in pp if r['accession']in core_ids];ar=[r for r in aa if r['identifier']in core_ids]
  if group!='catalogue':assert {r['accession']for r in rr}=={r['identifier']for r in ar}
  out.append({'scenario':scenario,'group':group,'record_n':len(rr),'PTS_positive':sum(int(r['PTS_qualifying_windows'])>0 for r in rr),'ST_positive':sum(int(r['ST_qualifying_windows'])>0 for r in rr),'LDLRA_positive':sum(int(r['LDLRA'])>0 for r in ar)if ar else'','LDLRA_and_F5_F8_positive':sum(int(r['LDLRA'])>0 and int(r['F5/8'])>0 for r in ar)if ar else'','scope':'Descriptive aggregation of archived accepted annotations/composition; no sequence or annotation change.'})
with(P/'results/Source_exclusion_architecture_counts.csv').open('w')as f:w=csv.DictWriter(f,fieldnames=list(out[0]));w.writeheader();w.writerows(out)
print(json.dumps(out,indent=2))
```
