## Supplementary material for "From corals to humans: the ancient origins of mucus?": Mucin data: summarize.py

```
from pathlib import Path
import json,re,csv,argparse,hashlib
from Bio import Phylo,SeqIO
ap=argparse.ArgumentParser();ap.add_argument('--package',type=Path,default=Path('output/boundary_followup/S19_Alignment_and_Boundary_Tests'));ap.add_argument('--partial',action='store_true');args=ap.parse_args();P=args.package;(P/'results').mkdir(exist_ok=True);plan=json.loads((P/'analysis_plan.json').read_text());scenarios=plan['ml_scenarios']+json.loads((P/'analysis_plan_provenance_sensitivity.json').read_text())['scenarios'];groups=json.loads((P/'inputs/target_groups.json').read_text());ann={r['tip']:r for r in csv.DictReader((P/'inputs/Current_tip_assignments.csv').open())};summary=[];branches=[];diagnostics=[]
def save(name,rows):
 if not rows:return
 with(P/'results'/name).open('w')as f:w=csv.DictWriter(f,fieldnames=list(rows[0]));w.writeheader();w.writerows(rows)
for s in scenarios:
 name=s['name'];d=P/'runs'/name;run=d/'execution.json';f=d/(name+'.treefile')
 if not run.exists()or not f.exists():
  if args.partial:continue
  raise RuntimeError('Not complete: '+name)
 if args.partial and json.loads(run.read_text())['returncode']!=0:continue
 assert json.loads(run.read_text())['returncode']==0
 tree=Phylo.read(f,'newick');alltips={x.name for x in tree.get_terminals()};aln=list(SeqIO.parse(P/'alignments'/s['alignment']/(s['filter']+'.fasta'),'fasta'));assert alltips=={r.id for r in aln};B=[]
 for n in tree.find_clades(order='preorder'):
  if n is tree.root:continue
  t={x.name for x in n.get_terminals()};label=n.name or '';vals=label.split('/');sha,uf=map(float,vals)if len(vals)==2 else ('','')
  for tips in [t,alltips-t]:
   if len(tips)<2:continue
   row={'scenario':name,'tips':';'.join(sorted(tips)),'n':len(tips),'SH_aLRT':sha,'UFBoot2_BNNI':uf,'length':n.branch_length,'identifiers':';'.join(ann[x]['identifier']for x in sorted(tips))};B.append((tips,row));branches.append(row)
 for group,orig in groups.items():
  target=set(orig)&alltips
  if len(target)<2:continue
  enclosing=[(t,row)for t,row in B if target<=t];t,row=min(enclosing,key=lambda x:len(x[0]))if enclosing else(alltips,{'SH_aLRT':'','UFBoot2_BNNI':''});extra=t-target
  summary.append({'scenario':name,'group':group,'original_target_n':len(orig),'analysed_target_n':len(target),'exclusive_split':not extra,'SH_aLRT':row['SH_aLRT']if not extra else'','UFBoot2_BNNI':row['UFBoot2_BNNI']if not extra else'','smallest_enclosing_side_n':len(t),'additional_identifiers':';'.join(ann[x]['identifier']for x in sorted(extra)),'target_tips':';'.join(sorted(target))})
 log=(d/'console.txt').read_text();match=re.search(r'Best-fit model: (\S+) chosen according to BIC',log);bad=list(dict.fromkeys(re.findall(r'^\s*\d+\s+(T2_\d+)\s+[\d.]+%\s+failed\s+([\d.]+)%',log,re.M)));conv=re.findall(r'[^\n]*(?:correlation coefficient|Pearson)[^\n]*',log,re.I)
 diagnostics.append({'scenario':name,'n_sequences':len(aln),'columns':len(aln[0]),'model':match.group(1)if match else s['model'],'model_basis':'BIC-selected'if match else'fixed mixture sensitivity','composition_flagged_n':len(bad),'flagged_tips':';'.join(x[0]for x in bad),'convergence':' | '.join(conv[-3:]),'warnings':' | '.join(dict.fromkeys(l.strip() for l in log.splitlines() if l.startswith('WARNING:'))),'tree_sha256':hashlib.sha256(f.read_bytes()).hexdigest()})
save('Group_support_summary.csv',summary);save('All_oriented_branch_sides.csv',branches);save('Run_diagnostics.csv',diagnostics)
for r in summary:print(r['scenario'],r['group'],r['analysed_target_n'],r['exclusive_split'],str(r['SH_aLRT'])+'/'+str(r['UFBoot2_BNNI']))
print('Finished scenarios',len(diagnostics))
```
