## Supplementary material for "From corals to humans: the ancient origins of mucus?": Mucin data: verify_archived.py

```
"""Verify archived S19 inputs, residue preservation and branch tables; standard library only."""
from pathlib import Path
import argparse,json,re,csv,hashlib
ap=argparse.ArgumentParser();ap.add_argument('--package',type=Path,default=Path(__file__).resolve().parent);args=ap.parse_args();P=args.package
def fasta(p):
 out={};name=None
 for l in p.read_text().splitlines():
  if l.startswith('>'):name=l[1:].split()[0];assert name not in out;out[name]=''
  elif l.strip():out[name]+=l.strip()
 return out
def parse(s):
 tokens=re.findall(r'\(|\)|,|:|;|[^\s(),:;]+',s);i=0;nodes=[]
 def rec():
  nonlocal i
  n={'children':[],'label':''}
  if tokens[i]=='(':
   i+=1;n['children'].append(rec())
   while tokens[i]==',':i+=1;n['children'].append(rec())
   assert tokens[i]==')';i+=1
   if tokens[i]not in [':',',',')',';']:n['label']=tokens[i].strip("'");i+=1
  else:n['tip']=tokens[i];i+=1
  if tokens[i]==':':i+=2
  n['tips']=set().union(*(x['tips']for x in n['children']))if n['children']else{n['tip']};nodes.append(n);return n
 root=rec();assert tokens[i]==';';return root,nodes
plan=json.loads((P/'analysis_plan.json').read_text());raw=fasta(P/'inputs/cnidaria33_unaligned.fasta');original=fasta(P/'inputs/original_tree2_aligned.fasta');assert raw=={k:v.replace('-','')for k,v in original.items()if k not in ['T2_034','T2_035']}
checked=[]
for an in ['einsi','linsi','einsi_no_AIP']:
 full=fasta(P/'alignments'/an/'full.fasta');expected={k:v for k,v in raw.items()if an!='einsi_no_AIP'or k not in ['T2_001','T2_022']};assert{k:v.replace('-','')for k,v in full.items()}==expected
 filtered=fasta(P/'alignments'/an/'occupancy80.fasta');keep=[int(r['full_column_1based'])-1 for r in csv.DictReader((P/'alignments'/an/'column_crosswalk.csv').open())if r['filtered_column_1based']];assert filtered=={k:''.join(v[i]for i in keep)for k,v in full.items()}
 std=set('ACDEFGHIKLMNPQRSTVWY');expected_keep=[i for i in range(len(next(iter(full.values()))))if sum(seq[i]in std for seq in full.values())>=-(-4*len(full)//5)];assert keep==expected_keep
 checked.append({'alignment':an,'sequences':len(full),'full_columns':len(next(iter(full.values()))),'filtered_columns':len(keep),'preserved':True})
rows=list(csv.DictReader((P/'results/Group_support_summary.csv').open()));trees={};bootstrap_checks=[];groups=json.loads((P/'inputs/target_groups.json').read_text());scenarios=plan['ml_scenarios']+json.loads((P/'analysis_plan_provenance_sensitivity.json').read_text())['scenarios']
for s in scenarios:
 n=s['name'];root,nodes=parse((P/'runs'/n/(n+'.treefile')).read_text());expected=set(fasta(P/'alignments'/s['alignment']/(s['filter']+'.fasta')));assert root['tips']==expected and sum(not n['children']for n in nodes)==len(expected);assert json.loads((P/'runs'/n/'execution.json').read_text())['returncode']==0;trees[n]=(root,nodes)
 boot=(P/'runs'/n/(n+'.ufboot')).read_text().splitlines();boot=[line for line in boot if line.strip()];assert len(boot)==1000,(n,len(boot))
 for line in boot:
  broot,bnodes=parse(line);assert broot['tips']==expected and sum(not b['children']for b in bnodes)==len(expected)
 bootstrap_checks.append({'scenario':n,'replicates':len(boot),'all_tip_sets_exact':True})
for r in rows:
 root,nodes=trees[r['scenario']];target=set(groups[r['group']])&root['tips'];assert len(target)==int(r['analysed_target_n']);matches=[n for n in nodes if n is not root and(target==n['tips']or target==root['tips']-n['tips'])];assert bool(matches)==(r['exclusive_split']=='True')
 if matches:
  a,b=map(float,matches[0]['label'].split('/'));assert a==float(r['SH_aLRT'])and b==float(r['UFBoot2_BNNI'])
assert len(rows)==56 and len(trees)==7
constraints=[]
for d in ['einsi_full','einsi_occupancy80']:
 for g in ['iMucB','original_iMucB_12']:
  path=P/'topology_tests'/d/g/(g+'.treefile');root,nodes=parse(path.read_text());target=set(groups[g]);assert any(n is not root and(target==n['tips']or target==root['tips']-n['tips'])for n in nodes);constraints.append(str(path.relative_to(P)))
result={'alignment_checks':checked,'new_ML_trees':len(trees),'new_group_rows':len(rows),'all_supports_independently_verified':True,'constrained_trees':len(constraints),'bootstrap_checks':bootstrap_checks}
print(json.dumps(result,indent=2));(P/'results/Independent_verification.json').write_text(json.dumps(result,indent=2)+'\n')
```
