## Supplementary material for "From corals to humans: the ancient origins of mucus?": Mucin data: gfas1.m1.5351.m1.docx

#gfas1.m1.5351.m1 Galaxea fascicularis

IHLAENDHVTVGDKNITLPHIINNVVIEKVSSYVITYGYSGITVLWDGKDSVYAQVSTNHRNRTCGLCGNYNGNPDDDITTYGGQQVSSIAKFGNSWRMTNVNDLCPNVRDNDTKSPCTLVTQGNRTQIQNICSYLRNSTFFSCNLVLDPAPFIKICEEELCRCYLTDRTDCACSAFTQYSRACARNKAPVTWRTNDLCPISCPNSTSFTECGSSCPPTCQIRKRNYICPQRCLDGCHCGNGTVYDGQRCVPVEQCRCVHNKQNFAPNSVIKRDCNNCTCFNGRWICTTLQCPGICTASGDPHYRTFDGLLFSFMGTCQYILAKDFVNNSFTVLVDNVNCGSERTESCTKNVLLHLNGTVITLRGGGTVLIDGNKVLDFPRVAANYVIRELSSSMTSVKSAFGVTVTWDRISRIYVTVQPHLRDMTRGLCGTFNSNQNDDLTTKESVIETSVIAFGNSWKVNSNCNDTKALRHPCEMQIQRKAAAEKMCNRLLQDPFKKCHHTVDPSDGYISNCIFDVCRCQKGTQCLCSAIATYVHDCARHGVIIDWMNSKVIPECNVVCPIPGQLYSACGSSCQRTCREISMDLSCEKECAEGCNCPVGKALRDDNKCVPLSDCPCYRDGFVYSPGSVIKPTNCDQCLCRNGRFQCTNKTCEVCPFGQKLVACGAQCGKTCDNFHLPCLNTKCQEGCVCPEGTVLQGQRCVNSSQCLCHHGGHSYRPGQRIKVDCNTCSCKGSQWSCTNEVCPGTCSVYGELNYITFDGKRYTFSGACEYVLVQDSCNGSSASTFQIQAQNVPCGSSGLTCTKKVSIIINNTVIVLDKGKVPVVSPLPGSVRGLTMSANIKLRELHLFTVLETELGITVTWDRGTRLYITLDPKFKGRTCGLCGNFNGDRNDDFMTPQMLPETLANDFGDSWKLESTCPDAVVPRDPCVTNKHRAPWAHKMCSVIRRDVFKPCHDVVDPGPWYDACYRDACACNSGGDCDCLCTVVAAYSHECCKQGVSIKWRTQTFCPIQCPHTEGSCSEYVACDLGCAQTCGGLCDVTPAYCPVRLEGCACPNGTVLSNGRCILPRDCPCQVGGIDYKPGSIIVKNCQRCSCQSGCLSCTGPACTSHGVNSTIRPVTTNQAANVSTMQITTPAQSPTTTASRTLTTANLSLTAPITAKTAGTVFKATPKSHQKSSTTAQQPQSSTTEPMETTTINIPKTKLTQTRTSGKLPQTTAVTSKVTGTTQATSKYQIQITYPKSLGSTTANTVSSPQTASSLGTKGMTSKSQGTAKSTTTTTTATPTPKTTNRKKPSKGSLSTKTTTAVTVEEPRTTAVATTTTTGTRSSAPGTTTATTSPDKTQETTVPNKPETTTQFSPLLATTRTTTTSKSPDSRPTTSPSTNSNSLITTTVITSKSEGSTTPASPSTKNVKLKTSTKTSAFPAIPSCPANRVYTSCKSACEEKCQYMNEPCTAFPTSSSSCHPGCECPDGTVFNGSLCVRPGDCICSFNGRYYAPGSNWTNACERCWCWNNTVICRPIRCPPPIHCPSDNFVALNLPGECCQSCVRNNVSSWNCSALSFSCADGRCISKYWLCDGQDDCKDGGDERNCTQMSSCFKPLGLSNHFIPDNHFGASSSVDVYYRPGEGRLNNSYSVGRGSGAWCSGSSDVAPYLQVNLSSPRRVTQVSTQGHPVLHKWVTLFRLSYSLNGVTWTKMDKMFQGNTNQSTIVTNKLPQPILAQYMRVHAEAWNLGVCLRVEFYGCTESVSTSLTTAVPTSQAICAEFSCQNGKCINQSLRCDGDDDCGDNSDELHCGNATCKEFRCKNSSKCISFKSLCDGRRDCDQGDDEDHCPTSPSTSAPPSNTDTTTTAGKLTNMTSATSGIVNTTNPTSARLITKVMSSIGGASTKMTSPTSNSQTSSAYTSFPNQVTTNSTPSVTTMPPSSSGMCLDECTCFMNCVGRIVCPFNKLCSHCTCSNGTIRSGDRCVVPMPPPCVQRCEHKGKKFKVGTSVPDGLCHVCTCRRKPLTLDQSEVFCQRKCTQNCPTGFTFAIPENADECCRCQSLNTTKISPTGRANETAPTNQAHVKQTTKIQKITVTTPTTMSGIDYSTGKSHGQSPTTKTSFQRQTITTTTAVSTESSSNSTGTTPRTSTQLPSTAQSTNHLTNLSTAVTNGTVTSTTSTQESTKPATTPSVVSFKNKSIAATTYVPGPTSKTTKENSITTTLRLINESEARSTQEPKTTPTTTKGSTASNISSSTSESFTQKLKTASTSPNGWNLTSAPSTQESLTIPTITVNVSTTTSNVSSPTPASSTQKSEAIPTTANRSTTTSNVSSPTPASPTQKSEAIPTTTVNVSTTTSNVSSPTPTSSTQKSEAIPTTANRSTTTSNVSSPTSASPTQKSEAIPTTTMNVSTTTSNVSSPTSASFTQKVKTASTNESTTASVVTLSTSGTSKEETTTSSASSLGATNGSMAISNGTILSTTAPSTLSFVNGTIPSSASRLPLTNISSTTPGMASANPTQKSATTIATTAPPTPTTALAPHGCVWSNCTCPKTCTDLAEATFIPCTNATCRPGWNCPPSLVLLDNKWVSPVLECPCYHNNTFYKTGQTFENGTCSTCMCIGDSIVCAQTCNIKACPAGYELVDELGECCFCNRRPTSPAMNMSTANTEKGIQTTIFASTLRKIFTPKSATITEKETPTTKKTKTGTRSSTFTHTSPKSIKATTTLTPTAKSNISIPVSTESVLPTTGLKIQLCKVYSEDKNITDDKGCSSSQPARQTACQGFCNSRAVANVASPMLHVDCFCCKPMNLSSTSVPMKCPDGGRKVLKYVIITECSCDSCESKTHEAKLRTVVGAMLGNVTNSDTLN

Amino-terminal region (top is *G. fascicularis*, bottom is human MUC5AC):

```
Query  9     VTVGDKNITLPHIINNVVIEKVSSYVITYGYSGITVLWDGKDSVYAQVSTNHRNRTCGLC  68
             V V    + LP   + V+I++ SSY       G+ ++W+  DS+  ++ T + N+TCGLC
Sbjct  152   VLVNGHPVLLPFSQSGVLIQQSSSYTKVEARLGLVLMWNHDDSLLLELDTKYANKTCGLC  211

Query  69    GNYNGNPDDDITTYGGQQVSSIAKFGNSWRMTNVNDLCPNVRDNDTKSPCTLVTQGNRTQ  128
             G++NG P          +++ + +FGN  +M +  D C   +D   + P       N +
Sbjct  212   GDFNGMPVVSELLSHNTKLTPM-EFGNLQKMDDPTDQC---QDPVPEPP------RNCST  261

Query  129   IQNICSYLRNSTFFS-CNLVLDPAPFIKICEEELCRCYLTDRTDCACSAFTQYSRACARN  187
                IC  L +   FS C  ++D   +++ C ++LC C  TD   C C    +YSR C
Sbjct  262   GFGICEELLHGQLFSGCVALVDVGSYLEACRQDLCFCEDTDLLSCVCHTLAEYSRQCTHA  321

Query  188   KA-PVTWRTNDLCPISCPNSTSFTECGSSCPPTCQIRKRNYICPQRCLDGCHCGNGTVYD  246
                P  WR  D CP  CPN+  + EC S C  TC  ++ +  C   C+ GC C  GTV D
Sbjct  322   GGLPQDWRGPDFCPQKCPNNMQYHECRSPCADTCSNQEHSRACEDHCVAGCFCPEGTVLD  381

Query  247   --GQR-CVPVEQCRCVHNKQNFAPNSVIKRDCNNCTCFNGRWICTTLQCPGICTASGDPH  303
               GQ  CVPV +C CV+N   +AP +    DC NCTC  GRW C  + CPG C+  G  H
Sbjct  382   DIGQTGCVPVSKCACVYNGAAYAPGATYSTDCTNCTCSGGRWSCQEVPCPGTCSVLGGAH  441

Query  304   YRTFDGLLFSFMGTCQYILAKDFVNNSFTVLVDNVNCGSERTESCTKNVLLHLNG--TVI  361
             + TFDG  ++  G C Y+L K   +++FTVL +   CG   +E+C K+V L L+G  TV+
Sbjct  442   FSTFDGKQYTVHGDCSYVLTKPCDSSAFTVLAELRRCGLTDSETCLKSVTLSLDGAQTVV  501

Query  362   TLRGGGTVLIDGNKVLDFPRVAANYVIRELSSSMTSVKSAFGVTVTWDRIS--RIYVTVQ  419
              ++  G V ++       P  AAN  I   S+     +++ G+ +    +   ++++ +
Sbjct  502   VIKASGEVFLN-QIYTQLPISAANVTIFRPSTFFIIAQTSLGLQLNLQLVPTMQLFMQLA  560

Query  420   PHLRDMTRGLCGTFNSNQNDDLTTKESVIETSVIAFGNSWKVNSNCNDTK-ALRHPCEMQ  478
             P LR  T GLCG FNS Q DD  T   V+E +  AF N++K  + C + + +   PC +
Sbjct  561   PKLRGQTCGLCGNFNSIQADDFRTLSGVVEATAAAFFNTFKTQAACPNIRNSFEDPCSLS  620

Query  479   IQRKAAAEKMCNRL--LQDPFKKCHHTVDPSDGYISNCIFDVCRCQKGTQCLCSAIATYV  536
             ++ +  A+  C++L     PF +CH  V P   Y SNC+FD C C++   CLC+A+++YV
Sbjct  621   VENEKYAQHWCSQLTDADGPFGRCHAAVKPGT-YYSNCMFDTCNCERSEDCLCAALSSYV  679

Query  537   HDCARHGVIIDWMNSKVIPECNVVCPIPGQLYSACGSSCQRTCREISM-DLSCEKEC--A  593
             H CA  GV +      V  +    CP     Y    S+CQ TCR +S  D++C
Sbjct  680   HACAAKGVQLGGWRDGVCTKPMTTCPK-SMTYHYHVSTCQPTCRSLSEGDITCSVGFIPV  738

Query  594   EGCNCPVGKALRDDNKCVPLSDCPCYRDGFVYSPGSVIKPTNCDQCLCRNGRFQCT--NK  651
             +GC CP G  L D  KCV  S+CPCY  G +   G  +  +    C C +G+  C
Sbjct  739   DGCICPKGTFLDDTGKCVQASNCPCYHRGSMIPNGESVHDSGAI-CTCTHGKLSCIGGQA  797

Query  652   TCEVCPFGQKLVAC--------GAQCGKTCDNFHLPCLNTKCQEGCVCPEGTVLQGQR-C  702
                VC        C        GA C K+C    + C + +C  GCVCP+G V  G+  C
Sbjct  798   PAPVCAAPMVFFDCRNATPGDTGAGCQKSCHTLDMTCYSPQCVPGCVCPDGLVADGEGGC  857

Query  703   VNSSQCLCHHGGHSYRPGQRIKVDCNTCSCKGSQWSCTNEVCPGTCSVYGELNYITFDGK  762
             + +  C C H   SYR GQ I+V CNTC+C    W CT++ C  TC+VYG+ +Y+TFDG+
Sbjct  858   ITAEDCPCVHNEASYRAGQTIRVGCNTCTCDSRMWRCTDDPCLATCAVYGDGHYLTFDGQ  917

Query  763   RYTFSGACEYVLVQDSCNG--SSASTFQIQAQNVPCGSSGLTCTKKVSIIINNTVIVLDK  820
              Y+F+G CEY LVQ+ C G  S+  +F++  +NVPCG++G TC+K + I +    + L
Sbjct  918   SYSFNGDCEYTLVQNHCGGKDSTQDSFRVVTENVPCGTTGTTCSKAIKIFLGGFELKLSH  977

Query  821   GKVPVVSPLPGSVRGLTMSANIK--LRELHLFTVLETELGITVTWDRGTRLYITLDPKFK  878
             GKV V+        G   S  +   +R++ ++ V++T++G+ + WD+ T ++I L P+FK
Sbjct  978   GKVEVI--------GTDESQEVPYTIRQMGIYLVVDTDIGLVLLWDKKTSIFINLSPEFK  1029

Query  879   GRTCGLCGNFNGDRNDDFMTPQMLPETLANDFGDSWKLESTCPDAVVPRDPCVTNKHRAP  938
             GR CGLCGNF+    +DF T          +FG+SWKL  +CPDA+ P+DPC  N  R
Sbjct  1030  GRVCGLCGNFDDIAVNDFATRSRSVVGDVLEFGNSWKLSPSCPDALAPKDPCTANPFRKS  1089

Query  939   WAHKMCSVIRRDVFKPCHDVVDPGPWYDACYRDACACNSGGDCDCLCTVVAAYSHECCKQ  998
             WA K CS++    F  CH  V+P  +Y+AC  DACAC+SGGDC+C CT VAAY+  C +
Sbjct  1090  WAQKQCSILHGPTFAACHAHVEPARYYEACVNDACACDSGGDCECFCTAVAAYAQACHEV  1149

Query  999   GVSIKWRTQTFCPIQCPH--TEGSCS-EYVACDLGCAQTCGG-----LCDVTPAYCPVRL  1050
             G+ + WRT + CP+ C +   EG C   Y  C + C +TC       L DV        L
Sbjct  1150  GLCVSWRTPSICPLFCDYYNPEGQCEWHYQPCGVPCLRTCRNPRGDCLRDVR------GL  1203

Query  1051  EGCA---CPNGTVLSNGRCILPRDCP-------CQVGGIDYKPGSIIV--KNCQRCSCQS  1098
             EGC     P   +    +      CP       C V G  Y+PG+++   KNCQ C C
Sbjct  1204  EGCYPKCPPEAPIFDEDKMQCVATCPTPPLPPRCHVHGKSYRPGAVVPSDKNCQSCLCTE  1263

Query  1099  GCLSCT  1104
               + CT
Sbjct  1264  RGVECT  1269
```

There are two cysteines in the amino-terminal region involved in polymerization (highlighted in red above). The first one is in a very well-conserved region, supporting the hypothesis that this part of the *G. fascicularis* protein participates in intermolecular disulfide bonding in a similar manner as the human mucins. The second cysteine is in a less-conserved region, so though the alignment matches a cysteine from *G. fascicularis* to MUC5AC, it cannot be concluded definitively that the *G. fascicularis* cysteine participates in polymerization. However, only one cysteine may be necessary to covalently link the mucins.

Carboxy-terminal region (top is *G. fascicularis*, bottom is human MUC5AC):

```
Query  4     CKVYSEDKNITDDKGCSSSQPARQTACQGFC-NSRAVANVASPMLHVDCFCCKPMNLSST  62
             C VY     I   +GCSSS+P R   C+G C +S ++ ++    +   C CC+ +  S
Sbjct  959   CAVYHRSL-IIQQQGCSSSEPVRLAYCRGNCGDSSSMYSLEGNTVEHRCQCCQELRTSLR  1017

Query  63    SVPMKCPDGGRKVLKYVIITECSC  86
             +V + C DG  +   Y  + EC C
Sbjct  1018  NVTLHCTDGSSRAFSYTEVEECGC  1041
```

The two highlighted cysteines are involved in intermolecular disulfides in the CTCK domain dimer. They are found in a well-conserved region, so they are likely to make intersubunit disulfides in *G. fascicularis*. The third cysteine involved in CTCK dimerization in human mucins and von Willebrand factor (VWF) is after the end of the alignment, but there is a cysteine in the *G. fascicularis* sequence that may play the same role:

VIITECSCDSCESK

TEVEECGCMGRRCPAPG

Based on the structure of the VWF CTCK domain, the highlighted cysteine in *G. fascicularis* may be in position to make an intersubunit disulfide, despite the shift by two amino acids in the sequence alignment.
