## Supplementary material for "From corals to humans: the ancient origins of mucus?": Mucin data: XP_047137084.docx

This protein looks like a gel-forming mucin (with additional domains). It is similar enough to mammalian mucin (i.e., MUC2) that some structural information and mechanistic understanding can be transferred from pubmed ID 33031746. The alignments below show excellent agreement with MUC2 in the domains responsible for intersubunit disulfide bond formation (polymerization). One of the two cysteines participating in head-to-head disulfides in MUC2 is clearly found in XP 047137084 (highlighted red). The second interdomain disulfide cysteine in the amino-terminal region is also aligned and highlighted red, but the significant sequence differences in this part of the alignment and the extra cysteines in the area make it unclear whether this cysteine is participating in an intra- or intermolecular disulfide. Two of the three cysteines participating in tail-to-tail disulfides are also found.

The region before residue ~390 seems to contain a C2 domain (<https://en.wikipedia.org/wiki/C2_domain>) followed by EGF domains.

MNFVATFLVSLSLIQSVISTGIFVVHLLTYINYNGYKNNKMCCDDTKDCYMNPCDPRLTVCFSSAMDIKYINQEKCDIGYYVTDQYVDKNEINFGSILGSNLQNPLNNIFVGKWKNLVHILFQIDDIDSDTHELIDVLNTTVSVKATLFEETSLNTFYSIQGDVSAINFTVSAYCSKYYYGSDCLKYCKEIPNQYGCDKSGFKKCHEYWFGYECSVFCKASNSSSDGHFYCTSEGQKVCHPDWYGDKCDTFCGKDSRYTCNVFGKKVCHNNFFGIDCSTYCHKSEGDHFNCSQSGQKICYKNWYGSNCNKSCIETTHFHCNPENGERICSDNYFGLLCDKYCHAKSTDHYKCDKTGNKVCFEHYYGKDCTVYVPSLPKKESVCVASGLSFIKTFDNRYLTFPGVCTYQLAADCIDDTFAIHMRYSLSHDNQWVTLYLGDIDILLTSNEIFVNSQSITLPFTRKSIFIENIAGYVVIDGWNGLGVRWDGKSLYLELHPIYANKTCGLCGNFNGNPVDDIADINGHITESQSTFIKSWKRTKVGEVCVFDKEVMHNLDLLLSDEVKRSSSQCNKLVDALEFKVCNKKVSPDPYLKKCLDCGSTQNCVCNILTEYSRECGRKGIVLNWRQKNFCYINCSNGFEYTECGSLCTKTCKNFHQNLPCEHKCADGCFCPDNLVLHDNKCIEPSQCPCDHNKKIYMSGSKINRECNNCTCTNGQWDCTKHACNGRCSGFGGVHFISFDGKWFDFNGVCEYMMAGDCMNDSFKILLDNTGCSLKDSSACMKAISVHINSSSIVLRHGKMVSVNGVSVKMPYFGSGFKIKQVSSIFVLFTSDIGVEVLFDGEAQFHVTLSAQFKKKTCGLCGTFNDNQMDDFDTIKGIRETNAISFGNTWQYNSNCKIATLQKHPCDIEPQRAHVADKKCNKIRLSPFDSCHHVVDPNSYVATCRYDVCGCYDGVKCLCEAIAAYTKECAERGVVIEWRNKNILPECEVTCLPGLEYQECGNKCLGSCSNIASDCVEGCIAGCNCPNGTLLNDLGTCVPIDECSCFENGISYPSGYLIARGNCEKCKCLKGQFNCTRDEKCSSQQCPHSQIWGKTQGCYKTCETIHLPCLNNVNVAGCHCPNNTVWDSSSSKCVEPEQCPCHHNGRTYQNGASFTWDCNKCFCIEKMWKCTANTCPGTCSVYGESHLTTFDGKMFMFEGKCSYILAEDNCLHNNGSFSLHTQNVACGGSTCTKLITLTVNDTMLYFEKSQKIRVLPSFGHFNATARIKIIETTFFIIVHTEFGITLLWDTGTRLILKLDPKFRGKTCGLCGNFNDNQLDDFTTRQLDVVVSAENFVDSWKVHSACPDSKVPVHPCFIHKSRASWSHKQCNIINREIFQSCHEVVDPQPYFDACFYDACSCDMGGDCECLCTAIAAYAEACNYQGVNIKWRSQDLCPIQCETCQEYKACGSSNPLTCRNICSPKLNLPIDCVEGCFCPNNTVYHNKKCIPQVECPCFVNDIEYAPNTLFINNCQQCQCIDGCFQCTGEICPTYAPSSTETNILLSTSTKSSKSDQTTLTNSQTITSNEIKTTTPVSTLSSVHSTSEVTSVTVSSQATTSLPLTTSSSRSKSTLSRGSEEISSTTTSTSIITDDQKKTSGAPLKSDSSTYSTSTDSSTSQSILQSSNPTVTTTLSSSPTTTGKVNKNTSSATLSSTTTYPITSQSSLISSSTESSAPSTTSSSVPISTSSTSTTKETTEKINEKTSSTTLSSTGIPSTTTSFSSTVSTISDKTTTHPTTSQSSSVSSSTESLTPSTTSSSVPISTSSTSTTKETTEKTNEKTSSTTLSSTGIPSTTTSFSSTVSDKTTTHPTTSQSSSVSSSTESLTPSTTLSSVPISTSSTSTTKETTEKINEKTSSTTLLSTGIPSTTTSFSSTVSTISDKTTTHPTTSQSSSVSSSTESLSASSTTSSSVPISTSSTSATKETTGKINEITSSTTLSSTSIPSPISDKTTTHPTTSQSTSVSSLAESSSTTLLKTTSTTDISSSLTFTKTLSSSHASTLSSTSSTSSHLPCKVSPWKYMCLGDNSCINSTQVCDGKNDCVGGNDEYECPSSCPLCSKENFKCHKTCQCTSIYFVCDGNKECNDGSDELGCPIPTTTVTYTTTNIRISTTIGTIPACPNNKVYQQCSRNCINLCSYLLNNCYEDSRECNPGCGCEDGLLNNGTHCVLPSSCSCYDPVSMVYHKGGDHWERNCHTCSCFNNSINCVLKDCPNLYCPPPHSIVSDGCCPKCILGTSPPTTIVTSTVRNCLNDEFMCSDHKCIPNDWLCDGERDCYDAGDERTCEAKKPSCFQPVGVSLSSVIPESHFSASSSRGSPYRPSNGRFNLASHFTVSAGAWCAEEHKPPHWLQIDLGKDFYISHIGIQGRHLVLQFVQSFLLKYSMNGYTWDTYSYHGQVRVFQGNRDPIYAQTVKLEHKVLARFTRIVIEKYMQQPCMRIELYGCSFSQATTPVTTTEINTKAPTCREFKCSNGNCIVNRWVCDGKKDCLDGLDESQATCNQVCSNDEFQCQSGYCLSTEHVCDGDTDCFDESDEKNCTEKVCDQFKCPNGKCILSRYVCDGEKDCPTGDDEFNCTKTTPQFTTISTQTMPWCNGFRCFKTNLCIPFEYKCDGYKDCRFGEDETCCTSDKFLCPSNSDGYFGNCIPKRTLCDGYQDCADGFDEVNCTYTTTSAIVTTPRGSTQKLATTSFSTISQGSTFSTTHACLNNSVCLCENTCDSLSSNPQGCAQLNCFKDCTCPHNYVRNNETGYCHQNINCPCVHLGKIYGIGTTVMLRNCTVCQCMLHGFQCVSMCEKQSCPDGFEMYYPLDECCSCRKKTVCRSDQVVSGCACPTTCEQQVNKTCDVSNCQKGCVCPMGQHDNGTHCIPAEKCYCLDNQNKVYKANMSWEHGECDICKCANGKISCGKLCKFTACPIGFELLTIPNSCCECVAKSSKSPTTSLSPTVSNTFTTVSSSFSSTSTTKHPTNVCNMIDFKELYTDAEKCSSEITRSTCHGACEVSVISDFINGPIMKDCSCCKPTALYNTTVTLNCLDGRKKSFMYIMFKDCSCLPCDSSPFRDVPLSN

Alignment with *H. sapiens* MUC2 (top), amino-terminal region:

```
Query  46    KTFDGDVFRFPGLCDYNFASDCRGSYKEFAVHLKRGPGQAEAPAGVESILLTIKDDTIYL  105
             KTFD     FPG+C Y  A+DC      FA+H++            + + L + D  I L
Sbjct  392   KTFDNRYLTFPGVCTYQLAADCIDD--TFAIHMRYSLSHDN-----QWVTLYLGDIDILL  444

Query  106   TRHLAVLNGAVVSTPHYSPGLLIEKSDAYTKVYSRAGLTLMWNREDALMLELDTKFRNHT  165
             T +   +N   ++ P     + IE    Y  +    GL + W+ + +L LEL   + N T
Sbjct  445   TSNEIFVNSQSITLPFTRKSIFIENIAGYVVIDGWNGLGVRWDGK-SLYLELHPIYANKT  503

Query  166   CGLCGDYNGL-------------QSYSEFLSDGVLFSPLEFGNMQK--INQPDVVCEDPE  210
             CGLCG++NG              +S S F+         E     K  ++  D++  D
Sbjct  504   CGLCGNFNGNPVDDIADINGHITESQSTFIKSWKRTKVGEVCVFDKEVMHNLDLLLSD--  561

Query  211   EEVAPASCSEHRAECERLLTAEAFADCQDLVPLEPYLRACQQDRCRCPGGDTCVCSTVAE  270
              EV  +S     ++C +L+ A  F  C   V  +PYL+ C      C     CVC+ + E
Sbjct  562   -EVKRSS-----SQCNKLVDALEFKVCNKKVSPDPYLKKCLD----CGSTQNCVCNILTE  611

Query  271   FSRQCSHAGGRPG---NWRTATLCPKTCPGNLVYLESGSPCMDTCSHLEVSSLCEEHRMD  327
             +SR+C    GR G   NWR    C   C     Y E GS C  TC +   +  CE    D
Sbjct  612   YSREC----GRKGIVLNWRQKNFCYINCSNGFEYTECGSLCTKTCKNFHQNLPCEHKCAD  667

Query  328   GCFCPEGTVYDDIGDSGCVPVSQCHCRLHGHLYTPGQEITNDCEQCVCNAGRWVCKDLPC  387
             GCFCP+  V   + D+ C+  SQC C  +  +Y  G +I  +C  C C  G+W C    C
Sbjct  668   GCFCPDNLV---LHDNKCIEPSQCPCDHNKKIYMSGSKINRECNNCTCTNGQWDCTKHAC  724

Query  388   PGTCALEGGSHITTFDGKTYTFHGDCYYVLAKGDHNDSYALLGELAPCGSTDKQTCLKTV  447
              G C+  GG H  +FDGK + F+G C Y++A    NDS+ +L +   C   D   C+K +
Sbjct  725   NGRCSGFGGVHFISFDGKWFDFNGVCEYMMAGDCMNDSFKILLDNTGCSLKDSSACMKAI  784

Query  448   VLLADKKKNVVVFKSDGSVLLNELQVNLPHVTASFSVFRPSSYHIMVSMAIGVRLQVQLA  507
              +  +     +V +    V +N + V +P+  + F + + SS  ++ +  IGV  +V
Sbjct  785   SVHINSSS--IVLRHGKMVSVNGVSVKMPYFGSGFKIKQVSSIFVLFTSDIGV--EVLFD  840

Query  508   PVMQLFVTLDQASQGQVQGLCGNFNGLEGDDFKTASGLVEATGAGFANTWKAQSSCHDKL  567
                Q  VTL    + +  GLCG FN  + DDF T  G+ E     F NTW+  S+C  K+
Sbjct  841   GEAQFHVTLSAQFKKKTCGLCGTFNDNQMDDFDTIKGIRETNAISFGNTWQYNSNC--KI  898

Query  568   DWLDD-PCSLNIESANYAEHWCSLLKKTETPFGRCHSAVDPAEYYKRCKYDTCNCQNNED  626
               L   PC +  + A+ A+  C+ ++ +  PF  CH  VDP  Y   C+YD C C +
Sbjct  899   ATLQKHPCDIEPQRAHVADKKCNKIRLS--PFDSCHHVVDPNSYVATCRYDVCGCYDGVK  956

Query  627   CLCAALSSYARACTAKGVMLWGWREHVCNKDVGSCPNSQV-----FLYNLTTCQQTCR-S  680
             CLC A+++Y + C  +GV++  WR    NK++   P  +V       Y    C   C  S
Sbjct  957   CLCEAIAAYTKECAERGVVI-EWR----NKNIL--PECEVTCLPGLEY--QECGNKCLGS  1007

Query  681   LSEADSHCLEGFAPVDGCGCPDHTFLDEKGRCVPLAKCSCYHRGLYLEAGDVVVRQE-ER  739
              S   S C+EG   + GC CP+ T L++ G CVP+ +CSC+  G+   +G ++ R   E+
Sbjct  1008  CSNIASDCVEG--CIAGCNCPNGTLLNDLGTCVPIDECSCFENGISYPSGYLIARGNCEK  1065

Query  740   CVCRDGRLHC-RQIRLIGQSCTAPKIHMDCSNLTALATSKPRALSCQTLAAGYYHTEC--  796
             C C  G+ +C R  +   Q C   +I            ++    +C+T+     H  C
Sbjct  1066  CKCLKGQFNCTRDEKCSSQQCPHSQI---------WGKTQGCYKTCETI-----HLPCLN  1111

Query  797   ---VSGCVCPDG-LMDDGRGGCVVEKECPCVHNNDLYSSGAKIKVDCNTCTCKRGRWVCT  852
                V+GC CP+  + D     CV  ++CPC HN   Y +GA    DCN C C    W CT
Sbjct  1112  NVNVAGCHCPNNTVWDSSSSKCVEPEQCPCHHNGRTYQNGASFTWDCNKCFCIEKMWKCT  1171

Query  853   QAVCHGTCSIYGSGHYITFDGKYYDFDGHCSYVAVQDYCGQNSSLGSFSIITENVPCGTT  912
                C GTCS+YG  H  TFDGK + F+G CSY+  +D C  N+  GSFS+ T+NV CG
Sbjct  1172  ANTCPGTCSVYGESHLTTFDGKMFMFEGKCSYILAEDNCLHNN--GSFSLHTQNVACG--  1227

Query  913   GVTCSKAIKIFMGRTELKLEDKHRVVIQRDEGHHVAYTTREVGQ---YLVVESSTGIIVI  969
             G TC+K I + +  T L  E   ++ +    GH  A    ++ +   +++V +  GI ++
Sbjct  1228  GSTCTKLITLTVNDTMLYFEKSQKIRVLPSFGHFNATARIKIIETTFFIIVHTEFGITLL  1287

Query  970   WDKRTTVFIKLAPSYKGTVCGLCGNFDHRSNNDFTTRDHMVVSSELDFGNSWKEAPTCPD  1029
             WD  T + +KL P ++G  CGLCGNF+    +DFTTR   VV S  +F +SWK    CPD
Sbjct  1288  WDTGTRLILKLDPKFRGKTCGLCGNFNDNQLDDFTTRQLDVVVSAENFVDSWKVHSACPD  1347

Query  1030  VSTNPEPCSLNPHRRSWAEKQCSILKSSVFSICHSKVDPKPFYEACVHDSCSCDTGGDCE  1089
                   PC ++  R SW+ KQC+I+   +F  CH  VDP+P+++AC +D+CSCD GGDCE
Sbjct  1348  SKVPVHPCFIHKSRASWSHKQCNIINREIFQSCHEVVDPQPYFDACFYDACSCDMGGDCE  1407

Query  1090  CFCSAVASYAQECTKEGACVFWRTPDLCPIFCDYYNPPHECEWHYEPCGNRSFETCRTIN  1149
             C C+A+A+YA+ C  +G  + WR+ DLCPI C+       C+  Y+ CG+ +  TCR I
Sbjct  1408  CLCTAIAAYAEACNYQGVNIKWRSQDLCPIQCE------TCQ-EYKACGSSNPLTCRNIC  1460

Query  1150  GIHSNISVSYLEGCYPRCPKDRPIYEEDLKKCVTADKCGCYVEDTHYPPGASVPTEETCK  1209
                 N+ +  +EGC+  CP +  +Y    KKC+   +C C+V D  Y P         C+
Sbjct  1461  SPKLNLPIDCVEGCF--CP-NNTVYHN--KKCIPQVECPCFVNDIEYAPNTLFIN--NCQ  1513

Query  1210  SCVCTN  1215
              C C +
Sbjct  1514  QCQCID  1519
```

Alignment with *H. sapiens* VWF (bottom), carboxy-terminal region:

```
Query  3    CNMIDFKELYTDAEKCSSEITRST--CHGACEVSVISDFINGPIMKDCSCCKPTALYNTT  60
            CN I  +  Y     C SE+      C G C    +       +   CSCC PT
Sbjct  18   CNDITARLQYVKVGSCKSEVEVDIHYCQGKCASKAMYSIDINDVQDQCSCCSPTRTEPMQ  77

Query  61   VTLNCLDGRKKSFMYIMFKDCSCLP  3086
            V L+C +G       +   +C C P
Sbjct  78   VALHCTNGSVVYHEVLNAMECKCSP  102
```
