## Supplementary material for "From corals to humans: the ancient origins of mucus?": Mucin data: XP_047137778.docx

This protein looks like a gel-forming mucin (with some additional domains). It is similar enough to mammalian mucin (i.e., MUC2) that some structural information and mechanistic understanding can be transferred. The alignments below show excellent agreement with MUC2 in the domains responsible for intersubunit disulfide bond formation (polymerization). One of the two cysteines participating in head-to-head disulfides in MUC2 is clearly found in XP 047137778 (highlighted red). Two of the three cysteines participating in tail-to-tail disulfides are also found (highlighted red). This protein looks like a classic gel-forming mucin.

The first D1 assembly, which aligns with the mammalian MUC2 amino-terminal region, may be preceded by some EGF-like domains. It is not yet clear what the first ~170 amino acids of XP 047137778 are.

MYLFGNIWLFVFLTQKWKTIEGTKILHPLESFESSTEFVLDDADFKHSTSDRCLTPFNSGLCQTKLIETLNSDYIGKNCKKYLNEIHTRLCHQKSPTNGHQAYCELNCDRELCNSIFDESKCNNQSSAYYYENGACKHGIQLDCASHHFSSLEECKKNCISLGSHKIKRRDIQDLSCNCENGGKCVDPIAGICVCPAGYMGNKCDKFYCDDFCENGGVCAGPLTCKCPTAYSSKINPFCKQAICELNCGPGGYCGFSNDGQPLCICQKGYSGAKCDEKIISKLPVESGVCKTYIDDIINNTDNYINVFASVKEKSYCLNYINDISLNCYSDKILPRYTLENCYHFCDINRTGNVCGLVFSDSCPSSKKFAYDESLMRCVEFKYKGCLGNKNSYDSYEKCAQRYSVAGLGYSISTAVMKTCYVHDKMQYSTFDGLKYQLNTGCSYLLVHDTDSQNNFDIIINNDPKMNYNTTVKRTLDIKADNKAIHLGQKIGDLFIVRVDGNLVSLPYDGTPKIKQAGRYIMVITSDQVIVTFDGREVVEITVPESYRATKKKNSLVGLCGNFDGDHRNDFVDFSGIQRSNVKEFASVFQTNKGLCSENFTPIPFYNPTGSDIFVYENAERICSIIETEAFKPCHDVLDPEVYKLICMQEVLHCNYDLRSDCICGALSQYSRVCLKLGKEIKWRTPALCPVTCKGDMQYYDCGSACPKMCDNLMSSTKCIADCVDGCHCPPDLYFDTATDRCIPRSQCSCYKDGVRYPHGSVRNGQCEDCTCNGGAWSCSKKPCAASCHIYGDPHIKTFDGKQYDMYGQCSYVLMDHCHYGTGKKEFEIIVKNSKCSDNTIYTSCVRSLLVNLTSINTRINFDSISDGSQNSRKYPLVTVNGVETSFVITDQYQIAIIGDENVVFQYQKTKFMIHWTSENIYITVGHEFENQTCGLCGTYNQNKQDDFHTRSDSVETSVTAFTQAWIYNDNDVNQDPLKCHSSLWEISEKPCQIYATNLPYAKDSCSIINNLSGPFAACHNVVPPSFHYESCLQDACKCQNCYCSVVSQYAKLCMDKGILVHGWRDETKECSMNCPAPKINRQCNTDVSGLTLKCPATCLDISTNDTDACSIRGCVEGCFCPEGYFEDNNQECVKKEKCPCFHNNLIYQFGETRQDRCNNCTCVGGKFECTNINCEGHCEEKGLQYSDCGLTCSNFKLTKQDLRCQSGCFCRDGKVMHENGSCVEPNTQCQCKEAEQFYNMGDTSPSDCAKVCNGDRTWKQLSGVDAKPQYDCAAFGQMHYRTFDGKMYKFDGGKCQYIMMSDCKKNGQSQFCDLLQANFNVRVRNTRCIDSYEQYMCKEVTIEMRMTDGSMAEIVLLQENVDVYHHETKLSFKKGNYPQPLKNVIDGLEIFKSGLFIIVRAYKLDYTVKYDQHNRVYVIPGVKHKWSGNFAGLCGNFNGKDEDDFQKLDNLPADNALQFAKSWTDEASSCSPPIDLDTCTANPEYLPWAQKGCNIIKTGNFTTCHKAVNPEPFVESCMQETCLCKSGGDCACFCSAVSAYVQECNRHGVPIYWRREGLCKLDCCDPCGHSYGYYADNKIPQTCNKEEKKCDPKERCCKGAIVEGCGCPEGTYDDGHHCQNITKEDNILCSSSIIQHTSSTMAPSIFSSYSISSTPQKTKTPLLSSTAELLSSSAIVNSIVTSQIQSSESIHLISTSMLPPSVATETLKVQTTLQSVFSTIVESSFSTLIISSIKSSENIQSTSVTESQKVKTSFVTEPTTTVFVTSITPPVTTVVASTAVPPPASSVETVVETSAEVYKTSSYLVSVSSESTELPPPTSYIETLYSTAFVHPTTSVEVPETSSSEYTESISTSVLPETSFIFITSTYSFIEPSSSIVEISSSTEFVLPTSSIEQTIIVESSTDVTESQKVKTSFVTEPTTTVFVTSITPPVTTVVASTAVPPPASSVETVVETSAEVYKTSSYLVSVSSESTELPPPTSYIETLYSTAFVHPTTSVEVPETSSSEYTESISTSVLPETSFISITSTYSFVEPSSIVEISSSAEFVLPTSSIEQTVIVESSTDVTESQKVKTSFVTEPTTTVFVTSITPPVTTVVASTAVPPPASSVETVVETSAEVYKTSSYLVLVSSESTELPPPTSYIETLYSTAFVHPTTSVEVPETSSSEYTESISTSVLPETSFISITSTYSFVEPSSIVEISSSAEFVLPTSSIEQTVIVESSTDVTESQKVKTSFVTEPTTTVFVTSITPPVTTVVASTAVPPPASSVETVVETSAEVYKTSSYLVSVSSESTELPPPTSYIETLYSTAFVHPTTSVEVPETSSSEYTESISTSVLPETSFISITSTYSFVEPSSIVEISSSAEFVLPTSSIEQTVIVESSTDVTESQKVKTSFVTEPTTTVFVTSITPPVTTVVASTAVPPPASSVETVVETSAEVYKTSSYLVLVSSESTELPPPTSYIETLYSTAFVHPTTSVEVPETSSSEYTESILTSVLPETSFISITSTYSFVEPSSIVEISSSAEFVLPTSSIEQTVIVESSTDVTESQKVKTSFVTEPTTTVFVTSITPPVTTVVASTAVPPPASSVETVVETSAEVYKTSSYLVSVSSESTELPPPTSYIETLYSTAFVHPTTSVEVPETSSSEYTESISTSVLPETSFISITSTYSFVEPSSIVEISSSAEFVLPTSSIEQTVIVESSTDVTESQKVKTSFVTEPTTTVFVTSITPPVTTVVASTAVPPPASSVETVVETSAEVYKTSSYLVSVSSESTELPPPTSYIETLYSTAFVHPTTSVEVPETSSSEYTESISTSVLPETSFISITSTYSFVEPSSIVEISSSAEFVLPTSSIEQTVIVESSTDVTESQKVKTSFVTEPTTTVFVTSITPPVTTVVASTAVPPPASSVETVVETSAEVYKTSSYLVSVSSESTELPPPTSYIETLYSTAFVHPTTSVEVPETSSSEYTESISTSVLPETSFIFITSTYSFIEPSSSIVEISSSTEFVLPTSSIEQTIIVESSTDVTESQKVKTSFVTEPTTTVFVTSITPPVTTVVASTAVPPPASSVETVVETSAEVYKTSSYLVSVSSESTELPPPTSYIETLYSTAFVHPTTSVEVPETSSSEYTESISTSVLPETSFIFITSTYSFIEPSSSIVEISSSTEFVLPTSSIEQTIIVESSTDVTESQKVKTSFVTEPTTTVFVTSITPPVTTVVASTAVPPPASSVETVVETSAEVYKTSSYLVSVSSESTELPPPTSYIETLYSTAFVHPTTSVEVPETSSSEYSESISTSVLPETSFIFITSTYSFIEPSSSIVEISSSTEFVLPTSSIEQTIIVESSTDVTESQKVKTSFVTEPTTTVFVTSITPPVTTVVASTAVPPPASSVETVVETSAEVYKTSSYLVSVSSESTELPPPTSYIETLYSTAFVHPTSSVEVPETSSSEYTESISTSVLPETSFIFITSTYSFIEPSSSIVEISSSTEFVLPTSSIEQTIIVESSTDVTESQKVKTSFVTEPTTTVFVTSITPPVTTVVASTAVPPPASSVETVVETSAEVYKTSSYLVTVSSESTELPPPTSYIETLYSTAFVHPTTSVEVPETSSSEYTESISTSVLPETSFIFITSTYSFVEPSSFIVEISSSTEFVLPTSSIEQTSESFSSTDFFTSFPSSTFVLPSPTSTFVFPSDLPLSTLPRSLLTDNIVTLSTTLSSSSFEVFKKSSSQKTLVFPTKSIPTKTTRLLQSSVLYISSAPPVTIVVASTAVPPPASSVETVVETSAEVYKTSSYLVSLSSESTELPPPTSYIETLYSTAFVHPTTSVEVPETSSSEYTESISTSVLPETSFISITSTYSFVEPSSSIVEISSSAEFVLPTSSIEQTVIVESSTDVTESQKVKTSFVTEPTTTVFVTSITPPVTTVVASTAVPPPASSVETVVETSAEVYKTSSYLVSVSSESTELPPPTSYIETLYSTAFVHPTTSVEVPETSSSEYTESISTSVLPETSFISITSTYSFVEPSSSILEISSSAEFVLPTSSIEQTVIVESSTDVTESQKVKTSFVTEPTTTVFVTSITPPVTTVVASTAVPPPASSVETVVETSAEVYKTSSYLVSVSSESTELPPPTSYIETLYSTAFVHPTTSVEVPETSSSEYTDSISTSVLPETSFISITSTYSFVEPSSSIVEISSSAEFVLPTSSIEQTVIVESSTDVTESQKVKTSFVTEPTTTVFVTSITPPVTTVVASTAVPPPASSVETVVETSAEVYKTSSYLVSVSSESTELPPPTSYIETLYSTAFVHPTTSVEVPETSSSEYTESISTSVLPETSFISITSTYSFVEPSSSIVEISSSAEFVLPTSSIEQTVIVESSTDVTESQKVKTSFVTEPTTTVFVTSITPPVTTVVASTAVPPPASSVETVVETSAEVYKTSSYLVSVSSESTELPPPTSYIETLYSTAFVHPTTSVEVPETSSSEYTESISTSVLPETSFISITSTYSFVEPSSSIVEISSSAEFVLPTSSIEQTVIVESSTDVTESQKVKTSFVTEPTTTVFVTSITPPVTTVVASTAVPPPASSVETVVETSAEVYKTSSYLVSVSSESTELPPPTSYIETLYSTAFVHPTTSVEVPETSSSEYTTVFVTSKSFSTISLGTSYISKVATSEAFSSNPGPQSTLRLFSISTFSSHFGTFSSTLKYSILPSISSISVVPTSSVFCPACFYRGSLYGVGESWQDARKCTNFTCTLVSNPCYPSNTSAQIEAKSEVCQPCPSGYISVTRPNQCCPNCIPSEKPFCDRKVFGMEKLVEEDSELGRCESTKKYLITGCGGFCDSTIKAAVGKRVFTPSCSCCQPLRVVSFNVPMVCEDGYRYTTIFHDIQSCNCSSSCHKKPDQIELIDTNEEKRTISFQKIAKLRNDGQQHQKNIIDHAFVHLKKRSH

Alignment with *H. sapiens* MUC2 (top), amino-terminal region:

```
Query  36    VCSTWGNFHYKTFDGDVFRFPGLCDYNFASDCRGSYKEFAVHLKRGPGQAEAPAGVESIL  95
              C       Y TFDG  ++    C Y    D   S   F + +   P          ++
Sbjct  419   TCYVHDKMQYSTFDGLKYQLNTGCSYLLVHD-TDSQNNFDIIINNDPKMNYNTTVKRTLD  477

Query  96    LTIKDDTIYLTRHLAVL-----NGAVVSTPHYSPGLLIEKSDAYTKVYSRAGLTLMWNRE  150
             +   +  I+L + +  L     +G +VS P Y     I+++  Y  V +   + + ++
Sbjct  478   IKADNKAIHLGQKIGDLFIVRVDGNLVSLP-YDGTPKIKQAGRYIMVITSDQVIVTFDGR  536

Query  151   DALMLEL-----DTKFRNHTCGLCGDYNGLQSYSEFLSDGVLFSPLEFGNMQKI----NQ  201
             + + + +      TK +N   GLCG+++G     +  +D V FS ++  N+++
Sbjct  537   EVVEITVPESYRATKKKNSLVGLCGNFDG-----DHRNDFVDFSGIQRSNVKEFASVFQT  591

Query  202   PDVVCED---PEEEVAPASCS----EHRAECERLLTAEAFADCQDLVPLEPYLRACQQDR  254
                +C +   P     P        E+      ++  EAF  C D++  E Y   C Q+
SbjCt  592   NKGLCSENFTPIPFYNPTGSDIFVYENAERICSIIETEAFKPCHDVLDPEVYKLICMQEV  651

Query  255   CRCPGG--DTCVCSTVAEFSRQCSHAGGRPGNWRTATLCPKTCPGNLVYLESGSPCMDTC  312
               C       C+C  ++++SR C   G +   WRT  LCP TC G++ Y + GS C   C
Sbjct  652   LHCNYDLRSDCICGALSQYSRVCLKLG-KEIKWRTPALCPVTCKGDMQYYDCGSACPKMC  710

Query  313   SHLEVSSLCEEHRMDGCFCPEGTVYDDIGDSGCVPVSQCHCRLHGHLYTPGQEITNDCEQ  372
              +L  S+ C    +DGC CP    +D   D  C+P SQC C   G  Y  G      CE
Sbjct  711   DNLMSSTKCIADCVDGCHCPPDLYFDTATDR-CIPRSQCSCYKDGVRYPHGSVRNGQCED  769

Query  373   CVCNAGRWVCKDLPCPGTCALEGGSHITTFDGKTYTFHGDCYYVLAK----GDHNDSYAL  428
             C CN G W C   PC  +C + G  HI TFDGK Y  +G C YVL      G     + +
Sbjct  770   CTCNGGAWSCSKKPCAASCHIYGDPHIKTFDGKQYDMYGQCSYVLMDHCHYGTGKKEFEI  829

Query  429   LGELAPCG-STDKQTCLKTVVLLADKKKNVVVFKS--DGSVLLNELQ-VNLPHVTASFSV  484
             + + + C  +T   +C++++++        + F S  DGS    +   V +  V  SF +
Sbjct  830   IVKNSKCSDNTIYTSCVRSLLVNLTSINTRINFDSISDGSQNSRKYPLVTVNGVETSFVI  889

Query  485   FRPSSYHIMVSMAIGVRLQVQLAPVM------QLFVTLDQASQGQVQGLCGNFNGLEGDD  538
                  Y I +     V  Q Q    M       +++T+    + Q  GLCG +N  + DD
Sbjct  890   --TDQYQIAIIGDENVVFQYQKTKFMIHWTSENIYITVGHEFENQTCGLCGTYNQNKQDD  947

Query  539   FKTASGLVEATGAGFANTWKAQSS--------CHDKL-DWLDDPCSLNIESANYAEHWCS  589
             F T S  VE +   F   W    +        CH  L +  + PC +   +  YA+  CS
Sbjct  948   FHTRSDSVETSVTAFTQAWIYNDNDVNQDPLKCHSSLWEISEKPCQIYATNLPYAKDSCS  1007

Query  590   LLKKTETPFGRCHSAVDPAEYYKRCKYDTCNCQNNEDCLCAALSSYARACTAKGVMLWGW  649
             ++     PF  CH+ V P+ +Y+ C  D C CQN   C C+ +S YA+ C  KG+++ GW
Sbjct  1008  IINNLSGPFAACHNVVPPSFHYESCLQDACKCQN---CYCSVVSQYAKLCMDKGILVHGW  1064

Query  650   REHVCNKDVGSCPNSQVF------LYNLT-TCQQTCRSLSEADSHCLEGFAPVDGCGCPD  702
             R+    +   +CP  ++       +  LT  C  TC  +S  D+        V+GC CP+
Sbjct  1065  RDET-KECSMNCPAPKINRQCNTDVSGLTLKCPATCLDISTNDTDACSIRGCVEGCFCPE  1123

Query  703   HTFLDEKGRCVPLAKCSCYHRGLYLEAGDVVVRQEERCVCRDGRLHCRQIRLIGQSCTAP  762
               F D    CV   KC C+H  L  + G+    +   C C  G+  C  I   G
Sbjct  1124  GYFEDNNQECVKKEKCPCFHNNLIYQFGETRQDRCNNCTCVGGKFECTNINCEGHCEEKG  1183

Query  763   KIHMDCSNLTALATSKPRALSCQTLAAGYYHTECVSGCVCPDGLMDDGRGGCVV-EKECP  821
               + DC             L+C           C SGC C DG +    G CV    +C
Sbjct  1184  LQYSDC------------GLTCSNFKLTKQDLRCQSGCFCRDGKVMHENGSCVEPNTQCQ  1231

Query  822   CVHNNDLYSSGAKIKVDC-NTCTCKR--GRWVCTQAVCHGTCSIYGSGHYITFDGKYYDF  878
             C      Y+ G     DC   C   R   +     A     C+ +G  HY TFDGK Y F
Sbjct  1232  CKEAEQFYNMGDTSPSDCAKVCNGDRTWKQLSGVDAKPQYDCAAFGQMHYRTFDGKMYKF  1291

Query  879   DG-HCSYVAVQDYCGQNSSLGSFSIITENVPCGTTGVTCSKAIKIFMGR---TELKLED-  933
             DG  C Y+ + D C +N       ++  N         C  + + +M +    E+++ D
Sbjct  1292  DGGKCQYIMMSD-CKKNGQSQFCDLLQANFNVRVRNTRCIDSYEQYMCKEVTIEMRMTDG  1350

Query  934   --KHRVVIQR--DEGHHVAYTTREVGQY----------LVVESSTGIIVI----------  969
                  V++Q   D  HH    + + G Y          L +  S   I++
Sbjct  1351  SMAEIVLLQENVDVYHHETKLSFKKGNYPQPLKNVIDGLEIFKSGLFIIVRAYKLDYTVK  1410

Query  970   WDKRTTVFIKLAPSYK--GTVCGLCGNFDHRSNNDFTTRDHMVVSSELDFGNSWKEAPTC  1027
             +D+   V++     +K  G   GLCGNF+ +  +DF   D++   + L F  SW +  +
Sbjct  1411  YDQHNRVYVIPGVKHKWSGNFAGLCGNFNGKDEDDFQKLDNLPADNALQFAKSWTDEASS  1470

Query  1028  PDVSTNPEPCSLNPHRRSWAEKQCSILKSSVFSICHSKVDPKPFYEACVHDSCSCDTGGD  1087
                  + + C+ NP    WA+K C+I+K+  F+ CH  V+P+PF E+C+ ++C C +GGD
Sbjct  1471  CSPPIDLDTCTANPEYLPWAQKGCNIIKTGNFTTCHKAVNPEPFVESCMQETCLCKSGGD  1530

Query  1088  CECFCSAVASYAQECTKEGACVFWRTPDLCPIFC  1121
             C CFCSAV++Y QEC + G  ++WR   LC + C
Sbjct  1531  CACFCSAVSAYVQECNRHGVPIYWRREGLCKLDC  1564
```

Alignment with *H. sapiens* MUC2 (bottom), carboxy-terminal region:

```
Query  5168  PNGCCKTCTPRNE---TRVPCSTVPVTTEVSYAG---CTKTVLMNHCSGSCGTFVMYSAK  5221
             PN CC  C P  +    R       +  E S  G    TK  L+  C G C + +  +
Sbjct  4766  PNQCCPNCIPSEKPFCDRKVFGMEKLVEEDSELGRCESTKKYLITGCGGFCDSTIKAAVG  4825

Query  5222  AQALDHSCSCCKEEKTSQREVVLSCPNGGSLTHTYTHIESCQCQ-------DTVCGLPTG  5274
              +    SCSCC+  +     V + C +G   T  +  I+SC C        D +  + T
Sbjct  4826  KRVFTPSCSCCQPLRVVSFNVPMVCEDGYRYTTIFHDIQSCNCSSSCHKKPDQIELIDTN  4885

Query  5275  TSRR  5278
               +R
Sbjct  4886  EEKR  4889
```
