## Supplementary material for "From corals to humans: the ancient origins of mucus?": Mucin data: README.md

# Supplementary Data S20

## Sequence correspondence at candidate mucin assembly sites

This supplement documents annotated pairwise sequence comparisons for three existing cnidarian candidates and verifies their residue coordinates against the sequences used in the manuscript. The comparisons support predicted disulfide-linked assembly through correspondence to vertebrate assembly-site cysteines. They do not measure cnidarian disulfide connectivity, oligomerisation, secretion, glycosylation or gel formation, and do not establish functional differences between the candidate types.

| Candidate | Current type | N-terminal candidate sites | C-terminal CTCK pair |
| --- | --- | --- | --- |
| Hydra vulgaris XP_047137778.1 | iMucAB | C1531 aligns with human MUC2 C1088 | C4833/C4835 align with MUC2 C5229/C5231 |
| Hydra vulgaris XP_047137084.1 | iMucB | C1406 aligns with MUC2 C1088; C1442 with MUC2 C1130 is tentative | C3049/C3051 align with human VWF C2771/C2773 |
| Galaxea fascicularis gfas1.m1.5351.m1 | iMucB | C981 aligns with human MUC5AC C1132; C1021 with MUC5AC C1174 is tentative | C2781/C2783 align with MUC5AC C5579/C5581 |

All coordinates in this table are one-based positions in the full archived cnidarian sequences or the checked UniProt reference sequences. A slash separates two candidate residues; it does not specify a bond between those residues within a monomer. The VWF reference pair makes reciprocal interchain bonds. The homologous cnidarian bonding pattern is a prediction, not an observed result.

## Evidence and interpretation

The three full cnidarian sequences embedded in the original DOCXs match the archived catalogue sequences exactly, including their lengths of 4923, 3099 and 2846 amino acids. All 68 cnidarian alignment rows and all 68 vertebrate reference rows have unique exact matches to the relevant full sequences. The 11 red-highlighted positional correspondences are extracted from the supplied alignments rather than selected by a new search. All six C-terminal candidate cysteines fall inside the existing accepted PROSITE CTCK intervals in S9; these annotations were not changed.

MUC2 C1088/C1130 participate in intermolecular D3 disulfides (Javitt et al., 2020). The corresponding MUC5AC C1132/C1174 interface is described by Trillo-Muyo et al. (2025); that study notes partial reduction of the C1132 bond in the experimental structure. VWF C2771 and C2773 form reciprocal interchain disulfides in the experimental CTCK dimer (Zhou and Springer, 2014). Gallego et al. (2023) discuss related mucin CTCK assembly; their MUC2 C-terminal model combines experimental and predicted structural information. Transfer from vertebrate reference sites to cnidarian candidates remains homology-based.

The original notes identify the second N-terminal match in Hydra iMucB and Galaxea iMucB as less secure because the surrounding sequence is divergent. These two cysteines are retained as tentative positional correspondences; an intra- versus intermolecular role is not assigned. The Galaxea notes also propose a shifted third C-terminal cysteine outside the main alignment. That suggestion is preserved in the original document but is not included among the 11 verified aligned-site correspondences or used to claim a complete three-bond CTCK interface. Likewise, tentative accessory-domain suggestions in the source notes are not promoted into the accepted domain maps.

The subset comprises one iMucAB and two iMucB records. It contains no iMucA representative and is not a survey of assembly cysteines across all 42 proteins. The original tree topologies, support values, category assignments and domain coordinates remain unchanged.

## Source records and coordinate conventions

The three annotated comparisons are in `original_notes/`. Two interpretive passages in the Galaxea document use Deborah Fass’s wording for publication. Its sequences, alignment rows, residue highlights and coordinates are unchanged. Their DOCX creator metadata identifies Deborah Fass, and the manuscript acknowledges the annotated comparisons. File metadata is retained as provenance rather than an independent authorship or permission record. The supplied comparisons do not record alignment software, parameters, E-values or original vertebrate accession versions. No new alignment was inferred for this supplement.

Current UniProt sequences Q02817 (MUC2, sequence version 3), P98088 (MUC5AC, sequence version 4) and P04275 (VWF, sequence version 4), retrieved on 19 November 2026, independently anchor the displayed reference rows. Exact sequence correspondence does not identify the historical accession release originally used. Source URLs, headers and file hashes accompany the FASTAs.

Two presentational inconsistencies in the source notes are resolved in the derived tables:

- The C-terminal heading in XP_047137778.docx identifies human MUC2 as the bottom row. Exact sequence matches establish that human MUC2 is Query/top and Hydra is Sbjct/bottom.
- The final Hydra C-terminal Query row in XP_047137084.docx begins at fragment position 61 but ends with the full-protein coordinate 3086. Its calculated fragment endpoint is 85. The fragment-to-full offset is +3001, making the highlighted sites C3049/C3051.

The Galaxea C-terminal candidate offset is +2730. The VWF and MUC5AC C-terminal reference offsets are +2706 and +4573, respectively. All other displayed start coordinates match full-sequence numbering. Original strings and alignments are retained; only the derived crosswalk and normalised text display use corrected labels/full coordinates.

## Contents and reproducibility

- `original_notes/`: three annotated DOCXs, including the publication wording for Galaxea.
- `inputs/`: the three unchanged catalogue sequences and their existing S9 CTCK annotations.
- `reference_sequences/`: checked UniProt FASTAs and source metadata.
- `results/Assembly_cysteine_crosswalk.csv`: all 11 selected aligned-site correspondences, including original and full coordinates, exact source paragraphs and interpretation.
- `results/Alignment_row_mapping.csv`: all 136 source rows, original endpoints, exact full-sequence matches and offsets.
- `results/Alignment_blocks_full_coordinates.txt`: the supplied aligned strings with sequence-verified labels and full coordinates; no new alignment.
- `results/Sequence_verification.csv`, `Coordinate_offsets.csv`, `Original_note_discrepancies.csv` and `Verification_summary.json`: exact checks and scope.
- `scripts/verify_assembly_comparisons.py`: Python 3 standard-library-only offline verification.

From the extracted supplement directory, run:

    python scripts/verify_assembly_comparisons.py --package . --output audit_rerun

This reproduces the CSV/JSON/text outputs from the archived DOCXs and FASTAs. It performs exact sequence matching and coordinate arithmetic only. It does not perform a new alignment, domain search, structure prediction, disulfide prediction or experiment.

## References and attribution

Javitt et al. (2020). Assembly mechanism of mucin and von Willebrand factor polymers. Cell 183, 717–729.e16. https://doi.org/10.1016/j.cell.2020.09.021

Trillo-Muyo et al. (2025). Structure of the MUC5AC VWD3 assembly responsible for the formation of net-like mucin polymers. EMBO Reports 26, 1457–1471. https://doi.org/10.1038/s44319-025-00395-8

Zhou and Springer (2014). Highly reinforced structure of a C-terminal dimerization domain in von Willebrand factor. Blood 123, 1785–1793. https://doi.org/10.1182/blood-2013-11-523639

Gallego et al. (2023). The intestinal MUC2 mucin C-terminus is stabilized by an extra disulfide bond in comparison to von Willebrand factor and other gel-forming mucins. Nature Communications 14, 1969. https://doi.org/10.1038/s41467-023-37666-8

Original comparison notes, public source sequences and database records retain their original attribution and rights. No ownership of third-party material is claimed. The parent package's RIGHTS_AND_ATTRIBUTION.md distinguishes author-created outputs from third-party materials. No article PDFs or copied literature figures are redistributed here.
