## Supplementary material for "From corals to humans: the ancient origins of mucus?": Mucin data: verify_assembly_comparisons.py

```
#!/usr/bin/env python3
"""Verify archived pairwise comparisons and map highlighted sites. Python 3 stdlib only.

No alignment, structure prediction, domain search or disulfide-bond prediction is run.
Use: python scripts/verify_assembly_comparisons.py --package . --output audit_rerun
"""
from pathlib import Path
from zipfile import ZipFile
from xml.etree import ElementTree as E
import argparse, csv, hashlib, json, re

NS={'w':'http://schemas.openxmlformats.org/wordprocessingml/2006/main'}
W='{'+NS['w']+'}'
CONFIG=[
 {'file':'XP_047137778.docx','protein':'XP_047137778.1','species':'Hydra vulgaris','type':'iMucAB','own':['Sbjct','Sbjct'],'reference':['MUC2','MUC2']},
 {'file':'XP_047137084.docx','protein':'XP_047137084.1','species':'Hydra vulgaris','type':'iMucB','own':['Sbjct','Query'],'reference':['MUC2','VWF']},
 {'file':'gfas1.m1.5351.m1.docx','protein':'gfas1.m1.5351.m1','species':'Galaxea fascicularis','type':'iMucB','own':['Query','Query'],'reference':['MUC5AC','MUC5AC']}
]
ACCESSIONS={'MUC2':'Q02817','MUC5AC':'P98088','VWF':'P04275'}
EXPECTED={'XP_047137778.1':[1531,4833,4835],'XP_047137084.1':[1406,1442,3049,3051],'gfas1.m1.5351.m1':[981,1021,2781,2783]}
def fasta(path):
    out={}
    for line in path.read_text().splitlines():
        if line.startswith('>'):key=line[1:].split()[0];out[key]=''
        else:out[key]+=line.strip()
    return out
def writecsv(path, rows):
    with path.open('w',newline='') as f:
        w=csv.DictWriter(f,fieldnames=list(rows[0]));w.writeheader();w.writerows(rows)
def sha(b):return hashlib.sha256(b).hexdigest()
def docx(path):
    with ZipFile(path) as z:
        root=E.fromstring(z.read('word/document.xml'))
        meta=E.fromstring(z.read('docProps/core.xml'))
    metadata={x.tag.split('}')[-1]:x.text for x in meta}
    paras=[]
    for p in root.findall('./w:body/w:p',NS):
        text='';colours=[]
        for r in p.findall('.//w:r',NS):
            h=r.find('./w:rPr/w:highlight',NS)
            highlight=h.get(W+'val','') if h is not None else ''
            s=''.join(t.text or '' for t in r.findall('w:t',NS))
            text+=s;colours.extend([highlight]*len(s))
        paras.append((text,colours))
    return paras,metadata
def exact_start(fragment,full):
    hits=[m.start()+1 for m in re.finditer(re.escape(fragment),full)]
    assert len(hits)==1,(fragment,hits)
    return hits[0]
def parse_row(text,colours,index,region):
    m=re.fullmatch(r'(Query|Sbjct)\s+(\d+)\s+([A-Z-]+)\s+(\d+)\s*',text,re.I)
    if not m:return None
    side,start,aln,end=m.groups();start=int(start);end=int(end)
    reds=[j for j in range(len(aln)) if colours[m.start(3)+j]=='red']
    return {'side':side.lower(),'reported_start':start,'reported_end':end,'aligned_sequence':aln,'ungapped':aln.replace('-',''),'red_columns':reds,'paragraph_1_based':index+1,'region':region}
def coords(row):
    pos=row['matched_start'];out=[]
    for aa in row['aligned_sequence']:
        if aa=='-':out.append(None)
        else:out.append(pos);pos+=1
    return out
def main():
    ap=argparse.ArgumentParser();ap.add_argument('--package',type=Path,default=Path('.'));ap.add_argument('--output',type=Path,default=Path('audit_rerun'));args=ap.parse_args()
    root=args.package.resolve();out=args.output;out.mkdir(parents=True,exist_ok=True)
    source=fasta(root/'inputs/Selected_cnidarian_sequences.fasta')
    references={name:next(iter(fasta(root/'reference_sequences'/(name+'.fasta')).values())) for name in ACCESSIONS}
    ctck={r['Protein identifier']:r for r in csv.DictReader((root/'inputs/Existing_CTCK_annotations.csv').open())}
    sites=[];rowsout=[];sequences=[];offsets=[];issues=[];aligned=[];allpairs=0
    for cfg in CONFIG:
        path=root/'original_notes'/cfg['file'];paras,metadata=docx(path)
        embedded=max((t for t,c in paras if re.fullmatch('[A-Z]+',t)),key=len)
        assert embedded==source[cfg['protein']]
        sequences.append({'protein':cfg['protein'],'species':cfg['species'],'type':cfg['type'],'length_aa':len(embedded),'sequence_sha256':sha(embedded.encode()),'exact_catalogue_match':True,'original_file':cfg['file'],'original_file_sha256':sha(path.read_bytes()),'creator_metadata':metadata.get('creator',''),'created_metadata':metadata.get('created',''),'last_modified_by_metadata':metadata.get('lastModifiedBy',''),'prosite_ctck_start':ctck[cfg['protein']]['PROSITE start (aa)'],'prosite_ctck_end':ctck[cfg['protein']]['PROSITE end (aa)']})
        parsed=[];region=0
        for i,(text,colours) in enumerate(paras):
            if re.match(r'^(Alignment with.*carboxy-terminal|Carboxy-terminal)',text):region=1
            row=parse_row(text,colours,i,region)
            if row:
                row['is_candidate']=row['side']==cfg['own'][region].lower()
                full=embedded if row['is_candidate'] else references[cfg['reference'][region]]
                row['matched_start']=exact_start(row['ungapped'],full)
                row['matched_end']=row['matched_start']+len(row['ungapped'])-1
                row['calculated_reported_end']=row['reported_start']+len(row['ungapped'])-1
                row['offset']=row['matched_start']-row['reported_start']
                if row['reported_end']!=row['calculated_reported_end']:
                    issues.append({'protein':cfg['protein'],'original_file':cfg['file'],'paragraph_1_based':i+1,'issue':'Mixed fragment/full numbering at printed endpoint','original':str(row['reported_end']),'normalised':str(row['calculated_reported_end'])+' in fragment numbering; '+str(row['matched_end'])+' in full protein','resolution':'Original DOCX preserved; derived rows use sequence-verified full coordinates.'})
                parsed.append(row)
                rowsout.append({'protein':cfg['protein'],'region':'N-terminal' if region==0 else 'C-terminal','molecule':'candidate' if row['is_candidate'] else cfg['reference'][region],'paragraph_1_based':i+1,'row_label':row['side'],'reported_start':row['reported_start'],'reported_end':row['reported_end'],'calculated_reported_end':row['calculated_reported_end'],'verified_full_start':row['matched_start'],'verified_full_end':row['matched_end'],'constant_offset':row['offset'],'exact_sequence_match':True,'aligned_sequence':row['aligned_sequence']})
        assert len(parsed)%2==0
        aligned.append('>'+cfg['protein']+' | '+cfg['species']+' | '+cfg['type'])
        for reg in [0,1]:
            for candidate in [True,False]:
                matches=[r for r in parsed if r['region']==reg and r['is_candidate']==candidate]
                off={r['offset']for r in matches};assert len(off)==1
                offsets.append({'protein':cfg['protein'],'region':'N-terminal' if reg==0 else 'C-terminal','molecule':'candidate' if candidate else cfg['reference'][reg],'offset_added_to_reported_starts':next(iter(off)),'matched_alignment_rows':len(matches),'all_rows_exact_unique_matches':True})
        for a,b in zip(parsed[::2],parsed[1::2]):
            assert a['region']==b['region'] and a['is_candidate']!=b['is_candidate']
            own,ref=(a,b)if a['is_candidate']else(b,a);reg=own['region'];allpairs+=1
            assert len(own['aligned_sequence'])==len(ref['aligned_sequence'])
            ca,cr=coords(own),coords(ref)
            assert set(own['red_columns'])==set(ref['red_columns'])
            aligned.extend(['Region: '+('N-terminal' if reg==0 else 'C-terminal')+'; original paragraphs '+str(a['paragraph_1_based'])+'/'+str(b['paragraph_1_based']),f"Candidate {own['matched_start']:5d} {own['aligned_sequence']} {own['matched_end']}",f"{cfg['reference'][reg]:9s} {ref['matched_start']:5d} {ref['aligned_sequence']} {ref['matched_end']}",''])
            for j in own['red_columns']:
                assert own['aligned_sequence'][j]==ref['aligned_sequence'][j]=='C'
                n=ca[j];nr=cr[j]
                weak=(cfg['protein'],n) in [('XP_047137084.1',1442),('gfas1.m1.5351.m1',1021)]
                if reg==1:assert int(ctck[cfg['protein']]['PROSITE start (aa)'])<=n<=int(ctck[cfg['protein']]['PROSITE end (aa)'])
                sites.append({'protein':cfg['protein'],'species':cfg['species'],'type':cfg['type'],'region':'N-terminal'if reg==0 else 'C-terminal CTCK','candidate_residue':'C'+str(n),'candidate_position_full':n,'reference_protein':cfg['reference'][reg],'checked_reference_accession':ACCESSIONS[cfg['reference'][reg]],'reference_residue_full':'C'+str(nr),'reference_position_original':ref['reported_start']+sum(c!='-'for c in ref['aligned_sequence'][:j]),'candidate_position_original':own['reported_start']+sum(c!='-'for c in own['aligned_sequence'][:j]),'original_candidate_paragraph_1_based':own['paragraph_1_based'],'original_reference_paragraph_1_based':ref['paragraph_1_based'],'alignment_column_1_based':j+1,'interpretation':'Tentative additional N-terminal assembly-site correspondence; local divergence prevents assigning intra- versus intermolecular bonding.'if weak else 'Conserved candidate assembly-site correspondence; exact cnidarian bonding is untested.','reference_basis':('Javitt et al. 2020; MUC2 D3 intermolecular cysteine'if cfg['reference'][reg]=='MUC2' else 'Trillo-Muyo et al. 2025; MUC5AC D3 intermolecular cysteine')if reg==0 else 'VWF CTCK interchain disulfides experimentally resolved by Zhou and Springer 2014; mucin CTCK comparison discussed by Gallego et al. 2023. Mucin reference-site transfer is homology-based.'})
        found=[r['candidate_position_full']for r in sites if r['protein']==cfg['protein']]
        assert found==EXPECTED[cfg['protein']],(cfg['protein'],found)
    issues.append({'protein':'XP_047137778.1','original_file':'XP_047137778.docx','paragraph_1_based':88,'issue':'C-terminal heading reverses top/bottom reference label','original':'Human MUC2 described as bottom','normalised':'Query/top is human MUC2; Sbjct/bottom is Hydra','resolution':'Exact matches to both full sequences resolve row identity; original DOCX unchanged.'})
    summary={'selected_proteins':3,'candidate_types':['iMucAB','iMucB'],'candidate_sequence_matches':3,'candidate_alignment_rows':allpairs,'reference_alignment_rows':allpairs,'all_alignment_rows_match_exactly':True,'highlighted_correspondences':len(sites),'tentative_additional_N_terminal_sites':2,'C_terminal_pairs_in_existing_accepted_CTCK_intervals':3,'unperformed':['new alignment','domain reannotation','new structure prediction','experimental disulfide mapping','polymer or gel-formation assay'],'scope':'Three supplied annotated comparisons only; original software/parameters and historical reference accession versions unrecorded. Current UniProt sequences verify exact reference-row mapping, not original retrieval history.'}
    assert allpairs==68 and len(sites)==11
    for name,data in [('Sequence_verification.csv',sequences),('Alignment_row_mapping.csv',rowsout),('Coordinate_offsets.csv',offsets),('Assembly_cysteine_crosswalk.csv',sites),('Original_note_discrepancies.csv',issues)]:writecsv(out/name,data)
    (out/'Alignment_blocks_full_coordinates.txt').write_text('Supplied aligned strings are retained; only labels and residue coordinates are normalised. No new alignment was inferred. Positions are one-based inclusive.\n\n'+'\n'.join(aligned)+'\n')
    (out/'Verification_summary.json').write_text(json.dumps(summary,indent=2)+'\n');print(json.dumps(summary,indent=2))
if __name__=='__main__':main()
```
