## Supplementary material for "From corals to humans: the ancient origins of mucus?": Mucin data: README.txt

TYPE LABEL CURATION — 19 November 2026

The candidate collection was assembled in 2023 (author correction). Later retrieval and verification dates remain as recorded.

Current labels
Two records meet the iMucA pattern, two meet iMucAB and five meet iMucB. The corresponding sequence groups additionally contain three A-like, five AB-like and eleven B-like records. Ten previously unsuffixed labels change. Prefix membership is retained: this is qualification of architecture, not a change to the analysed sequence groups. The five unassigned tree records and nine records not analysed in the trees are not given new group memberships.

Strict operational criteria
An unsuffixed label requires three accepted VWD/C8 pairs in N-to-C order, a standard PROSITE-supported CTCK after the three pairs and ending within the final 10% of the record, and at least one S17 PTS-rich window. Length and composition of the qualifying PTS region may vary; identical repeats are not required. The accepted TIL pattern is one region after C8-1 for A, one after C8-1 and one between C8-2 and VWD-3 for AB, or one after C8-1 and two between C8-2 and VWD-3 for B. B additionally requires a later accepted TIL after C8-3; its distance is recorded in S19 and it is NOT automatically assigned to the third VWD assembly. Extra downstream B TILs are allowed. A/AB require no additional accepted TIL after the third C8. Overlapping TIL calls count once. Accessory LDLRA/F5/8 multiplicity is descriptive, not a universal eligibility requirement.

A conservative span screen requires each VWD/C8 and first-two-region TIL profile alignment to span at least 80% of the longest aligned consensus found for that same profile in the archived S10 reports (VWD 156, C8 68, TIL 55 and TIL_OTOGL_Mucin 53 positions). These are ARCHIVED ALIGNMENT SPANS, not claimed full HMM lengths or independently verified structural boundaries. Core matches reaching a record boundary and explicitly partial source records also require '-like'. This screen is a disclosed post hoc curation convention, not a validated biological completeness test. Using 70% gives the same unsuffixed set; 90% additionally qualifies the two Hydra AB isoforms because of the shorter accepted TIL alignment. The 80% primary convention is applied uniformly; no domain call is changed.

'-like' means the available evidence does not establish the whole reference pattern. Reasons distinguish recorded truncation, missing accepted calls, abbreviated profile recognition and lack of a qualifying PTS window. Missing calls do not prove biological absence; a model labelled 'full length' is not experimental confirmation. KXJ12647.1 has a first VWD alignment spanning 59/156 archived consensus positions; the biological extent remains unresolved. Galaxea gfas1.m1.5351.m1 has an abbreviated first VWD match at residues 1–83, reaching the record boundary. Both retain their B-group membership and useful downstream evidence. Hydra XP_047137084.1 is B-like because it lacks the second accepted TIL of the B second-region pair; its CTCK and assembly-cysteine comparisons remain valid.

Scope and provenance
The A/AB distinction remains an accepted-profile convention. S18 supports retained TIL-like folds in weak A regions and does not establish biological TIL copy-number differences. Strict suffixes do not change the five-record A sequence group, the sixteen-record B group tested in the expanded tree or the seven-record AB category. Group-wide counts always include '-like' records.

Current_type_assignments.csv covers all 42 records and lists every qualification. Core_profile_alignment_spans.csv is transcribed from S10. Current_tree_tip_crosswalk.csv maps all 85 original NJ tip IDs. Trees_with_current_labels contains label-only exports and PDF displays of the two original NJ and fifteen archived ML trees. Tree_label_verification.csv records source and output hashes; substituting the original stable tip IDs reconstructs each original tree exactly, including every branch length and support value. These are presentation exports, not new inference, bootstrap resampling, realignment or domain annotation.

S1–S20 remain unchanged as original analysis records, including their historical labels, notes and illustrative figures. S21 is authoritative for current suffixes and supersedes conflicting historical label/year statements. Numerical domain intervals, sequences, PTS spans, alignment residues and tree support are unchanged. The new Figure 6 uses Actinia XP_031570800.1 as the full-pattern B example; Galaxea remains in Figures 2–5 and S20 with its current B-like qualification.

Reproduce the curation from the complete repository package (Python 3 standard library):
  python Source/audit_type_labels.py --package . --output type_label_audit_rerun
This reads historical input labels from S17 and the unmodified S9/S10 evidence. Full-pattern does not mean experimentally proven folding, glycosylation or function.
