## Supplementary material for "From corals to humans: the ancient origins of mucus?": Mucin data: NJ_Tree1.pdf

### NJ_Tree1
NJ standard bootstrap percentages

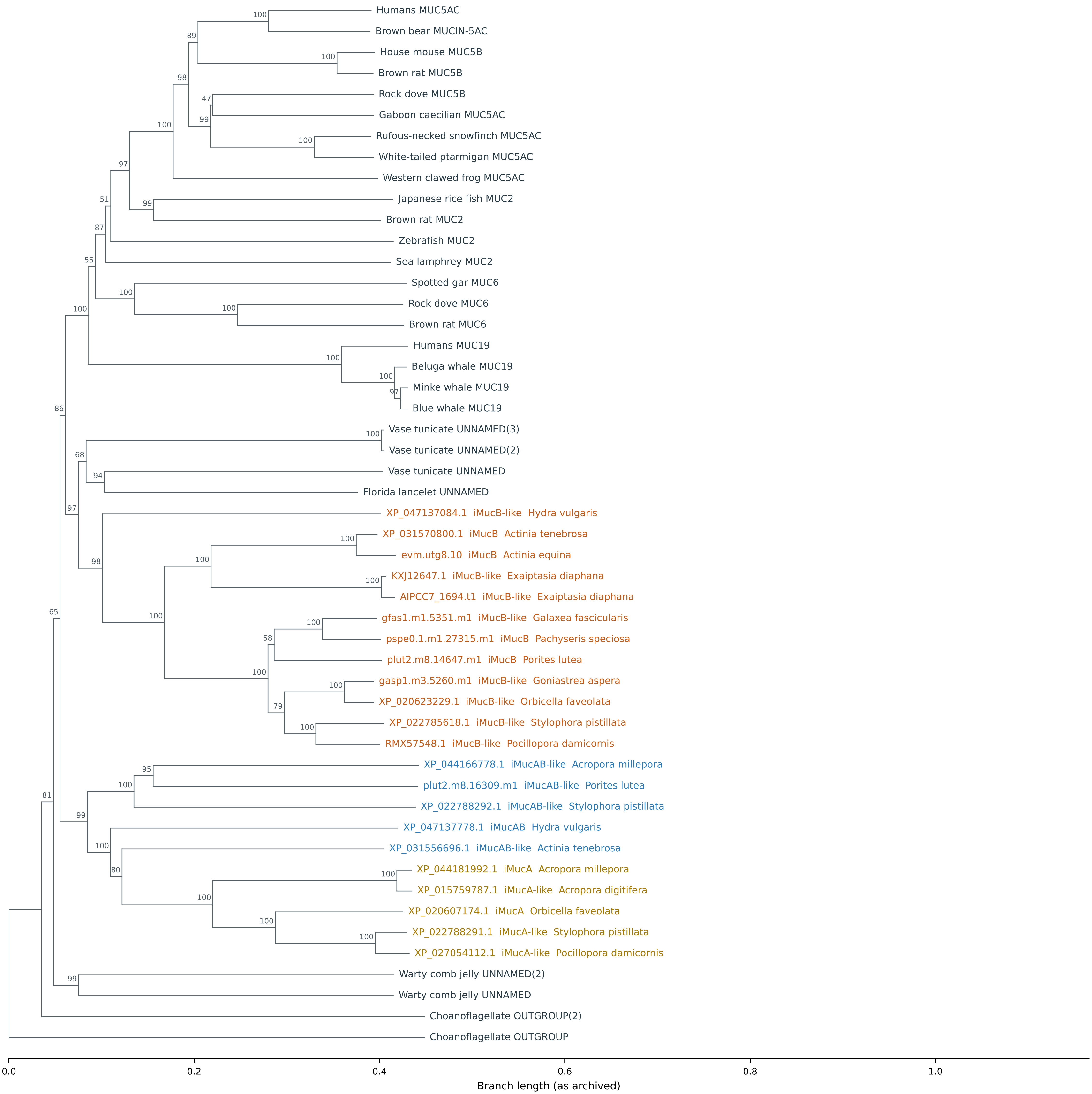


Current type labels (S21). Original branching, lengths and support retained; display rooting is not a new evolutionary inference.
