## Supplementary material for "From corals to humans: the ancient origins of mucus?": Mucin data: S15_tree2_full_no_outgroups.pdf

S15_tree2_full_no_outgroups
ML support: SH-aLRT / UFBoot2 + BNNI (%)

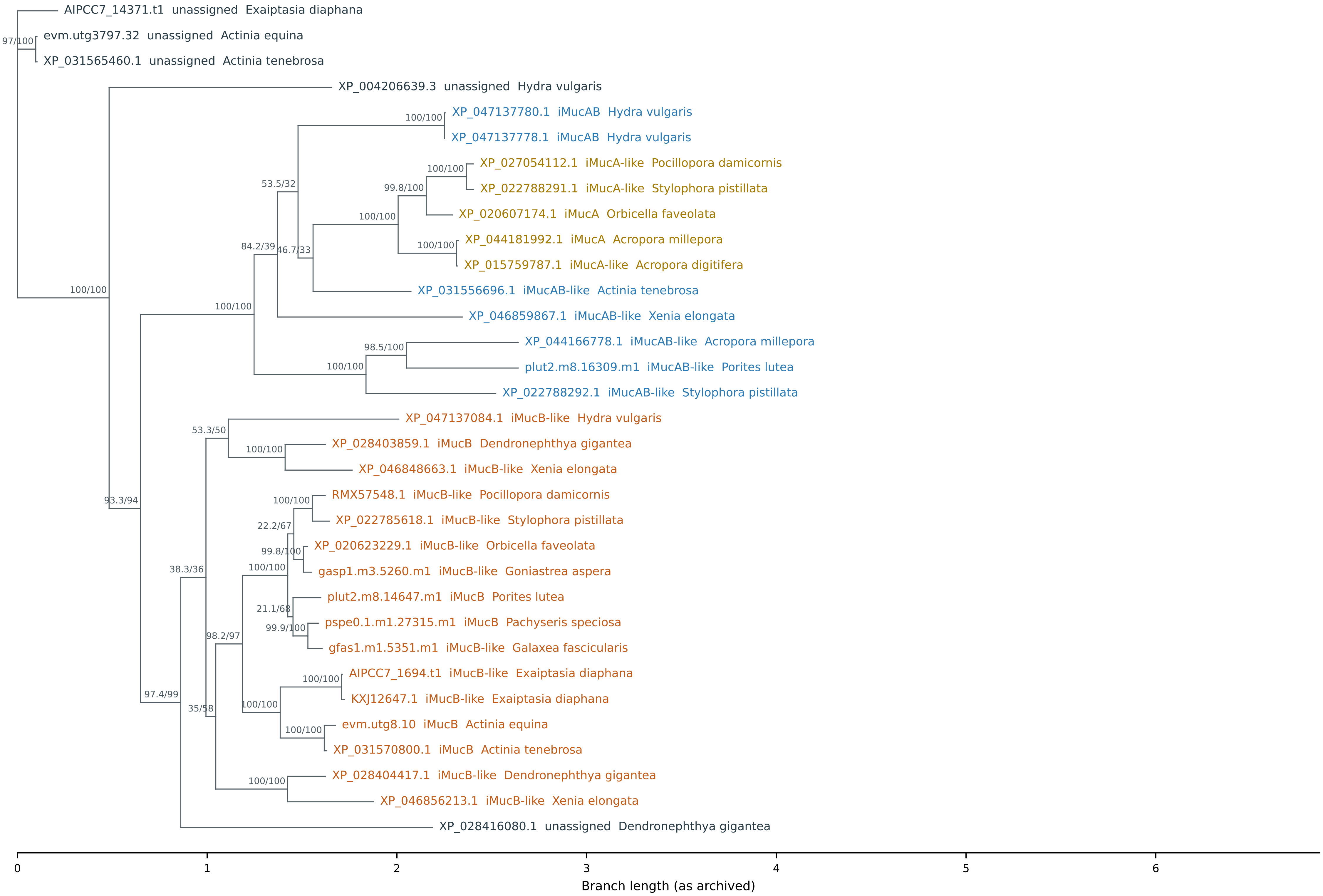


Current type labels (S21). Original branching, lengths and support retained; display rooting is not a new evolutionary inference.
