## Supplementary material for "From corals to humans: the ancient origins of mucus?": Mucin data: S19_einsi_full_C20.pdf

### S19_einsi_full_C20
ML support: SH-aLRT / UFBoot2 + BNNI (%)

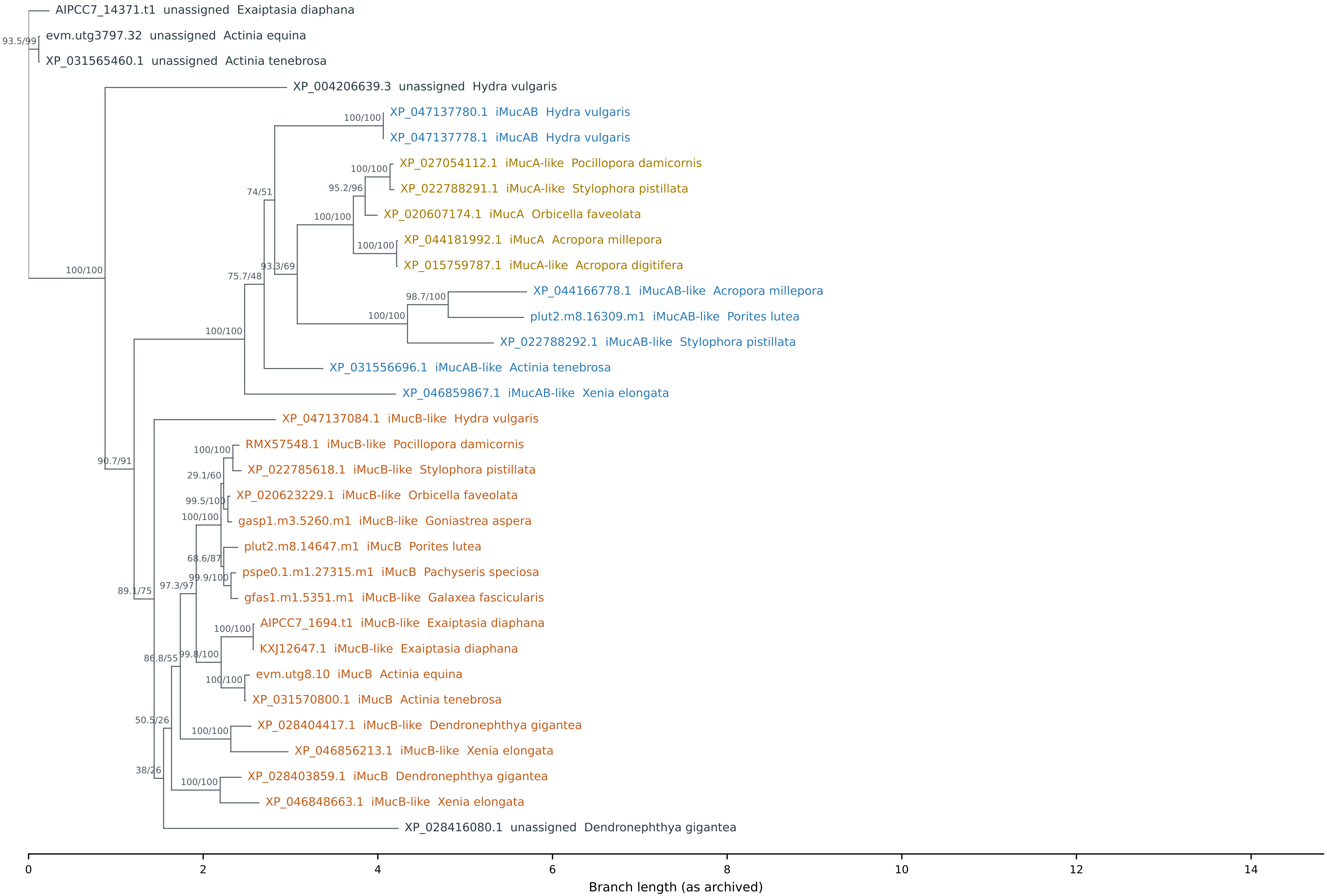



Current type labels (S21). Original branching, lengths and support retained; display rooting is not a new evolutionary inference.
