## Supplementary figures and images for "From corals to humans: the ancient origins of mucus?"

### einsi_full_tree.png

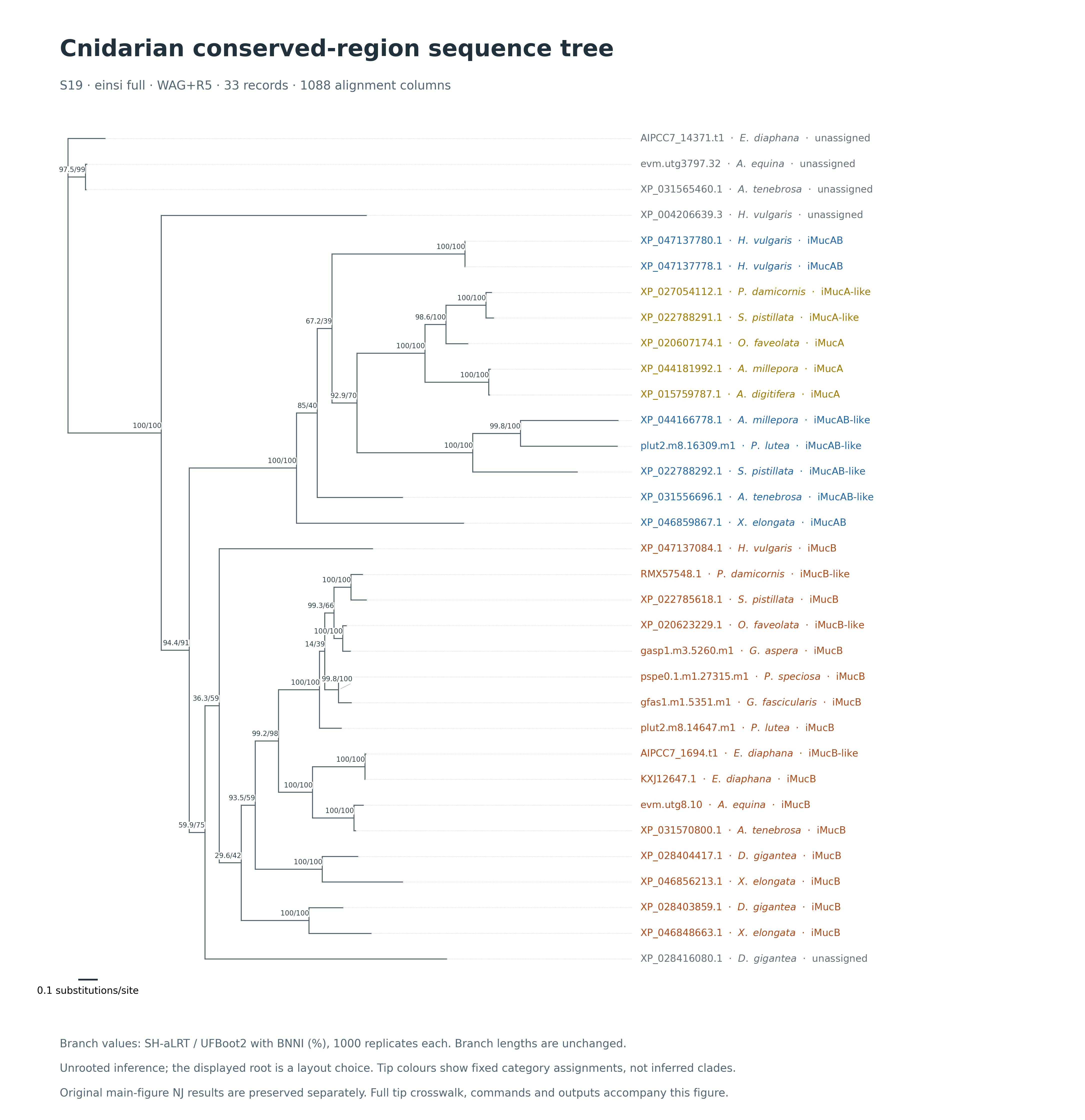

### einsi_no_AIP_occupancy80_tree.png

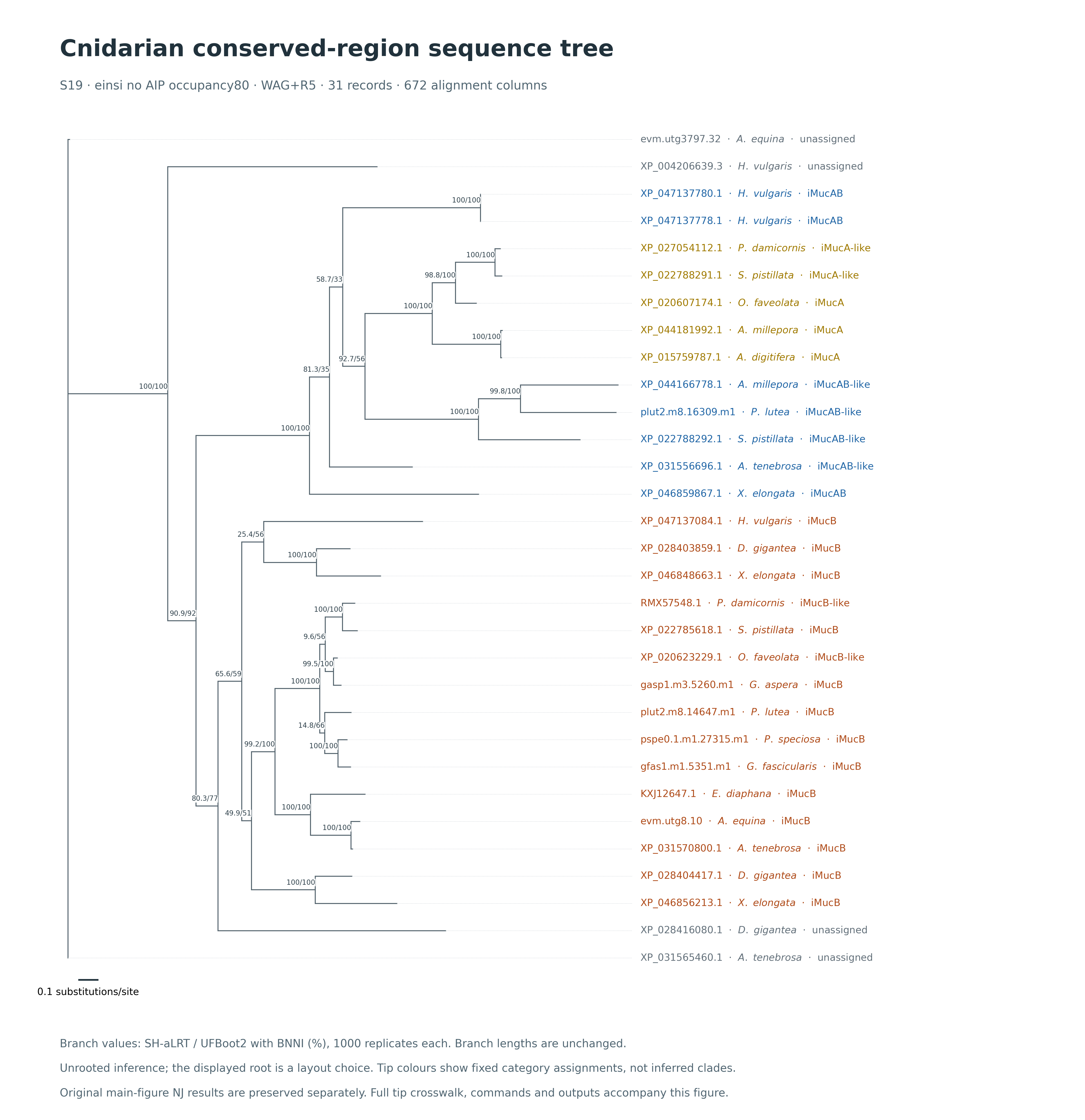

### einsi_occupancy80_tree.png

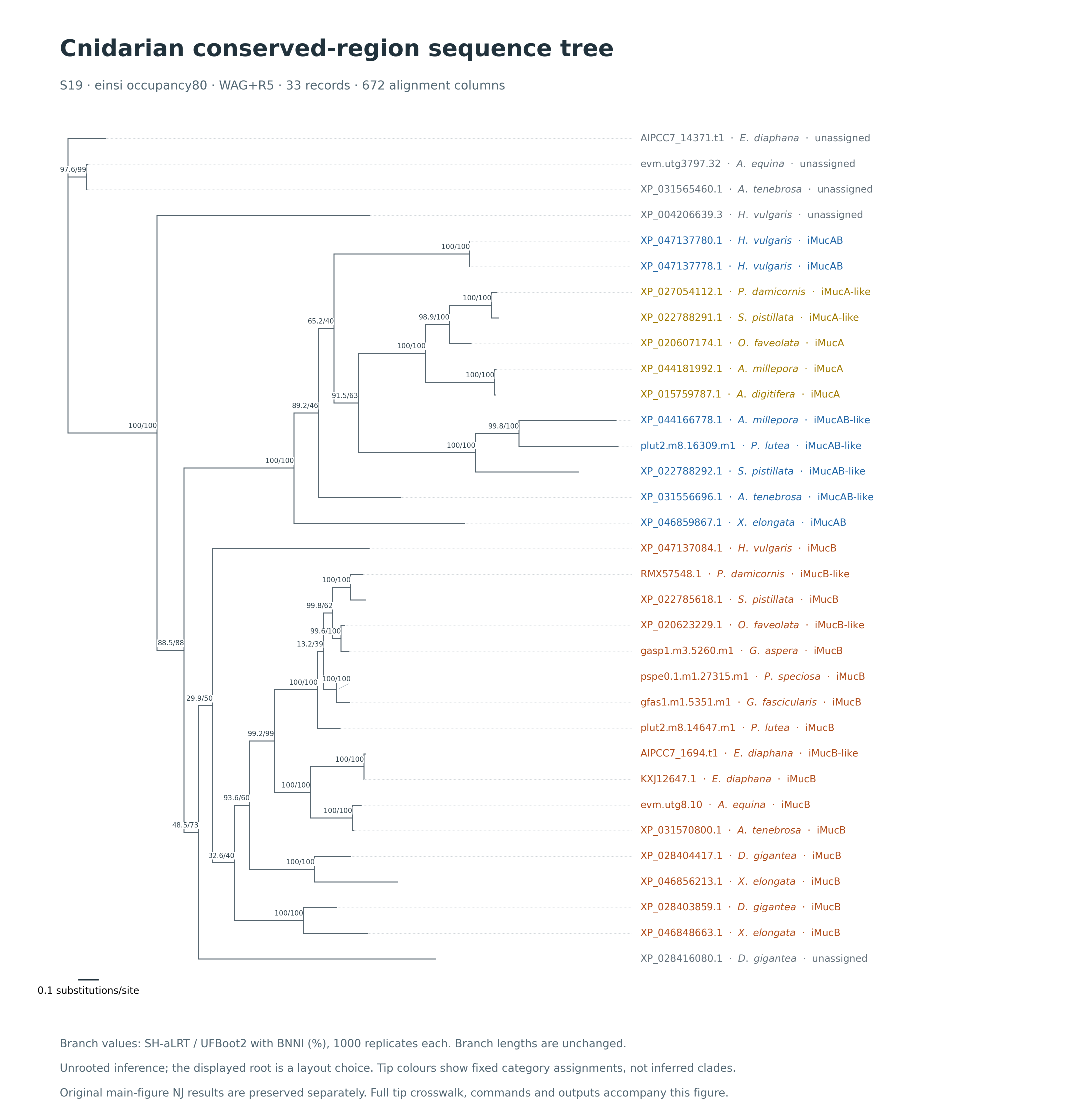

### Figure_S18_Structural_Assessment.png

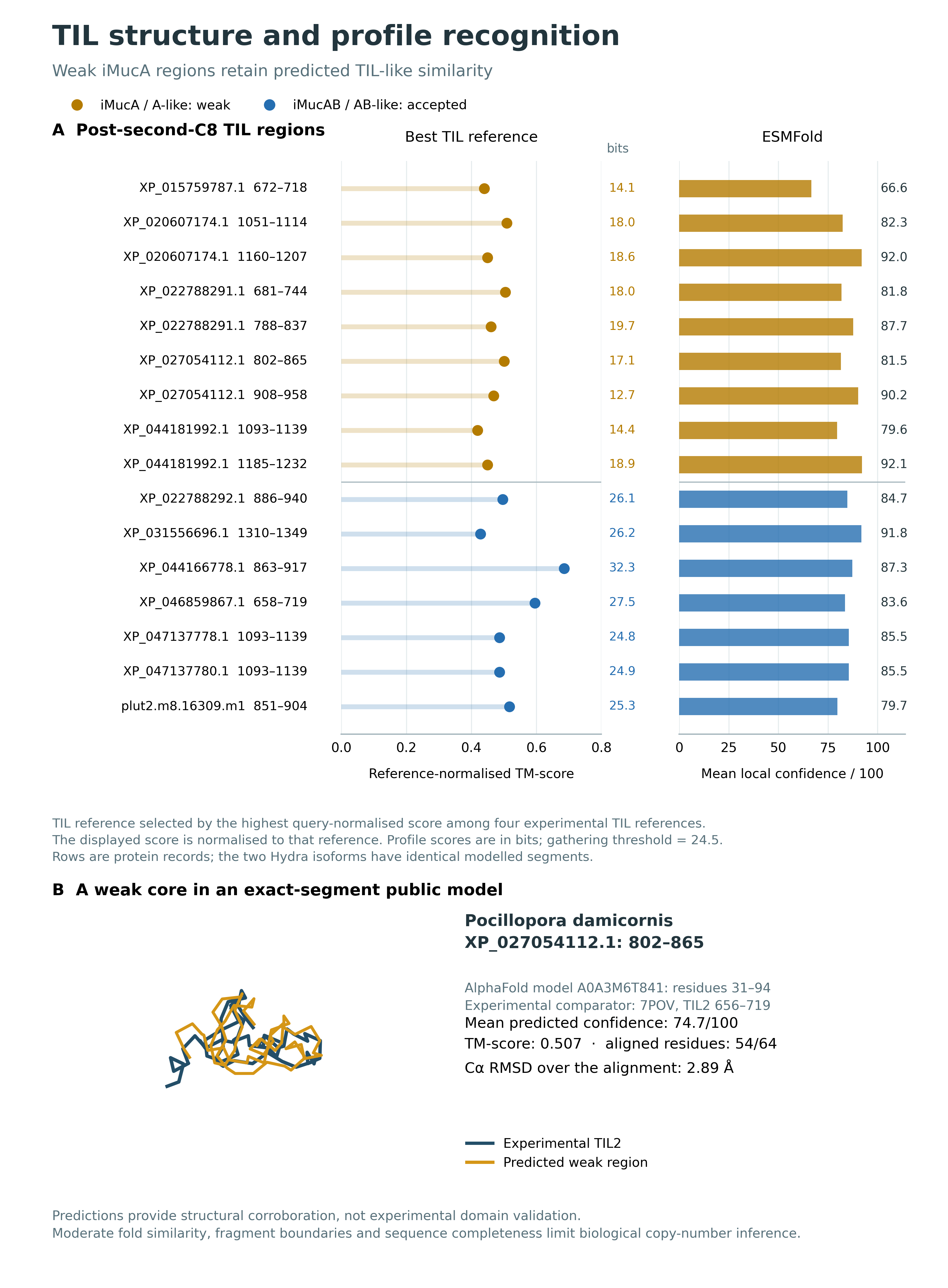

### S19_Group_support.png

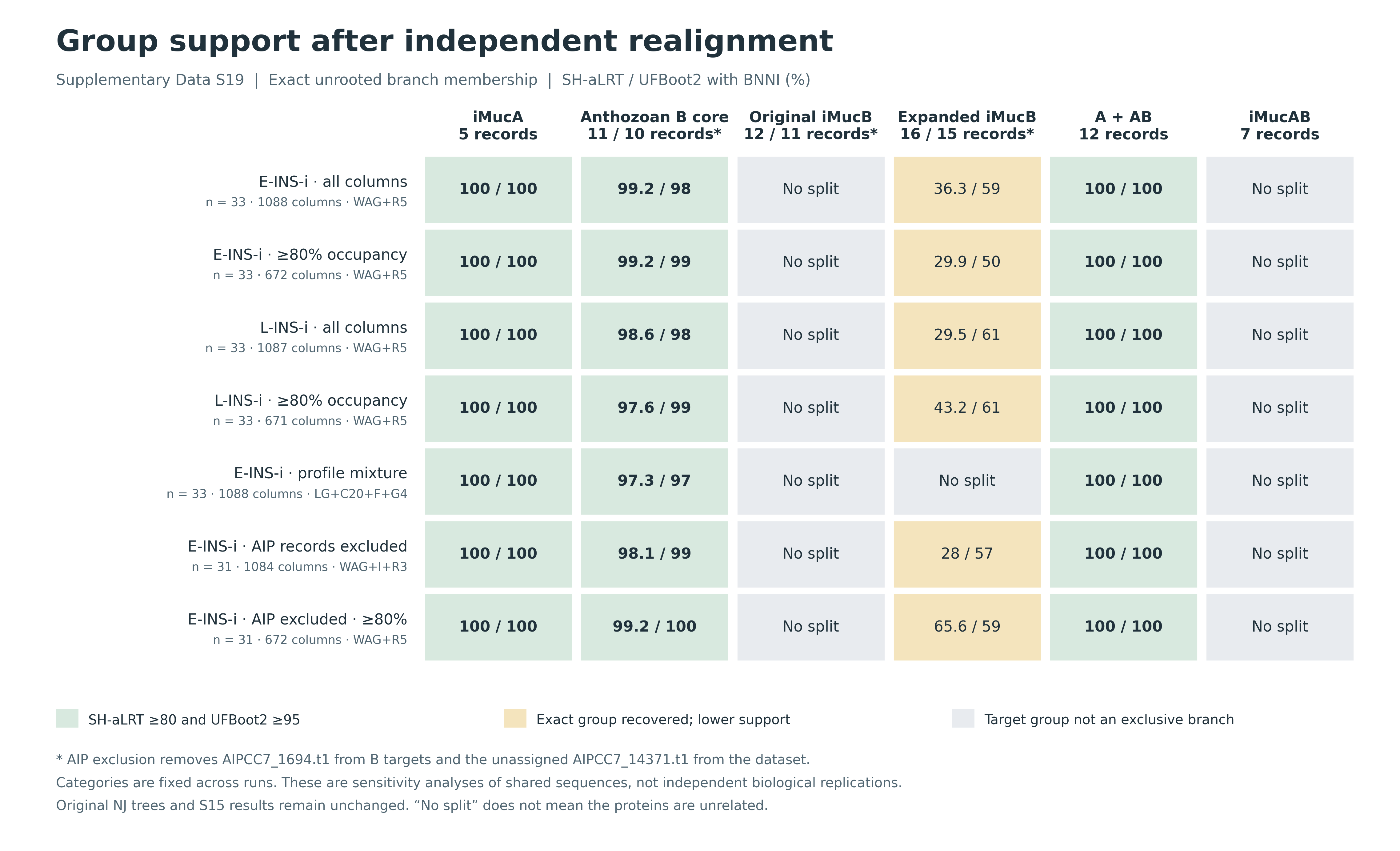

### TIL_region_comparison.png

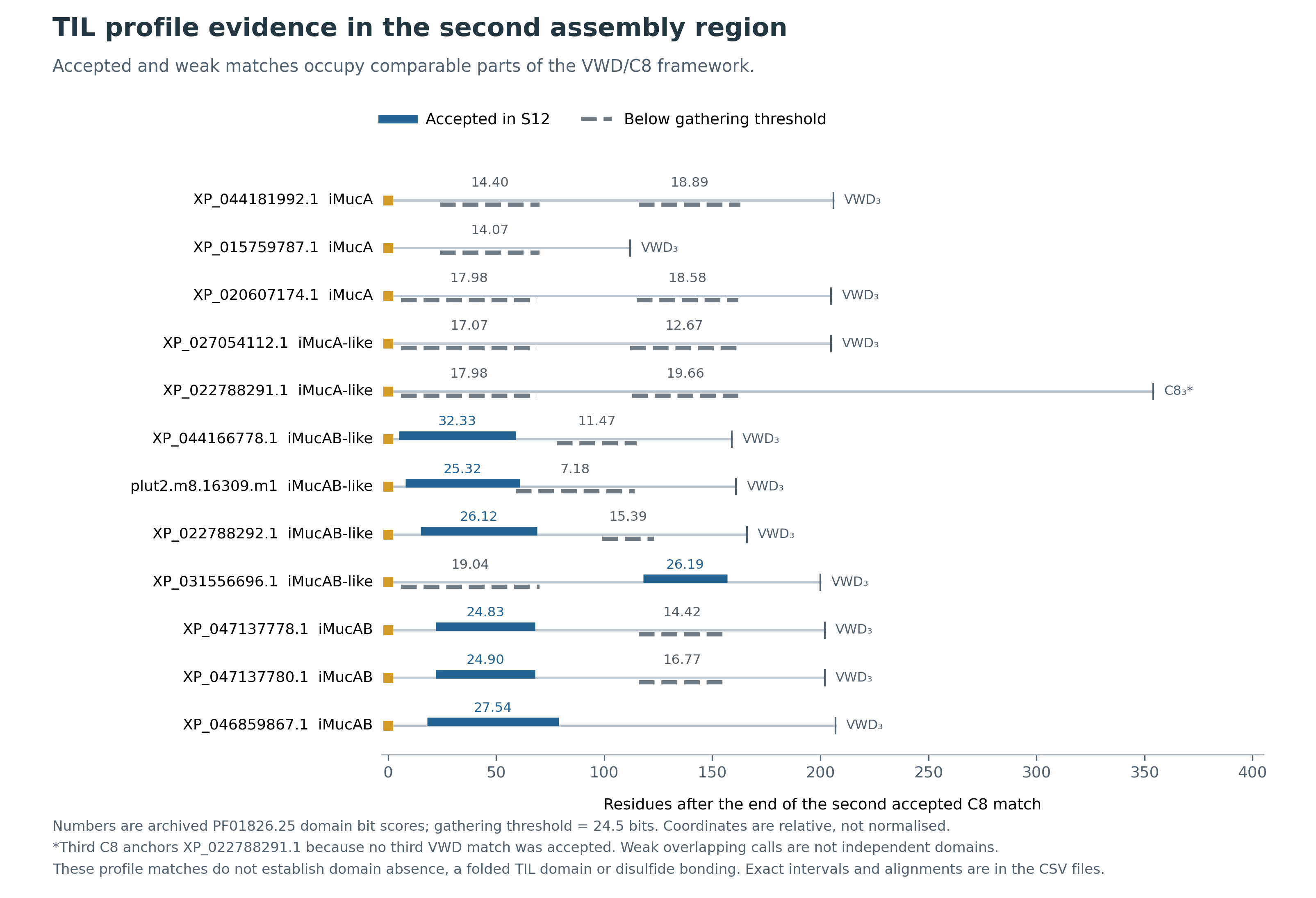

### tree1_full.png

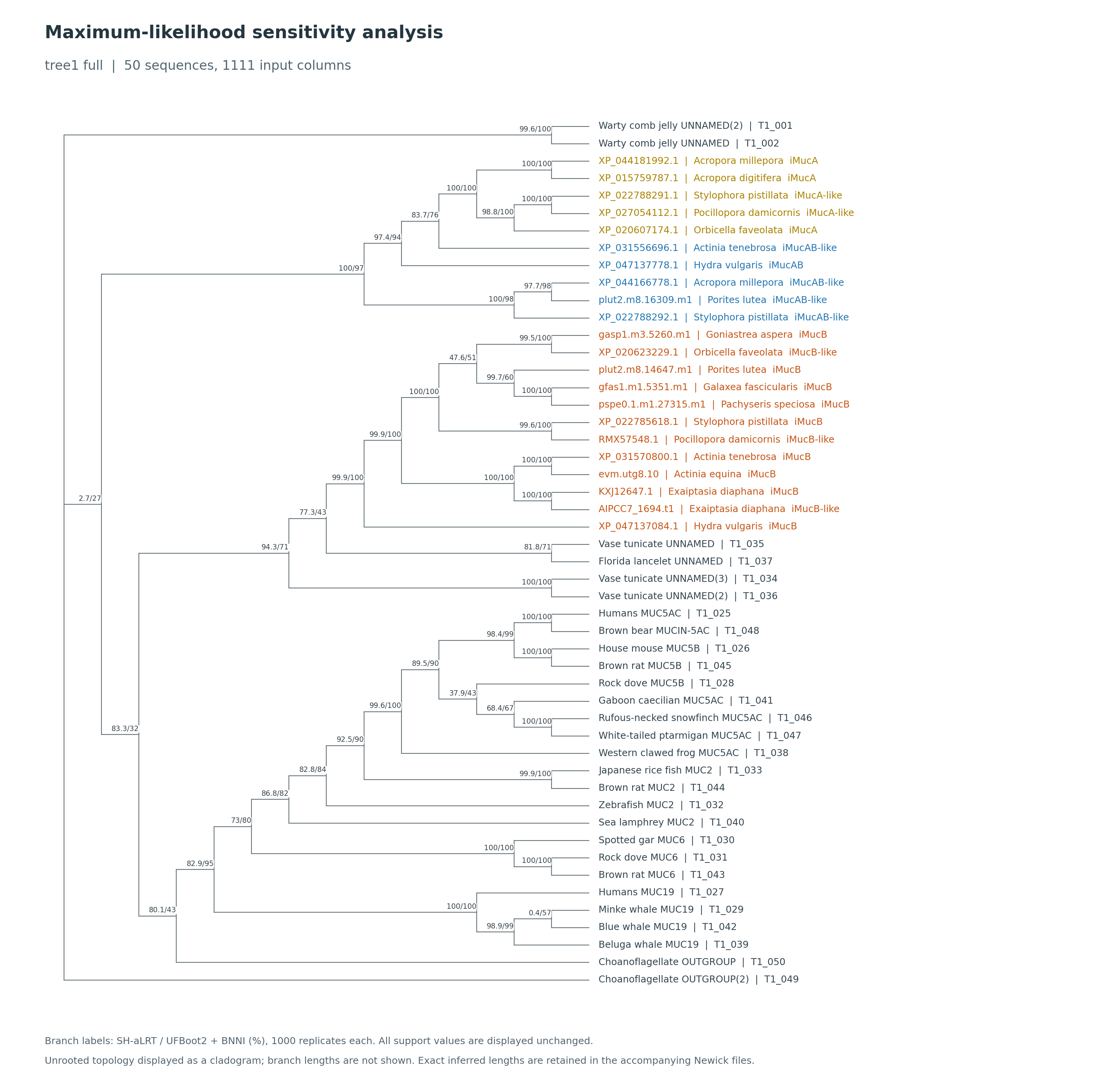

### tree1_full_no_outgroups.png

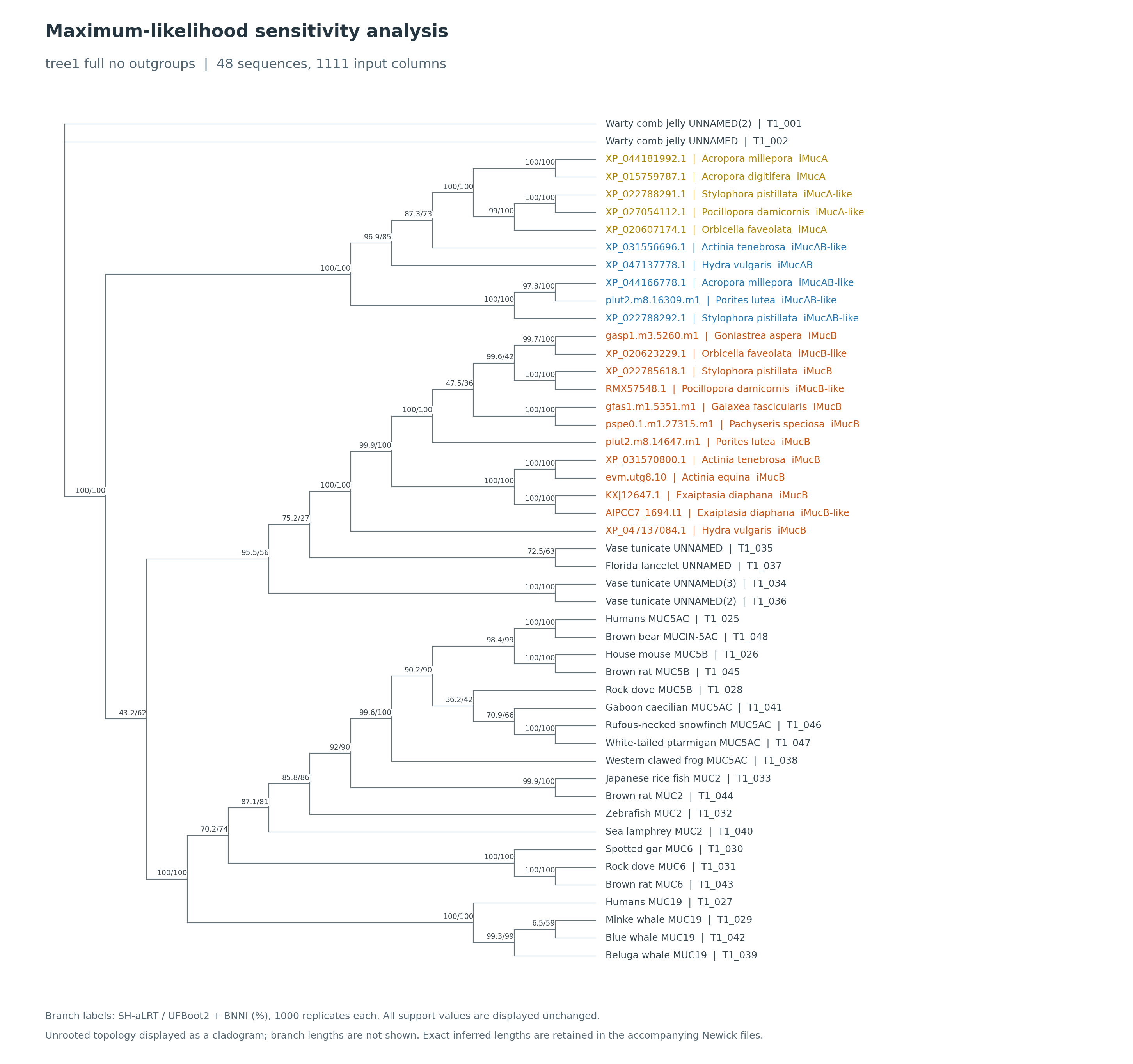

### tree1_occupancy80.png

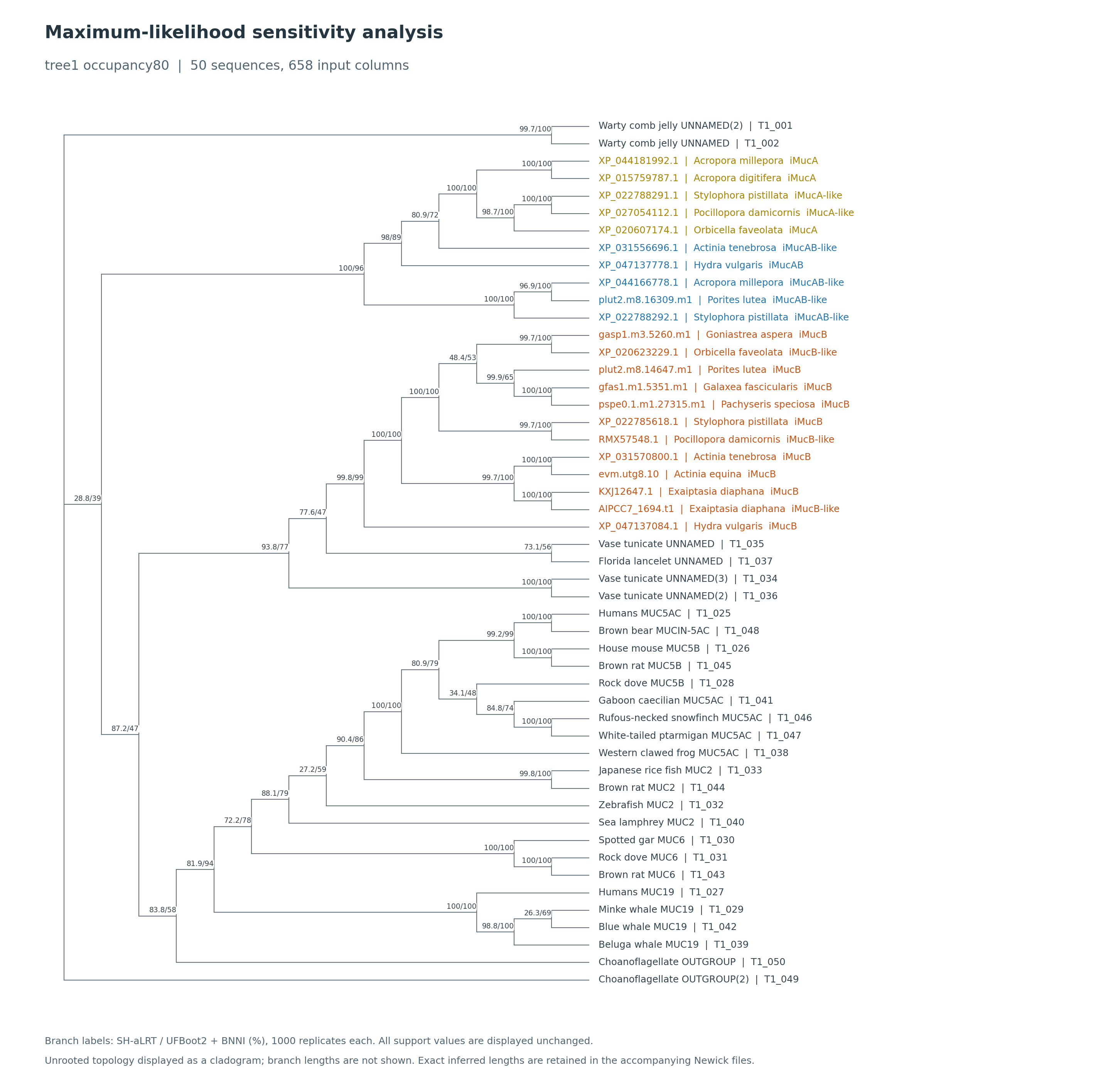

### tree2_full.png

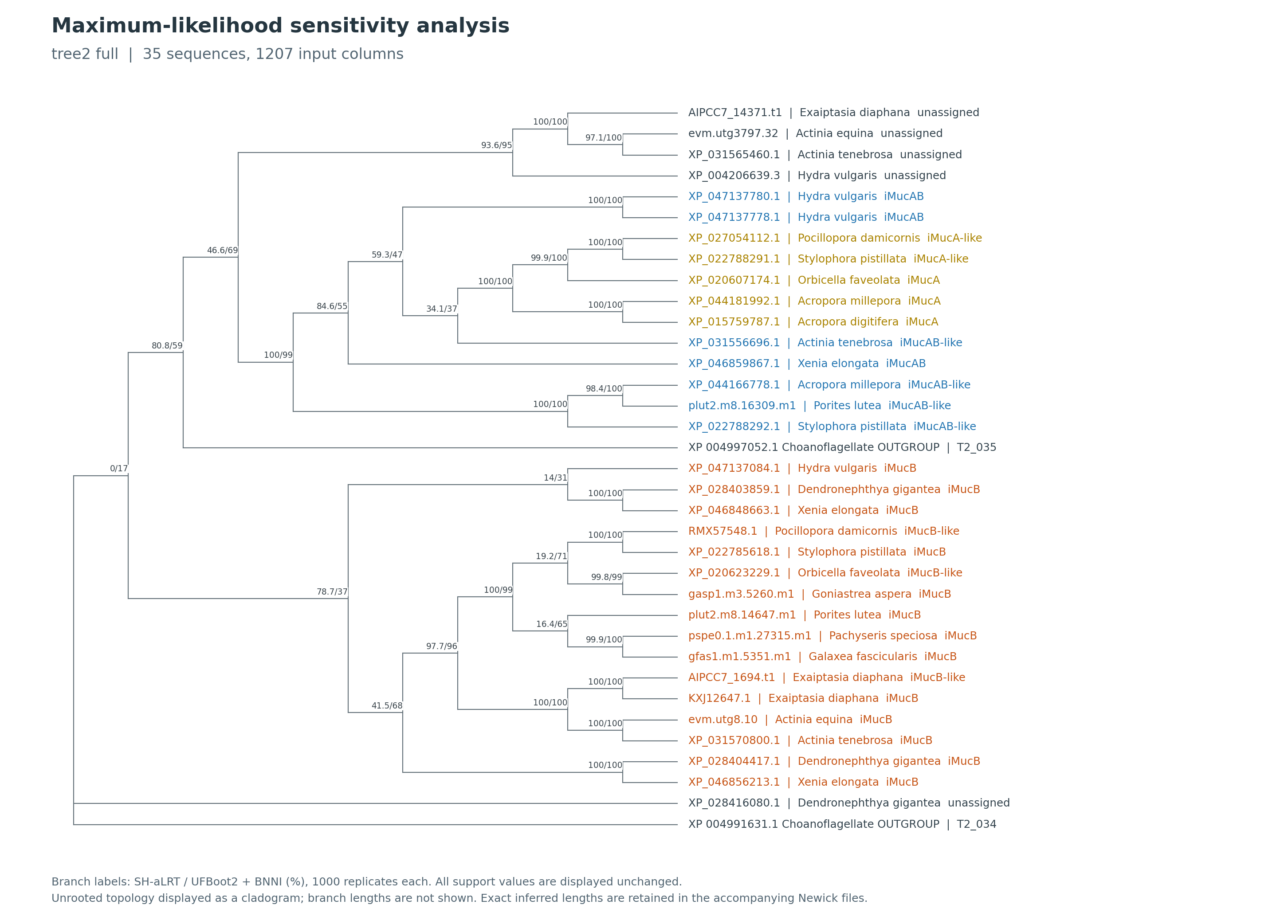

### tree2_full_no_outgroups.png

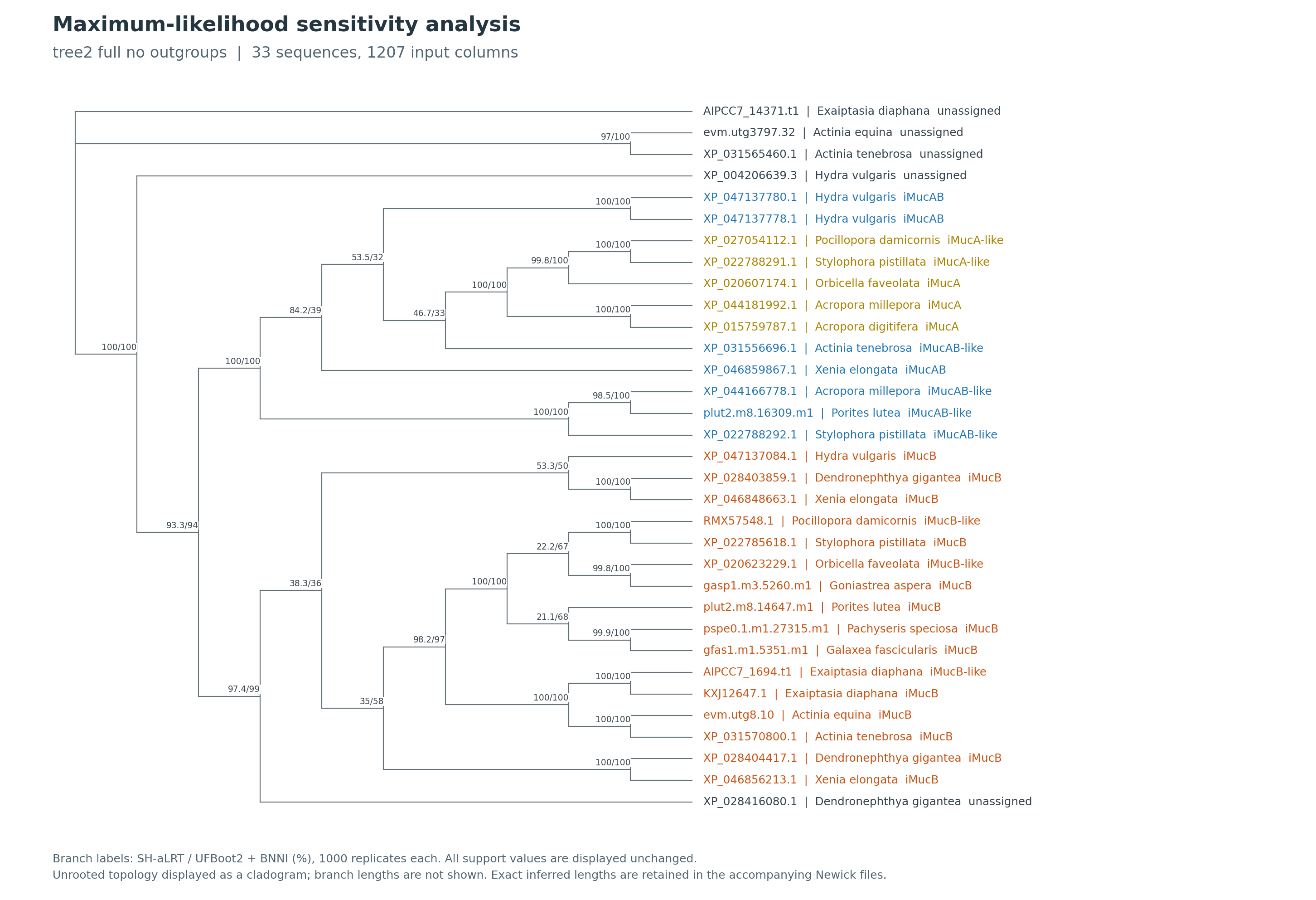

### tree2_occupancy80.png

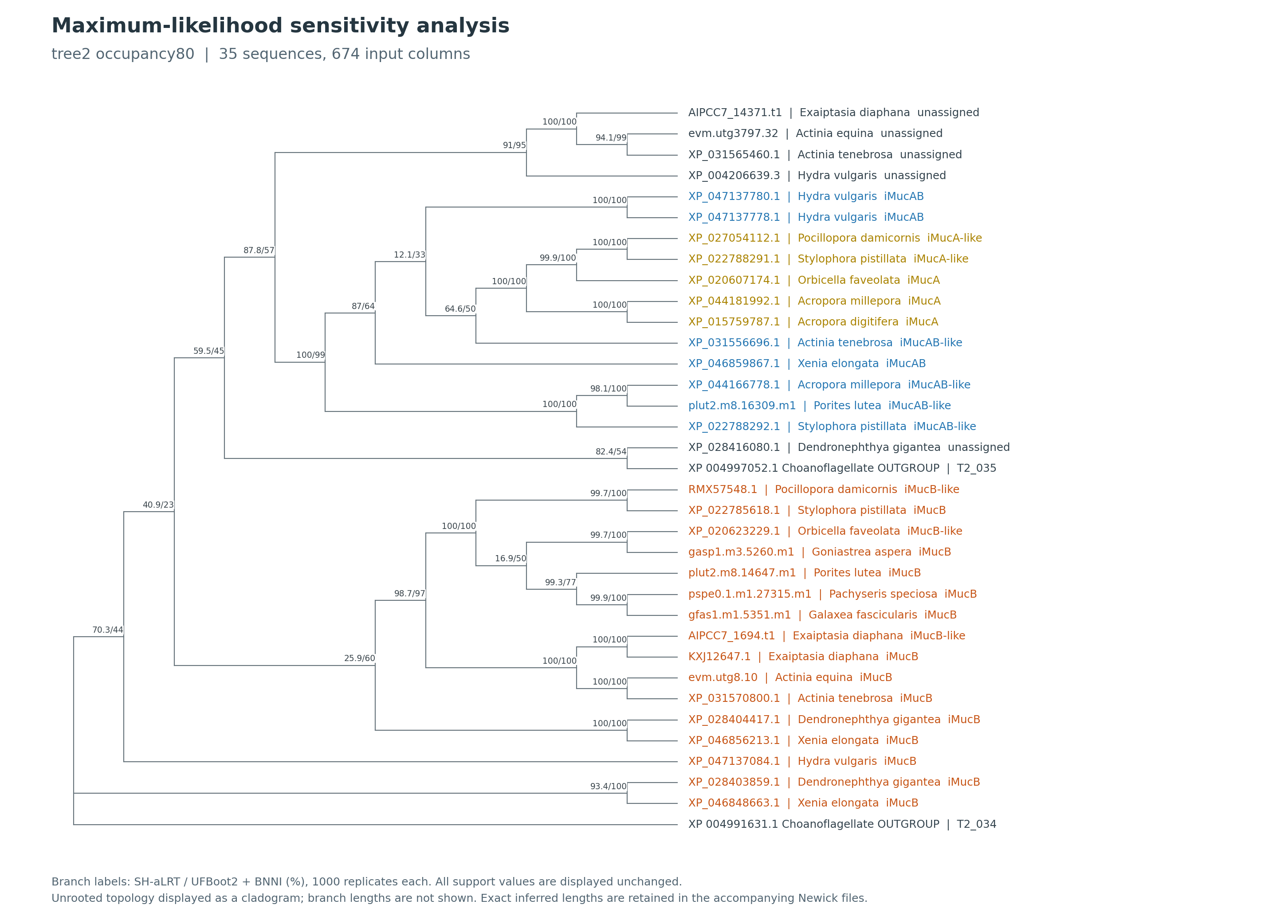

### tree2_occupancy80_no_outgroups.png

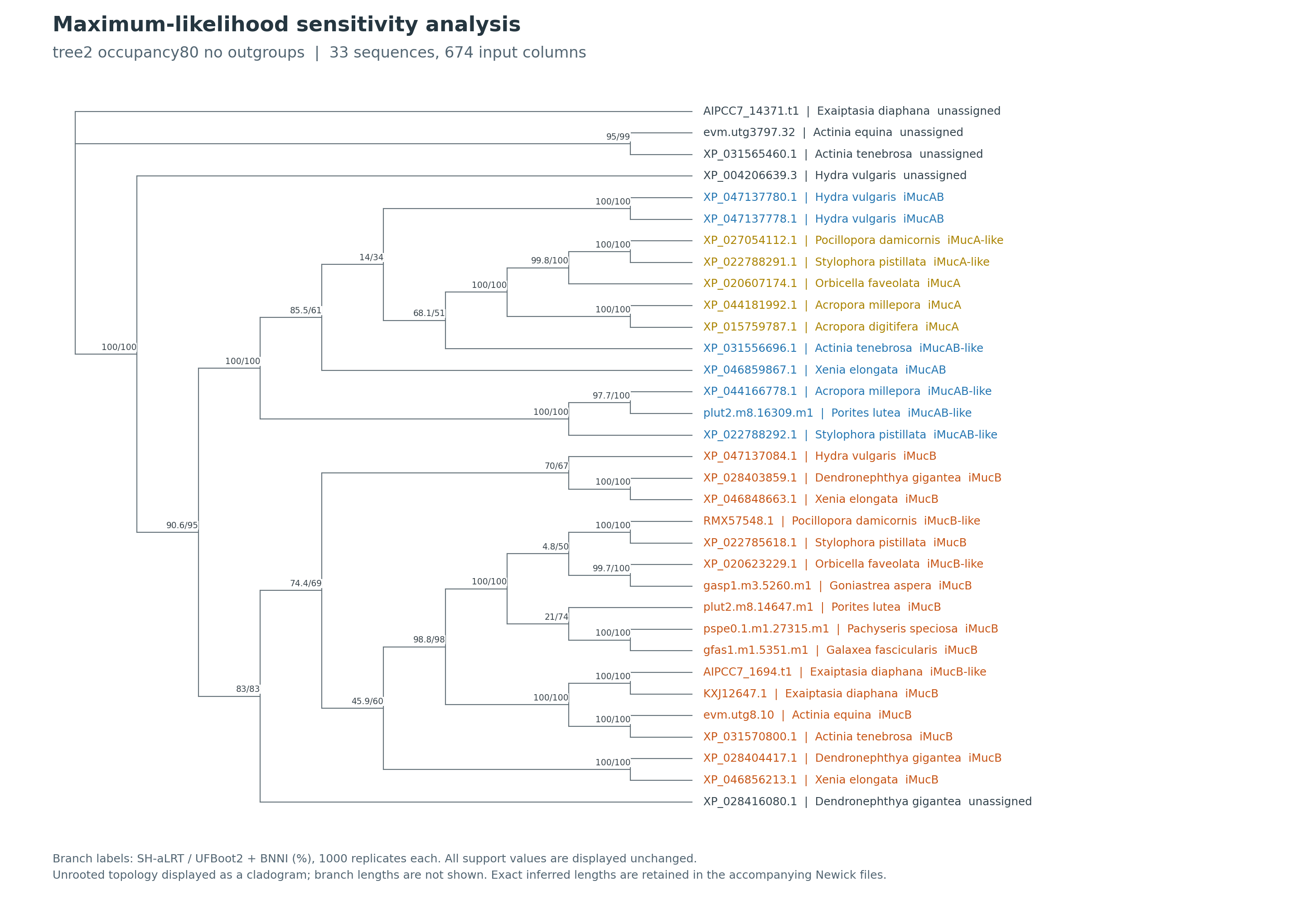

### tree2_one_Hydra_isoform.png

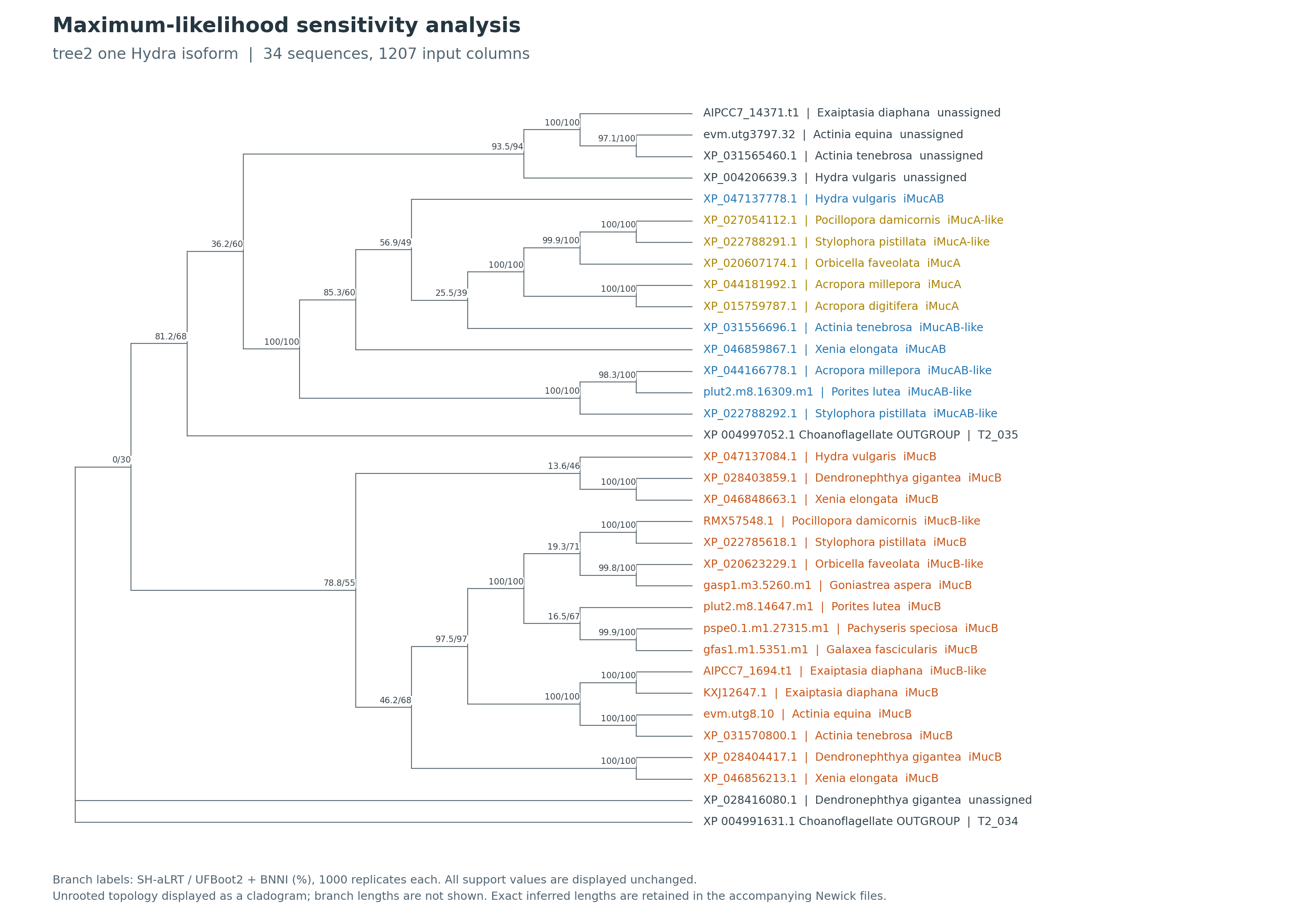
